# Multi-Omics Cancer Detection and Classification using Machine Learning

**DOI:** 10.64898/2026.11.28.769851

**Authors:** Kartikaya Vashishth, Rajeev K. Azad

## Abstract

**Background:** DNA methylation (DNAm), mRNA and microRNA (miRNA) profiles each carry tissue-of-origin information, but it is unclear when integrating them makes cancer classifiers more reliable in independent cohorts. We benchmarked a framework in which modality-specific variational autoencoders (VAEs) with a classification head produce frozen representations for separately fitted classifiers, against integrated VAEs, other integration methods and regularized linear models on raw features.

**Results:** We used 10,313 matched profiles from The Cancer Genome Atlas (TCGA; 32 cancer types and tumor-adjacent normal tissue) and evaluated transfer to 993 matched tumors of seven types from the Clinical Proteomic Tumor Analysis Consortium (CPTAC-3) and 13 Gene Expression Omnibus cohorts. Within TCGA, decoupled models of all layers and combinations reached macro F1-scores of 0.93–0.96, or about 0.86–0.90 when entire tissue source sites were held out. Across five patient-grouped partitions, DNAm + RNA and triple-omics models reached CPTAC-3 macro F1-scores of 0.925 ± 0.021 and 0.928 ± 0.017, against 0.811 ± 0.096 for RNA VAE models. Across ten seeds, RNA VAE models had nearly identical internal scores (0.937–0.944) but external scores of 0.661–0.936. Adding DNAm to RNA raised the external score in 18 of 20 retrained runs (mean 0.112), whereas adding miRNA to DNAm + RNA raised it in 10 of 20 (mean 0.000). A regularized logistic regression on raw RNA features reached similar external scores on patient-grouped partitions (0.929 ± 0.024), and raw-feature probability averaging reached the ten-seed triple-omics mean on the original split (0.941). Latent late fusion outperformed the evaluated early-fusion VAE of matched dimensionality (0.948 vs. 0.840), and removing the reconstruction and Kullback–Leibler terms lowered external performance to 0.770. Adding the observed miRNA shift to TCGA samples reproduced most of the miRNA performance loss. Attributions recovered lineage markers but also sex-chromosome and normal-tissue proxies.

**Conclusions:** Combining methylation with expression stabilized external performance of the VAE representations, whereas adding miRNA gave no consistent external gain without cohort-level adjustment. The VAE representations did not outperform well-regularized linear models in mean external performance. Patient- and site-grouped evaluation, repeated training, strong linear baselines and modality-resolved external testing are needed to judge whether multi-omics integration improves cancer classification.

## Background

Cancer development is accompanied by coordinated alterations in DNA methylation, transcription and post-transcriptional regulation, and these alterations distinguish cancer types and separate malignant from non-malignant tissue [1–4]. Integrating the layers is expected to improve diagnostic classification, but they differ greatly in dimensionality (about 60,000 annotated genes and 24,565 CpG clusters versus 1,881 microRNA (miRNA) precursors), measurement scale and platform.

The Cancer Genome Atlas (TCGA) provides matched multi-omics profiles for more than thirty cancer types [5–8]. Tissue and cell of origin dominate the molecular classification of these tumors [7], so single layers already perform well on held-out TCGA samples. High internal accuracy, however, does not show that a model will work in independent cohorts that differ in sample handling, sequencing center, library preparation and array platform [9, 10]. Models with nearly identical validation scores can also behave very differently under such shifts, a property known as underspecification [11].

Variational autoencoders (VAEs) compress high-dimensional molecular profiles into low-dimensional representations [12–14]. CancerNet jointly trains a VAE with a classification head on DNA methylation and was evaluated on independent methylation cohorts, metastases and precancerous lesions [1]. OmiVAE, XOmiVAE and MOGONET use learned or graph-based multi-omics representations for classification [15–17], and recent autoencoder and graph-based models extend these designs [18–22]; DeepMOCCA addresses prognosis [23]. These studies differ in task, label space and partition, and most report performance within TCGA, so their published scores are not comparable with each other [24].

A single early-fusion encoder must reconcile modalities with very different feature counts and distributions. Separate modality-specific encoders keep a reusable representation for each layer and allow the contribution of each layer to be measured with a common downstream classifier. Whether this design improves reliability outside the development cohort, and whether it improves on simple linear models, has rarely been tested with grouped partitions, repeated training and matched external cohorts.

Here we extend CancerNet [1] into a decoupled framework (Figs. 1 and 2) in which one VAE with a classification head per modality produces a frozen 100-dimensional representation, and conventional classifiers are fitted on single or concatenated representations. We asked four questions: (i) how much tumor-type information each layer carries; (ii) whether integration improves internal and external classification; (iii) which components of the design (separate encoders, late fusion, the VAE loss and the downstream classifier) affect external transfer; and (iv) whether the framework is more reliable than integrated VAEs, alternative integration methods and regularized linear models on raw features under patient-grouped and site-grouped partitions and repeated training. We refer to the distinction of tumors from tumor-adjacent normal tissue as detection and to the assignment of a tumor to one of 32 cancer types as classification; neither is evaluated here as a screening or clinical diagnostic test. The architectural modification is incremental; the principal contribution is a comparative evaluation of representation learning, fusion and downstream classification under cohort shift.

**Figure 1.**
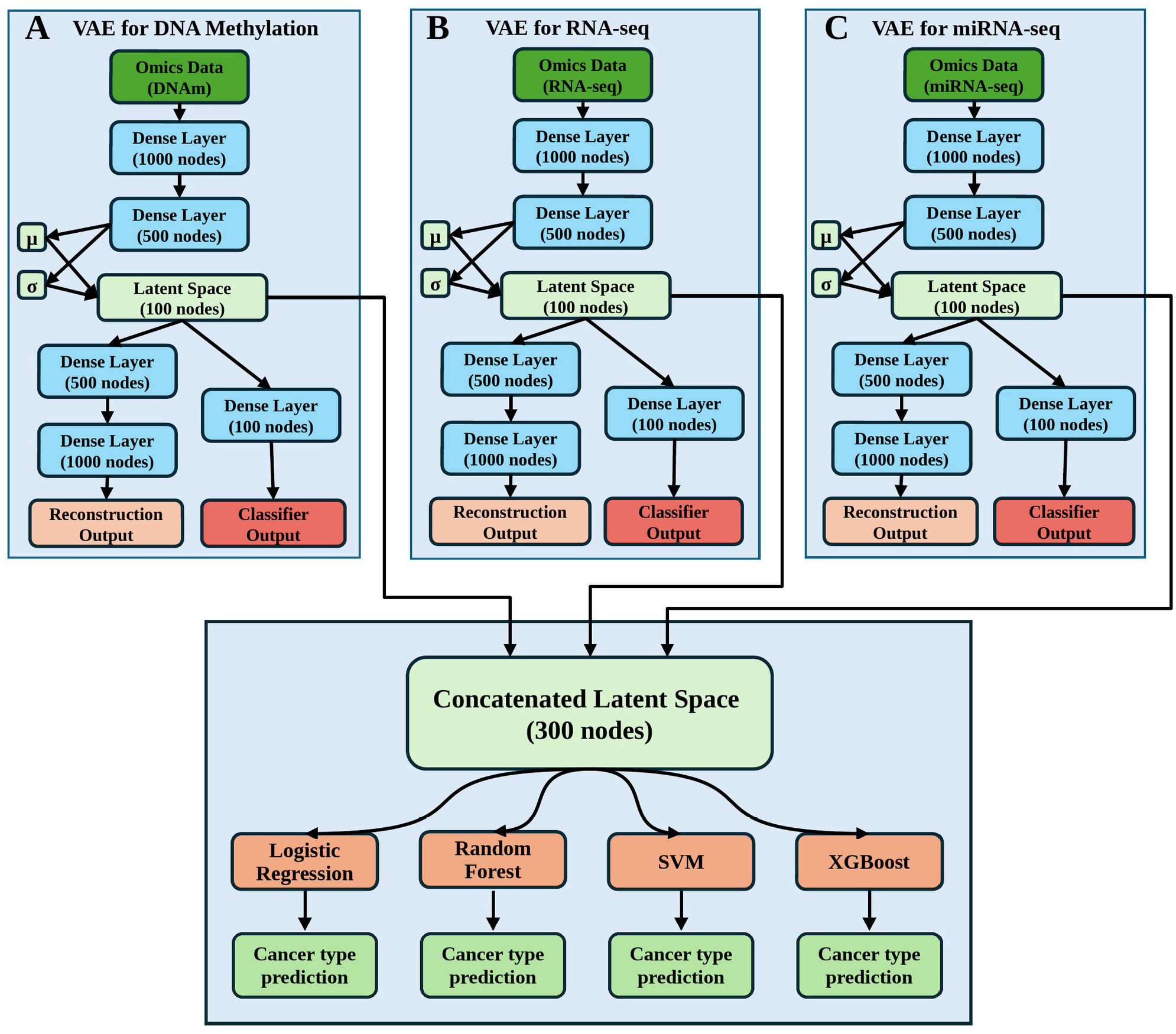
Two-stage decoupled framework. In stage 1, three VAEs with identical topology, each with a classification head, are trained separately on (A) DNA methylation (DNAm), (B) RNA-seq and (C) miRNA-seq. Each learns a 100-dimensional latent space from the latent mean (μ) and standard deviation (σ); its classification head is used only to train the encoder. In stage 2, the frozen latent vectors are used alone (100 dimensions), as pairs (200 dimensions) or all together (300 dimensions) as input to four separately fitted classifiers (logistic regression, random forest, SVM and XGBoost).

**Figure 2.**
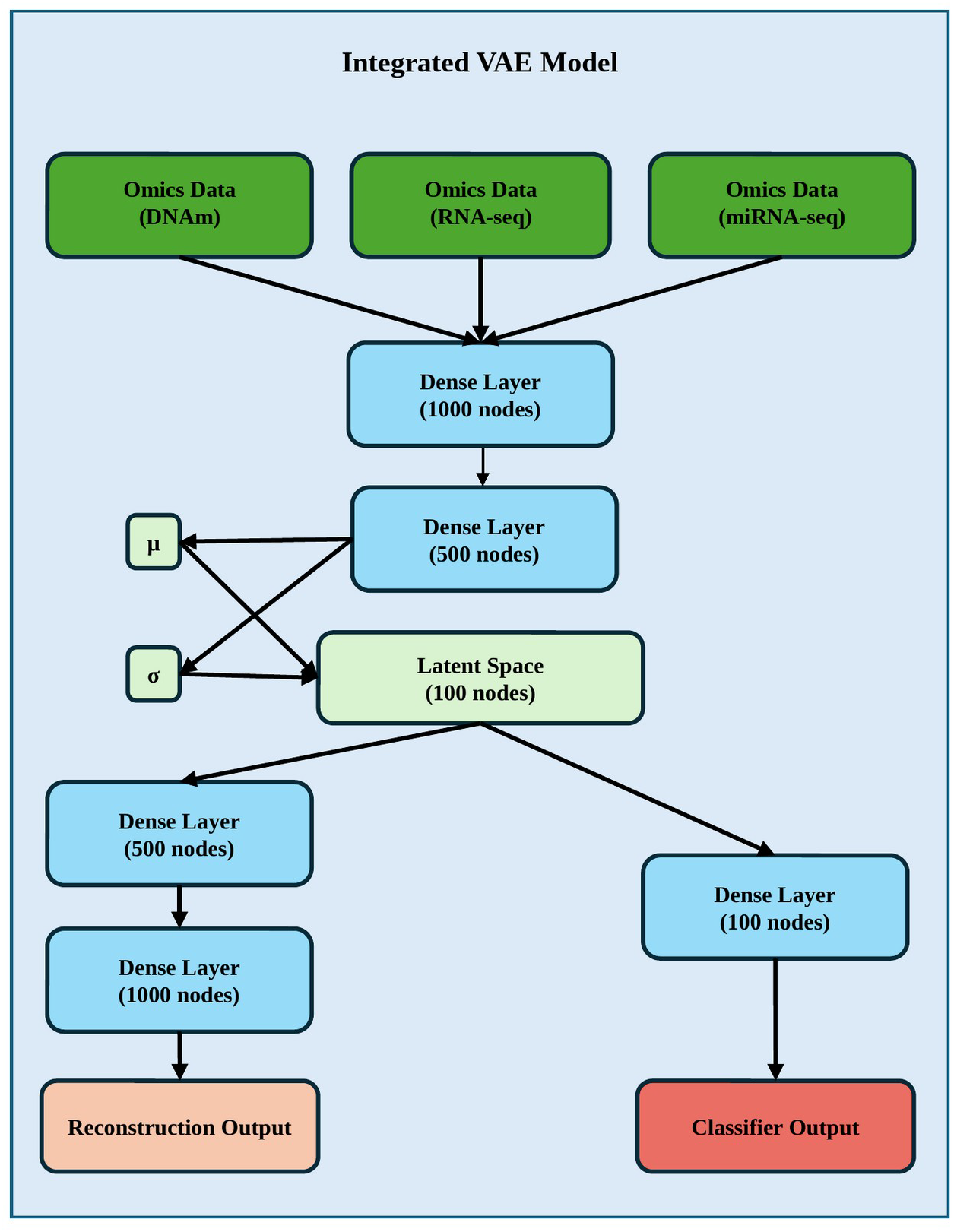
Integrated VAE-classifier (CancerNet) used as comparator. A single encoder receives one modality or the concatenation of several (early fusion) and learns a 100-dimensional latent space that feeds both a decoder and a classification head, trained jointly; predictions are the output of the head.

## Methods

### Data and labels

Development data were obtained from the TCGA Pan-Cancer Atlas through the NIH Genomic Data Commons (GDC) [5, 25, 26]. DNA methylation (DNAm) was measured on Illumina HumanMethylation450 arrays and, for about 14% of samples, on HumanMethylation27 arrays, as β-values from 0 (unmethylated) to 1 (fully methylated) [2, 27]. Following CancerNet [1], probes were grouped into 24,565 clusters of neighboring probes defined on the 450K array (100,728 probes), and the mean β-value of each cluster was used. Gene expression was quantified as read counts of 60,483 GENCODE v22 genes and transformed as log2(count + 1) [28]. miRNA abundance was quantified as reads per million mapped miRNA reads (RPM) of 1,881 precursors and transformed as log2(RPM + 1) [26].

Samples were included if all three layers were available with concordant TCGA barcodes and a valid project label. This retained 10,313 profiles from 9,847 patients: 9,499 primary tumors (including 100 blood-derived LAML samples), 392 tumor-adjacent normal tissues, 377 metastases (351 SKCM, whose TCGA project consists mainly of metastases), 34 recurrent tumors and 11 additional new primary tumors. Glioblastoma (GBM) lacked complete matching and was not retained. Non-primary tumors carried their project label, and normal tissues from all organs formed a single Normal class, as in CancerNet [1], giving 33 classes that include histological distinctions within organs (e.g., LUAD/LUSC; KIRC/KIRP/KICH; UCEC/UCS; Table 1) [7].

**Table 1.** TCGA class counts and original partition.

| **Class** | **Full name** | **Training** | **Validation** | **Test** | **Total** |
|---|---|---|---|---|---|
| ACC | Adrenocortical carcinoma | 47 | 16 | 16 | 79 |
| BLCA | Bladder urothelial carcinoma | 244 | 82 | 82 | 408 |
| BRCA | Breast invasive carcinoma | 646 | 215 | 215 | 1076 |
| CESC | Cervical squamous cell carcinoma and endocervical adenocarcinoma | 184 | 61 | 61 | 306 |
| CHOL | Cholangiocarcinoma | 22 | 7 | 7 | 36 |
| COAD | Colon adenocarcinoma | 268 | 90 | 90 | 448 |
| DLBC | Lymphoid neoplasm diffuse large B-cell lymphoma | 29 | 9 | 9 | 47 |
| ESCA | Esophageal carcinoma | 98 | 32 | 32 | 162 |
| HNSC | Head and neck squamous cell carcinoma | 298 | 100 | 99 | 497 |
| KICH | Kidney chromophobe | 39 | 13 | 13 | 65 |
| KIRC | Kidney renal clear cell carcinoma | 307 | 103 | 103 | 513 |
| KIRP | Kidney renal papillary cell carcinoma | 173 | 58 | 58 | 289 |
| LAML | Acute myeloid leukemia | 60 | 20 | 20 | 100 |
| LGG | Brain lower grade glioma | 315 | 105 | 105 | 525 |
| LIHC | Liver hepatocellular carcinoma | 222 | 74 | 74 | 370 |
| LUAD | Lung adenocarcinoma | 306 | 102 | 102 | 510 |
| LUSC | Lung squamous cell carcinoma | 284 | 95 | 95 | 474 |
| MESO | Mesothelioma | 52 | 17 | 17 | 86 |
| Normal | Normal tissue (tumor-adjacent normal samples, all tissues) | 235 | 79 | 78 | 392 |
| OV | Ovarian serous cystadenocarcinoma | 226 | 75 | 75 | 376 |
| PAAD | Pancreatic adenocarcinoma | 107 | 35 | 36 | 178 |
| PCPG | Pheochromocytoma and paraganglioma | 110 | 36 | 37 | 183 |
| PRAD | Prostate adenocarcinoma | 297 | 99 | 99 | 495 |
| READ | Rectum adenocarcinoma | 95 | 32 | 32 | 159 |
| SARC | Sarcoma | 157 | 52 | 52 | 261 |
| SKCM | Skin cutaneous melanoma | 268 | 90 | 90 | 448 |
| STAD | Stomach adenocarcinoma | 224 | 74 | 74 | 372 |
| TGCT | Testicular germ cell tumors | 94 | 31 | 31 | 156 |
| THCA | Thyroid carcinoma | 305 | 102 | 102 | 509 |
| THYM | Thymoma | 71 | 24 | 24 | 119 |
| UCEC | Uterine corpus endometrial carcinoma | 322 | 108 | 108 | 538 |
| UCS | Uterine carcinosarcoma | 34 | 11 | 11 | 56 |
| UVM | Uveal melanoma | 48 | 16 | 16 | 80 |
| Total |  | 6187 | 2063 | 2063 | 10313 |

**The 33 classes (32 cancer types and normal tissue), their full names, and their numbers of samples in the training, validation, and test sets. These are sample-level partitions; the original test set includes 154 samples from patients represented in training or validation.**

Missing β-values were set to 0, as in CancerNet. Because the clusters were defined on the 450K array, about 77% of cluster values in a 27K profile are unmeasured and therefore equal to the value for complete absence of methylation. In the original test set, 305 of 2,063 profiles came from the 27K array, across 13 classes, including 74 of the 75 OV samples and 30–70% of the LAML, READ, KIRC, BRCA and COAD samples (Table S42). We therefore also report every DNAm analysis with a representation restricted to the 5,327 clusters measured on both arrays.

### Partitions and repeated training

The original benchmark, retained for comparability with CancerNet, used a class-stratified sample-level 60/20/20 partition (6,187 training, 2,063 validation and 2,063 test samples; scikit-learn train_test_split, seed 42). Of the test samples, 154 (7.5%) came from patients also represented in training or validation, mostly as paired tumor and normal tissue. Of the 9,847 patients, 457 contributed more than one sample. To obtain patient-independent estimates and to measure training variability, the single-omics VAEs were retrained with the original Keras code (i) with ten seeds on the original split, (ii) on five patient-grouped 60/20/20 partitions and (iii) on five partitions grouped by tissue source site, which hold out entire contributing institutions (StratifiedGroupKFold). One seed was used per grouped partition, so the spread over grouped partitions combines partition and initialization variance. Checkpoints were selected by validation macro F1-score of the classification head, and the downstream logistic regression (LR) was fitted on training latent vectors with hyperparameters chosen on validation data. CPTAC-3 scores were recorded per epoch for later inspection but never used for selection. A subset of runs was repeated in PyTorch, and five further seeds used batch normalization, batch size 256, AdamW with a one-cycle cosine schedule and Kullback–Leibler (KL) annealing (Tables S60, S83); these change several factors at once and are sensitivity analyses. GPU training is not bitwise reproducible, so retraining with seed 42 did not recover the saved encoders.

We treat the grouped partitions and repeated runs as the primary evidence for external reliability and the saved sample-level models as a reference inventory. The analyses therefore form three tiers: (1) the saved sample-level models, trained and tuned within TCGA and scored frozen on the external cohorts; (2) repeated training, ablations and grouped partitions, with checkpoints and hyperparameters selected within TCGA only; and (3) exploratory analyses of the cohort shift and label-free adjustments on CPTAC-3. The cohort selection rules, the 70-tumor threshold and frozen scoring were fixed before any CPTAC-3 tumor was scored; the CPTAC-3 error patterns then informed the later analyses, so results of the third tier are exploratory and require independent confirmation.

### External cohorts

From the Clinical Proteomic Tumor Analysis Consortium (CPTAC-3) [29], we retrieved through the GDC all primary tumors with DNAm (MethylationEPIC [30]), RNA-seq and miRNA-seq data from the same sample, for cancer types in the training label set. A minimum of 70 matched tumors per type, set before any model was scored, retained seven types: KIRC (219), LUAD (177), LUSC (89), PAAD (80), SKCM (70), STAD (140) and UCEC (218), totalling 993 tumors (Fig. S1). All 993 tumors were scored; sensitivity analyses used the first 70 case identifiers per type (490 tumors) and 20 random balanced subsets of 70 tumors per type (Table S47). Seventy matched LAML profiles were scored separately (Table S82), because blood cancer is separated from solid tumors by every layer (TCGA LAML recall 0.95–1.00) and would inflate macro F1-scores. CPTAC-3 tumor-adjacent normal tissues (798 with RNA-seq, 775 with miRNA-seq, 700 with DNAm and 615 with all three) were processed identically and scored with the saved models; 12 previously scored tumors processed in the same run reproduced their stored values (median absolute difference 0 for each layer; Table S81), and the GDC primary diagnosis of each tumor was recorded (Table S79).

Gene Expression Omnibus (GEO) cohorts [31, 32] were selected with rules fixed before scoring: primary tumors of training-set types, at least 10 tumors per type, DNAm as deposited 450K or EPIC β-values, and RNA-seq as raw counts. Labels were assigned from the deposited metadata with predefined rules. Nine DNAm cohorts (1,492 tumors of nine types) and four RNA-seq cohorts (318 tumors of five types) qualified (Table S39). Most contain a single cancer type and therefore test class-specific recall rather than multiclass discrimination. No eligible cohort with precursor-level miRNA counts was found, so external miRNA evaluation relies on CPTAC-3 alone.

### Preprocessing

All features were min-max scaled to [0, 1] with minima and maxima fitted on the TCGA training set, matching the sigmoid output of the decoders [1, 13, 14]. As in CancerNet, RNA-seq counts were not normalized for library size; library-size and within-sample normalizations were evaluated as sensitivity analyses. External profiles were transformed with the TCGA training parameters: log2(count + 1) on the 60,483 training genes, log2(RPM + 1) on the 1,881 precursors, and cluster means of the β-values where more than 50% of a cluster’s probes were measured. Values were clipped to the training range and passed to the frozen encoders and classifiers without fitting any parameter on the external cohort. Features missing from at least 90% of a cohort’s samples (platform-absent) were set to the TCGA training median and sporadic missing values to 0; this cohort-level availability rule means that a single sample from a new platform requires a predefined feature mask. To check the external pipeline, 256 TCGA test samples were downloaded again (STAR, GENCODE v36) and processed with it. GEO RNA-seq counts (NCBI HISAT2/featureCounts, GRCh38.p13) covered 42.5% of the training genes; the effect of this was estimated by removing the same genes from TCGA test samples.

### Modality-specific VAEs and the decoupled framework

Following CancerNet [1], each VAE has an encoder with dense layers of 1,000 and 500 units (L1 and L2 penalties of 5 × 10⁻⁵ on the first layer) and a 100-dimensional latent space parameterized by its mean μ and log-variance, from which z = μ + σε is sampled with σ = exp(0.5 · log-variance) and ε drawn from a standard normal distribution [12]. A mirrored decoder (500 and 1,000 units, sigmoid output) reconstructs the input, and a classification head (100 units and a 33-class softmax) is attached to z (Fig. 2). Hidden layers use ReLU activations. Each VAE minimized

Total loss = α · reconstruction loss + β · KL loss + γ · classification loss, with mean squared reconstruction error averaged over features and summed over a mini-batch, KL divergence from a standard normal prior averaged over latent dimensions and samples, categorical cross-entropy, and α = 0.01, β = γ = 1 as in CancerNet [1, 33]. With mini-batches of 32, the effective reconstruction weight is 0.32 relative to the mean per-sample error. Models were trained with Adam (learning rate 10⁻⁴) [34] for 200 epochs, keeping the checkpoint with the highest validation macro F1-score.

In the decoupled framework (Fig. 1), one VAE is trained per modality, the encoder is frozen and the latent vector is passed to separately fitted classifiers. The saved models use the deterministic CancerNet convention z = μ + σ (ε fixed at 1); the posterior mean z = μ was evaluated as an alternative. Dual-omics (200-dimensional) and triple-omics (300-dimensional) representations concatenate the single-omics latent vectors without retraining (latent late fusion). As comparators, integrated VAE-classifiers of the CancerNet and RareNet type [1, 33] were trained on concatenated scaled inputs (early fusion) and predicted with their own head; for single omics, decoupled and integrated models share the same encoder and differ only in the classifier. Probability-level fusion averaged the class probabilities of the single-omics classifiers with equal weights.

### Downstream classifiers

Four classifiers were fitted on the latent vectors: a support vector machine (SVM) with linear, radial or polynomial kernel on standardized inputs with SMOTE oversampling inside each training fold [35–37]; XGBoost [38, 39]; random forest [40]; and multinomial LR with L1, L2 or elastic-net penalty [41, 42]. For the saved models, Optuna with tree-structured Parzen estimator (TPE) sampling [43–45] ran 100 trials per classifier and omics combination, ranked by stratified 10-fold cross-validated macro F1-score on the combined training and validation sets (8,250 samples), and final classifiers were refitted on those samples (search spaces in Table S38). Imbalance handling therefore differed between families: the LR and SVM searches included balanced class weights, SMOTE was used only in the SVM pipeline, and random forest and XGBoost were tuned without reweighting. Because the encoders had already been trained on the training labels and selected on validation labels, these fold scores rank hyperparameters but are not independent estimates of the pipeline. Integrated heads used the fixed CancerNet training settings. In all retrained runs and controls, classifiers were instead fitted on the training set with a small grid chosen on the validation set (LR and SVM: four regularization strengths, with and without class weights; random forest: 500 trees, two minimum leaf sizes, with and without class weights; XGBoost: 400 trees, two depths, two learning rates).

### Controls and alternative representations

Five original-split seeds were trained without decoder, without KL term, or without both, and VAEs without classification head were evaluated on TCGA. A 300-dimensional early-fusion VAE was compared with the 100-dimensional early-fusion VAE and with three concatenated 100-dimensional modality-specific representations using the same LR protocol (Table S63); this matches output dimensionality but not parameter count or modality-level loss weighting. Downstream controls compared head and LR on identical saved encoders, fitted on training data only (Table S51).

Alternative representations were fitted on the same partitions: a multilayer perceptron (MLP) on the frozen latent vectors (25 Optuna trials, five-fold cross-validation on the combined training and validation sets; Table S38); principal component analysis (PCA) with 100 training-fitted components per modality and LR (original split and five patient-grouped splits; the re-implemented VAE used for comparison was trained on the original split and three of these partitions; Table S52); a 25-factor MOFA+ model [46] (mofapy2; spike-and-slab and ARD priors) fitted on the training set with the 5,000 most variable genes, the 5,000 most variable CpG clusters and all miRNAs after min-max scaling, with ridge projection of new samples onto the factor weights and LR tuned on validation data (Table S86), a single configuration rather than a tuned MOFA+ benchmark; and MOGONET [17] with the authors’ implementation and multi-class settings, 1,000 ANOVA-selected features per layer, and graph density and epochs selected on validation data (Table S67). The triple-omics MOGONET fusion layer has one unit per class combination (33^3 = 35,937); this exceeded our 16 GB GPU, so the principal comparison used the 1,089-unit layer of the dual-omics models, and the full layer was evaluated on an 80 GB GPU. As linear references, LR was fitted on the 10,000 most variable genes, the 20,000 most variable CpG clusters or all 1,881 miRNAs, with training-fitted scaling and regularization (C = 0.01 or 0.1) chosen on validation data, alone, concatenated (31,881 features) or by probability averaging (Table S46). Raw RNA LR was also fitted on every grouped partition; raw-feature fusion was evaluated on the original split only. Additional searched raw DNAm and miRNA models used fold-specific ANOVA F-test feature selection and smaller search budgets (DNAm: up to 30 trials, five folds; miRNA: up to 15 trials, three folds) than the latent classifiers (Tables S46, S67), so these comparisons are configuration-specific rather than exhaustive.

### Evaluation and statistics

The primary metric was the macro F1-score [47]; accuracy, balanced accuracy, weighted F1-score and per-class recall are also reported. All models predict over the 33 training classes. External macro F1-scores and balanced accuracies are averaged over the classes present in the external cohort, so a tumor assigned to an absent class (for example ESCA) counts against the recall of its true class but does not enter the average as a class; TCGA scores compared with CPTAC-3 were restricted to the same seven types. For single-type GEO cohorts we report recall with Wilson intervals [48].

For a fitted model, 95% CIs used 2,000 class-stratified bootstrap resamples of the test samples and, on TCGA, resampling of patients [49]. Paired comparisons used paired bootstraps, with the two-sided p-value taken as twice the smaller tail fraction; where no resample crossed zero we report p < 0.001 (the resolution floor, 1/2,000 = 0.0005, appears as such in the supplementary tables) [50]. P-values were adjusted with the Benjamini–Hochberg procedure within families of comparisons [51] (Tables S44, S48). Equivalence of TCGA and CPTAC-3 scores was tested with two one-sided tests at margins of 0.02 and 0.03 using independent bootstraps [52]. These margins are sensitivity thresholds, not established clinical limits. These intervals are conditional on one fitted model and do not include training variability. For retrained models, we summarized paired differences between omics combinations within each run by their mean, a 95% t interval and a Wilcoxon signed-rank test. The ratio of between-run SDs was summarized by a 95% percentile bootstrap interval over runs (20,000 resamples). Both were computed from the per-run results in Table S59. Runs within a design share partitions or encoders, so these summaries describe the evaluated runs rather than independent replications.

### Analysis of external performance loss

For the seven shared types, we compared CPTAC-3 and TCGA test tumors in library composition, GDC sequencing-center and library-kit metadata (Tables S72, S73, S87), class-centroid displacement in scaled input and latent spaces (relative to the median distance between TCGA class centroids), and within-cohort five-fold cross-validated separability. To test whether the miRNA shift suffices to cause the errors, the per-miRNA median difference between CPTAC-3 and TCGA was added in fractions of 0.25–1 to TCGA test samples, with randomly permuted shifts as control. For DNAm, we compared the LUAD–LUSC contrast of the 200 most discriminative TCGA clusters across cohorts and trained a classifier on 27K missingness indicators alone. Mann–Whitney U tests with Benjamini–Hochberg adjustment assessed the association of errors with clipping, RNA library size, miRNA detection and a marker-based estimate of non-malignant content (mean standardized log2 counts per million of 18 immune and 16 stromal marker genes, following ESTIMATE [53]; Tables S69, S70). Per-sample normalizations (counts per million [CPM], transcripts per million [TPM], trimmed mean of M-values [TMM] [54], upper-quartile, DESeq2 size factors [55], ranks and z-scores) were evaluated with raw-feature LR and TCGA-fixed references (Table S84).

### Probability fusion and exploratory cohort-level adjustment

As exploratory analyses on CPTAC-3, we evaluated adjustments of the miRNA layer that use no target labels and no retraining: a per-miRNA offset (median of an unlabeled CPTAC-3 calibration set minus the TCGA training median, subtracted from other tumors), the same offset smoothed over 20 abundance bins, correlation alignment (CORAL) with Ledoit–Wolf covariance [56, 57], and per-sample quantile mapping [58], with per-miRNA location-scale alignment and ComBat [59] with the TCGA training set as reference batch [60] and no covariates as established references (Table S85; ComBat estimated on the whole cohort is reported separately). Methods using a calibration set were evaluated only on CPTAC-3 tumors outside it, with random calibration sets of 5–400 tumors, sets of one or two types, sets dominated (80%) by one type, and leave-one-type-out designs. Offsets were also applied to retrained models and to raw miRNA LR, and correcting only the k most shifted or k random miRNAs tested feature specificity (Table S66). Probability averaging was also compared with weights derived from an out-of-distribution (OOD) score (1 minus the TCGA-validation percentile of the Mahalanobis distance to the nearest class centroid), an OOD gate that drops a layer above the 99th TCGA percentile, and entropy weights, all fitted on TCGA only (Table S54). Labels were used only to construct these designs and to score predictions. Because CPTAC-3 had already informed the investigation, these analyses are hypothesis-generating, not an independent validation.

### Feature attribution

SHapley Additive exPlanations (SHAP) [61] were computed with expected gradients [62] through each frozen single-omics encoder into the LR decision score of the true class (200 training background samples, 64 draws per sample; median completeness error 0.047–0.061), ranked by mean absolute attribution per class, and mapped to gene names with GENCODE v36 [63]. Because absolute attributions to the true-class score include evidence against other classes, one feature can rank highly for several classes. Predefined tissue markers (Table S40) were counted descriptively. Cross-cohort stability was measured with gradient × (input − TCGA training median) rankings on TCGA and CPTAC-3 (Table S71).

### Software

Analyses used Python 3.12 with TensorFlow/Keras [64, 65], scikit-learn [66], XGBoost [38], Optuna [43], imbalanced-learn [36], NumPy, pandas and SciPy [67–69], Matplotlib and Seaborn [70, 71], and PyTorch for MOGONET and the VAE re-implementation [17, 72], on an Ubuntu workstation with an NVIDIA RTX 4080 SUPER (16 GB), 64 GB RAM and an Intel Core i9-14900K; the full triple-omics MOGONET model was trained on an NVIDIA H100 (80 GB) at the Texas Advanced Computing Center. Seeds were fixed for partitions, VAE training, classifier fits, MOGONET and bootstraps; split identifiers, selected hyperparameters and predictions are provided because GPU training and Optuna searches are not bitwise repeatable.

## Results

The main evidence on reliability comes from the grouped partitions. Across five patient-grouped partitions, DNAm + RNA and triple-omics VAE + LR models reached mean CPTAC-3 macro F1-scores of 0.925 and 0.928, against 0.811 for RNA VAE + LR and 0.929 for raw RNA LR; the fused VAE representations were less variable than the RNA VAE representation but did not exceed the raw RNA reference in mean. The sample-level benchmark of the saved models is presented first for continuity with CancerNet and the numbered model inventory.

### Within-TCGA discrimination in the sample-level reference benchmark

On the original test set (Table 2; Fig. 3; Tables S1–S35), the 28 decoupled models reached accuracies of 0.942–0.969 and macro F1-scores of 0.928–0.962. Single layers reached 0.928–0.938 (DNAm), 0.936–0.940 (RNA) and 0.929–0.937 (miRNA), dual-omics models 0.945–0.959 and triple-omics models 0.953–0.962.

**Figure 3.**
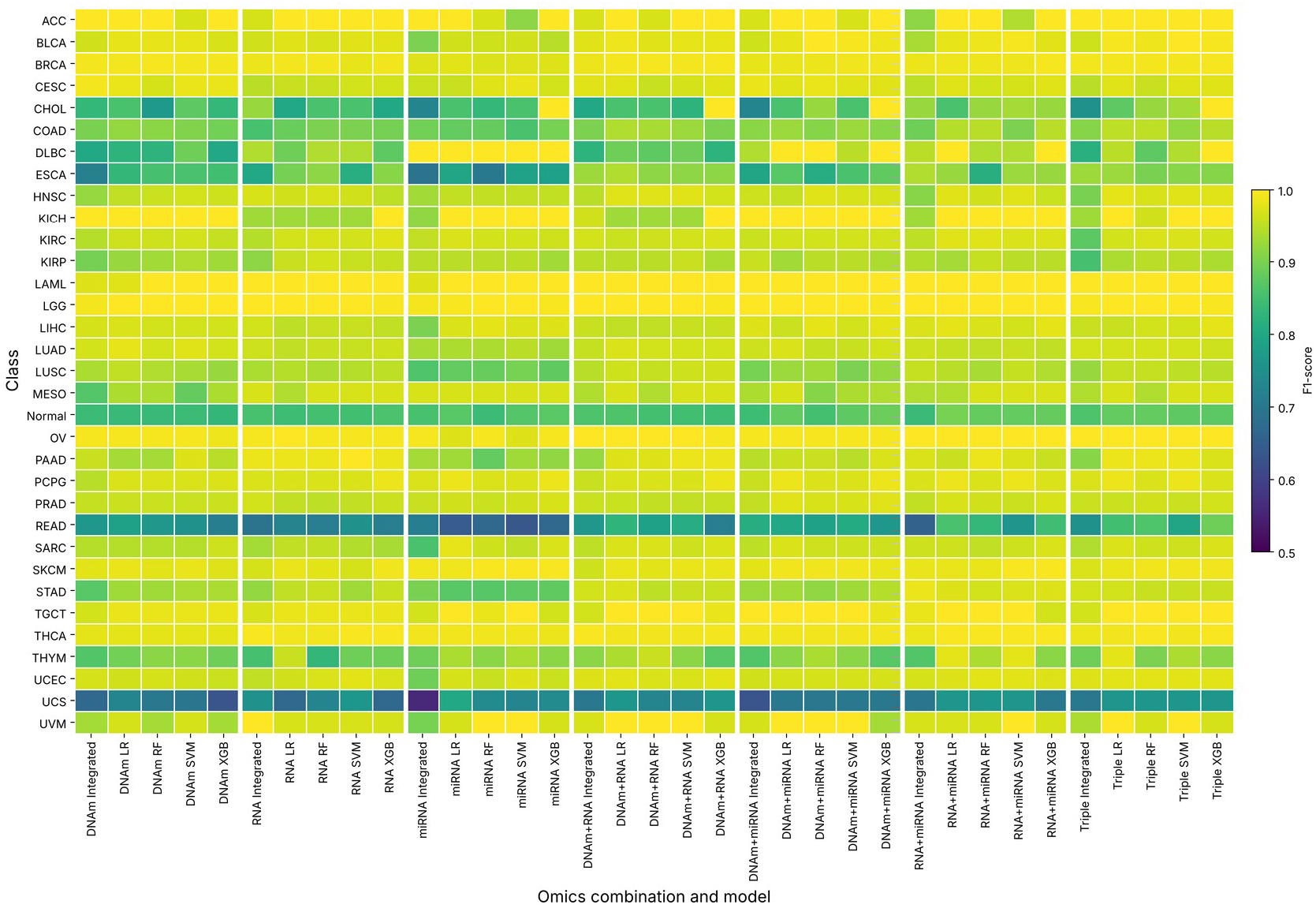
Per-class F1-score of the 35 saved models on the TCGA test set (2,063 samples): the integrated VAE-classifier and the four decoupled classifiers for each omics combination (values in Tables S1–S35).

**Table 2.** Original TCGA test performance.

| **Omics** | **Model** | **Accuracy [95% CI]** | **Macro F1-score [95% CI]** | **Weighted F1-score** |
|---|---|---|---|---|
| DNAm | Integrated VAE | 0.943 [0.933-0.952] | 0.918 [0.898-0.933] | 0.942 |
| DNAm | Logistic Regression | 0.955 [0.946-0.963] | 0.936 [0.921-0.951] | 0.955 |
| DNAm | Random Forest | 0.953 [0.945-0.962] | 0.932 [0.915-0.946] | 0.953 |
| DNAm | SVM | 0.955 [0.946-0.963] | 0.938 [0.923-0.951] | 0.955 |
| DNAm | XGBoost | 0.950 [0.941-0.958] | 0.928 [0.909-0.943] | 0.950 |
| RNA | Integrated VAE | 0.946 [0.937-0.955] | 0.933 [0.918-0.945] | 0.947 |
| RNA | Logistic Regression | 0.954 [0.946-0.963] | 0.936 [0.922-0.950] | 0.955 |
| RNA | Random Forest | 0.956 [0.947-0.964] | 0.940 [0.924-0.953] | 0.956 |
| RNA | SVM | 0.954 [0.946-0.963] | 0.940 [0.925-0.953] | 0.954 |
| RNA | XGBoost | 0.957 [0.949-0.965] | 0.939 [0.923-0.952] | 0.957 |
| miRNA | Integrated VAE | 0.928 [0.918-0.938] | 0.906 [0.885-0.921] | 0.927 |
| miRNA | Logistic Regression | 0.947 [0.937-0.955] | 0.937 [0.923-0.950] | 0.947 |
| miRNA | Random Forest | 0.942 [0.932-0.951] | 0.929 [0.913-0.942] | 0.942 |
| miRNA | SVM | 0.945 [0.936-0.954] | 0.933 [0.919-0.946] | 0.946 |
| miRNA | XGBoost | 0.945 [0.936-0.954] | 0.937 [0.924-0.949] | 0.945 |
| DNAm + RNA | Integrated VAE | 0.955 [0.946-0.964] | 0.935 [0.918-0.950] | 0.955 |
| DNAm + RNA | Logistic Regression | 0.966 [0.958-0.973] | 0.953 [0.938-0.965] | 0.966 |
| DNAm + RNA | Random Forest | 0.961 [0.953-0.969] | 0.945 [0.930-0.958] | 0.961 |
| DNAm + RNA | SVM | 0.962 [0.954-0.970] | 0.947 [0.934-0.960] | 0.963 |
| DNAm + RNA | XGBoost | 0.960 [0.952-0.968] | 0.947 [0.933-0.960] | 0.960 |
| DNAm + miRNA | Integrated VAE | 0.951 [0.941-0.959] | 0.930 [0.911-0.945] | 0.951 |
| DNAm + miRNA | Logistic Regression | 0.960 [0.952-0.968] | 0.949 [0.935-0.961] | 0.960 |
| DNAm + miRNA | Random Forest | 0.959 [0.951-0.967] | 0.948 [0.933-0.960] | 0.959 |
| DNAm + miRNA | SVM | 0.959 [0.950-0.967] | 0.945 [0.930-0.958] | 0.959 |
| DNAm + miRNA | XGBoost | 0.961 [0.952-0.968] | 0.950 [0.937-0.961] | 0.961 |
| RNA + miRNA | Integrated VAE | 0.950 [0.941-0.959] | 0.935 [0.920-0.948] | 0.950 |
| RNA + miRNA | Logistic Regression | 0.968 [0.961-0.975] | 0.959 [0.946-0.970] | 0.968 |
| RNA + miRNA | Random Forest | 0.964 [0.956-0.971] | 0.954 [0.940-0.966] | 0.964 |
| RNA + miRNA | SVM | 0.965 [0.958-0.972] | 0.956 [0.943-0.967] | 0.965 |
| RNA + miRNA | XGBoost | 0.967 [0.959-0.974] | 0.956 [0.942-0.967] | 0.966 |
| RNA + miRNA + DNAm | Integrated VAE | 0.942 [0.933-0.952] | 0.922 [0.906-0.938] | 0.943 |
| RNA + miRNA + DNAm | Logistic Regression | 0.969 [0.961-0.976] | 0.960 [0.948-0.971] | 0.969 |
| RNA + miRNA + DNAm | Random Forest | 0.967 [0.959-0.974] | 0.953 [0.938-0.966] | 0.967 |
| RNA + miRNA + DNAm | SVM | 0.966 [0.958-0.973] | 0.958 [0.945-0.969] | 0.966 |
| RNA + miRNA + DNAm | XGBoost | 0.968 [0.961-0.975] | 0.962 [0.951-0.971] | 0.968 |

RNA + miRNA exceeded the better single layer for every classifier (q ≤ 0.004; Table S44), whereas triple omics did not significantly exceed RNA + miRNA (p ≥ 0.09). The four classifier families differed by at most 0.010 within each combination. Integrated VAE heads scored 0.906–0.935; because their fitting and tuning differed, this difference is examined with matched controls below.

Residual errors concentrated among neighboring types, principally COAD/READ and LUAD/LUSC, and in the pooled Normal class (F1-score 0.83–0.90; 44% of its errors assigned to PRAD). Excluding the 154 shared-patient test samples changed every macro F1-score by at most 0.004 (Table S43), with no accuracy gain on shared-patient samples (Table S53), and patient-level bootstrap intervals were similar (Table S58). Most Normal test samples (59 of 78) came from patients represented in training or validation, so Normal-class scores on this split are not patient-independent. These checks do not make the saved models patient-independent; the grouped partitions below do.

### Transfer of the saved models to CPTAC-3 and GEO

Re-processing 256 TCGA test samples with the external pipeline reproduced 94–100% of predictions (macro F1 change ≤0.024 for decoupled models; Table S78). On the TCGA test samples of the seven CPTAC-3 types, the saved models scored 0.945–0.982; on the 993 CPTAC-3 tumors, transfer depended strongly on modality (Table 3; Fig. 4). RNA LR reached 0.968 (95% CI 0.956–0.979), statistically equivalent to its TCGA score within ±0.02 (−0.007, 90% CI −0.020 to 0.007; Table S58), whereas RNA XGBoost fell to 0.838. DNAm models fell to 0.809–0.825 and unadjusted miRNA models to 0.628–0.691. DNAm + RNA models reached 0.886–0.946 and triple-omics models 0.857–0.925, above the integrated triple-omics head (0.803). Scores varied little across 20 balanced subsets (SD ≤ 0.014; Table S47).

**Figure 4.**
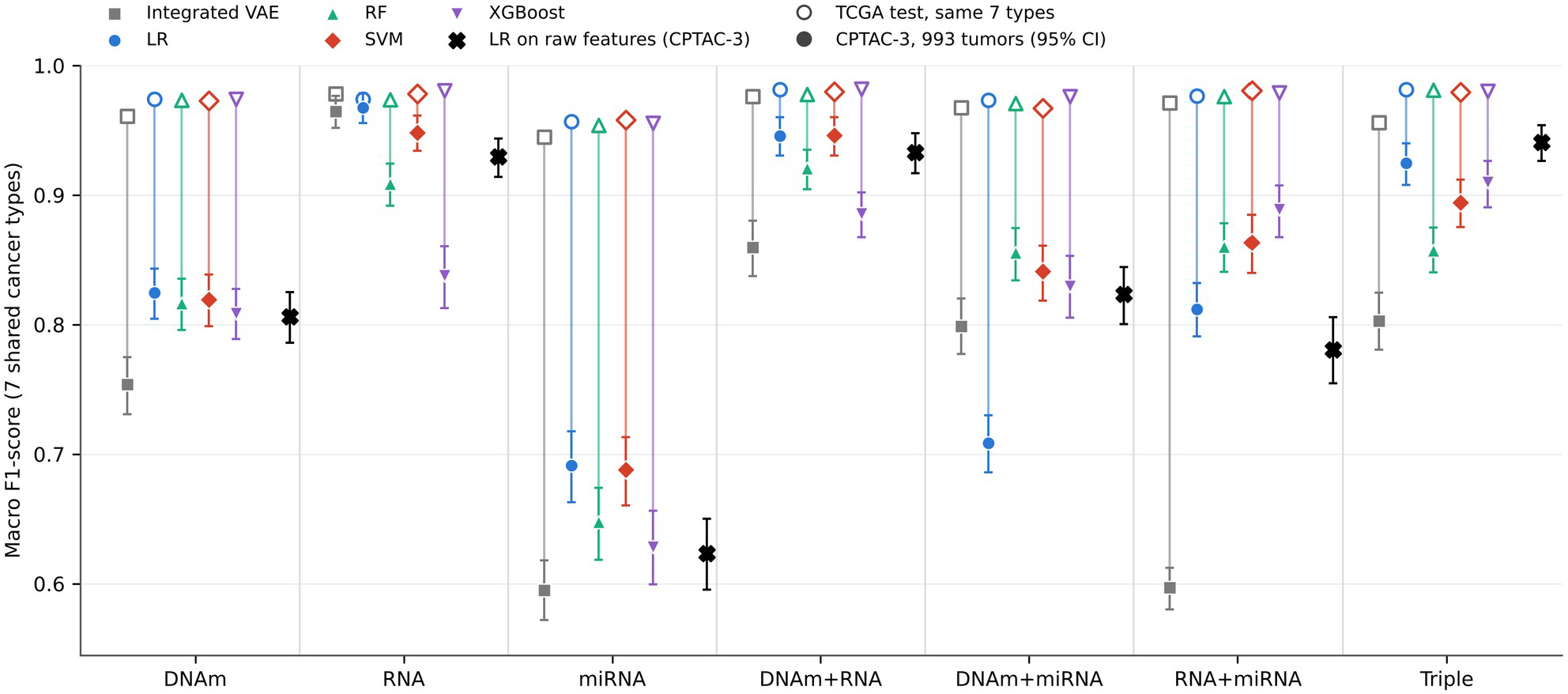
Macro F1-score of every saved model over the seven cancer types shared with CPTAC-3, on the TCGA test samples of these types (open markers) and on all 993 CPTAC-3 tumors (filled markers, 95% bootstrap CIs). Black crosses: logistic regression on raw features (combinations by probability averaging) on CPTAC-3 (values in Tables 3, 6 and S46). Variation across retrained models is shown in Fig. 6.

**Table 3.** Frozen-model performance on CPTAC-3 solid tumors.

| **Omics** | **Model** | **TCGA macro F1 (7 types)** | **CPTAC-3 macro F1 [95% CI]** | **CPTAC-3 balanced accuracy [95% CI]** | **Change [95% CI]** |
|---|---|---|---|---|---|
| DNAm | Integrated VAE | 0.961 | 0.754 [0.731-0.775] | 0.728 [0.702-0.751] | -0.207 [-0.235 to -0.181] |
| DNAm | Logistic Regression | 0.974 | 0.825 [0.805-0.843] | 0.814 [0.791-0.835] | -0.149 [-0.173 to -0.128] |
| DNAm | Random Forest | 0.973 | 0.817 [0.796-0.835] | 0.813 [0.790-0.835] | -0.157 [-0.180 to -0.134] |
| DNAm | SVM | 0.973 | 0.819 [0.799-0.838] | 0.807 [0.783-0.829] | -0.154 [-0.177 to -0.133] |
| DNAm | XGBoost | 0.974 | 0.809 [0.789-0.828] | 0.813 [0.791-0.833] | -0.165 [-0.188 to -0.143] |
| RNA | Integrated VAE | 0.978 | 0.965 [0.952-0.977] | 0.965 [0.951-0.977] | -0.013 [-0.030 to 0.002] |
| RNA | Logistic Regression | 0.974 | 0.968 [0.956-0.979] | 0.963 [0.949-0.976] | -0.007 [-0.023 to 0.009] |
| RNA | Random Forest | 0.974 | 0.909 [0.892-0.924] | 0.877 [0.858-0.897] | -0.065 [-0.085 to -0.045] |
| RNA | SVM | 0.978 | 0.948 [0.934-0.962] | 0.924 [0.904-0.944] | -0.030 [-0.048 to -0.013] |
| RNA | XGBoost | 0.981 | 0.838 [0.813-0.860] | 0.782 [0.757-0.807] | -0.143 [-0.170 to -0.118] |
| miRNA | Integrated VAE | 0.945 | 0.595 [0.572-0.618] | 0.551 [0.525-0.576] | -0.350 [-0.379 to -0.323] |
| miRNA | Logistic Regression | 0.957 | 0.691 [0.663-0.718] | 0.625 [0.601-0.648] | -0.265 [-0.298 to -0.233] |
| miRNA | Random Forest | 0.954 | 0.648 [0.619-0.674] | 0.571 [0.546-0.595] | -0.306 [-0.340 to -0.275] |
| miRNA | SVM | 0.958 | 0.688 [0.660-0.713] | 0.626 [0.601-0.651] | -0.270 [-0.302 to -0.241] |
| miRNA | XGBoost | 0.956 | 0.628 [0.599-0.656] | 0.573 [0.549-0.597] | -0.327 [-0.361 to -0.295] |
| DNAm + RNA | Integrated VAE | 0.976 | 0.860 [0.837-0.880] | 0.791 [0.767-0.816] | -0.116 [-0.141 to -0.094] |
| DNAm + RNA | Logistic Regression | 0.981 | 0.946 [0.930-0.960] | 0.933 [0.915-0.950] | -0.036 [-0.053 to -0.019] |
| DNAm + RNA | Random Forest | 0.978 | 0.921 [0.905-0.935] | 0.891 [0.872-0.909] | -0.057 [-0.076 to -0.039] |
| DNAm + RNA | SVM | 0.980 | 0.946 [0.931-0.960] | 0.931 [0.912-0.948] | -0.034 [-0.051 to -0.017] |
| DNAm + RNA | XGBoost | 0.982 | 0.886 [0.868-0.902] | 0.877 [0.857-0.897] | -0.097 [-0.117 to -0.077] |
| DNAm + miRNA | Integrated VAE | 0.967 | 0.799 [0.777-0.820] | 0.781 [0.756-0.805] | -0.169 [-0.194 to -0.144] |
| DNAm + miRNA | Logistic Regression | 0.974 | 0.709 [0.686-0.730] | 0.679 [0.657-0.699] | -0.265 [-0.290 to -0.241] |
| DNAm + miRNA | Random Forest | 0.971 | 0.855 [0.834-0.874] | 0.797 [0.772-0.821] | -0.115 [-0.141 to -0.092] |
| DNAm + miRNA | SVM | 0.967 | 0.841 [0.818-0.861] | 0.777 [0.752-0.802] | -0.126 [-0.153 to -0.102] |
| DNAm + miRNA | XGBoost | 0.976 | 0.830 [0.805-0.853] | 0.782 [0.757-0.806] | -0.147 [-0.174 to -0.121] |
| RNA + miRNA | Integrated VAE | 0.971 | 0.597 [0.580-0.612] | 0.552 [0.531-0.571] | -0.375 [-0.394 to -0.355] |
| RNA + miRNA | Logistic Regression | 0.977 | 0.812 [0.791-0.832] | 0.757 [0.736-0.779] | -0.164 [-0.188 to -0.142] |
| RNA + miRNA | Random Forest | 0.976 | 0.860 [0.841-0.878] | 0.816 [0.794-0.838] | -0.116 [-0.138 to -0.094] |
| RNA + miRNA | SVM | 0.981 | 0.864 [0.840-0.885] | 0.811 [0.788-0.835] | -0.117 [-0.143 to -0.094] |
| RNA + miRNA | XGBoost | 0.979 | 0.889 [0.867-0.908] | 0.842 [0.819-0.865] | -0.090 [-0.114 to -0.068] |
| RNA + miRNA + DNAm | Integrated VAE | 0.956 | 0.803 [0.781-0.825] | 0.747 [0.721-0.774] | -0.153 [-0.181 to -0.127] |
| RNA + miRNA + DNAm | Logistic Regression | 0.981 | 0.925 [0.908-0.940] | 0.889 [0.868-0.909] | -0.057 [-0.076 to -0.039] |
| RNA + miRNA + DNAm | Random Forest | 0.981 | 0.857 [0.840-0.875] | 0.823 [0.804-0.842] | -0.124 [-0.143 to -0.105] |
| RNA + miRNA + DNAm | SVM | 0.980 | 0.894 [0.875-0.912] | 0.847 [0.825-0.869] | -0.085 [-0.107 to -0.066] |
| RNA + miRNA + DNAm | XGBoost | 0.980 | 0.910 [0.890-0.926] | 0.869 [0.847-0.891] | -0.070 [-0.093 to -0.050] |

**Performance on all 993 eligible CPTAC-3 tumors of seven cancer types (LAML scored separately; Table S82) compared with the TCGA test samples of the same seven types (608 samples). Macro F1-scores and balanced accuracies are computed over the seven types, with 95% CIs from 2,000 class-stratified bootstrap resamples; Change is the CPTAC-3 minus the TCGA macro F1-score, with a 95% CI from independent bootstraps of both sets. Results on the balanced subset of 70 tumors per type are given in Table S47.**

Per-class recall (Table 4) located the failures. DNAm errors concentrated in lung histology (LUAD recall 0.44, mostly called LUSC), and unadjusted miRNA failed for LUSC (0.15), PAAD (0.30) and STAD (0.19), mostly called ESCA. Excluding 21 CPTAC-3 KIRC-labeled tumors with other clinical diagnoses (15 oncocytomas) changed macro F1 by at most 0.006 (Table S79). In GEO (Tables S39, S41, S57), DNAm models matched TCGA recall in five of nine cohorts (LIHC, PRAD, BRCA, STAD, COAD: 84–98%), but lung histology again shifted (GSE66836 LUAD recall 0.12–0.20). RNA models separated LUAD and LUSC in GSE81089 (macro F1 0.95–0.97), and PAAD was difficult in both modalities (recall 26–82%). GEO RNA results are conditional on the missing 57.5% of genes, whose removal from TCGA samples changed target-class recall by −0.095 to +0.068 (Table S80).

**Table 4.** External recall of shared cancer types.

| **Class** | **DNAm** | **RNA** | **miRNA** | **DNAm + RNA** | **DNAm + miRNA** | **RNA + miRNA** | **RNA + miRNA + DNAm** |
|---|---|---|---|---|---|---|---|
| KIRC | T 0.96 / C 0.84 / G 0.70 | T 0.95 / C 0.98 / G 0.93 | T 0.98 / C 0.92 | T 0.95 / C 0.96 | T 0.97 / C 0.91 | T 0.98 / C 0.94 | T 0.97 / C 0.92 |
| LUAD | T 0.99 / C 0.44 / G 0.20-0.99 | T 0.99 / C 0.96 / G 0.99 | T 0.98 / C 0.97 | T 0.99 / C 0.92 | T 0.98 / C 0.67 | T 0.98 / C 0.97 | T 0.99 / C 0.96 |
| LUSC | T 0.94 / C 0.93 / G 0.02 | T 0.91 / C 0.96 / G 0.88 | T 0.85 / C 0.15 | T 0.94 / C 0.99 | T 0.92 / C 0.90 | T 0.92 / C 0.82 | T 0.93 / C 0.96 |
| PAAD | T 0.97 / C 0.74 / G 0.57 | T 1.00 / C 0.97 / G 0.82 | T 0.92 / C 0.30 | T 1.00 / C 0.78 | T 0.97 / C 0.03 | T 0.94 / C 0.11 | T 1.00 / C 0.80 |
| SKCM | T 0.99 / C 0.97 | T 0.98 / C 0.93 | T 1.00 / C 0.91 | T 0.99 / C 0.97 | T 1.00 / C 0.96 | T 0.99 / C 0.93 | T 0.99 / C 0.97 |
| STAD | T 0.89 / C 0.89 / G 0.91 | T 0.95 / C 0.96 | T 0.86 / C 0.19 | T 0.95 / C 0.95 | T 0.91 / C 0.38 | T 0.97 / C 0.55 | T 0.95 / C 0.64 |
| UCEC | T 0.97 / C 0.90 | T 0.97 / C 0.98 | T 0.99 / C 0.93 | T 0.99 / C 0.97 | T 0.99 / C 0.91 | T 0.99 / C 0.98 | T 0.99 / C 0.97 |

For the saved models, adding a layer raised TCGA macro F1 in 35 of 36 cases, but on CPTAC-3 adding RNA improved 11 of 12 models, adding DNAm improved 7 and adding unadjusted miRNA lowered 7 (Fig. 5; Table S48). Saved triple-omics LR therefore scored below saved RNA LR externally (0.925 vs. 0.968; difference 0.043, 95% CI 0.028–0.059; Table S49). These contrasts depend on single checkpoints, which motivated the repeated and grouped analyses.

**Figure 5.**
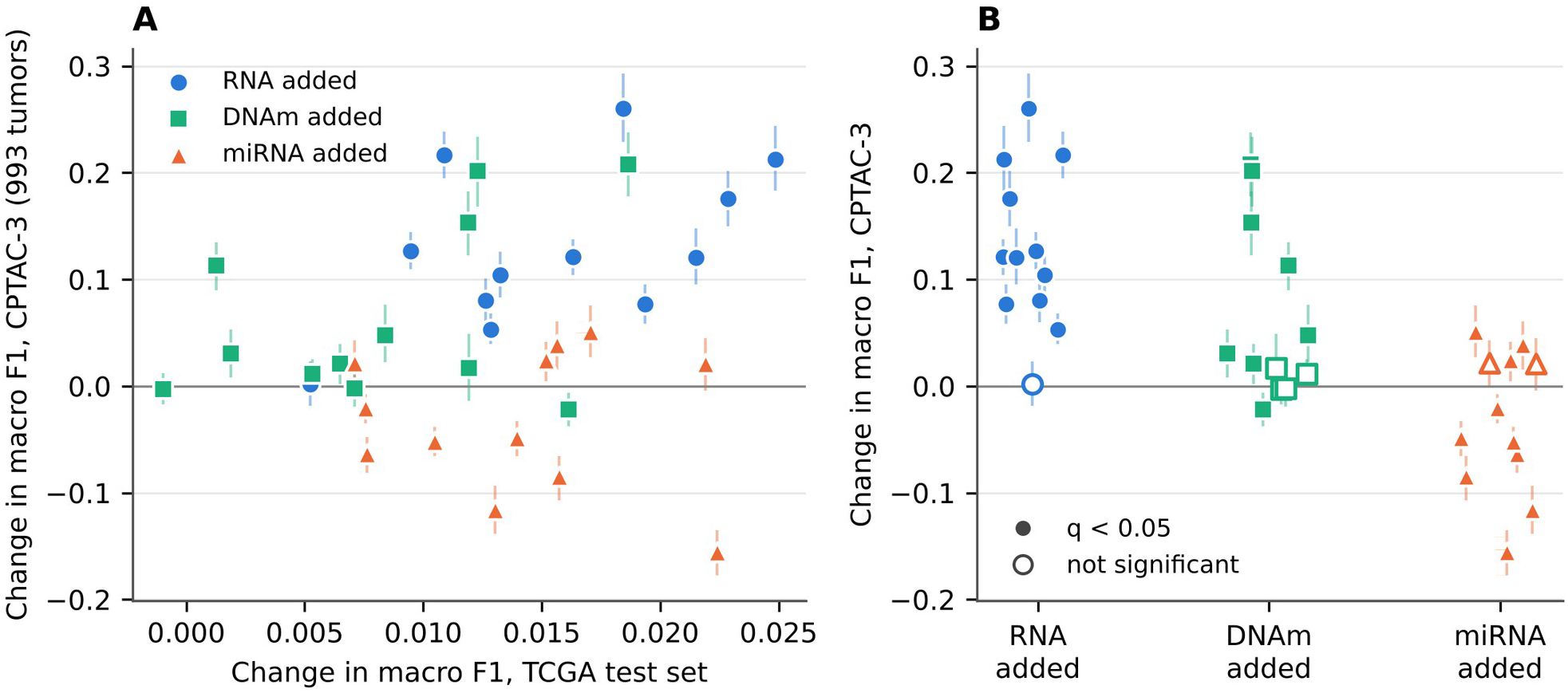
Change in macro F1-score when one omics layer is added to a single- or dual-omics combination (36 additions: three layers, three base combinations, four classifiers) for the saved models. (A) Change on the TCGA test set against change on CPTAC-3, with 95% paired-bootstrap CIs. (B) Change on CPTAC-3 by added layer; filled markers, q < 0.05 after Benjamini–Hochberg adjustment (Table S48).

### Repeated training and grouped partitions

Patient-grouped partitions gave TCGA macro F1-scores similar to the original split (RNA 0.942 ± 0.005; triple omics 0.956 ± 0.005), whereas holding out tissue source sites lowered them (RNA 0.871 ± 0.037; triple omics 0.898 ± 0.040; Table 5). Internal estimates for new institutions are therefore about 0.06–0.07 lower than the sample-level benchmark suggests.

**Table 5.** Performance across seeds and grouped partitions.

| **Omics and model** | **Original split, 10 seeds: TCGA** | **Original split: CPTAC-3 (range)** | **Original split: 10-seed ensemble, CPTAC-3** | **5 patient-grouped splits: TCGA** | **5 patient-grouped splits: CPTAC-3 (range)** | **5 site-grouped splits: TCGA** | **5 site-grouped splits: CPTAC-3 (range)** |
|---|---|---|---|---|---|---|---|
| DNAm | 0.936 ± 0.003 | 0.842 ± 0.027 (0.795-0.881) | 0.845 | 0.936 ± 0.005 | 0.817 ± 0.012 (0.806-0.838) | 0.864 ± 0.039 | 0.819 ± 0.044 (0.767-0.866) |
| DNAm, shared CpG clusters | 0.932 ± 0.002 | 0.865 ± 0.017 (0.833-0.881) | - | 0.932 ± 0.006 | 0.844 ± 0.025 (0.805-0.864) | 0.862 ± 0.038 | 0.831 ± 0.006 (0.824-0.838) |
| RNA | 0.940 ± 0.003 | 0.836 ± 0.087 (0.661-0.936) | 0.928 | 0.942 ± 0.005 | 0.811 ± 0.096 (0.723-0.943) | 0.871 ± 0.037 | 0.784 ± 0.081 (0.695-0.893) |
| miRNA | 0.928 ± 0.005 | 0.669 ± 0.075 (0.530-0.802) | 0.717 | 0.931 ± 0.007 | 0.526 ± 0.068 (0.440-0.622) | 0.863 ± 0.021 | 0.538 ± 0.084 (0.410-0.628) |
| DNAm + RNA | 0.951 ± 0.004 | 0.937 ± 0.013 (0.914-0.956) | 0.954 | 0.953 ± 0.004 | 0.925 ± 0.021 (0.890-0.945) | 0.885 ± 0.041 | 0.913 ± 0.035 (0.856-0.939) |
| DNAm + miRNA | 0.945 ± 0.003 | 0.877 ± 0.034 (0.803-0.929) | 0.906 | 0.951 ± 0.005 | 0.788 ± 0.042 (0.729-0.823) | 0.893 ± 0.024 | 0.768 ± 0.090 (0.658-0.873) |
| RNA + miRNA | 0.949 ± 0.003 | 0.861 ± 0.063 (0.722-0.932) | 0.899 | 0.949 ± 0.006 | 0.817 ± 0.082 (0.682-0.899) | 0.882 ± 0.035 | 0.804 ± 0.045 (0.752-0.844) |
| Triple omics | 0.954 ± 0.002 | 0.941 ± 0.021 (0.903-0.966) | 0.957 | 0.956 ± 0.005 | 0.928 ± 0.017 (0.903-0.948) | 0.898 ± 0.040 | 0.905 ± 0.034 (0.852-0.937) |
| Triple omics, shared CpG clusters | 0.955 ± 0.003 | 0.941 ± 0.012 (0.920-0.959) | - | 0.955 ± 0.003 | 0.926 ± 0.013 (0.914-0.948) | 0.898 ± 0.038 | 0.903 ± 0.026 (0.879-0.944) |
| Triple omics, probability average | 0.953 ± 0.003 | 0.941 ± 0.012 (0.927-0.966) | 0.960 | 0.955 ± 0.004 | 0.922 ± 0.025 (0.895-0.951) | 0.898 ± 0.022 | 0.911 ± 0.031 (0.861-0.936) |
| DNAm, classification head | 0.893 ± 0.017 | 0.811 ± 0.055 (0.690-0.873) | - | 0.907 ± 0.013 | 0.771 ± 0.037 (0.713-0.806) | 0.847 ± 0.025 | 0.779 ± 0.054 (0.699-0.842) |
| RNA, classification head | 0.907 ± 0.026 | 0.689 ± 0.172 (0.367-0.925) | - | 0.927 ± 0.008 | 0.605 ± 0.055 (0.551-0.668) | 0.854 ± 0.026 | 0.600 ± 0.083 (0.481-0.711) |
| miRNA, classification head | 0.885 ± 0.022 | 0.568 ± 0.108 (0.373-0.723) | - | 0.912 ± 0.008 | 0.511 ± 0.066 (0.432-0.580) | 0.840 ± 0.017 | 0.563 ± 0.120 (0.406-0.705) |
| RNA, LR on 10,000 raw genes | 0.951 (single model) | 0.930 (single model) | - | 0.943 ± 0.004 | 0.929 ± 0.024 (0.896-0.950) | 0.882 ± 0.042 | 0.905 ± 0.028 (0.857-0.926) |

**Table 6.** Alternative representations and classifier comparisons.

| **Omics** | **Model** | **Features** | **TCGA macro F1 [95% CI]** | **CPTAC-3 macro F1, 993 tumors [95% CI]** |
|---|---|---|---|---|
| DNAm | Logistic Regression on CancerNet VAE latents (reference) | 100 per layer | 0.936 [0.921-0.951] | 0.825 [0.805-0.843] |
| RNA | Logistic Regression on CancerNet VAE latents (reference) | 100 per layer | 0.936 [0.922-0.950] | 0.968 [0.956-0.979] |
| miRNA | Logistic Regression on CancerNet VAE latents (reference) | 100 per layer | 0.937 [0.923-0.950] | 0.691 [0.663-0.718] |
| DNAm + RNA | Logistic Regression on CancerNet VAE latents (reference) | 100 per layer | 0.953 [0.938-0.965] | 0.946 [0.930-0.960] |
| RNA + miRNA + DNAm | Logistic Regression on CancerNet VAE latents (reference) | 100 per layer | 0.960 [0.948-0.971] | 0.925 [0.908-0.940] |
| RNA + miRNA + DNAm | Logistic Regression on VAE latents without classification head | 100 per layer | 0.926 | - |
| RNA + miRNA + DNAm | MLP on VAE latents | 100 per layer | 0.956 [0.942-0.969] | 0.933 [0.917-0.947] |
| DNAm + RNA | MOGONET | 1,000 per layer | 0.934 [0.918-0.949] | 0.901 [0.882-0.920] |
| RNA + miRNA + DNAm | MOGONET (fusion layer of 1,089 units) | 1,000 per layer | 0.928 [0.908-0.944] | 0.689 [0.670-0.708] |
| RNA | PCA (100 components) and Logistic Regression | 100 per layer | 0.927 | 0.858 |
| RNA + miRNA + DNAm | PCA (100 components) and Logistic Regression | 100 per layer | 0.948 | 0.689 |
| RNA + miRNA + DNAm | MOFA+ (25 factors) and Logistic Regression | 25 factors | 0.854 | 0.654 |
| RNA | Logistic Regression without VAE | 10,000 most variable | 0.951 [0.937-0.963] | 0.930 [0.914-0.944] |
| DNAm | Logistic Regression without VAE | 20,000 most variable | 0.934 [0.918-0.948] | 0.806 [0.786-0.825] |
| miRNA | Logistic Regression without VAE | 1,881 (all) | 0.918 [0.899-0.932] | 0.623 [0.595-0.650] |
| DNAm + RNA | Logistic Regression without VAE, probability average | as above | 0.955 [0.940-0.966] | 0.933 [0.917-0.948] |
| RNA + miRNA + DNAm | Logistic Regression without VAE, probability average | as above | 0.955 [0.942-0.966] | 0.941 [0.926-0.954] |
| RNA + miRNA + DNAm | Logistic Regression without VAE, concatenated features | 31,881 | 0.960 [0.948-0.970] | 0.833 [0.811-0.853] |

Externally, single-layer VAE models were unstable (Table 5; Fig. 6). On the original split, ten RNA VAE models with internal scores of 0.937–0.944 scored 0.661–0.936 on CPTAC-3 (0.836 ± 0.087), and the RNA head varied even more (0.367–0.925). Internal scores did not identify the runs that transferred well (Table S60), and external head scores fluctuated more over epochs 100–200 than validation scores (Fig. S2).

**Figure 6.**
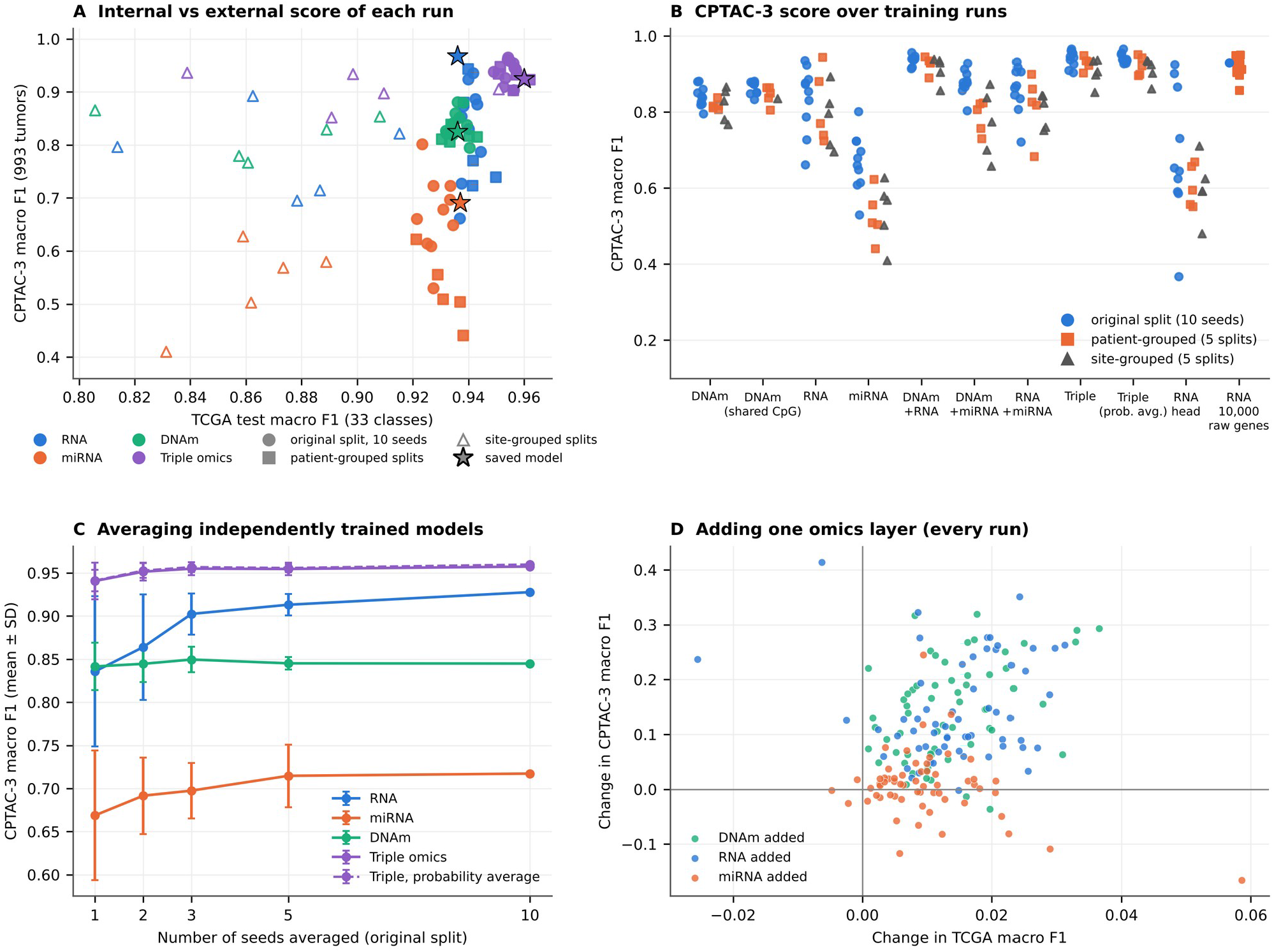
External performance of retrained models: ten seeds on the original split (circles), five patient-grouped partitions (squares) and five tissue-source-site-grouped partitions (triangles), with logistic regression fitted on training latent vectors. (A) TCGA against CPTAC-3 macro F1-score of every run; stars, saved models. (B) CPTAC-3 macro F1-score by omics combination, for the probability-averaged triple-omics model, the RNA classification head and logistic regression on the 10,000 most variable genes. (C) CPTAC-3 macro F1-score of ensembles averaging the probabilities of 1–10 seeds (mean ± SD). (D) Change in macro F1-score on TCGA and CPTAC-3 when one layer is added, for every run and base combination (Table 5; Tables S59–S62).

Instability persisted in PyTorch and with batch normalization, larger batches, AdamW and KL annealing (Tables S60, S83). The saved RNA LR (0.968) lay above all ten retrained runs; its Optuna tuning and refitting on training plus validation data differ from the retraining protocol, so it should be regarded as one favorable realization.

Combining DNAm with RNA reduced this instability. DNAm + RNA and triple-omics models reached 0.937 ± 0.013 and 0.941 ± 0.021 on the original split, and 0.925 ± 0.021 and 0.928 ± 0.017 across patient-grouped partitions. On site-grouped partitions they reached 0.913 ± 0.035 and 0.905 ± 0.034, whereas RNA VAE models reached 0.811 ± 0.096 (patient-grouped) and 0.784 ± 0.081 (site-grouped). Over all 20 runs, triple omics exceeded RNA by 0.112 (95% CI 0.072–0.152; higher in 18 of 20 runs; Wilcoxon p < 0.001) and DNAm by 0.099 (0.083–0.114; 20 of 20; p < 0.001), and DNAm + RNA exceeded RNA by 0.112 (0.073– 0.150; p < 0.001). On the original split, the between-run SD of RNA was 4.1 times that of triple omics (bootstrap 95% CI 2.0–8.6) and 7.0 times that of DNAm + RNA (5.5–10.2). The SD ratio of DNAm to triple omics (1.3; 0.7–2.9) did not differ clearly from one. Adding miRNA to DNAm + RNA changed CPTAC-3 macro F1 by 0.000 (−0.008 to 0.009; higher in 10 of 20 runs; p = 0.97). Across run-level additions, adding DNAm or RNA raised the CPTAC-3 score in 117 of 120 cases, whereas adding miRNA raised the TCGA score in 57 of 60 cases but the CPTAC-3 score in only 35 (Fig. 6D; Table S62). Internal gains (at most 0.059) did not predict external gains. Averaging the probabilities of independently trained models improved stability further: the ten-seed ensemble scored 0.928 for RNA, 0.845 for DNAm, 0.717 for miRNA and 0.957 for triple omics, and ensembles of three seeds gave 0.902 ± 0.024 for RNA (Fig. 6C; Table S61).

Raw RNA LR reached similar external scores with similar spread: 0.929 ± 0.024 on patient-grouped and 0.905 ± 0.028 on site-grouped partitions (Table 5). The grouped results therefore show that integration stabilizes the VAE representations, not that it outperforms a well-regularized linear model on the most informative layer.

### Comparison with alternative representations

On the original split (Table 6), raw-feature LR scored 0.951, 0.934 and 0.918 within TCGA and 0.930, 0.806 and 0.623 on CPTAC-3 for RNA, DNAm and miRNA (Table S46). Concatenating the 31,881 raw features reached 0.960 internally but 0.833 externally, whereas equal probability averaging reached 0.955 and 0.941, matching both the ten-seed triple-omics VAE mean (0.941) and the saved VAE probability average (0.942; paired difference 0.001, 95% CI −0.010 to 0.013). Raw-feature probability averaging of DNAm + RNA reached 0.933. The VAE representations thus made feature-level concatenation work (0.941 vs. 0.833), but did not improve on probability-level fusion of linear models.

An MLP on the frozen latent vectors followed the same pattern as the classical classifiers (triple omics 0.956 internally and 0.933 externally). MOGONET reached 0.902–0.934 internally; on CPTAC-3 its DNAm + RNA model reached 0.901 and its triple-omics model 0.689 with the reduced fusion layer (full layer: 0.916 internally, 0.602 on the balanced subset; Table S67). The 25-factor MOFA+ reference scored 0.751–0.874 internally and 0.417–0.801 externally (Table S86). PCA with LR matched VAE accuracy internally (0.910– 0.957) and transferred better for RNA on the original split (0.858 vs. 0.665 for the re-implemented VAE), but worse for DNAm, miRNA and triple omics (Table S52). These comparisons are conditional on the tested configurations, notably MOGONET’s feature selection and fusion size and the number of MOFA+ factors.

### Contributions of the loss, the fusion level and the downstream classifier

Removing the decoder, the KL term or both barely changed internal triple-omics LR scores (0.952–0.954) but lowered mean CPTAC-3 scores over five seeds from 0.948 (range 0.926–0.961) to 0.916, 0.857 and 0.770 (0.603–0.903), with parallel losses for each single layer (Table 7; Table S63). Removing the classification head lowered internal LR scores (0.798–0.926 vs. 0.936–0.960; paired bootstrap p < 0.001 for each combination). Under these settings, the classification head shaped class separation, whereas removing the reconstruction and KL terms lowered mean external transfer, with overlapping ranges over five seeds.

**Table 7.** Ablations of representation, fusion and downstream fitting.

| **Analysis** | **Model** | **TCGA macro F1** | **CPTAC-3 macro F1 (993 tumors)** |
|---|---|---|---|
| Loss components (5 seeds, LR) | Triple omics: VAE (classification head, decoder, KL term) | 0.953 (0.949-0.956) | 0.948 (0.926-0.961) |
|  | Triple omics: without decoder | 0.954 (0.949-0.957) | 0.916 (0.854-0.944) |
|  | Triple omics: without KL term | 0.952 (0.950-0.955) | 0.857 (0.687-0.953) |
|  | Triple omics: without decoder and KL term | 0.952 (0.950-0.956) | 0.770 (0.603-0.903) |
|  | RNA: VAE (classification head, decoder, KL term) | 0.942 (0.940-0.944) | 0.861 (0.787-0.924) |
|  | RNA: without decoder | 0.939 (0.933-0.942) | 0.845 (0.743-0.885) |
|  | RNA: without KL term | 0.936 (0.930-0.940) | 0.843 (0.775-0.922) |
|  | RNA: without decoder and KL term | 0.933 (0.926-0.941) | 0.733 (0.648-0.840) |
|  | miRNA: VAE (classification head, decoder, KL term) | 0.929 (0.923-0.934) | 0.696 (0.609-0.802) |
|  | miRNA: without decoder | 0.930 (0.922-0.935) | 0.643 (0.582-0.713) |
|  | miRNA: without KL term | 0.916 (0.910-0.920) | 0.489 (0.382-0.599) |
|  | miRNA: without decoder and KL term | 0.915 (0.910-0.923) | 0.458 (0.366-0.600) |
|  | DNAm: VAE (classification head, decoder, KL term) | 0.937 (0.934-0.939) | 0.858 (0.838-0.881) |
|  | DNAm: without decoder | 0.935 (0.928-0.940) | 0.835 (0.778-0.881) |
|  | DNAm: without KL term | 0.928 (0.923-0.934) | 0.829 (0.812-0.853) |
|  | DNAm: without decoder and KL term | 0.925 (0.913-0.931) | 0.810 (0.792-0.824) |
| Early vs. late fusion, triple omics (5 seeds) | Early fusion, 100-dimensional latent space: integrated head | 0.905 (0.877-0.927) | 0.615 (0.457-0.868) |
|  | Early fusion, 100-dimensional latent space: LR on its latent vectors | 0.950 (0.947-0.956) | 0.822 (0.601-0.934) |
|  | Early fusion, 300-dimensional latent space: integrated head | 0.930 (0.914-0.943) | 0.753 (0.657-0.856) |
|  | Early fusion, 300-dimensional latent space: LR on its latent vectors | 0.950 (0.947-0.952) | 0.840 (0.800-0.871) |
|  | Late fusion, 3 x 100 dimensions: LR | 0.953 (0.949-0.956) | 0.948 (0.926-0.961) |
| Latent vector (10 seeds, LR) | RNA: z = μ + σ (CancerNet) | 0.940 ± 0.003 | 0.836 ± 0.087 |
|  | RNA: z = μ (posterior mean) | 0.941 ± 0.004 | 0.838 ± 0.087 |
|  | Triple omics: z = μ + σ (CancerNet) | 0.954 ± 0.002 | 0.941 ± 0.021 |
|  | Triple omics: z = μ (posterior mean) | 0.953 ± 0.002 | 0.943 ± 0.019 |
| DNAm features (10 seeds, LR) | DNAm: all 24,565 clusters | 0.936 ± 0.003 | 0.842 ± 0.027 |
|  | DNAm: 5,327 clusters on both arrays | 0.932 ± 0.002 | 0.865 ± 0.017 |
| Decoupling with the same training data (saved VAEs) | DNAm: integrated head / LR, training set only | 0.918 / 0.937 | 0.754 / 0.822 |
|  | RNA: integrated head / LR, training set only | 0.933 / 0.936 | 0.965 / 0.966 |
|  | miRNA: integrated head / LR, training set only | 0.906 / 0.937 | 0.595 / 0.653 |

With identical classifier grids, latent late fusion exceeded early fusion in 16 of 16 internal and 15 of 16 external comparisons (Table S51). Over five seeds, triple-omics early fusion reached mean external LR scores of 0.822 (100 dimensions) and 0.840 (300 dimensions), against 0.948 for three concatenated 100-dimensional representations, with similar internal scores (0.950–0.953; Table 7). Matching dimensionality therefore did not remove the advantage, although it does not match parameter counts or balance reconstruction across modalities.

LR fitted on training samples only still matched or exceeded the integrated head on the same single-omics encoders, internally (DNAm 0.937 vs. 0.918; RNA 0.936 vs. 0.933; miRNA 0.937 vs. 0.906) and externally (DNAm 0.822 vs. 0.754; RNA 0.966 vs. 0.965; miRNA 0.653 vs. 0.595), so the advantage of the decoupled classifiers is not explained by the additional validation samples used in the saved refits. Regularization strength mattered. Refitting triple-omics LR on training plus validation data with C = 0.01 largely kept external performance (0.954 to 0.935). Weaker regularization (C ≥ 0.1) raised the share of coefficient weight on the miRNA block (0.33 to 0.39–0.43) and lowered CPTAC-3 scores to 0.75–0.89 without changing TCGA scores (Tables S74, S75).

### Platform-compatible methylation features, latent extraction and RNA normalization

The DNAm latent space encoded the array type completely (balanced accuracy 1.00, also within each of the ten classes with both arrays in the test set; Table S68), although the missingness pattern alone carried little class information (TCGA macro F1 0.106, with OV the only class recalled in about half of cases). Restricting DNAm to the 5,327 clusters measured on both arrays left internal performance nearly unchanged (ten seeds 0.932 vs. 0.936). It improved external DNAm transfer on the original split (0.865 ± 0.017 vs. 0.842 ± 0.027), patient-grouped partitions (0.844 vs. 0.817) and site-grouped partitions (0.831 ± 0.006 vs. 0.819 ± 0.044). Combined with RNA and miRNA, it transferred as well as the full representation with smaller spread (0.941 ± 0.012 vs. 0.941 ± 0.021; Table 5; Table S56). The posterior mean z = μ changed mean scores by at most 0.001 internally and 0.005 externally (Table 7; Table S50).

For RNA, every library-size normalization lowered external LR performance: 0.930 with log2(count + 1) versus 0.791 with log2(CPM + 1), and 0.793–0.810 versus 0.894 on protein-coding genes for CPM, TPM, TMM, upper-quartile, DESeq2, rank and z-score normalization, with similar internal scores (0.946–0.950; Tables S76, S84). TMM, upper-quartile and DESeq2 normalization also lowered miRNA LR from 0.633 to 0.548–0.567 (Table S84). TCGA RNA-seq libraries were mostly poly(A)-selected (32,081 of 33,227 files) and all CPTAC-3 libraries were rRNA-depleted (Table S87), with fewer counts (median 40 vs. 55 million), more detected genes (47,592 vs. 32,031) and a smaller protein-coding share (0.91 vs. 0.97; Table S77).

Because validation tuning selected different regularization strengths (C = 0.01 vs. 0.1) and variable-gene sets for the two transformations, this result does not show that unnormalized counts are generally preferable.

Training the largest VAE (RNA, 60,483 features) took about 2.4 s per epoch, or 8 min for 200 epochs, with 7.9 GB peak GPU memory; one 10-fold cross-validated LR trial on the triple-omics latent vectors took about 41 s. These are measured component costs, not an end-to-end efficiency comparison.

### Molecular and technical correlates of external failure

CPTAC-3 miRNA profiles detected more precursors than TCGA (median 450 vs. 386 at RPM ≥ 1), the 20 most abundant TCGA miRNAs accounted for 49% rather than 82% of reads, and mid-abundance miRNAs were 1.6–1.9 log2 units higher, with feature-specific differences up to 6 log2 units (Fig. 7; Table S55). Nearly all TCGA miRNA libraries came from one center (11,082 of 11,441 files), whereas most CPTAC-3 files came from another (2,659 of 2,969) and used NEXTflex small-RNA kits, whose randomized adapters alter abundance profiles [73, 74], or total-RNA libraries (Tables S72, S73). Protocol and cancer type were confounded (all STAD and most SKCM tumors used total-RNA libraries), and low recall occurred with both protocols, so the data support a protocol-associated shift rather than an effect of a specific kit.

**Figure 7.**
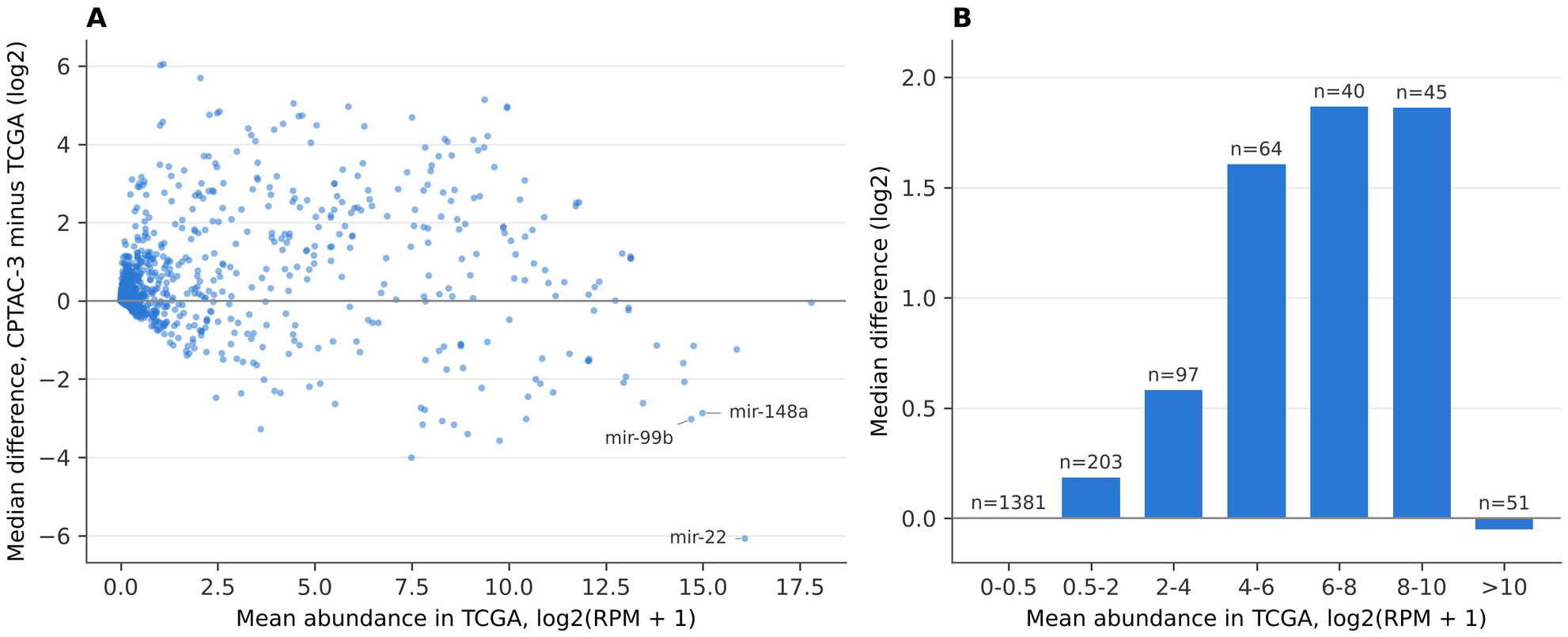
miRNA abundance shift between CPTAC-3 and TCGA tumors of the same seven cancer types. (A) Median difference of each miRNA against its mean TCGA abundance. (B) Median difference by TCGA abundance bin, with the number of miRNAs per bin.

Adding the observed per-miRNA median shift to TCGA test samples lowered miRNA LR from 0.957 to 0.767, close to its CPTAC-3 score of 0.691, whereas the same shifts on random miRNAs lowered it only to 0.936 (Fig. 8D; Table S66). Correcting only the 100 most shifted miRNAs raised the CPTAC-3 score to 0.902 (random 100: 0.718). Within TCGA, the attribution magnitude of a miRNA correlated with its shift (Spearman ρ = 0.75; Table S71), and a classifier trained within CPTAC-3 separated the seven types from miRNA alone (cross-validated macro F1 0.969). The tumor-type information was therefore present in CPTAC-3; the shift affected features the classifier relied on. In scaled input space, RNA and miRNA centroids shifted by similar multiples of the median between-type distance (2.2 and 2.1), but the RNA latent space absorbed most of the shift (0.23; 98% of samples nearest their own class centroid) whereas the miRNA latent space retained more (0.50; 87%).

**Figure 8.**
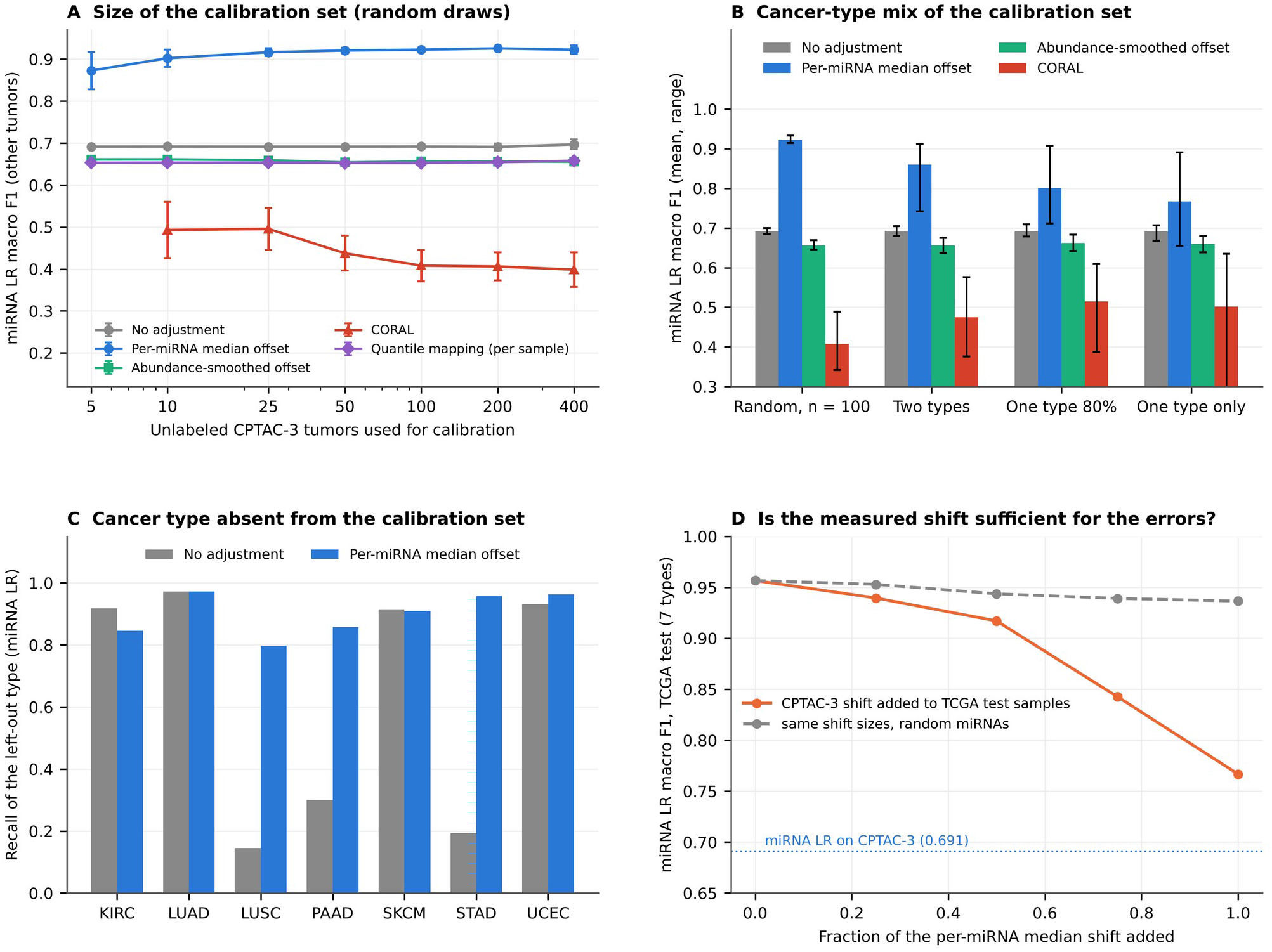
Exploratory cohort-level adjustment of the miRNA layer (saved models, CPTAC-3). (A) Macro F1-score of miRNA logistic regression on CPTAC-3 tumors not used for calibration against the number of unlabeled calibration tumors, for the per-miRNA median offset and three other adjustments. (B) Calibration sets of 100 random tumors, two cancer types, one dominant type (80%) or one type only (mean and range). (C) Recall of each type when the offset was estimated on the other six types. (D) The observed per-miRNA shift (orange) or the same shifts assigned to random miRNAs (grey) added in increasing fractions to TCGA test samples; dotted line, CPTAC-3 score of the same model (Table 8; Tables S65, S66). Labels defined the composition-controlled subsets but were not used to estimate offsets.

**Table 8.** Probability fusion and exploratory target-cohort adjustment.

| **Adjustment** | **Model** | **TCGA macro F1** | **CPTAC-3 macro F1** |
|---|---|---|---|
| Probability averaging, saved classifiers | Logistic Regression, RNA + miRNA + DNAm: concatenated / probability average | 0.960 / 0.953 | 0.925 / 0.942 |
|  | Logistic Regression, RNA + miRNA: concatenated / probability average | 0.959 / 0.952 | 0.812 / 0.851 |
|  | SVM, RNA + miRNA + DNAm: concatenated / probability average | 0.958 / 0.949 | 0.894 / 0.886 |
|  | Random Forest, RNA + miRNA + DNAm: concatenated / probability average | 0.953 / 0.955 | 0.857 / 0.942 |
|  | XGBoost, RNA + miRNA + DNAm: concatenated / probability average | 0.962 / 0.955 | 0.910 / 0.945 |
| Probability averaging, re-trained models | Triple omics, 10 seeds: concatenated / probability average | 0.954 ± 0.002 / 0.953 ± 0.003 | 0.941 ± 0.021 / 0.941 ± 0.012 |
|  | Triple omics, 5 patient-grouped splits: concatenated / probability average | 0.956 ± 0.005 / 0.955 ± 0.004 | 0.928 ± 0.017 / 0.922 ± 0.025 |
| Probability averaging, raw features | Triple omics: concatenated / probability average | 0.960 / 0.955 | 0.833 / 0.941 |
| Per-miRNA offset, held-out halves (saved models: 10 repetitions; re-trained models: 5 per run) | Saved miRNA LR: none / offset | - | 0.691 ± 0.011 / 0.923 ± 0.007 |
|  | Saved RNA + miRNA LR: none / offset | - | 0.809 / 0.955 |
|  | Saved triple-omics LR: none / offset | - | 0.922 ± 0.006 / 0.951 ± 0.007 |
|  | Re-trained miRNA LR, 10 seeds: none / offset | - | 0.663 ± 0.078 / 0.920 ± 0.008 |
|  | Re-trained triple-omics LR, 10 seeds: none / offset | - | 0.938 ± 0.022 / 0.956 ± 0.008 |
|  | Re-trained miRNA LR, 5 patient-grouped splits: none / offset | - | 0.523 ± 0.069 / 0.922 ± 0.004 |
|  | Re-trained triple-omics LR, 5 patient-grouped splits: none / offset | - | 0.925 ± 0.020 / 0.951 ± 0.007 |
|  | Raw-feature miRNA LR: none / offset | - | 0.622 / 0.888 |
| Offset by calibration set (saved models; miRNA LR / triple-omics LR) | Calibration on 10 random tumors | - | 0.902 (0.843-0.924) / 0.952 |
|  | Calibration on 100 random tumors | - | 0.923 (0.914-0.933) / 0.953 |
|  | Calibration on two cancer types (50 tumors) | - | 0.860 (0.742-0.912) / 0.952 |
|  | Calibration on one dominant type (80%) | - | 0.802 (0.712-0.908) / 0.949 |
|  | Calibration on one cancer type | - | 0.767 (0.655-0.891) / 0.949 |
|  | No adjustment | - | 0.692 / 0.925 |
| Other adjustments (100 random tumors; miRNA LR / triple-omics LR) | Offset smoothed by abundance | - | 0.656 / 0.922 |
|  | CORAL | - | 0.408 / 0.909 |
|  | Per-sample quantile mapping (no calibration set) | - | 0.653 / 0.921 |

**Target labels were used for scoring and construction of stratified or composition-controlled calibration subsets but not as adjustment inputs. Probability averaging: class probabilities of the single-omics classifiers averaged instead of concatenating their latent vectors or features. Per-miRNA offset: median of each miRNA in unlabeled CPTAC-3 calibration tumors minus its median in the TCGA training set, subtracted from the other tumors; held-out halves stratified by type, or calibration sets of the stated size and composition (mean and range over repetitions). LR, Logistic Regression. Full-cohort and held-out-half scores are not directly interchangeable.**

For DNAm, the 200 clusters that best separated LUAD and LUSC in TCGA were well measured externally and kept their direction (r = 0.95 in CPTAC-3, 0.96 in GSE39279), but their contrast shrank (mean absolute β difference 0.013 and 0.006 vs. 0.030; Table S56). Marker-based non-malignant content was higher in CPTAC-3 for six of seven types and higher in DNAm misclassifications (median 1.43 vs. 0.79; q < 0.001; Table S69), consistent with a purity effect [75] but not a direct measurement of purity.

### Probability fusion and exploratory adjustment of the miRNA layer

Equal probability averaging, which needs no target samples, raised saved triple-omics LR from 0.925 to 0.942 (95% CI 0.927–0.956) and improved 10 of 16 saved fused models while lowering four, mostly SVM (Table 8; Table S45). Across ten retrained runs, it matched latent concatenation in mean (0.941) with smaller spread (SD 0.012 vs. 0.021). Weights from an out-of-distribution score did not consistently improve on equal weights (Table S54), although the score flagged the shifted layer: 57% of CPTAC-3 miRNA latent vectors lay beyond the 99th TCGA-validation percentile, against 14% for RNA, 6% for DNAm and about 1% of TCGA test samples.

Per-miRNA median offsets estimated on unlabeled calibration halves raised saved miRNA LR on the disjoint halves from 0.691 to 0.923 and triple-omics LR from 0.922 to 0.951 (Table 8). Mean miRNA LR also improved in retrained models (original split 0.663 to 0.920; patient-grouped 0.523 to 0.922; site-grouped 0.540 to 0.913) and for raw miRNA features (0.622 to 0.888; Table S64). ComBat and per-miRNA location-scale alignment gave similar scores (0.918–0.920; Table S85), so the offset demonstrates recoverable information rather than a better correction method. Ten random calibration tumors recovered most of the gain (0.902 ± 0.020), but calibration sets with one or two cancer types gave 0.767 and 0.860, and calibration on STAD alone gave a slightly lower score than no adjustment (0.672 vs. 0.693; Fig. 8; Fig. S3; Table S65).

Abundance-smoothed offsets, quantile mapping and CORAL did not help.

### Feature attributions recover lineage markers and expose shortcuts

Gene-level SHAP attributions (Fig. 9; Figs. S4–S6) ranked 76 of 85 predefined RNA marker–class pairs, 29 of 30 miRNA pairs and 16 of 49 DNAm pairs in the top 5% of features (Table S40), including SFTPB, SFTPC and NKX2-1 for LUAD, TG for THCA, KLK3 for PRAD, miR-122 for LIHC and miR-205 for LUSC and CESC. The attributions also exposed features that reflect sample composition or technical factors rather than tumor type. A Y-chromosome cluster near TSPY8 was among the two most important DNAm features for seven classes, including the female-only CESC and OV, so sex is partly encoded as a proxy for class. Two unannotated GENCODE v22 loci (ENSG00000276924, ENSG00000277105) were the top RNA features for OV and STAD, and normal-tissue genes ranked first for some tumor types (INS for PAAD; surfactant genes for LUSC), indicating that non-malignant tissue contributes to some predictions. Attribution rankings were correlated between TCGA and CPTAC-3 (ρ = 0.93 for miRNA, 0.83 for RNA; Table S71).

**Figure 9.**
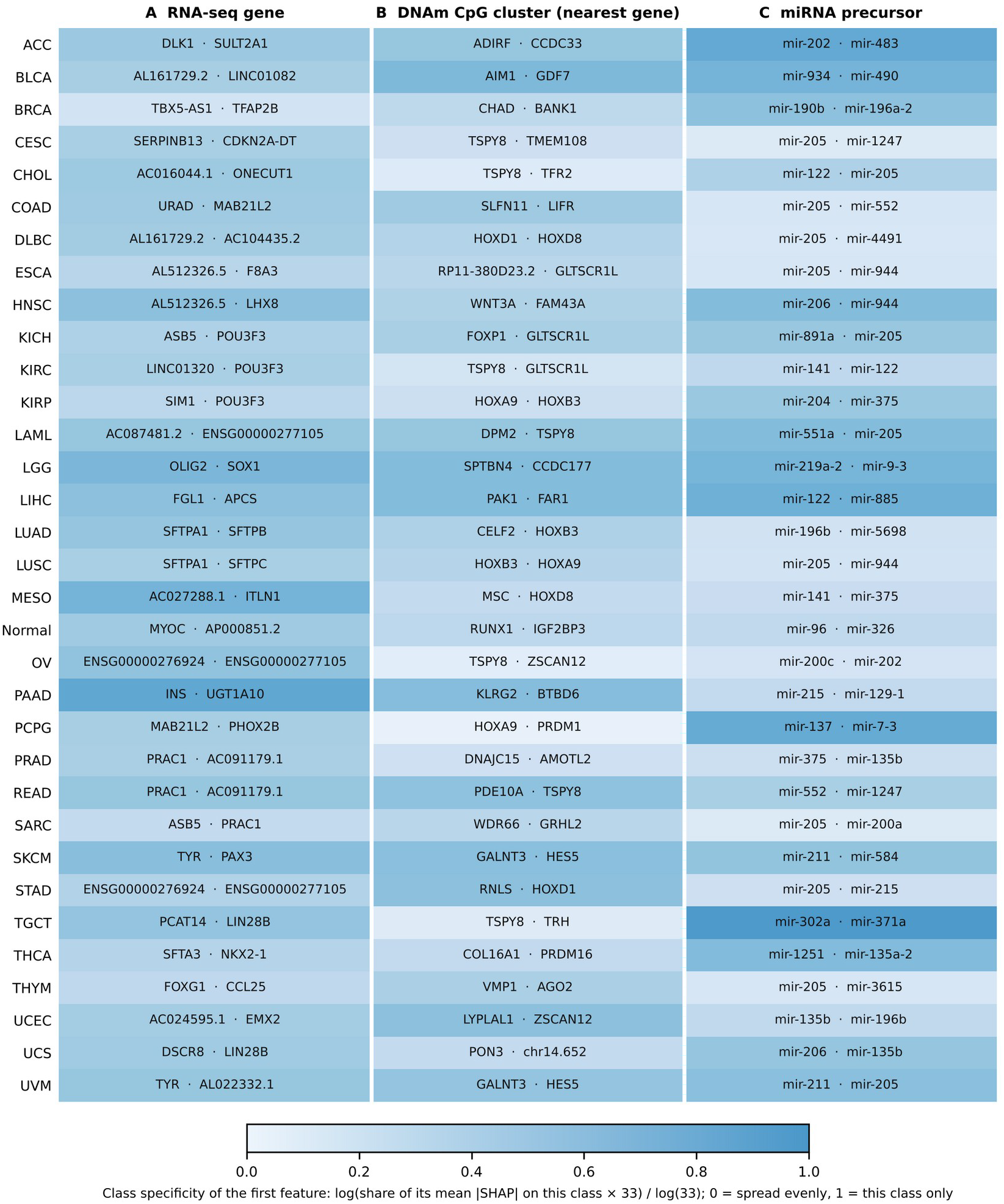
Gene-level SHAP attributions of the single-omics logistic regression models on the TCGA test set: the two features with the highest mean absolute attribution for each class, for (A) RNA-seq genes, (B) DNAm CpG clusters labeled by nearest gene and (C) miRNA precursors. Shading gives the class specificity of the first feature (0, spread evenly over the 33 classes; 1, this class only). Several top features are technical or non-tumor proxies, including the Y-chromosome locus TSPY8, unannotated legacy loci and normal-tissue genes (Results). Top-3 heatmaps are in Figs. S4–S6. Attributions describe model scores for the true class, not causal effects.

### Tumor-adjacent normal tissue and LAML

Of the 615 CPTAC-3 normal samples with all three layers, triple-omics LR and SVM called 88.1% and 90.6% Normal, and single-omics RNA and DNAm XGBoost each called 89.1% Normal, so integration did not clearly improve normal-tissue recognition (Table S81). Triple-omics LR called 0.6% of the 993 tumors Normal. Kidney and lung normal tissues were recognized at 0.90–1.00, but only 19% of pancreatic normal samples, most called PAAD. The 70 CPTAC-3 LAML profiles were recalled at 0.94–1.00 by every RNA-containing model and at 0.81–0.97 by decoupled DNAm and miRNA classifiers, against 0.66 and 0.06 for the integrated DNAm and miRNA heads (Table S82).

## Discussion

Each molecular layer carried strong tumor-type information within TCGA, and integration raised internal scores slightly. Outside TCGA, the picture differed by layer. Combining DNAm with RNA raised mean CPTAC-3 macro F1 by about 0.10 over either single VAE representation. It also narrowed the run-to-run variation of RNA, consistently across fixed-seed, patient-grouped and site-grouped designs. miRNA improved TCGA scores in nearly every run but added nothing externally once DNAm and RNA were present, and it harmed several saved models, because its abundance profile shifted between consortia. The value of an additional assay therefore depends on whether its discriminative features survive cohort shift, not on its internal contribution. These data alone do not justify acquiring an additional assay solely to improve transfer.

The largest single source of unreliability was the VAE representation itself. RNA VAE models with indistinguishable internal scores differed by up to 0.28 in external macro F1, consistent with underspecification [11]. The jointly trained classification head was the least stable predictor. Integration, ensembling and probability averaging each reduced this variation. A regularized LR on raw RNA features was, however, as accurate and nearly as stable externally as the integrated VAE representations, and probability averaging of raw-feature LR models matched the triple-omics VAE mean. The framework’s advantage in these experiments is therefore not higher external accuracy but compact, reusable per-modality representations that make feature-level concatenation and controlled component comparisons possible. Claims that a learned multi-omics representation improves generalization should be tested against such baselines under grouped partitions.

Within the VAE family, the controls identify which design choices matter. Separately fitted classifiers outperformed the joint head on identical encoders even without additional training data, late fusion outperformed early fusion at matched dimensionality, and removing reconstruction and KL terms degraded external transfer without changing internal scores. These results hold for CancerNet-derived settings; the early-fusion comparator used a reconstruction loss averaged over all features, in which RNA dominates, and modality-balanced early fusion, matched parameter counts and other multibranch designs such as CustOmics [76] were not tested. Strong regularization was also important, because weakly regularized refits shifted weight towards the miRNA block and lost external performance.

The external failures had identifiable technical correlates. For miRNA, sequencing center, library protocol and the shift-injection experiment together point to a protocol-associated shift, although protocol, consortium and cancer type were confounded and no paired-protocol experiment was available. A cohort-level median offset recovered most miRNA performance, comparable to ComBat, but depended on the cancer-type composition of the calibration set and was developed on the same cohort used for evaluation; it requires independent confirmation and cannot be applied to a single patient. For DNAm, a compressed LUAD–LUSC contrast and higher non-malignant content accompanied the lung errors. The attribution analysis showed that the models also use shortcuts: array type through zero-filled 27K clusters, sex through Y-chromosome clusters, unannotated legacy loci and normal-tissue genes. Restricting DNAm to shared clusters improved external transfer, and removing sex-chromosome features and legacy annotations should precede any clinical use.

This study has limitations. The saved models use a sample-level split with 154 shared-patient test samples; the grouped partitions use one seed each, and the repeated analyses use LR only. All matched multi-omics and miRNA external evaluation relied on CPTAC-3, which covers 7 of the 33 classes and was used repeatedly for exploratory comparisons, ablations and adjustment design, so it is not an untouched confirmatory cohort. The GEO cohorts mostly test recall of single types, and GEO RNA-seq covered fewer than half of the training genes. The primary DNAm representation retains zero-filled 27K clusters and sex-chromosome features, the RNA representation uses unnormalized counts whose behavior under protocol shift is not fully explained, raw-feature fusion was not evaluated on grouped partitions, and competing methods were not exhaustively tuned. Attribution rankings indicate associations, not validated biomarkers, and their stability across retraining was not assessed. TCGA SKCM is mostly metastatic whereas CPTAC-3 SKCM is primary, adjacent normal tissue is not a screening population, and clinical stage, benign mimics, cancers of unknown primary [77] and liquid biopsies were not evaluated.

## Conclusions

Modality-specific VAEs with a classification head and separately fitted classifiers provide a modular framework for measuring what each molecular layer contributes to cancer classification. Within TCGA, all layers and their combinations performed similarly. In independent tumors, combining methylation with expression stabilized the VAE representations and raised mean external performance, whereas adding miRNA gave no consistent external gain without cohort-level adjustment. Late fusion, separately fitted regularized classifiers and the full VAE objective outperformed the evaluated integrated and ablated alternatives, but regularized linear models on raw features matched the VAE representations in external performance. Patient- and site-grouped evaluation, repeated training, strong linear baselines, attribution checks for shortcuts and modality-resolved external testing should be standard when multi-omics cancer classifiers are assessed.

## List of abbreviations

CI, confidence interval; CORAL, correlation alignment; CPM, counts per million; CPTAC, Clinical Proteomic Tumor Analysis Consortium; DNAm, DNA methylation; GDC, Genomic Data Commons; GEO, Gene Expression Omnibus; GPU, graphics processing unit; KL, Kullback–Leibler; LR, logistic regression; miRNA, microRNA; MLP, multilayer perceptron; MOFA+, Multi-Omics Factor Analysis v2; OOD, out-of-distribution; PCA, principal component analysis; RPM, reads per million; SD, standard deviation; SHAP, SHapley Additive exPlanations; SMOTE, synthetic minority oversampling technique; SVM, support vector machine; TCGA, The Cancer Genome Atlas; TMM, trimmed mean of M-values; TPE, tree-structured Parzen estimator; TPM, transcripts per million; VAE, variational autoencoder. Cancer-type abbreviations are listed in Table 1.

## Declarations

### Ethics approval and consent to participate

Not applicable. This study used only publicly available, de-identified data from TCGA, CPTAC-3 and GEO.

### Consent for publication

Not applicable.

### Availability of data and materials

TCGA and CPTAC-3 data are available from the NIH Genomic Data Commons [26], and the GEO cohorts from the Gene Expression Omnibus [32] under the accession numbers listed in Table S39. All code used in this study, including the VAE and classifier models, external cohort processing and scoring, repeated training, ablations, adjustment analyses, figure scripts, split sample identifiers, selected hyperparameters, per-sample predictions and package versions, is available at https://github.com/K-Vashishth/Multi_Omics_Cancer_Classification_using_ML [78].

### Authors’ contributions

KV designed and implemented the pipeline, performed the analyses and external validation, and drafted the manuscript. RKA conceived and directed the study and revised the manuscript. Both authors read and approved the final manuscript.

## Acknowledgements

We thank Danyang Shao for providing the initial CancerNet code, for cleaning, organizing, and processing the TCGA data used in this study, for supervising the initial stages of this work, and for reviewing the manuscript. The authors acknowledge the Texas Advanced Computing Center (TACC) at The University of Texas at Austin for providing computational resources that have contributed to the research results reported within this paper.

## Additional files

**Additional file 1 (.xlsx):** Tables S1–S36. Per-class classification reports of the 35 saved models on the TCGA test set and per-class F1-scores.

**Additional file 2 (.docx):** Tables S37–S87. Abbreviations, hyperparameter search spaces, external cohorts and their results, statistical comparisons, representation and fusion controls, repeated and grouped training, cohort-shift and attribution analyses, adjustment sensitivity, preprocessing and platform analyses, adjacent normal tissue and LAML, and alternative baselines.

**Additional file 3 (.pdf):** Figures S1–S6. External cohort selection, training curves, single-type calibration of the miRNA adjustment, and gene-level attribution heatmaps.

