## Additional file 2 - Tables S37-S87 for "Multi-Omics Cancer Detection and Classification using Machine Learning"

**Table S37.** Abbreviations used in the text (cancer-type abbreviations are listed in Table 1).

| Abbreviation | Meaning |
| --- | --- |
| CI | confidence interval |
| CORAL | correlation alignment |
| CPM | counts per million |
| CPTAC | Clinical Proteomic Tumor Analysis Consortium |
| CUP | cancer of unknown primary |
| DNAm | DNA methylation |
| EPIC | Illumina Infinium MethylationEPIC BeadChip |
| GDC | Genomic Data Commons |
| GEO | Gene Expression Omnibus |
| GPU | graphics processing unit |
| KL | Kullback-Leibler |
| LR | Logistic Regression |
| miRNA | microRNA |
| MLP | multilayer perceptron |
| PCA | principal component analysis |
| RBF | radial basis function |
| RF | Random Forest |
| RPM | reads per million |
| SD | standard deviation |
| SHAP | SHapley Additive exPlanations |
| SMOTE | synthetic minority oversampling technique |
| SVM | support vector machine |
| TCGA | The Cancer Genome Atlas |
| TPE | tree-structured Parzen estimator |
| VAE | variational autoencoder |
| XGBoost | extreme gradient boosting |

**Table S38.** *Hyperparameter search spaces. The four classifiers were tuned with Optuna (TPE sampler, 100 trials, 10-fold cross-validation on the combined training and validation sets, macro F1-score); the MLP with 25 trials and 5-fold cross-validation.*

| **Classifier** | **Hyperparameter** | **Search space** |
| --- | --- | --- |
| Logistic Regression | penalty | L1, L2, elastic net |
|  | C | 0.01-100 (log) |
|  | max_iter | 100-1,000 |
|  | tol | 1 × 10⁻⁵-0.1 (log) |
|  | class_weight | none, balanced |
|  | solver | liblinear, saga (saga for elastic net) |
|  | l1_ratio (elastic net) | 0-1 |
| Random Forest | n_estimators | 100-1,000 |
|  | max_depth | 2-20 |
|  | min_samples_split | 2-20 |
|  | min_samples_leaf | 1-10 |
|  | max_features | 0.1-1.0 |
|  | bootstrap | true, false |
| SVM (standardization and SMOTE inside each fold) | kernel | linear, RBF, polynomial |
|  | C | 0.001-1,000 (log) |
|  | tol | 1 × 10⁻⁵-0.01 (log) |
|  | class_weight | none, balanced |
|  | shrinking | true, false |
|  | max_iter | 1,000-20,000 |
|  | gamma (RBF, polynomial) | 1 × 10⁻⁵-10 (log) |
|  | degree, coef0 (polynomial) | 2-5; 0-1 |
|  | SMOTE sampling strategy | auto, not majority, all |
|  | SMOTE k_neighbors | 1-5 |
| XGBoost | max_depth | 2-20 |
|  | learning_rate | 0.01-0.99 |
|  | n_estimators | 100-1,000 |
|  | subsample | 0.01-1.0 |
|  | colsample_bytree | 0.01-1.0 |
|  | min_child_weight | 1-10 |
|  | gamma | 0-10 |
| MLP | hidden layers | 128, 256, 512, 256-128, 512-256 units |
|  | alpha (L2) | 1 × 10⁻⁶-0.01 (log) |
|  | learning_rate_init | 1 × 10⁻⁴-0.01 (log) |
|  | batch_size | 32, 64, 128 |

**Table S39.** *Independent GEO cohorts used for external validation.*

| **Accession** | **Omics** | **Platform** | **Cancer types (tumors)** | **Tumors** |
| --- | --- | --- | --- | --- |
| GSE66836 | DNAm | GPL13534 | LUAD (164) | 164 |
| GSE39279 | DNAm | GPL13534 | LUAD (322), LUSC (122) | 444 |
| GSE49149 | DNAm | GPL13534 | PAAD (167) | 167 |
| GSE61441 | DNAm | GPL13534 | KIRC (46) | 46 |
| GSE56588 | DNAm | GPL13534 | LIHC (224) | 224 |
| GSE69914 | DNAm | GPL16304 | BRCA (308) | 308 |
| GSE76938 | DNAm | GPL13534 | PRAD (73) | 73 |
| GSE48684 | DNAm | GPL13534 | COAD (31) | 31 |
| GSE99111 | DNAm | GPL13534 | STAD (35) | 35 |
| GSE81089 | RNA-seq | RNA-seq (NCBI uniform counts) | LUAD (108), LUSC (67) | 175 |
| GSE79668 | RNA-seq | RNA-seq (NCBI uniform counts) | PAAD (51) | 51 |
| GSE124535 | RNA-seq | RNA-seq (NCBI uniform counts) | LIHC (35) | 35 |
| GSE254566 | RNA-seq | RNA-seq (NCBI uniform counts) | KIRC (57) | 57 |

**Table S40.** *Canonical tissue markers and their rank among all features of the single-omics Logistic Regression models (gene-level SHAP, TCGA test set). Top % is the rank as a percentage of all features.*

| **Omics** | **Class** | **Marker** | **Rank** | **Top %** |
| --- | --- | --- | --- | --- |
| RNA | ACC | NR5A1 | 3 | 0.01 |
| RNA | ACC | CYP11B1 | 4 | 0.01 |
| RNA | ACC | STAR | 39 | 0.07 |
| RNA | BLCA | UPK1B | 3 | 0.01 |
| RNA | BLCA | KRT20 | 14 | 0.02 |
| RNA | BLCA | GATA3 | 285 | 0.48 |
| RNA | BLCA | UPK2 | 463 | 0.78 |
| RNA | BRCA | TFF1 | 116 | 0.20 |
| RNA | BRCA | GATA3 | 445 | 0.75 |
| RNA | BRCA | ESR1 | 1780 | 3.00 |
| RNA | CESC | CDKN2A | 197 | 0.33 |
| RNA | CESC | KRT5 | 231 | 0.39 |
| RNA | CESC | TP63 | 3081 | 5.19 |
| RNA | CHOL | KRT19 | 2131 | 3.59 |
| RNA | CHOL | KRT7 | 13419 | 22.61 |
| RNA | COAD | CDX2 | 20 | 0.03 |
| RNA | COAD | CDX1 | 27 | 0.05 |
| RNA | COAD | VIL1 | 33 | 0.06 |
| RNA | COAD | CDH17 | 41 | 0.07 |
| RNA | DLBC | CD19 | 3097 | 5.22 |
| RNA | DLBC | MS4A1 | 11267 | 18.99 |
| RNA | DLBC | PTPRC | 35171 | 59.27 |
| RNA | HNSC | KRT5 | 12 | 0.02 |
| RNA | HNSC | TP63 | 1404 | 2.37 |
| RNA | KICH | PAX2 | 111 | 0.19 |
| RNA | KICH | PAX8 | 389 | 0.66 |
| RNA | KIRC | PAX2 | 53 | 0.09 |
| RNA | KIRC | CA9 | 97 | 0.16 |
| RNA | KIRC | PAX8 | 419 | 0.71 |
| RNA | KIRP | PAX2 | 19 | 0.03 |
| RNA | KIRP | PAX8 | 268 | 0.45 |
| RNA | LAML | MPO | 15000 | 25.28 |
| RNA | LAML | CD33 | 30362 | 51.16 |
| RNA | LAML | PTPRC | 37807 | 63.71 |
| RNA | LGG | OLIG2 | 1 | 0.00 |
| RNA | LGG | GFAP | 404 | 0.68 |
| RNA | LIHC | APOH | 32 | 0.05 |
| RNA | LIHC | ALB | 40 | 0.07 |
| RNA | LIHC | TTR | 51 | 0.09 |
| RNA | LIHC | APOA1 | 1545 | 2.60 |
| RNA | LUAD | SFTPB | 2 | 0.00 |
| RNA | LUAD | SFTPC | 3 | 0.01 |
| RNA | LUAD | NKX2-1 | 6 | 0.01 |
| RNA | LUAD | NAPSA | 47 | 0.08 |
| RNA | LUSC | KRT5 | 26 | 0.04 |
| RNA | LUSC | DSG3 | 41 | 0.07 |
| RNA | LUSC | SOX2 | 54 | 0.09 |
| RNA | LUSC | TP63 | 653 | 1.10 |
| RNA | MESO | CALB2 | 12 | 0.02 |
| RNA | MESO | WT1 | 41 | 0.07 |
| RNA | MESO | MSLN | 76 | 0.13 |
| RNA | OV | WT1 | 22 | 0.04 |
| RNA | OV | MUC16 | 95 | 0.16 |
| RNA | OV | PAX8 | 1421 | 2.39 |
| RNA | PAAD | PRSS1 | 69 | 0.12 |
| RNA | PAAD | KRT19 | 502 | 0.85 |
| RNA | PCPG | TH | 27 | 0.05 |
| RNA | PCPG | CHGA | 103 | 0.17 |
| RNA | PCPG | PNMT | 380 | 0.64 |
| RNA | PRAD | KLK3 | 4 | 0.01 |
| RNA | PRAD | KLK2 | 5 | 0.01 |
| RNA | PRAD | NKX3-1 | 221 | 0.37 |
| RNA | PRAD | AR | 13006 | 21.92 |
| RNA | READ | CDX2 | 9 | 0.02 |
| RNA | READ | CDX1 | 32 | 0.05 |
| RNA | READ | CDH17 | 458 | 0.77 |
| RNA | READ | VIL1 | 682 | 1.15 |
| RNA | SKCM | TYR | 1 | 0.00 |
| RNA | SKCM | MLANA | 23 | 0.04 |
| RNA | SKCM | PMEL | 184 | 0.31 |
| RNA | STAD | PGC | 24 | 0.04 |
| RNA | STAD | MUC5AC | 81 | 0.14 |
| RNA | STAD | TFF1 | 136 | 0.23 |
| RNA | STAD | GKN1 | 504 | 0.85 |
| RNA | TGCT | POU5F1 | 232 | 0.39 |
| RNA | TGCT | NANOG | 471 | 0.79 |
| RNA | THCA | TG | 69 | 0.12 |
| RNA | THCA | PAX8 | 348 | 0.59 |
| RNA | THCA | TPO | 2116 | 3.57 |
| RNA | UCEC | ESR1 | 270 | 0.45 |
| RNA | UCEC | PGR | 560 | 0.94 |
| RNA | UCEC | PAX8 | 1571 | 2.65 |
| RNA | UVM | TYR | 1 | 0.00 |
| RNA | UVM | MLANA | 59 | 0.10 |
| RNA | UVM | PMEL | 239 | 0.40 |
| DNAm | ACC | STAR | 1622 | 10.86 |
| DNAm | ACC | CYP11B1 | 7441 | 49.82 |
| DNAm | BLCA | GATA3 | 210 | 1.41 |
| DNAm | BLCA | UPK1B | 520 | 3.48 |
| DNAm | BLCA | KRT20 | 993 | 6.65 |
| DNAm | BLCA | UPK2 | 7309 | 48.94 |
| DNAm | BRCA | GATA3 | 508 | 3.40 |
| DNAm | BRCA | TFF1 | 1292 | 8.65 |
| DNAm | BRCA | ESR1 | 1941 | 13.00 |
| DNAm | CESC | TP63 | 368 | 2.46 |
| DNAm | CHOL | KRT7 | 339 | 2.27 |
| DNAm | COAD | CDX2 | 202 | 1.35 |
| DNAm | COAD | CDX1 | 1253 | 8.39 |
| DNAm | DLBC | CD19 | 8301 | 55.58 |
| DNAm | HNSC | TP63 | 4696 | 31.44 |
| DNAm | KICH | PAX2 | 45 | 0.30 |
| DNAm | KICH | PAX8 | 1855 | 12.42 |
| DNAm | KIRC | PAX2 | 41 | 0.27 |
| DNAm | KIRC | PAX8 | 393 | 2.63 |
| DNAm | KIRP | PAX2 | 12 | 0.08 |
| DNAm | KIRP | PAX8 | 3277 | 21.94 |
| DNAm | LAML | MPO | 3924 | 26.27 |
| DNAm | LGG | GFAP | 1823 | 12.21 |
| DNAm | LGG | OLIG2 | 6064 | 40.60 |
| DNAm | LIHC | APOA1 | 6272 | 42.00 |
| DNAm | LUAD | NKX2-1 | 4786 | 32.05 |
| DNAm | LUSC | SOX2 | 819 | 5.48 |
| DNAm | LUSC | TP63 | 4243 | 28.41 |
| DNAm | LUSC | DSG3 | 9936 | 66.53 |
| DNAm | MESO | WT1 | 179 | 1.20 |
| DNAm | MESO | MSLN | 8132 | 54.45 |
| DNAm | OV | WT1 | 90 | 0.60 |
| DNAm | OV | PAX8 | 3811 | 25.52 |
| DNAm | PCPG | TH | 4516 | 30.24 |
| DNAm | PCPG | CHGA | 8674 | 58.08 |
| DNAm | PCPG | PNMT | 11045 | 73.95 |
| DNAm | PRAD | AR | 1080 | 7.23 |
| DNAm | READ | CDX2 | 25 | 0.17 |
| DNAm | READ | CDX1 | 8248 | 55.23 |
| DNAm | SKCM | PMEL | 10351 | 69.31 |
| DNAm | STAD | PGC | 3308 | 22.15 |
| DNAm | STAD | TFF1 | 6132 | 41.06 |
| DNAm | TGCT | POU5F1 | 4626 | 30.97 |
| DNAm | THCA | TPO | 204 | 1.37 |
| DNAm | THCA | PAX8 | 2019 | 13.52 |
| DNAm | UCEC | ESR1 | 244 | 1.63 |
| DNAm | UCEC | PAX8 | 617 | 4.13 |
| DNAm | UCEC | PGR | 1801 | 12.06 |
| DNAm | UVM | PMEL | 10369 | 69.43 |
| miRNA | ACC | hsa-mir-483 | 2 | 0.11 |
| miRNA | BRCA | hsa-mir-375 | 59 | 3.14 |
| miRNA | CESC | hsa-mir-205 | 1 | 0.05 |
| miRNA | COAD | hsa-mir-194-2 | 5 | 0.27 |
| miRNA | COAD | hsa-mir-215 | 6 | 0.32 |
| miRNA | COAD | hsa-mir-194-1 | 10 | 0.53 |
| miRNA | DLBC | hsa-mir-142 | 54 | 2.87 |
| miRNA | DLBC | hsa-mir-150 | 93 | 4.94 |
| miRNA | DLBC | hsa-mir-155 | 211 | 11.22 |
| miRNA | HNSC | hsa-mir-205 | 3 | 0.16 |
| miRNA | KIRC | hsa-mir-210 | 5 | 0.27 |
| miRNA | LAML | hsa-mir-142 | 15 | 0.80 |
| miRNA | LAML | hsa-mir-223 | 29 | 1.54 |
| miRNA | LGG | hsa-mir-9-3 | 2 | 0.11 |
| miRNA | LGG | hsa-mir-9-1 | 3 | 0.16 |
| miRNA | LGG | hsa-mir-9-2 | 4 | 0.21 |
| miRNA | LGG | hsa-mir-124-1 | 17 | 0.90 |
| miRNA | LGG | hsa-mir-124-3 | 20 | 1.06 |
| miRNA | LGG | hsa-mir-124-2 | 37 | 1.97 |
| miRNA | LIHC | hsa-mir-122 | 1 | 0.05 |
| miRNA | LUSC | hsa-mir-205 | 1 | 0.05 |
| miRNA | READ | hsa-mir-194-1 | 12 | 0.64 |
| miRNA | READ | hsa-mir-194-2 | 14 | 0.74 |
| miRNA | READ | hsa-mir-215 | 18 | 0.96 |
| miRNA | SKCM | hsa-mir-211 | 1 | 0.05 |
| miRNA | TGCT | hsa-mir-371a | 2 | 0.11 |
| miRNA | TGCT | hsa-mir-373 | 4 | 0.21 |
| miRNA | TGCT | hsa-mir-372 | 6 | 0.32 |
| miRNA | THCA | hsa-mir-146b | 7 | 0.37 |
| miRNA | UVM | hsa-mir-211 | 1 | 0.05 |

**Table S41.** Performance on the GEO cohorts of the single-omics models (DNAm models on the methylation cohorts, RNA models on the RNA-seq cohorts). Single-type cohorts: accuracy (= recall of that type); two-type cohorts (GSE39279, GSE81089): macro F1-score. LR 95% CI: Wilson score interval of the Logistic Regression accuracy. TCGA, same types: the same measure for the Logistic Regression model on the TCGA test samples of the cohort's types.

| Cohort | Omics | Tumors | Integrated VAE | LR | RF | SVM | XGBoost | LR 95% CI | TCGA, same types (LR) |
| --- | --- | --- | --- | --- | --- | --- | --- | --- | --- |
| GSE66836 | DNAm | 164 | 0.16 | 0.20 | 0.18 | 0.20 | 0.12 | 0.15-0.27 | 0.99 |
| GSE39279 | DNAm | 444 | 0.45 | 0.45 | 0.45 | 0.44 | 0.44 |  | 0.97 |
| GSE49149 | DNAm | 167 | 0.54 | 0.57 | 0.57 | 0.60 | 0.26 | 0.49-0.64 | 0.97 |
| GSE61441 | DNAm | 46 | 0.74 | 0.70 | 0.70 | 0.67 | 0.72 | 0.55-0.81 | 0.96 |
| GSE56588 | DNAm | 224 | 0.99 | 0.98 | 0.96 | 0.97 | 0.96 | 0.95-0.99 | 0.96 |
| GSE69914 | DNAm | 308 | 0.97 | 0.92 | 0.92 | 0.89 | 0.91 | 0.88-0.94 | 0.98 |
| GSE76938 | DNAm | 73 | 0.96 | 0.96 | 0.95 | 0.95 | 0.95 | 0.89-0.99 | 0.97 |
| GSE48684 | DNAm | 31 | 0.90 | 0.90 | 0.84 | 0.90 | 0.84 | 0.75-0.97 | 0.94 |
| GSE99111 | DNAm | 35 | 0.54 | 0.91 | 0.97 | 0.97 | 0.97 | 0.78-0.97 | 0.89 |
| GSE81089 | RNA | 175 | 0.94 | 0.95 | 0.96 | 0.97 | 0.96 |  | 0.95 |
| GSE79668 | RNA | 51 | 0.69 | 0.82 | 0.73 | 0.67 | 0.37 | 0.70-0.90 | 1.00 |
| GSE124535 | RNA | 35 | 0.89 | 0.97 | 0.94 | 1.00 | 1.00 | 0.85-0.99 | 0.92 |
| GSE254566 | RNA | 57 | 0.95 | 0.93 | 0.67 | 0.91 | 0.93 | 0.83-0.97 | 0.95 |

**Table S42.** *DNA methylation profiles from the 27K array in the TCGA test set (samples in which more than half of the informative CpG clusters are 0), by class, and the accuracy of the DNAm Random Forest model on the 27K and 450K profiles of each class. All test samples: 305 of 2,063 profiles from the 27K array; accuracy 0.951 on the 27K and 0.953 on the 450K profiles.*

| **Class** | **Test samples** | **27K profiles** | **Accuracy, 450K profiles** | **Accuracy, 27K profiles** |
| --- | --- | --- | --- | --- |
| OV | 75 | 74 (99%) | 0.00 (1) | 1.00 |
| LAML | 20 | 14 (70%) | 1.00 | 1.00 |
| READ | 32 | 16 (50%) | 0.88 | 0.56 |
| KIRC | 103 | 32 (31%) | 0.94 | 1.00 |
| BRCA | 215 | 65 (30%) | 0.98 | 1.00 |
| COAD | 90 | 27 (30%) | 0.95 | 0.89 |
| LUSC | 95 | 24 (25%) | 0.96 | 0.83 |
| UCEC | 108 | 24 (22%) | 0.99 | 1.00 |
| STAD | 74 | 10 (14%) | 0.88 | 1.00 |
| LUAD | 102 | 11 (11%) | 0.98 | 1.00 |
| Normal | 78 | 5 (6%) | 0.88 | 1.00 |
| MESO | 17 | 1 (6%) | 0.94 | 0.00 (1) |
| KIRP | 58 | 2 (3%) | 0.91 | 1.00 |

**Table S43.** *Effect of samples from patients who also contributed a sample to the training or validation set. Of the 2,063 test samples (9,847 patients in the full data set), 154 came from such a patient (85 primary tumors, 59 adjacent normal tissues, 10 recurrent, metastatic, or additional tumors). Macro F1-score on all test samples and on the 1,909 samples from unseen patients, and accuracy on the two groups.*

| Omics | Model | Macro F1, all | Macro F1, unseen patients | Difference | Accuracy, seen patients (154) | Accuracy, unseen patients (1,909) |
| --- | --- | --- | --- | --- | --- | --- |
| DNAm | Logistic Regression | 0.936 | 0.935 | -0.001 | 0.922 | 0.958 |
| DNAm | Random Forest | 0.932 | 0.930 | -0.002 | 0.929 | 0.955 |
| DNAm | SVM | 0.938 | 0.934 | -0.004 | 0.929 | 0.957 |
| DNAm | XGBoost | 0.928 | 0.926 | -0.002 | 0.929 | 0.952 |
| DNAm | Integrated VAE | 0.918 | 0.917 | -0.000 | 0.916 | 0.945 |
| RNA | Logistic Regression | 0.936 | 0.936 | -0.000 | 0.916 | 0.958 |
| RNA | Random Forest | 0.940 | 0.939 | -0.001 | 0.916 | 0.959 |
| RNA | SVM | 0.940 | 0.940 | +0.000 | 0.909 | 0.958 |
| RNA | XGBoost | 0.939 | 0.940 | +0.001 | 0.903 | 0.962 |
| RNA | Integrated VAE | 0.933 | 0.934 | +0.002 | 0.890 | 0.951 |
| miRNA | Logistic Regression | 0.937 | 0.938 | +0.001 | 0.903 | 0.950 |
| miRNA | Random Forest | 0.929 | 0.929 | +0.000 | 0.896 | 0.946 |
| miRNA | SVM | 0.933 | 0.934 | +0.001 | 0.909 | 0.948 |
| miRNA | XGBoost | 0.937 | 0.935 | -0.002 | 0.916 | 0.948 |
| miRNA | Integrated VAE | 0.906 | 0.907 | +0.001 | 0.890 | 0.931 |
| DNAm + RNA | Logistic Regression | 0.953 | 0.953 | +0.000 | 0.922 | 0.970 |
| DNAm + RNA | Random Forest | 0.945 | 0.945 | -0.001 | 0.922 | 0.964 |
| DNAm + RNA | SVM | 0.947 | 0.945 | -0.002 | 0.922 | 0.965 |
| DNAm + RNA | XGBoost | 0.947 | 0.944 | -0.003 | 0.922 | 0.963 |
| DNAm + RNA | Integrated VAE | 0.935 | 0.935 | +0.001 | 0.916 | 0.958 |
| DNAm + miRNA | Logistic Regression | 0.949 | 0.948 | -0.001 | 0.942 | 0.962 |
| DNAm + miRNA | Random Forest | 0.948 | 0.946 | -0.002 | 0.935 | 0.961 |
| DNAm + miRNA | SVM | 0.945 | 0.945 | +0.000 | 0.929 | 0.961 |
| DNAm + miRNA | XGBoost | 0.950 | 0.947 | -0.003 | 0.948 | 0.962 |
| DNAm + miRNA | Integrated VAE | 0.930 | 0.930 | +0.000 | 0.909 | 0.954 |
| RNA + miRNA | Logistic Regression | 0.959 | 0.962 | +0.003 | 0.922 | 0.972 |
| RNA + miRNA | Random Forest | 0.954 | 0.956 | +0.002 | 0.916 | 0.968 |
| RNA + miRNA | SVM | 0.956 | 0.956 | +0.000 | 0.922 | 0.969 |
| RNA + miRNA | XGBoost | 0.956 | 0.956 | +0.001 | 0.929 | 0.970 |
| RNA + miRNA | Integrated VAE | 0.935 | 0.934 | -0.001 | 0.916 | 0.953 |
| RNA + miRNA + DNAm | Logistic Regression | 0.960 | 0.957 | -0.003 | 0.942 | 0.971 |
| RNA + miRNA + DNAm | Random Forest | 0.953 | 0.955 | +0.003 | 0.922 | 0.970 |
| RNA + miRNA + DNAm | SVM | 0.958 | 0.955 | -0.002 | 0.935 | 0.969 |
| RNA + miRNA + DNAm | XGBoost | 0.962 | 0.960 | -0.002 | 0.935 | 0.971 |
| RNA + miRNA + DNAm | Integrated VAE | 0.922 | 0.922 | +0.000 | 0.909 | 0.945 |

**Table S44.** Paired bootstrap comparisons of macro F1-scores on the TCGA test set (2,000 resamples stratified by class). Difference = model A minus model B with its 95% CI; p, two-sided bootstrap p-value (smallest attainable value 0.0005); q, Benjamini-Hochberg adjusted p-value over all comparisons in the table. Modality additions are compared with the best single layer of the combination for the same classifier. MOGONET triple omics: fusion layer of the dual-omics models (1,089 units).

| Model A | Model B | Difference [95% CI] | p | q |
| --- | --- | --- | --- | --- |
| DNAm \| LogReg | DNAm \| VAE only | +0.018 [+0.008 to +0.033] | 0.0010 | 0.0022 |
| DNAm \| RF | DNAm \| VAE only | +0.014 [+0.004 to +0.025] | 0.0060 | 0.0105 |
| DNAm \| SVM | DNAm \| VAE only | +0.020 [+0.006 to +0.038] | 0.0040 | 0.0071 |
| DNAm \| XGBoost | DNAm \| VAE only | +0.010 [+0.001 to +0.019] | 0.0290 | 0.0447 |
| DNAm \| MLP | DNAm \| VAE only | +0.013 [+0.004 to +0.023] | 0.0070 | 0.0119 |
| RNA \| LogReg | RNA \| VAE only | +0.004 [-0.007 to +0.015] | 0.4550 | 0.4988 |
| RNA \| RF | RNA \| VAE only | +0.007 [-0.003 to +0.019] | 0.1920 | 0.2280 |
| RNA \| SVM | RNA \| VAE only | +0.007 [-0.003 to +0.018] | 0.1670 | 0.2016 |
| RNA \| XGBoost | RNA \| VAE only | +0.006 [-0.007 to +0.018] | 0.3590 | 0.4052 |
| RNA \| MLP | RNA \| VAE only | +0.007 [-0.004 to +0.019] | 0.2310 | 0.2715 |
| miRNA \| LogReg | miRNA \| VAE only | +0.032 [+0.018 to +0.049] | 0.0005 | 0.0014 |
| miRNA \| RF | miRNA \| VAE only | +0.023 [+0.006 to +0.042] | 0.0100 | 0.0168 |
| miRNA \| SVM | miRNA \| VAE only | +0.027 [+0.014 to +0.045] | 0.0005 | 0.0014 |
| miRNA \| XGBoost | miRNA \| VAE only | +0.032 [+0.018 to +0.049] | 0.0005 | 0.0014 |
| miRNA \| MLP | miRNA \| VAE only | +0.027 [+0.013 to +0.045] | 0.0005 | 0.0014 |
| DNAm + RNA \| LogReg | DNAm + RNA \| VAE only | +0.018 [+0.008 to +0.029] | 0.0010 | 0.0022 |
| DNAm + RNA \| RF | DNAm + RNA \| VAE only | +0.011 [-0.000 to +0.022] | 0.0610 | 0.0838 |
| DNAm + RNA \| SVM | DNAm + RNA \| VAE only | +0.012 [+0.002 to +0.024] | 0.0170 | 0.0273 |
| DNAm + RNA \| XGBoost | DNAm + RNA \| VAE only | +0.012 [+0.000 to +0.025] | 0.0470 | 0.0678 |
| DNAm + RNA \| MLP | DNAm + RNA \| VAE only | +0.000 [-0.011 to +0.011] | 0.9700 | 0.9760 |
| DNAm + miRNA \| LogReg | DNAm + miRNA \| VAE only | +0.019 [+0.006 to +0.036] | 0.0020 | 0.0038 |
| DNAm + miRNA \| RF | DNAm + miRNA \| VAE only | +0.017 [+0.005 to +0.033] | 0.0020 | 0.0038 |
| DNAm + miRNA \| SVM | DNAm + miRNA \| VAE only | +0.014 [+0.003 to +0.030] | 0.0180 | 0.0285 |
| DNAm + miRNA \| XGBoost | DNAm + miRNA \| VAE only | +0.019 [+0.006 to +0.036] | 0.0040 | 0.0071 |
| DNAm + miRNA \| MLP | DNAm + miRNA \| VAE only | +0.019 [+0.005 to +0.036] | 0.0070 | 0.0119 |
| RNA + miRNA \| LogReg | RNA + miRNA \| VAE only | +0.024 [+0.013 to +0.035] | 0.0005 | 0.0014 |
| RNA + miRNA \| RF | RNA + miRNA \| VAE only | +0.019 [+0.008 to +0.030] | 0.0005 | 0.0014 |
| RNA + miRNA \| SVM | RNA + miRNA \| VAE only | +0.021 [+0.008 to +0.035] | 0.0020 | 0.0038 |
| RNA + miRNA \| XGBoost | RNA + miRNA \| VAE only | +0.021 [+0.009 to +0.032] | 0.0005 | 0.0014 |
| RNA + miRNA \| MLP | RNA + miRNA \| VAE only | +0.021 [+0.010 to +0.030] | 0.0005 | 0.0014 |
| RNA + miRNA + DNAm \| LogReg | RNA + miRNA + DNAm \| VAE only | +0.038 [+0.026 to +0.051] | 0.0005 | 0.0014 |
| RNA + miRNA + DNAm \| RF | RNA + miRNA + DNAm \| VAE only | +0.031 [+0.016 to +0.044] | 0.0005 | 0.0014 |
| RNA + miRNA + DNAm \| SVM | RNA + miRNA + DNAm \| VAE only | +0.035 [+0.022 to +0.050] | 0.0005 | 0.0014 |
| RNA + miRNA + DNAm \| XGBoost | RNA + miRNA + DNAm \| VAE only | +0.040 [+0.028 to +0.054] | 0.0005 | 0.0014 |
| RNA + miRNA + DNAm \| MLP | RNA + miRNA + DNAm \| VAE only | +0.034 [+0.021 to +0.048] | 0.0005 | 0.0014 |
| DNAm + RNA \| LogReg | RNA \| LogReg | +0.016 [+0.008 to +0.024] | 0.0005 | 0.0014 |
| DNAm + miRNA \| LogReg | miRNA \| LogReg | +0.012 [+0.002 to +0.022] | 0.0120 | 0.0195 |
| RNA + miRNA \| LogReg | miRNA \| LogReg | +0.022 [+0.012 to +0.032] | 0.0005 | 0.0014 |
| RNA + miRNA + DNAm \| LogReg | miRNA \| LogReg | +0.023 [+0.011 to +0.036] | 0.0005 | 0.0014 |
| RNA + miRNA + DNAm \| LogReg | RNA + miRNA \| LogReg | +0.001 [-0.007 to +0.011] | 0.7550 | 0.7896 |
| DNAm + RNA \| RF | RNA \| RF | +0.005 [-0.002 to +0.012] | 0.1680 | 0.2016 |
| DNAm + miRNA \| RF | DNAm \| RF | +0.016 [+0.002 to +0.031] | 0.0300 | 0.0456 |
| RNA + miRNA \| RF | RNA \| RF | +0.014 [+0.005 to +0.022] | 0.0020 | 0.0038 |
| RNA + miRNA + DNAm \| RF | RNA \| RF | +0.013 [+0.001 to +0.023] | 0.0290 | 0.0447 |
| RNA + miRNA + DNAm \| RF | RNA + miRNA \| RF | -0.001 [-0.011 to +0.006] | 0.8500 | 0.8730 |
| DNAm + RNA \| SVM | RNA \| SVM | +0.007 [-0.003 to +0.018] | 0.1350 | 0.1655 |
| DNAm + miRNA \| SVM | DNAm \| SVM | +0.007 [-0.006 to +0.019] | 0.2780 | 0.3169 |
| RNA + miRNA \| SVM | RNA \| SVM | +0.016 [+0.004 to +0.028] | 0.0020 | 0.0038 |
| RNA + miRNA + DNAm \| SVM | RNA \| SVM | +0.018 [+0.007 to +0.030] | 0.0010 | 0.0022 |
| RNA + miRNA + DNAm \| SVM | RNA + miRNA \| SVM | +0.002 [-0.004 to +0.008] | 0.5390 | 0.5797 |
| DNAm + RNA \| XGBoost | RNA \| XGBoost | +0.008 [-0.002 to +0.020] | 0.1270 | 0.1574 |
| DNAm + miRNA \| XGBoost | miRNA \| XGBoost | +0.012 [+0.004 to +0.021] | 0.0040 | 0.0071 |
| RNA + miRNA \| XGBoost | RNA \| XGBoost | +0.017 [+0.005 to +0.029] | 0.0010 | 0.0022 |
| RNA + miRNA + DNAm \| XGBoost | RNA \| XGBoost | +0.024 [+0.013 to +0.037] | 0.0005 | 0.0014 |
| RNA + miRNA + DNAm \| XGBoost | RNA + miRNA \| XGBoost | +0.006 [-0.001 to +0.016] | 0.0900 | 0.1179 |
| DNAm \| LogReg | DNAm \| LogReg (no VAE) | -0.012 [-0.022 to +0.001] | 0.0650 | 0.0882 |
| DNAm \| RF | DNAm \| RF (no VAE) | +0.201 [+0.179 to +0.227] | 0.0005 | 0.0014 |
| DNAm \| SVM | DNAm \| SVM (no VAE) | +0.020 [+0.008 to +0.036] | 0.0010 | 0.0022 |
| DNAm \| XGBoost | DNAm \| XGBoost (no VAE) | +0.019 [+0.005 to +0.034] | 0.0120 | 0.0195 |
| DNAm \| MLP | DNAm \| MLP (no VAE) | +0.012 [+0.001 to +0.023] | 0.0360 | 0.0540 |
| miRNA \| LogReg | miRNA \| LogReg (no VAE) | -0.002 [-0.015 to +0.010] | 0.7250 | 0.7653 |
| miRNA \| RF | miRNA \| RF (no VAE) | +0.071 [+0.053 to +0.092] | 0.0005 | 0.0014 |
| miRNA \| SVM | miRNA \| SVM (no VAE) | -0.013 [-0.026 to +0.001] | 0.0720 | 0.0966 |
| miRNA \| XGBoost | miRNA \| XGBoost (no VAE) | +0.013 [-0.001 to +0.028] | 0.0600 | 0.0834 |
| miRNA \| MLP | miRNA \| MLP (no VAE) | +0.015 [+0.001 to +0.030] | 0.0370 | 0.0548 |
| DNAm \| LogReg | DNAm \| MOGONET | +0.034 [+0.019 to +0.051] | 0.0005 | 0.0014 |
| DNAm \| RF | DNAm \| MOGONET | +0.029 [+0.015 to +0.045] | 0.0005 | 0.0014 |
| DNAm \| SVM | DNAm \| MOGONET | +0.035 [+0.021 to +0.054] | 0.0005 | 0.0014 |
| DNAm \| XGBoost | DNAm \| MOGONET | +0.025 [+0.010 to +0.040] | 0.0010 | 0.0022 |
| DNAm \| MLP | DNAm \| MOGONET | +0.029 [+0.013 to +0.044] | 0.0005 | 0.0014 |
| DNAm \| VAE only | DNAm \| MOGONET | +0.015 [-0.002 to +0.033] | 0.0810 | 0.1074 |
| RNA \| LogReg | RNA \| MOGONET | +0.008 [-0.006 to +0.021] | 0.2720 | 0.3132 |
| RNA \| RF | RNA \| MOGONET | +0.011 [-0.003 to +0.026] | 0.1270 | 0.1574 |
| RNA \| SVM | RNA \| MOGONET | +0.011 [-0.003 to +0.026] | 0.1260 | 0.1574 |
| RNA \| XGBoost | RNA \| MOGONET | +0.010 [-0.007 to +0.026] | 0.2420 | 0.2815 |
| RNA \| MLP | RNA \| MOGONET | +0.011 [-0.003 to +0.026] | 0.1210 | 0.1550 |
| RNA \| VAE only | RNA \| MOGONET | +0.004 [-0.012 to +0.019] | 0.6460 | 0.6883 |
| miRNA \| LogReg | miRNA \| MOGONET | +0.025 [+0.011 to +0.042] | 0.0010 | 0.0022 |
| miRNA \| RF | miRNA \| MOGONET | +0.017 [+0.000 to +0.035] | 0.0460 | 0.0672 |
| miRNA \| SVM | miRNA \| MOGONET | +0.021 [+0.007 to +0.038] | 0.0010 | 0.0022 |
| miRNA \| XGBoost | miRNA \| MOGONET | +0.025 [+0.012 to +0.041] | 0.0010 | 0.0022 |
| miRNA \| MLP | miRNA \| MOGONET | +0.021 [+0.006 to +0.036] | 0.0020 | 0.0038 |
| miRNA \| VAE only | miRNA \| MOGONET | -0.006 [-0.025 to +0.012] | 0.4470 | 0.4947 |
| DNAm + RNA \| LogReg | DNAm + RNA \| MOGONET | +0.018 [+0.006 to +0.032] | 0.0030 | 0.0056 |
| DNAm + RNA \| RF | DNAm + RNA \| MOGONET | +0.011 [-0.001 to +0.025] | 0.1030 | 0.1334 |
| DNAm + RNA \| SVM | DNAm + RNA \| MOGONET | +0.013 [+0.000 to +0.027] | 0.0480 | 0.0684 |
| DNAm + RNA \| XGBoost | DNAm + RNA \| MOGONET | +0.013 [-0.000 to +0.027] | 0.0590 | 0.0830 |
| DNAm + RNA \| MLP | DNAm + RNA \| MOGONET | +0.000 [-0.013 to +0.014] | 0.9760 | 0.9760 |
| DNAm + RNA \| VAE only | DNAm + RNA \| MOGONET | +0.000 [-0.012 to +0.014] | 0.9700 | 0.9760 |
| DNAm + miRNA \| LogReg | DNAm + miRNA \| MOGONET | +0.026 [+0.012 to +0.043] | 0.0005 | 0.0014 |
| DNAm + miRNA \| RF | DNAm + miRNA \| MOGONET | +0.024 [+0.011 to +0.040] | 0.0005 | 0.0014 |
| DNAm + miRNA \| SVM | DNAm + miRNA \| MOGONET | +0.021 [+0.007 to +0.039] | 0.0020 | 0.0038 |
| DNAm + miRNA \| XGBoost | DNAm + miRNA \| MOGONET | +0.026 [+0.012 to +0.043] | 0.0005 | 0.0014 |
| DNAm + miRNA \| MLP | DNAm + miRNA \| MOGONET | +0.026 [+0.011 to +0.043] | 0.0005 | 0.0014 |
| DNAm + miRNA \| VAE only | DNAm + miRNA \| MOGONET | +0.007 [-0.010 to +0.023] | 0.4370 | 0.4884 |
| RNA + miRNA \| LogReg | RNA + miRNA \| MOGONET | +0.027 [+0.016 to +0.039] | 0.0005 | 0.0014 |
| RNA + miRNA \| RF | RNA + miRNA \| MOGONET | +0.021 [+0.009 to +0.035] | 0.0010 | 0.0022 |
| RNA + miRNA \| SVM | RNA + miRNA \| MOGONET | +0.023 [+0.011 to +0.038] | 0.0005 | 0.0014 |
| RNA + miRNA \| XGBoost | RNA + miRNA \| MOGONET | +0.023 [+0.012 to +0.036] | 0.0005 | 0.0014 |
| RNA + miRNA \| MLP | RNA + miRNA \| MOGONET | +0.023 [+0.011 to +0.036] | 0.0010 | 0.0022 |
| RNA + miRNA \| VAE only | RNA + miRNA \| MOGONET | +0.002 [-0.012 to +0.018] | 0.7680 | 0.7959 |
| RNA + miRNA + DNAm \| LogReg | RNA + miRNA + DNAm \| MOGONET | +0.032 [+0.017 to +0.051] | 0.0005 | 0.0014 |
| RNA + miRNA + DNAm \| RF | RNA + miRNA + DNAm \| MOGONET | +0.024 [+0.011 to +0.040] | 0.0005 | 0.0014 |
| RNA + miRNA + DNAm \| SVM | RNA + miRNA + DNAm \| MOGONET | +0.029 [+0.015 to +0.047] | 0.0005 | 0.0014 |
| RNA + miRNA + DNAm \| XGBoost | RNA + miRNA + DNAm \| MOGONET | +0.034 [+0.019 to +0.052] | 0.0005 | 0.0014 |
| RNA + miRNA + DNAm \| MLP | RNA + miRNA + DNAm \| MOGONET | +0.027 [+0.013 to +0.046] | 0.0005 | 0.0014 |
| RNA + miRNA + DNAm \| VAE only | RNA + miRNA + DNAm \| MOGONET | -0.006 [-0.022 to +0.013] | 0.5280 | 0.5733 |
| DNAm \| LogReg | DNAm \| LogReg (VAE without head) | +0.074 [+0.057 to +0.094] | 0.0005 | 0.0014 |
| RNA \| LogReg | RNA \| LogReg (VAE without head) | +0.030 [+0.018 to +0.045] | 0.0005 | 0.0014 |
| miRNA \| LogReg | miRNA \| LogReg (VAE without head) | +0.139 [+0.121 to +0.159] | 0.0005 | 0.0014 |
| DNAm + RNA \| LogReg | DNAm + RNA \| LogReg (VAE without head) | +0.036 [+0.023 to +0.050] | 0.0005 | 0.0014 |
| DNAm + miRNA \| LogReg | DNAm + miRNA \| LogReg (VAE without head) | +0.067 [+0.049 to +0.084] | 0.0005 | 0.0014 |
| RNA + miRNA \| LogReg | RNA + miRNA \| LogReg (VAE without head) | +0.045 [+0.033 to +0.059] | 0.0005 | 0.0014 |
| RNA + miRNA + DNAm \| LogReg | RNA + miRNA + DNAm \| LogReg (VAE without head) | +0.034 [+0.022 to +0.050] | 0.0005 | 0.0014 |

**Table S45.** Probability averaging on the saved classifiers of Tables 2–3. For each classifier family, the class probabilities of the three saved single-omics classifiers were averaged with equal weights and compared, on the same samples, with the saved classifier on the concatenated latent vectors and with each single layer; macro F1-score with 95% bootstrap CI (2,000 resamples), TCGA test set (2,063 samples) and all 993 CPTAC-3 tumors. For the integrated VAE-classifiers, the probabilities of the single-omics classification heads were averaged; the integrated VAE-classifiers of the fused combinations are listed in Tables 2–3. The last column gives the paired difference on CPTAC-3 of probability averaging minus concatenation, with its 95% CI and Benjamini-Hochberg-adjusted p-value.

| Classifier | Omics | Method | TCGA macro F1 [95% CI] | CPTAC-3 macro F1 [95% CI] | CPTAC-3 difference vs. concatenated [95% CI] |
| --- | --- | --- | --- | --- | --- |
| Logistic Regression | DNAm + RNA | concatenated latent vectors | 0.953 [0.938-0.965] | 0.946 [0.930-0.960] | - |
| Logistic Regression | DNAm + RNA | probability average | 0.950 [0.937-0.963] | 0.914 [0.897-0.931] | -0.031 [-0.043 to -0.020], q = 0.001 |
| Logistic Regression | DNAm + RNA | single layer: DNAm | 0.936 [0.921-0.951] | 0.825 [0.805-0.843] | - |
| Logistic Regression | DNAm + RNA | single layer: RNA | 0.936 [0.922-0.950] | 0.968 [0.956-0.979] | - |
| Logistic Regression | DNAm + miRNA | concatenated latent vectors | 0.949 [0.935-0.961] | 0.709 [0.686-0.730] | - |
| Logistic Regression | DNAm + miRNA | probability average | 0.945 [0.931-0.959] | 0.896 [0.876-0.913] | +0.187 [+0.164 to +0.210], q = 0.001 |
| Logistic Regression | DNAm + miRNA | single layer: DNAm | 0.936 [0.921-0.951] | 0.825 [0.805-0.843] | - |
| Logistic Regression | DNAm + miRNA | single layer: miRNA | 0.937 [0.923-0.950] | 0.691 [0.663-0.718] | - |
| Logistic Regression | RNA + miRNA | concatenated latent vectors | 0.959 [0.946-0.970] | 0.812 [0.791-0.832] | - |
| Logistic Regression | RNA + miRNA | probability average | 0.952 [0.940-0.964] | 0.851 [0.827-0.872] | +0.039 [+0.015 to +0.061], q = 0.002 |
| Logistic Regression | RNA + miRNA | single layer: RNA | 0.936 [0.922-0.950] | 0.968 [0.956-0.979] | - |
| Logistic Regression | RNA + miRNA | single layer: miRNA | 0.937 [0.923-0.950] | 0.691 [0.663-0.718] | - |
| Logistic Regression | RNA + miRNA + DNAm | concatenated latent vectors | 0.960 [0.948-0.971] | 0.925 [0.908-0.940] | - |
| Logistic Regression | RNA + miRNA + DNAm | probability average | 0.953 [0.940-0.965] | 0.942 [0.927-0.956] | +0.017 [+0.006 to +0.030], q = 0.002 |
| Logistic Regression | RNA + miRNA + DNAm | single layer: DNAm | 0.936 [0.921-0.951] | 0.825 [0.805-0.843] | - |
| Logistic Regression | RNA + miRNA + DNAm | single layer: RNA | 0.936 [0.922-0.950] | 0.968 [0.956-0.979] | - |
| Logistic Regression | RNA + miRNA + DNAm | single layer: miRNA | 0.937 [0.923-0.950] | 0.691 [0.663-0.718] | - |
| Random Forest | DNAm + RNA | concatenated latent vectors | 0.945 [0.930-0.958] | 0.921 [0.905-0.935] | - |
| Random Forest | DNAm + RNA | probability average | 0.947 [0.932-0.960] | 0.950 [0.936-0.963] | +0.029 [+0.014 to +0.044], q = 0.001 |
| Random Forest | DNAm + RNA | single layer: DNAm | 0.932 [0.915-0.946] | 0.817 [0.796-0.835] | - |
| Random Forest | DNAm + RNA | single layer: RNA | 0.940 [0.924-0.953] | 0.909 [0.892-0.924] | - |
| Random Forest | DNAm + miRNA | concatenated latent vectors | 0.948 [0.933-0.960] | 0.855 [0.834-0.874] | - |
| Random Forest | DNAm + miRNA | probability average | 0.948 [0.934-0.960] | 0.898 [0.879-0.915] | +0.042 [+0.026 to +0.059], q = 0.001 |
| Random Forest | DNAm + miRNA | single layer: DNAm | 0.932 [0.915-0.946] | 0.817 [0.796-0.835] | - |
| Random Forest | DNAm + miRNA | single layer: miRNA | 0.929 [0.913-0.942] | 0.648 [0.619-0.674] | - |
| Random Forest | RNA + miRNA | concatenated latent vectors | 0.954 [0.940-0.966] | 0.860 [0.841-0.878] | - |
| Random Forest | RNA + miRNA | probability average | 0.952 [0.939-0.964] | 0.862 [0.843-0.879] | +0.002 [-0.015 to +0.018], q = 0.843 |
| Random Forest | RNA + miRNA | single layer: RNA | 0.940 [0.924-0.953] | 0.909 [0.892-0.924] | - |
| Random Forest | RNA + miRNA | single layer: miRNA | 0.929 [0.913-0.942] | 0.648 [0.619-0.674] | - |
| Random Forest | RNA + miRNA + DNAm | concatenated latent vectors | 0.953 [0.938-0.966] | 0.857 [0.840-0.875] | - |
| Random Forest | RNA + miRNA + DNAm | probability average | 0.955 [0.941-0.966] | 0.942 [0.927-0.955] | +0.085 [+0.068 to +0.100], q = 0.001 |
| Random Forest | RNA + miRNA + DNAm | single layer: DNAm | 0.932 [0.915-0.946] | 0.817 [0.796-0.835] | - |
| Random Forest | RNA + miRNA + DNAm | single layer: RNA | 0.940 [0.924-0.953] | 0.909 [0.892-0.924] | - |
| Random Forest | RNA + miRNA + DNAm | single layer: miRNA | 0.929 [0.913-0.942] | 0.648 [0.619-0.674] | - |
| SVM | DNAm + RNA | concatenated latent vectors | 0.947 [0.934-0.960] | 0.946 [0.931-0.960] | - |
| SVM | DNAm + RNA | probability average | 0.931 [0.916-0.946] | 0.814 [0.794-0.833] | -0.132 [-0.150 to -0.114], q = 0.001 |
| SVM | DNAm + RNA | single layer: DNAm | 0.938 [0.923-0.951] | 0.819 [0.799-0.838] | - |
| SVM | DNAm + RNA | single layer: RNA | 0.940 [0.925-0.953] | 0.948 [0.934-0.962] | - |
| SVM | DNAm + miRNA | concatenated latent vectors | 0.945 [0.930-0.958] | 0.841 [0.818-0.861] | - |
| SVM | DNAm + miRNA | probability average | 0.949 [0.937-0.961] | 0.886 [0.867-0.904] | +0.045 [+0.029 to +0.063], q = 0.001 |
| SVM | DNAm + miRNA | single layer: DNAm | 0.938 [0.923-0.951] | 0.819 [0.799-0.838] | - |
| SVM | DNAm + miRNA | single layer: miRNA | 0.933 [0.919-0.946] | 0.688 [0.660-0.713] | - |
| SVM | RNA + miRNA | concatenated latent vectors | 0.956 [0.943-0.967] | 0.864 [0.840-0.885] | - |
| SVM | RNA + miRNA | probability average | 0.937 [0.924-0.949] | 0.690 [0.661-0.715] | -0.174 [-0.201 to -0.146], q = 0.001 |
| SVM | RNA + miRNA | single layer: RNA | 0.940 [0.925-0.953] | 0.948 [0.934-0.962] | - |
| SVM | RNA + miRNA | single layer: miRNA | 0.933 [0.919-0.946] | 0.688 [0.660-0.713] | - |
| SVM | RNA + miRNA + DNAm | concatenated latent vectors | 0.958 [0.945-0.969] | 0.894 [0.875-0.912] | - |
| SVM | RNA + miRNA + DNAm | probability average | 0.949 [0.937-0.961] | 0.886 [0.867-0.904] | -0.008 [-0.023 to +0.008], q = 0.360 |
| SVM | RNA + miRNA + DNAm | single layer: DNAm | 0.938 [0.923-0.951] | 0.819 [0.799-0.838] | - |
| SVM | RNA + miRNA + DNAm | single layer: RNA | 0.940 [0.925-0.953] | 0.948 [0.934-0.962] | - |
| SVM | RNA + miRNA + DNAm | single layer: miRNA | 0.933 [0.919-0.946] | 0.688 [0.660-0.713] | - |
| Integrated VAE | DNAm + RNA | integrated VAE (early fusion) | 0.935 [0.918-0.950] | 0.860 [0.837-0.880] | - |
| Integrated VAE | DNAm + RNA | probability average | 0.951 [0.937-0.963] | 0.954 [0.940-0.967] | - |
| Integrated VAE | DNAm + RNA | single layer: DNAm | 0.918 [0.898-0.933] | 0.754 [0.731-0.775] | - |
| Integrated VAE | DNAm + RNA | single layer: RNA | 0.933 [0.918-0.945] | 0.965 [0.952-0.977] | - |
| Integrated VAE | DNAm + miRNA | integrated VAE (early fusion) | 0.930 [0.911-0.945] | 0.799 [0.777-0.820] | - |
| Integrated VAE | DNAm + miRNA | probability average | 0.925 [0.906-0.941] | 0.810 [0.787-0.831] | - |
| Integrated VAE | DNAm + miRNA | single layer: DNAm | 0.918 [0.898-0.933] | 0.754 [0.731-0.775] | - |
| Integrated VAE | DNAm + miRNA | single layer: miRNA | 0.906 [0.885-0.921] | 0.595 [0.572-0.618] | - |
| Integrated VAE | RNA + miRNA | integrated VAE (early fusion) | 0.935 [0.920-0.948] | 0.597 [0.580-0.612] | - |
| Integrated VAE | RNA + miRNA | probability average | 0.947 [0.933-0.959] | 0.966 [0.954-0.977] | - |
| Integrated VAE | RNA + miRNA | single layer: RNA | 0.933 [0.918-0.945] | 0.965 [0.952-0.977] | - |
| Integrated VAE | RNA + miRNA | single layer: miRNA | 0.906 [0.885-0.921] | 0.595 [0.572-0.618] | - |
| Integrated VAE | RNA + miRNA + DNAm | integrated VAE (early fusion) | 0.922 [0.906-0.938] | 0.803 [0.781-0.825] | - |
| Integrated VAE | RNA + miRNA + DNAm | probability average | 0.954 [0.941-0.965] | 0.950 [0.936-0.962] | - |
| Integrated VAE | RNA + miRNA + DNAm | single layer: DNAm | 0.918 [0.898-0.933] | 0.754 [0.731-0.775] | - |
| Integrated VAE | RNA + miRNA + DNAm | single layer: RNA | 0.933 [0.918-0.945] | 0.965 [0.952-0.977] | - |
| Integrated VAE | RNA + miRNA + DNAm | single layer: miRNA | 0.906 [0.885-0.921] | 0.595 [0.572-0.618] | - |
| XGBoost | DNAm + RNA | concatenated latent vectors | 0.947 [0.933-0.960] | 0.886 [0.868-0.902] | - |
| XGBoost | DNAm + RNA | probability average | 0.944 [0.929-0.957] | 0.950 [0.936-0.963] | +0.065 [+0.049 to +0.080], q = 0.001 |
| XGBoost | DNAm + RNA | single layer: DNAm | 0.928 [0.909-0.943] | 0.809 [0.789-0.828] | - |
| XGBoost | DNAm + RNA | single layer: RNA | 0.939 [0.923-0.952] | 0.838 [0.813-0.860] | - |
| XGBoost | DNAm + miRNA | concatenated latent vectors | 0.950 [0.937-0.961] | 0.830 [0.805-0.853] | - |
| XGBoost | DNAm + miRNA | probability average | 0.949 [0.934-0.960] | 0.911 [0.893-0.928] | +0.082 [+0.061 to +0.104], q = 0.001 |
| XGBoost | DNAm + miRNA | single layer: DNAm | 0.928 [0.909-0.943] | 0.809 [0.789-0.828] | - |
| XGBoost | DNAm + miRNA | single layer: miRNA | 0.937 [0.924-0.949] | 0.628 [0.599-0.656] | - |
| XGBoost | RNA + miRNA | concatenated latent vectors | 0.956 [0.942-0.967] | 0.889 [0.867-0.908] | - |
| XGBoost | RNA + miRNA | probability average | 0.952 [0.939-0.963] | 0.859 [0.837-0.879] | -0.030 [-0.050 to -0.009], q = 0.008 |
| XGBoost | RNA + miRNA | single layer: RNA | 0.939 [0.923-0.952] | 0.838 [0.813-0.860] | - |
| XGBoost | RNA + miRNA | single layer: miRNA | 0.937 [0.924-0.949] | 0.628 [0.599-0.656] | - |
| XGBoost | RNA + miRNA + DNAm | concatenated latent vectors | 0.962 [0.951-0.971] | 0.910 [0.890-0.926] | - |
| XGBoost | RNA + miRNA + DNAm | probability average | 0.955 [0.942-0.965] | 0.945 [0.931-0.959] | +0.035 [+0.021 to +0.051], q = 0.001 |
| XGBoost | RNA + miRNA + DNAm | single layer: DNAm | 0.928 [0.909-0.943] | 0.809 [0.789-0.828] | - |
| XGBoost | RNA + miRNA + DNAm | single layer: RNA | 0.939 [0.923-0.952] | 0.838 [0.813-0.860] | - |
| XGBoost | RNA + miRNA + DNAm | single layer: miRNA | 0.937 [0.924-0.949] | 0.628 [0.599-0.656] | - |

**Table S46.** Logistic Regression on raw features, alone and fused. RNA: 10,000 genes with the highest variance in the training set; DNAm: 20,000 CpG clusters with the highest variance; miRNA: all 1,881 precursors; min-max scaling fitted on the training set and standardization; regularization strength chosen on the validation set (C = 0.01 or 0.1) and refit on the training and validation sets. Fusion by averaging the class probabilities of the single-layer models or by concatenating the scaled features. Macro F1-score [95% CI] and balanced accuracy on the TCGA test set, all 993 CPTAC-3 tumors, and the balanced subset of 490 tumors. The last rows give the per-miRNA offset (Methods, “Probability fusion and exploratory cohort-level adjustment”) applied to the raw-feature models on held-out halves of CPTAC-3 (mean ± SD of ten repetitions).

| Model | Data | Macro F1 [95% CI] | Balanced accuracy |
| --- | --- | --- | --- |
| RNA | TCGA test | 0.951 [0.937-0.963] | 0.949 |
| DNAm | TCGA test | 0.934 [0.918-0.948] | 0.925 |
| miRNA | TCGA test | 0.918 [0.899-0.932] | 0.911 |
| Triple omics (concatenated features) | TCGA test | 0.960 [0.948-0.970] | 0.956 |
| DNAm + RNA (probability average) | TCGA test | 0.955 [0.940-0.966] | 0.948 |
| DNAm + miRNA (probability average) | TCGA test | 0.941 [0.927-0.953] | 0.935 |
| RNA + miRNA (probability average) | TCGA test | 0.948 [0.934-0.960] | 0.944 |
| Triple omics (probability average) | TCGA test | 0.955 [0.942-0.966] | 0.950 |
| RNA | CPTAC-3 (993) | 0.930 [0.914-0.944] | 0.888 |
| DNAm | CPTAC-3 (993) | 0.806 [0.786-0.825] | 0.809 |
| miRNA | CPTAC-3 (993) | 0.623 [0.595-0.650] | 0.520 |
| Triple omics (concatenated features) | CPTAC-3 (993) | 0.833 [0.811-0.853] | 0.810 |
| DNAm + RNA (probability average) | CPTAC-3 (993) | 0.933 [0.917-0.948] | 0.913 |
| DNAm + miRNA (probability average) | CPTAC-3 (993) | 0.823 [0.801-0.844] | 0.764 |
| RNA + miRNA (probability average) | CPTAC-3 (993) | 0.781 [0.755-0.806] | 0.697 |
| Triple omics (probability average) | CPTAC-3 (993) | 0.941 [0.926-0.954] | 0.904 |
| RNA | CPTAC-3 (490) | 0.932 [0.912-0.950] | 0.894 |
| DNAm | CPTAC-3 (490) | 0.848 [0.821-0.875] | 0.824 |
| miRNA | CPTAC-3 (490) | 0.614 [0.577-0.647] | 0.504 |
| Triple omics (concatenated features) | CPTAC-3 (490) | 0.865 [0.836-0.891] | 0.827 |
| DNAm + RNA (probability average) | CPTAC-3 (490) | 0.944 [0.925-0.960] | 0.922 |
| DNAm + miRNA (probability average) | CPTAC-3 (490) | 0.852 [0.823-0.878] | 0.782 |
| RNA + miRNA (probability average) | CPTAC-3 (490) | 0.777 [0.745-0.808] | 0.694 |
| Triple omics (probability average) | CPTAC-3 (490) | 0.946 [0.928-0.962] | 0.910 |
| Saved VAE-based model, triple omics (probability average) | CPTAC-3 (993) | 0.942 [0.927-0.956] | 0.911 |
| miRNA, offset: none | CPTAC-3 held-out halves | 0.622 ± 0.017 | - |
| Triple omics (probability average), offset: none | CPTAC-3 held-out halves | 0.939 ± 0.005 | - |
| miRNA, offset: per-miRNA median offset | CPTAC-3 held-out halves | 0.888 ± 0.008 | - |
| Triple omics (probability average), offset: per-miRNA median offset | CPTAC-3 held-out halves | 0.960 ± 0.004 | - |

**Table S47.** CPTAC-3 sensitivity analyses: the balanced subset of 70 tumors per type taken in the order of the CPTAC case identifiers (490 tumors), with 95% bootstrap CIs, and 20 random balanced subsets of 70 tumors per type drawn from the 993 eligible tumors.

| **Model** | **Balanced subset (490), macro F1 [95% CI]** | **20 random balanced subsets, mean ± SD** | **range** |
| --- | --- | --- | --- |
| DNAm, Logistic Regression | 0.853 [0.825-0.879] | 0.841 ± 0.014 | 0.824-0.875 |
| DNAm, Random Forest | 0.841 [0.812-0.867] | 0.836 ± 0.013 | 0.817-0.864 |
| DNAm, SVM | 0.845 [0.817-0.871] | 0.835 ± 0.013 | 0.817-0.867 |
| DNAm, XGBoost | 0.831 [0.805-0.858] | 0.826 ± 0.012 | 0.803-0.855 |
| DNAm, Integrated VAE | 0.798 [0.767-0.827] | 0.775 ± 0.008 | 0.762-0.794 |
| RNA, Logistic Regression | 0.978 [0.965-0.989] | 0.972 ± 0.003 | 0.965-0.979 |
| RNA, Random Forest | 0.931 [0.912-0.947] | 0.912 ± 0.005 | 0.902-0.923 |
| RNA, SVM | 0.957 [0.941-0.971] | 0.950 ± 0.003 | 0.946-0.958 |
| RNA, XGBoost | 0.859 [0.830-0.884] | 0.843 ± 0.008 | 0.830-0.856 |
| RNA, Integrated VAE | 0.971 [0.957-0.985] | 0.968 ± 0.004 | 0.962-0.974 |
| miRNA, Logistic Regression | 0.689 [0.653-0.722] | 0.687 ± 0.010 | 0.670-0.706 |
| miRNA, Random Forest | 0.654 [0.618-0.688] | 0.645 ± 0.010 | 0.627-0.663 |
| miRNA, SVM | 0.695 [0.661-0.727] | 0.683 ± 0.011 | 0.661-0.706 |
| miRNA, XGBoost | 0.622 [0.587-0.656] | 0.615 ± 0.008 | 0.603-0.629 |
| miRNA, Integrated VAE | 0.582 [0.550-0.612] | 0.574 ± 0.009 | 0.557-0.589 |
| DNAm + RNA, Logistic Regression | 0.946 [0.927-0.964] | 0.945 ± 0.005 | 0.937-0.953 |
| DNAm + RNA, Random Forest | 0.936 [0.916-0.953] | 0.924 ± 0.007 | 0.908-0.933 |
| DNAm + RNA, SVM | 0.951 [0.932-0.966] | 0.946 ± 0.005 | 0.938-0.954 |
| DNAm + RNA, XGBoost | 0.920 [0.897-0.940] | 0.898 ± 0.009 | 0.880-0.917 |
| DNAm + RNA, Integrated VAE | 0.872 [0.846-0.896] | 0.862 ± 0.007 | 0.852-0.879 |
| DNAm + miRNA, Logistic Regression | 0.721 [0.692-0.750] | 0.713 ± 0.011 | 0.694-0.736 |
| DNAm + miRNA, Random Forest | 0.870 [0.844-0.893] | 0.860 ± 0.009 | 0.845-0.875 |
| DNAm + miRNA, SVM | 0.846 [0.819-0.870] | 0.838 ± 0.010 | 0.826-0.857 |
| DNAm + miRNA, XGBoost | 0.864 [0.837-0.889] | 0.837 ± 0.009 | 0.818-0.853 |
| DNAm + miRNA, Integrated VAE | 0.833 [0.803-0.861] | 0.818 ± 0.013 | 0.799-0.841 |
| RNA + miRNA, Logistic Regression | 0.822 [0.795-0.848] | 0.811 ± 0.006 | 0.801-0.820 |
| RNA + miRNA, Random Forest | 0.879 [0.854-0.901] | 0.861 ± 0.006 | 0.850-0.872 |
| RNA + miRNA, SVM | 0.868 [0.840-0.892] | 0.860 ± 0.006 | 0.850-0.874 |
| RNA + miRNA, XGBoost | 0.906 [0.884-0.927] | 0.891 ± 0.006 | 0.882-0.901 |
| RNA + miRNA, Integrated VAE | 0.601 [0.576-0.623] | 0.600 ± 0.009 | 0.585-0.619 |
| RNA + miRNA + DNAm, Logistic Regression | 0.936 [0.916-0.954] | 0.924 ± 0.005 | 0.912-0.931 |
| RNA + miRNA + DNAm, Random Forest | 0.872 [0.849-0.894] | 0.859 ± 0.005 | 0.851-0.868 |
| RNA + miRNA + DNAm, SVM | 0.899 [0.875-0.920] | 0.895 ± 0.007 | 0.883-0.908 |
| RNA + miRNA + DNAm, XGBoost | 0.930 [0.910-0.948] | 0.911 ± 0.005 | 0.900-0.920 |
| RNA + miRNA + DNAm, Integrated VAE | 0.819 [0.788-0.845] | 0.817 ± 0.011 | 0.800-0.836 |

**Table S48.** Effect of adding one omics layer on the macro F1-score of the four classifiers on the VAE latent vectors, on the TCGA test set and on all 993 CPTAC-3 tumors. CIs from 2,000 paired bootstrap resamples stratified by class; q, Benjamini–Hochberg adjusted p-value within each set of 36 additions.

| **Classifier** | **Base** | **Added layer** | **Change, TCGA [95% CI]** | **q (TCGA)** | **Change, CPTAC-3 [95% CI]** | **q (CPTAC-3)** |
| --- | --- | --- | --- | --- | --- | --- |
| Logistic Regression | DNAm | RNA | 0.016 [0.007-0.027] | 0.002 | 0.121 [0.104-0.138] | 0.001 |
| Logistic Regression | DNAm | miRNA | 0.013 [-0.001-0.026] | 0.088 | -0.116 [-0.138--0.093] | 0.001 |
| Logistic Regression | RNA | DNAm | 0.016 [0.008-0.024] | 0.002 | -0.022 [-0.037--0.007] | 0.004 |
| Logistic Regression | RNA | miRNA | 0.022 [0.013-0.033] | 0.002 | -0.156 [-0.177--0.135] | 0.001 |
| Logistic Regression | miRNA | DNAm | 0.012 [0.002-0.021] | 0.023 | 0.017 [-0.014-0.049] | 0.322 |
| Logistic Regression | miRNA | RNA | 0.022 [0.011-0.031] | 0.002 | 0.121 [0.095-0.148] | 0.001 |
| Logistic Regression | DNAm + RNA | miRNA | 0.008 [-0.001-0.018] | 0.115 | -0.021 [-0.035--0.008] | 0.004 |
| Logistic Regression | RNA + miRNA | DNAm | 0.001 [-0.007-0.011] | 0.776 | 0.113 [0.090-0.135] | 0.001 |
| Logistic Regression | DNAm + miRNA | RNA | 0.011 [0.001-0.022] | 0.041 | 0.216 [0.195-0.238] | 0.001 |
| Random Forest | DNAm | RNA | 0.013 [0.002-0.027] | 0.041 | 0.104 [0.083-0.126] | 0.001 |
| Random Forest | DNAm | miRNA | 0.016 [0.003-0.031] | 0.031 | 0.039 [0.015-0.061] | 0.002 |
| Random Forest | RNA | DNAm | 0.005 [-0.002-0.012] | 0.186 | 0.012 [-0.001-0.025] | 0.081 |
| Random Forest | RNA | miRNA | 0.014 [0.006-0.023] | 0.002 | -0.049 [-0.066--0.033] | 0.001 |
| Random Forest | miRNA | DNAm | 0.019 [0.009-0.030] | 0.002 | 0.208 [0.178-0.238] | 0.001 |
| Random Forest | miRNA | RNA | 0.025 [0.013-0.038] | 0.002 | 0.212 [0.183-0.244] | 0.001 |
| Random Forest | DNAm + RNA | miRNA | 0.008 [-0.001-0.016] | 0.115 | -0.063 [-0.081--0.048] | 0.001 |
| Random Forest | RNA + miRNA | DNAm | -0.001 [-0.010-0.006] | 0.863 | -0.003 [-0.017-0.012] | 0.709 |
| Random Forest | DNAm + miRNA | RNA | 0.005 [-0.008-0.016] | 0.415 | 0.002 [-0.018-0.023] | 0.873 |
| SVM | DNAm | RNA | 0.009 [-0.001-0.021] | 0.115 | 0.127 [0.109-0.144] | 0.001 |
| SVM | DNAm | miRNA | 0.007 [-0.005-0.019] | 0.279 | 0.022 [-0.000-0.043] | 0.065 |
| SVM | RNA | DNAm | 0.007 [-0.003-0.018] | 0.186 | -0.002 [-0.019-0.014] | 0.778 |
| SVM | RNA | miRNA | 0.016 [0.005-0.028] | 0.013 | -0.085 [-0.107--0.066] | 0.001 |
| SVM | miRNA | DNAm | 0.012 [0.002-0.021] | 0.031 | 0.153 [0.122-0.182] | 0.001 |
| SVM | miRNA | RNA | 0.023 [0.011-0.034] | 0.002 | 0.175 [0.150-0.201] | 0.001 |
| SVM | DNAm + RNA | miRNA | 0.010 [0.003-0.019] | 0.011 | -0.052 [-0.066--0.038] | 0.001 |
| SVM | RNA + miRNA | DNAm | 0.002 [-0.003-0.007] | 0.547 | 0.031 [0.008-0.053] | 0.008 |
| SVM | DNAm + miRNA | RNA | 0.013 [0.002-0.024] | 0.022 | 0.053 [0.039-0.068] | 0.001 |
| XGBoost | DNAm | RNA | 0.019 [0.008-0.034] | 0.002 | 0.077 [0.058-0.095] | 0.001 |
| XGBoost | DNAm | miRNA | 0.022 [0.010-0.037] | 0.003 | 0.021 [-0.004-0.045] | 0.116 |
| XGBoost | RNA | DNAm | 0.008 [-0.001-0.019] | 0.118 | 0.048 [0.022-0.076] | 0.001 |
| XGBoost | RNA | miRNA | 0.017 [0.005-0.028] | 0.005 | 0.051 [0.027-0.076] | 0.001 |
| XGBoost | miRNA | DNAm | 0.012 [0.004-0.021] | 0.010 | 0.201 [0.168-0.233] | 0.001 |
| XGBoost | miRNA | RNA | 0.018 [0.008-0.027] | 0.002 | 0.260 [0.229-0.293] | 0.001 |
| XGBoost | DNAm + RNA | miRNA | 0.015 [0.007-0.025] | 0.002 | 0.024 [0.005-0.042] | 0.015 |
| XGBoost | RNA + miRNA | DNAm | 0.006 [-0.001-0.015] | 0.118 | 0.021 [0.002-0.040] | 0.043 |
| XGBoost | DNAm + miRNA | RNA | 0.013 [0.005-0.021] | 0.003 | 0.080 [0.060-0.101] | 0.001 |

**Table S49.** Drop of the macro F1-score from the TCGA test samples of the seven CPTAC-3 types (608 samples) to all 993 CPTAC-3 tumors, with 95% CIs from independent class-stratified bootstraps of both sets.

| **Model** | **TCGA, same 7 types** | **CPTAC-3 (993)** | **Drop [95% CI]** |
| --- | --- | --- | --- |
| DNAm, Logistic Regression | 0.974 | 0.825 | 0.149 [0.128-0.173] |
| DNAm, Random Forest | 0.973 | 0.817 | 0.157 [0.134-0.180] |
| DNAm, SVM | 0.973 | 0.819 | 0.154 [0.133-0.177] |
| DNAm, XGBoost | 0.974 | 0.809 | 0.165 [0.143-0.188] |
| DNAm, Integrated VAE | 0.961 | 0.754 | 0.207 [0.181-0.235] |
| RNA, Logistic Regression | 0.974 | 0.968 | 0.007 [-0.009-0.023] |
| RNA, Random Forest | 0.974 | 0.909 | 0.065 [0.045-0.085] |
| RNA, SVM | 0.978 | 0.948 | 0.030 [0.013-0.048] |
| RNA, XGBoost | 0.981 | 0.838 | 0.143 [0.118-0.170] |
| RNA, Integrated VAE | 0.978 | 0.965 | 0.013 [-0.002-0.030] |
| miRNA, Logistic Regression | 0.957 | 0.691 | 0.265 [0.233-0.298] |
| miRNA, Random Forest | 0.954 | 0.648 | 0.306 [0.275-0.340] |
| miRNA, SVM | 0.958 | 0.688 | 0.270 [0.241-0.302] |
| miRNA, XGBoost | 0.956 | 0.628 | 0.327 [0.295-0.361] |
| miRNA, Integrated VAE | 0.945 | 0.595 | 0.350 [0.323-0.379] |
| DNAm + RNA, Logistic Regression | 0.981 | 0.946 | 0.036 [0.019-0.053] |
| DNAm + RNA, Random Forest | 0.978 | 0.921 | 0.057 [0.039-0.076] |
| DNAm + RNA, SVM | 0.980 | 0.946 | 0.034 [0.017-0.051] |
| DNAm + RNA, XGBoost | 0.982 | 0.886 | 0.097 [0.077-0.117] |
| DNAm + RNA, Integrated VAE | 0.976 | 0.860 | 0.116 [0.094-0.141] |
| DNAm + miRNA, Logistic Regression | 0.974 | 0.709 | 0.265 [0.241-0.290] |
| DNAm + miRNA, Random Forest | 0.971 | 0.855 | 0.115 [0.092-0.141] |
| DNAm + miRNA, SVM | 0.967 | 0.841 | 0.126 [0.102-0.153] |
| DNAm + miRNA, XGBoost | 0.976 | 0.830 | 0.147 [0.121-0.174] |
| DNAm + miRNA, Integrated VAE | 0.967 | 0.799 | 0.169 [0.144-0.194] |
| RNA + miRNA, Logistic Regression | 0.977 | 0.812 | 0.164 [0.142-0.188] |
| RNA + miRNA, Random Forest | 0.976 | 0.860 | 0.116 [0.094-0.138] |
| RNA + miRNA, SVM | 0.981 | 0.864 | 0.117 [0.094-0.143] |
| RNA + miRNA, XGBoost | 0.979 | 0.889 | 0.090 [0.068-0.114] |
| RNA + miRNA, Integrated VAE | 0.971 | 0.597 | 0.375 [0.355-0.394] |
| RNA + miRNA + DNAm, Logistic Regression | 0.981 | 0.925 | 0.057 [0.039-0.076] |
| RNA + miRNA + DNAm, Random Forest | 0.981 | 0.857 | 0.124 [0.105-0.143] |
| RNA + miRNA + DNAm, SVM | 0.980 | 0.894 | 0.085 [0.066-0.107] |
| RNA + miRNA + DNAm, XGBoost | 0.980 | 0.910 | 0.070 [0.050-0.093] |
| RNA + miRNA + DNAm, Integrated VAE | 0.956 | 0.803 | 0.153 [0.127-0.181] |

**Table S50.** Macro F1-score of the saved classifiers refit on the posterior mean of the latent distribution (z = z_mean) or on z = z_mean + exp(0.5 · z_log_var) as in CancerNet. Logistic Regression, SVM, and Random Forest with their saved hyperparameters, refit on the training and validation sets. XGBoost is not included: refitting it with its stored hyperparameters on the same latent vectors (z = z_mean + exp(0.5 · z_log_var)) changed its CPTAC-3 macro F1-score by up to 0.097, more than the differences between the two latent vectors for the other classifiers.

| **Omics** | **Classifier** | **TCGA, z = z_mean** | **TCGA, z = z_mean + exp(0.5 z_log_var)** | **CPTAC-3, z = z_mean** | **CPTAC-3, z = z_mean + exp(0.5 z_log_var)** |
| --- | --- | --- | --- | --- | --- |
| DNAm | Logistic Regression | 0.934 | 0.936 | 0.821 | 0.825 |
| DNAm | Random Forest | 0.934 | 0.932 | 0.813 | 0.817 |
| DNAm | SVM | 0.938 | 0.938 | 0.826 | 0.819 |
| DNAm + RNA | Logistic Regression | 0.952 | 0.955 | 0.949 | 0.948 |
| DNAm + RNA | Random Forest | 0.948 | 0.945 | 0.931 | 0.921 |
| DNAm + RNA | SVM | 0.946 | 0.947 | 0.946 | 0.946 |
| DNAm + miRNA | Logistic Regression | 0.950 | 0.949 | 0.700 | 0.709 |
| DNAm + miRNA | Random Forest | 0.950 | 0.948 | 0.847 | 0.855 |
| DNAm + miRNA | SVM | 0.946 | 0.945 | 0.854 | 0.843 |
| RNA | Logistic Regression | 0.935 | 0.939 | 0.966 | 0.968 |
| RNA | Random Forest | 0.937 | 0.940 | 0.873 | 0.909 |
| RNA | SVM | 0.938 | 0.940 | 0.947 | 0.948 |
| RNA + miRNA | Logistic Regression | 0.960 | 0.959 | 0.823 | 0.809 |
| RNA + miRNA | Random Forest | 0.953 | 0.954 | 0.839 | 0.860 |
| RNA + miRNA | SVM | 0.955 | 0.956 | 0.863 | 0.864 |
| RNA + miRNA + DNAm | Logistic Regression | 0.959 | 0.960 | 0.925 | 0.925 |
| RNA + miRNA + DNAm | Random Forest | 0.958 | 0.953 | 0.856 | 0.857 |
| RNA + miRNA + DNAm | SVM | 0.958 | 0.958 | 0.901 | 0.894 |
| miRNA | Logistic Regression | 0.938 | 0.938 | 0.678 | 0.690 |
| miRNA | Random Forest | 0.930 | 0.929 | 0.656 | 0.648 |
| miRNA | SVM | 0.933 | 0.933 | 0.697 | 0.688 |

**Table S51.** Decoupling and fusion controls with identical classifiers: the four classifiers trained on the frozen late-fusion (single-omics VAEs) or early-fusion (integrated VAE) latent vectors, with hyperparameters chosen on the validation set from one grid shared by all models, trained on the training set only or on the training and validation sets, compared with the saved integrated VAE heads (trained on the training set). All classifiers in this table were fitted with the small grid shared by all models. Logistic Regression fitted over the full grid of regularization strengths and class weightings is given in Table S74.

| **Model** | **Omics** | **Fusion** | **Trained on** | **TCGA** | **CPTAC-3 (490)** | **CPTAC-3 (993)** |
| --- | --- | --- | --- | --- | --- | --- |
| Logistic Regression | DNAm | late | training | 0.937 | 0.851 | 0.822 |
| Logistic Regression | DNAm | late | training + validation | 0.935 | 0.846 | 0.824 |
| Random Forest | DNAm | late | training | 0.927 | 0.850 | 0.822 |
| Random Forest | DNAm | late | training + validation | 0.931 | 0.853 | 0.821 |
| SVM | DNAm | late | training | 0.934 | 0.850 | 0.823 |
| SVM | DNAm | late | training + validation | 0.931 | 0.843 | 0.813 |
| XGBoost | DNAm | late | training | 0.915 | 0.834 | 0.796 |
| XGBoost | DNAm | late | training + validation | 0.927 | 0.844 | 0.812 |
| Integrated VAE head (saved model) | DNAm | - | training | 0.918 | 0.798 | 0.754 |
| Logistic Regression | RNA | late | training | 0.936 | 0.973 | 0.966 |
| Logistic Regression | RNA | late | training + validation | 0.946 | 0.962 | 0.954 |
| Random Forest | RNA | late | training | 0.939 | 0.970 | 0.960 |
| Random Forest | RNA | late | training + validation | 0.942 | 0.967 | 0.953 |
| SVM | RNA | late | training | 0.940 | 0.970 | 0.959 |
| SVM | RNA | late | training + validation | 0.933 | 0.969 | 0.958 |
| XGBoost | RNA | late | training | 0.933 | 0.784 | 0.773 |
| XGBoost | RNA | late | training + validation | 0.942 | 0.915 | 0.889 |
| Integrated VAE head (saved model) | RNA | - | training | 0.933 | 0.971 | 0.965 |
| Logistic Regression | miRNA | late | training | 0.937 | 0.661 | 0.653 |
| Logistic Regression | miRNA | late | training + validation | 0.939 | 0.658 | 0.655 |
| Random Forest | miRNA | late | training | 0.933 | 0.680 | 0.676 |
| Random Forest | miRNA | late | training + validation | 0.935 | 0.679 | 0.672 |
| SVM | miRNA | late | training | 0.934 | 0.667 | 0.666 |
| SVM | miRNA | late | training + validation | 0.938 | 0.665 | 0.652 |
| XGBoost | miRNA | late | training | 0.918 | 0.617 | 0.605 |
| XGBoost | miRNA | late | training + validation | 0.931 | 0.620 | 0.611 |
| Integrated VAE head (saved model) | miRNA | - | training | 0.906 | 0.582 | 0.595 |
| Logistic Regression | DNAm + RNA | late | training | 0.947 | 0.957 | 0.957 |
| Logistic Regression | DNAm + RNA | late | training + validation | 0.956 | 0.930 | 0.908 |
| Random Forest | DNAm + RNA | late | training | 0.947 | 0.976 | 0.971 |
| Random Forest | DNAm + RNA | late | training + validation | 0.950 | 0.967 | 0.964 |
| SVM | DNAm + RNA | late | training | 0.951 | 0.954 | 0.953 |
| SVM | DNAm + RNA | late | training + validation | 0.947 | 0.951 | 0.940 |
| XGBoost | DNAm + RNA | late | training | 0.935 | 0.912 | 0.896 |
| XGBoost | DNAm + RNA | late | training + validation | 0.952 | 0.957 | 0.935 |
| Logistic Regression | DNAm + RNA | early | training | 0.935 | 0.857 | 0.852 |
| Logistic Regression | DNAm + RNA | early | training + validation | 0.935 | 0.769 | 0.766 |
| Random Forest | DNAm + RNA | early | training | 0.933 | 0.793 | 0.793 |
| Random Forest | DNAm + RNA | early | training + validation | 0.947 | 0.788 | 0.795 |
| SVM | DNAm + RNA | early | training | 0.939 | 0.809 | 0.805 |
| SVM | DNAm + RNA | early | training + validation | 0.937 | 0.795 | 0.792 |
| XGBoost | DNAm + RNA | early | training | 0.926 | 0.759 | 0.755 |
| XGBoost | DNAm + RNA | early | training + validation | 0.937 | 0.789 | 0.783 |
| Integrated VAE head (saved model) | DNAm + RNA | early | training | 0.935 | 0.872 | 0.860 |
| Logistic Regression | DNAm + miRNA | late | training | 0.949 | 0.849 | 0.832 |
| Logistic Regression | DNAm + miRNA | late | training + validation | 0.950 | 0.797 | 0.783 |
| Random Forest | DNAm + miRNA | late | training | 0.944 | 0.905 | 0.893 |
| Random Forest | DNAm + miRNA | late | training + validation | 0.951 | 0.897 | 0.880 |
| SVM | DNAm + miRNA | late | training | 0.949 | 0.864 | 0.858 |
| SVM | DNAm + miRNA | late | training + validation | 0.948 | 0.813 | 0.799 |
| XGBoost | DNAm + miRNA | late | training | 0.932 | 0.851 | 0.837 |
| XGBoost | DNAm + miRNA | late | training + validation | 0.946 | 0.815 | 0.784 |
| Logistic Regression | DNAm + miRNA | early | training | 0.937 | 0.875 | 0.839 |
| Logistic Regression | DNAm + miRNA | early | training + validation | 0.940 | 0.851 | 0.816 |
| Random Forest | DNAm + miRNA | early | training | 0.936 | 0.847 | 0.814 |
| Random Forest | DNAm + miRNA | early | training + validation | 0.940 | 0.840 | 0.808 |
| SVM | DNAm + miRNA | early | training | 0.936 | 0.848 | 0.816 |
| SVM | DNAm + miRNA | early | training + validation | 0.943 | 0.834 | 0.803 |
| XGBoost | DNAm + miRNA | early | training | 0.924 | 0.853 | 0.824 |
| XGBoost | DNAm + miRNA | early | training + validation | 0.934 | 0.837 | 0.809 |
| Integrated VAE head (saved model) | DNAm + miRNA | early | training | 0.930 | 0.833 | 0.799 |
| Logistic Regression | RNA + miRNA | late | training | 0.951 | 0.919 | 0.900 |
| Logistic Regression | RNA + miRNA | late | training + validation | 0.953 | 0.743 | 0.738 |
| Random Forest | RNA + miRNA | late | training | 0.951 | 0.951 | 0.933 |
| Random Forest | RNA + miRNA | late | training + validation | 0.959 | 0.953 | 0.944 |
| SVM | RNA + miRNA | late | training | 0.957 | 0.957 | 0.948 |
| SVM | RNA + miRNA | late | training + validation | 0.958 | 0.899 | 0.895 |
| XGBoost | RNA + miRNA | late | training | 0.943 | 0.905 | 0.884 |
| XGBoost | RNA + miRNA | late | training + validation | 0.957 | 0.816 | 0.798 |
| Logistic Regression | RNA + miRNA | early | training | 0.939 | 0.789 | 0.769 |
| Logistic Regression | RNA + miRNA | early | training + validation | 0.942 | 0.834 | 0.819 |
| Random Forest | RNA + miRNA | early | training | 0.937 | 0.745 | 0.738 |
| Random Forest | RNA + miRNA | early | training + validation | 0.950 | 0.659 | 0.650 |
| SVM | RNA + miRNA | early | training | 0.944 | 0.722 | 0.708 |
| SVM | RNA + miRNA | early | training + validation | 0.941 | 0.673 | 0.660 |
| XGBoost | RNA + miRNA | early | training | 0.927 | 0.633 | 0.624 |
| XGBoost | RNA + miRNA | early | training + validation | 0.940 | 0.675 | 0.668 |
| Integrated VAE head (saved model) | RNA + miRNA | early | training | 0.935 | 0.601 | 0.597 |
| Logistic Regression | RNA + miRNA + DNAm | late | training | 0.959 | 0.958 | 0.948 |
| Logistic Regression | RNA + miRNA + DNAm | late | training + validation | 0.959 | 0.877 | 0.862 |
| Random Forest | RNA + miRNA + DNAm | late | training | 0.958 | 0.972 | 0.961 |
| Random Forest | RNA + miRNA + DNAm | late | training + validation | 0.966 | 0.959 | 0.949 |
| SVM | RNA + miRNA + DNAm | late | training | 0.960 | 0.960 | 0.951 |
| SVM | RNA + miRNA + DNAm | late | training + validation | 0.953 | 0.920 | 0.910 |
| XGBoost | RNA + miRNA + DNAm | late | training | 0.940 | 0.931 | 0.911 |
| XGBoost | RNA + miRNA + DNAm | late | training + validation | 0.954 | 0.870 | 0.854 |
| Logistic Regression | RNA + miRNA + DNAm | early | training | 0.941 | 0.901 | 0.874 |
| Logistic Regression | RNA + miRNA + DNAm | early | training + validation | 0.949 | 0.888 | 0.864 |
| Random Forest | RNA + miRNA + DNAm | early | training | 0.931 | 0.905 | 0.883 |
| Random Forest | RNA + miRNA + DNAm | early | training + validation | 0.942 | 0.893 | 0.873 |
| SVM | RNA + miRNA + DNAm | early | training | 0.940 | 0.911 | 0.888 |
| SVM | RNA + miRNA + DNAm | early | training + validation | 0.939 | 0.908 | 0.883 |
| XGBoost | RNA + miRNA + DNAm | early | training | 0.917 | 0.847 | 0.819 |
| XGBoost | RNA + miRNA + DNAm | early | training + validation | 0.936 | 0.868 | 0.836 |
| Integrated VAE head (saved model) | RNA + miRNA + DNAm | early | training | 0.922 | 0.819 | 0.803 |

**Table S52.** Representation, re-training, normalization, and raw-feature analyses. VAEs (re-implemented with the CancerNet settings), an encoder of the same architecture without decoder and KL term, and PCA (100 components), each with Logistic Regression (grid on the validation set, refit on the training and validation sets) or with its own classification head, on the original split (seed 0) and on three patient-grouped splits (seeds 0-2; PCA also on seeds 3 and 4); within-sample normalizations of miRNA and RNA; and Logistic Regression on raw features. Raw-feature RNA models with other library-size definitions are given in Table S76, and further normalizations in Table S84.

| Analysis | Split | Seed | Representation / normalization | Classifier | Omics | TCGA | CPTAC-3 (490) | CPTAC-3 (993) |
| --- | --- | --- | --- | --- | --- | --- | --- | --- |
| Representation | original | 0 | VAE (re-implemented) | head | RNA | 0.927 | 0.758 | 0.730 |
| Representation | original | 0 | VAE (re-implemented) | head | miRNA | 0.904 | 0.386 | 0.392 |
| Representation | original | 0 | VAE (re-implemented) | head | DNAm | 0.919 | 0.874 | 0.840 |
| Representation | original | 0 | VAE (re-implemented) | Logistic Regression | DNAm | 0.923 | 0.867 | 0.847 |
| Representation | original | 0 | VAE (re-implemented) | Logistic Regression | RNA | 0.936 | 0.693 | 0.665 |
| Representation | original | 0 | VAE (re-implemented) | Logistic Regression | miRNA | 0.915 | 0.639 | 0.652 |
| Representation | original | 0 | VAE (re-implemented) | Logistic Regression | DNAm + RNA | 0.943 | 0.862 | 0.847 |
| Representation | original | 0 | VAE (re-implemented) | Logistic Regression | DNAm + miRNA | 0.937 | 0.785 | 0.781 |
| Representation | original | 0 | VAE (re-implemented) | Logistic Regression | RNA + miRNA | 0.946 | 0.757 | 0.739 |
| Representation | original | 0 | VAE (re-implemented) | Logistic Regression | RNA + miRNA + DNAm | 0.947 | 0.684 | 0.678 |
| Representation | original | 0 | encoder without decoder and KL | head | RNA | 0.913 | 0.759 | 0.740 |
| Representation | original | 0 | encoder without decoder and KL | head | miRNA | 0.876 | 0.211 | 0.210 |
| Representation | original | 0 | encoder without decoder and KL | head | DNAm | 0.919 | 0.864 | 0.841 |
| Representation | original | 0 | encoder without decoder and KL | Logistic Regression | DNAm | 0.909 | 0.882 | 0.872 |
| Representation | original | 0 | encoder without decoder and KL | Logistic Regression | RNA | 0.929 | 0.806 | 0.797 |
| Representation | original | 0 | encoder without decoder and KL | Logistic Regression | miRNA | 0.885 | 0.290 | 0.291 |
| Representation | original | 0 | encoder without decoder and KL | Logistic Regression | DNAm + RNA | 0.943 | 0.913 | 0.891 |
| Representation | original | 0 | encoder without decoder and KL | Logistic Regression | DNAm + miRNA | 0.937 | 0.611 | 0.613 |
| Representation | original | 0 | encoder without decoder and KL | Logistic Regression | RNA + miRNA | 0.949 | 0.659 | 0.660 |
| Representation | original | 0 | encoder without decoder and KL | Logistic Regression | RNA + miRNA + DNAm | 0.944 | 0.657 | 0.656 |
| Representation | original | 0 | PCA | Logistic Regression | DNAm | 0.910 | 0.838 | 0.797 |
| Representation | original | 0 | PCA | Logistic Regression | RNA | 0.927 | 0.858 | 0.858 |
| Representation | original | 0 | PCA | Logistic Regression | miRNA | 0.920 | 0.349 | 0.378 |
| Representation | original | 0 | PCA | Logistic Regression | DNAm + RNA | 0.942 | 0.876 | 0.855 |
| Representation | original | 0 | PCA | Logistic Regression | DNAm + miRNA | 0.932 | 0.502 | 0.511 |
| Representation | original | 0 | PCA | Logistic Regression | RNA + miRNA | 0.947 | 0.686 | 0.698 |
| Representation | original | 0 | PCA | Logistic Regression | RNA + miRNA + DNAm | 0.948 | 0.706 | 0.689 |
| Representation | patient-grouped | 0 | VAE (re-implemented) | head | RNA | 0.931 | 0.917 | 0.903 |
| Representation | patient-grouped | 0 | VAE (re-implemented) | head | miRNA | 0.908 | 0.348 | 0.349 |
| Representation | patient-grouped | 0 | VAE (re-implemented) | head | DNAm | 0.912 | 0.882 | 0.855 |
| Representation | patient-grouped | 0 | VAE (re-implemented) | Logistic Regression | DNAm | 0.929 | 0.914 | 0.898 |
| Representation | patient-grouped | 0 | VAE (re-implemented) | Logistic Regression | RNA | 0.939 | 0.933 | 0.925 |
| Representation | patient-grouped | 0 | VAE (re-implemented) | Logistic Regression | miRNA | 0.914 | 0.663 | 0.658 |
| Representation | patient-grouped | 0 | VAE (re-implemented) | Logistic Regression | DNAm + RNA | 0.950 | 0.958 | 0.953 |
| Representation | patient-grouped | 0 | VAE (re-implemented) | Logistic Regression | DNAm + miRNA | 0.923 | 0.786 | 0.788 |
| Representation | patient-grouped | 0 | VAE (re-implemented) | Logistic Regression | RNA + miRNA | 0.934 | 0.745 | 0.741 |
| Representation | patient-grouped | 0 | VAE (re-implemented) | Logistic Regression | RNA + miRNA + DNAm | 0.953 | 0.964 | 0.956 |
| Representation | patient-grouped | 0 | encoder without decoder and KL | head | RNA | 0.930 | 0.808 | 0.800 |
| Representation | patient-grouped | 0 | encoder without decoder and KL | head | miRNA | 0.886 | 0.229 | 0.245 |
| Representation | patient-grouped | 0 | encoder without decoder and KL | head | DNAm | 0.931 | 0.877 | 0.846 |
| Representation | patient-grouped | 0 | encoder without decoder and KL | Logistic Regression | DNAm | 0.924 | 0.884 | 0.857 |
| Representation | patient-grouped | 0 | encoder without decoder and KL | Logistic Regression | RNA | 0.935 | 0.751 | 0.737 |
| Representation | patient-grouped | 0 | encoder without decoder and KL | Logistic Regression | miRNA | 0.888 | 0.362 | 0.353 |
| Representation | patient-grouped | 0 | encoder without decoder and KL | Logistic Regression | DNAm + RNA | 0.949 | 0.739 | 0.698 |
| Representation | patient-grouped | 0 | encoder without decoder and KL | Logistic Regression | DNAm + miRNA | 0.935 | 0.762 | 0.747 |
| Representation | patient-grouped | 0 | encoder without decoder and KL | Logistic Regression | RNA + miRNA | 0.940 | 0.683 | 0.682 |
| Representation | patient-grouped | 0 | encoder without decoder and KL | Logistic Regression | RNA + miRNA + DNAm | 0.946 | 0.716 | 0.686 |
| Representation | patient-grouped | 0 | PCA | Logistic Regression | DNAm | 0.930 | 0.843 | 0.796 |
| Representation | patient-grouped | 0 | PCA | Logistic Regression | RNA | 0.927 | 0.931 | 0.928 |
| Representation | patient-grouped | 0 | PCA | Logistic Regression | miRNA | 0.920 | 0.404 | 0.418 |
| Representation | patient-grouped | 0 | PCA | Logistic Regression | DNAm + RNA | 0.942 | 0.894 | 0.869 |
| Representation | patient-grouped | 0 | PCA | Logistic Regression | DNAm + miRNA | 0.938 | 0.522 | 0.513 |
| Representation | patient-grouped | 0 | PCA | Logistic Regression | RNA + miRNA | 0.941 | 0.649 | 0.663 |
| Representation | patient-grouped | 0 | PCA | Logistic Regression | RNA + miRNA + DNAm | 0.952 | 0.670 | 0.662 |
| Representation | patient-grouped | 1 | VAE (re-implemented) | head | RNA | 0.913 | 0.899 | 0.888 |
| Representation | patient-grouped | 1 | VAE (re-implemented) | head | miRNA | 0.899 | 0.674 | 0.675 |
| Representation | patient-grouped | 1 | VAE (re-implemented) | head | DNAm | 0.928 | 0.813 | 0.775 |
| Representation | patient-grouped | 1 | VAE (re-implemented) | Logistic Regression | DNAm | 0.938 | 0.883 | 0.848 |
| Representation | patient-grouped | 1 | VAE (re-implemented) | Logistic Regression | RNA | 0.931 | 0.938 | 0.924 |
| Representation | patient-grouped | 1 | VAE (re-implemented) | Logistic Regression | miRNA | 0.922 | 0.691 | 0.683 |
| Representation | patient-grouped | 1 | VAE (re-implemented) | Logistic Regression | DNAm + RNA | 0.948 | 0.946 | 0.935 |
| Representation | patient-grouped | 1 | VAE (re-implemented) | Logistic Regression | DNAm + miRNA | 0.952 | 0.862 | 0.824 |
| Representation | patient-grouped | 1 | VAE (re-implemented) | Logistic Regression | RNA + miRNA | 0.951 | 0.911 | 0.898 |
| Representation | patient-grouped | 1 | VAE (re-implemented) | Logistic Regression | RNA + miRNA + DNAm | 0.955 | 0.913 | 0.896 |
| Representation | patient-grouped | 1 | encoder without decoder and KL | head | RNA | 0.925 | 0.910 | 0.899 |
| Representation | patient-grouped | 1 | encoder without decoder and KL | head | miRNA | 0.892 | 0.534 | 0.539 |
| Representation | patient-grouped | 1 | encoder without decoder and KL | head | DNAm | 0.920 | 0.896 | 0.867 |
| Representation | patient-grouped | 1 | encoder without decoder and KL | Logistic Regression | DNAm | 0.931 | 0.886 | 0.853 |
| Representation | patient-grouped | 1 | encoder without decoder and KL | Logistic Regression | RNA | 0.927 | 0.834 | 0.836 |
| Representation | patient-grouped | 1 | encoder without decoder and KL | Logistic Regression | miRNA | 0.903 | 0.642 | 0.615 |
| Representation | patient-grouped | 1 | encoder without decoder and KL | Logistic Regression | DNAm + RNA | 0.936 | 0.903 | 0.894 |
| Representation | patient-grouped | 1 | encoder without decoder and KL | Logistic Regression | DNAm + miRNA | 0.940 | 0.776 | 0.755 |
| Representation | patient-grouped | 1 | encoder without decoder and KL | Logistic Regression | RNA + miRNA | 0.945 | 0.784 | 0.792 |
| Representation | patient-grouped | 1 | encoder without decoder and KL | Logistic Regression | RNA + miRNA + DNAm | 0.945 | 0.700 | 0.686 |
| Representation | patient-grouped | 1 | PCA | Logistic Regression | DNAm | 0.932 | 0.822 | 0.788 |
| Representation | patient-grouped | 1 | PCA | Logistic Regression | RNA | 0.938 | 0.922 | 0.912 |
| Representation | patient-grouped | 1 | PCA | Logistic Regression | miRNA | 0.923 | 0.385 | 0.395 |
| Representation | patient-grouped | 1 | PCA | Logistic Regression | DNAm + RNA | 0.948 | 0.911 | 0.879 |
| Representation | patient-grouped | 1 | PCA | Logistic Regression | DNAm + miRNA | 0.943 | 0.478 | 0.477 |
| Representation | patient-grouped | 1 | PCA | Logistic Regression | RNA + miRNA | 0.943 | 0.700 | 0.709 |
| Representation | patient-grouped | 1 | PCA | Logistic Regression | RNA + miRNA + DNAm | 0.952 | 0.752 | 0.732 |
| Representation | patient-grouped | 2 | VAE (re-implemented) | head | RNA | 0.907 | 0.688 | 0.691 |
| Representation | patient-grouped | 2 | VAE (re-implemented) | head | miRNA | 0.889 | 0.589 | 0.599 |
| Representation | patient-grouped | 2 | VAE (re-implemented) | head | DNAm | 0.921 | 0.912 | 0.896 |
| Representation | patient-grouped | 2 | VAE (re-implemented) | Logistic Regression | DNAm | 0.935 | 0.891 | 0.857 |
| Representation | patient-grouped | 2 | VAE (re-implemented) | Logistic Regression | RNA | 0.929 | 0.880 | 0.864 |
| Representation | patient-grouped | 2 | VAE (re-implemented) | Logistic Regression | miRNA | 0.911 | 0.568 | 0.594 |
| Representation | patient-grouped | 2 | VAE (re-implemented) | Logistic Regression | DNAm + RNA | 0.948 | 0.888 | 0.841 |
| Representation | patient-grouped | 2 | VAE (re-implemented) | Logistic Regression | DNAm + miRNA | 0.937 | 0.869 | 0.850 |
| Representation | patient-grouped | 2 | VAE (re-implemented) | Logistic Regression | RNA + miRNA | 0.933 | 0.679 | 0.679 |
| Representation | patient-grouped | 2 | VAE (re-implemented) | Logistic Regression | RNA + miRNA + DNAm | 0.942 | 0.703 | 0.672 |
| Representation | patient-grouped | 2 | encoder without decoder and KL | head | RNA | 0.923 | 0.847 | 0.831 |
| Representation | patient-grouped | 2 | encoder without decoder and KL | head | miRNA | 0.871 | 0.457 | 0.462 |
| Representation | patient-grouped | 2 | encoder without decoder and KL | head | DNAm | 0.925 | 0.856 | 0.838 |
| Representation | patient-grouped | 2 | encoder without decoder and KL | Logistic Regression | DNAm | 0.926 | 0.873 | 0.845 |
| Representation | patient-grouped | 2 | encoder without decoder and KL | Logistic Regression | RNA | 0.922 | 0.822 | 0.785 |
| Representation | patient-grouped | 2 | encoder without decoder and KL | Logistic Regression | miRNA | 0.870 | 0.450 | 0.473 |
| Representation | patient-grouped | 2 | encoder without decoder and KL | Logistic Regression | DNAm + RNA | 0.939 | 0.895 | 0.862 |
| Representation | patient-grouped | 2 | encoder without decoder and KL | Logistic Regression | DNAm + miRNA | 0.937 | 0.779 | 0.770 |
| Representation | patient-grouped | 2 | encoder without decoder and KL | Logistic Regression | RNA + miRNA | 0.931 | 0.811 | 0.792 |
| Representation | patient-grouped | 2 | encoder without decoder and KL | Logistic Regression | RNA + miRNA + DNAm | 0.943 | 0.836 | 0.806 |
| Representation | patient-grouped | 2 | PCA | Logistic Regression | DNAm | 0.924 | 0.852 | 0.818 |
| Representation | patient-grouped | 2 | PCA | Logistic Regression | RNA | 0.927 | 0.819 | 0.819 |
| Representation | patient-grouped | 2 | PCA | Logistic Regression | miRNA | 0.912 | 0.368 | 0.385 |
| Representation | patient-grouped | 2 | PCA | Logistic Regression | DNAm + RNA | 0.949 | 0.900 | 0.864 |
| Representation | patient-grouped | 2 | PCA | Logistic Regression | DNAm + miRNA | 0.943 | 0.434 | 0.432 |
| Representation | patient-grouped | 2 | PCA | Logistic Regression | RNA + miRNA | 0.936 | 0.651 | 0.655 |
| Representation | patient-grouped | 2 | PCA | Logistic Regression | RNA + miRNA + DNAm | 0.957 | 0.731 | 0.720 |
| Representation | patient-grouped | 3 | PCA | Logistic Regression | DNAm | 0.915 | 0.840 | 0.804 |
| Representation | patient-grouped | 3 | PCA | Logistic Regression | RNA | 0.923 | 0.896 | 0.890 |
| Representation | patient-grouped | 3 | PCA | Logistic Regression | miRNA | 0.916 | 0.221 | 0.243 |
| Representation | patient-grouped | 3 | PCA | Logistic Regression | DNAm + RNA | 0.945 | 0.910 | 0.882 |
| Representation | patient-grouped | 3 | PCA | Logistic Regression | DNAm + miRNA | 0.938 | 0.331 | 0.344 |
| Representation | patient-grouped | 3 | PCA | Logistic Regression | RNA + miRNA | 0.949 | 0.669 | 0.676 |
| Representation | patient-grouped | 3 | PCA | Logistic Regression | RNA + miRNA + DNAm | 0.951 | 0.816 | 0.805 |
| Representation | patient-grouped | 4 | PCA | Logistic Regression | DNAm | 0.912 | 0.817 | 0.780 |
| Representation | patient-grouped | 4 | PCA | Logistic Regression | RNA | 0.927 | 0.716 | 0.731 |
| Representation | patient-grouped | 4 | PCA | Logistic Regression | miRNA | 0.926 | 0.292 | 0.310 |
| Representation | patient-grouped | 4 | PCA | Logistic Regression | DNAm + RNA | 0.941 | 0.878 | 0.842 |
| Representation | patient-grouped | 4 | PCA | Logistic Regression | DNAm + miRNA | 0.936 | 0.418 | 0.427 |
| Representation | patient-grouped | 4 | PCA | Logistic Regression | RNA + miRNA | 0.946 | 0.764 | 0.765 |
| Representation | patient-grouped | 4 | PCA | Logistic Regression | RNA + miRNA + DNAm | 0.942 | 0.813 | 0.784 |
| Normalization | original | - | log2(RPM+1) (paper) | LogReg on 1881 features | miRNA | 0.915 | 0.547 | 0.559 |
| Normalization | original | 0 | log2(RPM+1) (paper) | VAE + LogReg | miRNA | 0.914 | 0.639 | 0.652 |
| Normalization | original | 0 | log2(RPM+1) (paper) | VAE head | miRNA | 0.904 | 0.386 | 0.392 |
| Normalization | original | 1 | log2(RPM+1) (paper) | VAE + LogReg | miRNA | 0.916 | 0.829 | 0.824 |
| Normalization | original | 1 | log2(RPM+1) (paper) | VAE head | miRNA | 0.906 | 0.806 | 0.801 |
| Normalization | original | 2 | log2(RPM+1) (paper) | VAE + LogReg | miRNA | 0.918 | 0.568 | 0.575 |
| Normalization | original | 2 | log2(RPM+1) (paper) | VAE head | miRNA | 0.889 | 0.477 | 0.471 |
| Normalization | original | - | per-sample rank | LogReg on 1881 features | miRNA | 0.913 | 0.562 | 0.578 |
| Normalization | original | 0 | per-sample rank | VAE + LogReg | miRNA | 0.886 | 0.660 | 0.675 |
| Normalization | original | 0 | per-sample rank | VAE head | miRNA | 0.856 | 0.545 | 0.558 |
| Normalization | original | 1 | per-sample rank | VAE + LogReg | miRNA | 0.872 | 0.541 | 0.555 |
| Normalization | original | 1 | per-sample rank | VAE head | miRNA | 0.861 | 0.662 | 0.672 |
| Normalization | original | 2 | per-sample rank | VAE + LogReg | miRNA | 0.886 | 0.620 | 0.653 |
| Normalization | original | 2 | per-sample rank | VAE head | miRNA | 0.828 | 0.511 | 0.528 |
| Normalization | original | - | per-sample median centering | LogReg on 1881 features | miRNA | 0.902 | 0.476 | 0.499 |
| Normalization | original | 0 | per-sample median centering | VAE + LogReg | miRNA | 0.884 | 0.340 | 0.369 |
| Normalization | original | 0 | per-sample median centering | VAE head | miRNA | 0.847 | 0.435 | 0.461 |
| Normalization | original | 1 | per-sample median centering | VAE + LogReg | miRNA | 0.875 | 0.475 | 0.478 |
| Normalization | original | 1 | per-sample median centering | VAE head | miRNA | 0.848 | 0.752 | 0.759 |
| Normalization | original | 2 | per-sample median centering | VAE + LogReg | miRNA | 0.880 | 0.436 | 0.461 |
| Normalization | original | 2 | per-sample median centering | VAE head | miRNA | 0.795 | 0.426 | 0.450 |
| Normalization | original | - | log2(count+1) (paper) | LogReg on 2000 features | RNA | 0.944 | 0.747 | 0.742 |
| Normalization | original | 0 | log2(count+1) (paper) | VAE + LogReg | RNA | 0.936 | 0.693 | 0.665 |
| Normalization | original | 0 | log2(count+1) (paper) | VAE head | RNA | 0.927 | 0.758 | 0.730 |
| Normalization | original | - | log2(CPM+1) | LogReg on 2000 features | RNA | 0.945 | 0.370 | 0.406 |
| Normalization | original | 0 | log2(CPM+1) | VAE + LogReg | RNA | 0.940 | 0.874 | 0.847 |
| Normalization | original | 0 | log2(CPM+1) | VAE head | RNA | 0.927 | 0.798 | 0.788 |
| Raw features | original | - | log2(count+1) | Logistic Regression on 10,000 most variable genes | RNA | 0.951 | 0.932 | 0.930 |
| Raw features | original | - | log2(CPM+1) | Logistic Regression on 10,000 most variable genes | RNA | 0.950 | 0.805 | 0.791 |

**Table S53.** Accuracy on TCGA test samples from patients who also contributed a sample to the training or validation set (shared patient) and on the other test samples, split by tumor and normal tissue, and the macro F1-score with and without the shared-patient samples. MOGONET triple omics: fusion layer of the dual-omics models (1,089 units).

| Model | Tumor, shared patient (n=95) | Tumor, other (n=1,890) | Normal, shared patient (n=59) | Normal, other (n=19) | Macro F1, all | Macro F1, without shared patients |
| --- | --- | --- | --- | --- | --- | --- |
| DNAm, Logistic Regression | 0.958 | 0.959 | 0.864 | 0.842 | 0.936 | 0.935 |
| RNA, Logistic Regression | 0.947 | 0.959 | 0.864 | 0.842 | 0.936 | 0.936 |
| miRNA, Logistic Regression | 0.937 | 0.951 | 0.847 | 0.895 | 0.937 | 0.938 |
| DNAm, RF | 0.958 | 0.956 | 0.881 | 0.895 | 0.932 | 0.930 |
| RNA, RF | 0.937 | 0.960 | 0.881 | 0.842 | 0.940 | 0.939 |
| miRNA, RF | 0.926 | 0.947 | 0.847 | 0.842 | 0.929 | 0.929 |
| DNAm, SVM | 0.958 | 0.958 | 0.881 | 0.895 | 0.938 | 0.934 |
| RNA, SVM | 0.937 | 0.959 | 0.864 | 0.842 | 0.940 | 0.940 |
| miRNA, SVM | 0.937 | 0.949 | 0.864 | 0.895 | 0.933 | 0.934 |
| DNAm, XGBoost | 0.958 | 0.952 | 0.881 | 0.895 | 0.928 | 0.926 |
| RNA, XGBoost | 0.926 | 0.963 | 0.864 | 0.842 | 0.939 | 0.940 |
| miRNA, XGBoost | 0.947 | 0.948 | 0.864 | 0.895 | 0.937 | 0.935 |
| RNA + miRNA + DNAm, Logistic Regression | 0.968 | 0.972 | 0.898 | 0.895 | 0.960 | 0.957 |
| RNA + miRNA + DNAm, RF | 0.947 | 0.970 | 0.881 | 0.947 | 0.953 | 0.955 |
| RNA + miRNA + DNAm, SVM | 0.958 | 0.969 | 0.898 | 0.947 | 0.958 | 0.955 |
| RNA + miRNA + DNAm, XGBoost | 0.968 | 0.972 | 0.881 | 0.895 | 0.962 | 0.960 |
| DNAm + RNA, Logistic Regression | 0.958 | 0.970 | 0.864 | 0.895 | 0.953 | 0.953 |
| DNAm + RNA, RF | 0.947 | 0.966 | 0.881 | 0.842 | 0.945 | 0.945 |
| DNAm + RNA, SVM | 0.958 | 0.967 | 0.864 | 0.842 | 0.947 | 0.945 |
| DNAm + RNA, XGBoost | 0.968 | 0.965 | 0.847 | 0.789 | 0.947 | 0.944 |
| DNAm + miRNA, Logistic Regression | 0.968 | 0.962 | 0.898 | 0.895 | 0.949 | 0.948 |
| DNAm + miRNA, RF | 0.968 | 0.962 | 0.881 | 0.842 | 0.948 | 0.946 |
| DNAm + miRNA, SVM | 0.947 | 0.962 | 0.898 | 0.895 | 0.945 | 0.945 |
| DNAm + miRNA, XGBoost | 0.968 | 0.962 | 0.915 | 0.895 | 0.950 | 0.947 |
| RNA + miRNA, Logistic Regression | 0.947 | 0.972 | 0.881 | 0.947 | 0.959 | 0.962 |
| RNA + miRNA, RF | 0.926 | 0.968 | 0.898 | 0.947 | 0.954 | 0.956 |
| RNA + miRNA, SVM | 0.947 | 0.969 | 0.881 | 0.947 | 0.956 | 0.956 |
| RNA + miRNA, XGBoost | 0.947 | 0.970 | 0.898 | 0.947 | 0.956 | 0.956 |
| DNAm, Integrated VAE | 0.968 | 0.946 | 0.831 | 0.895 | 0.918 | 0.917 |
| RNA, Integrated VAE | 0.916 | 0.952 | 0.847 | 0.789 | 0.933 | 0.934 |
| miRNA, Integrated VAE | 0.916 | 0.931 | 0.847 | 0.947 | 0.906 | 0.907 |
| DNAm + RNA, Integrated VAE | 0.937 | 0.959 | 0.881 | 0.842 | 0.935 | 0.935 |
| DNAm + miRNA, Integrated VAE | 0.937 | 0.955 | 0.864 | 0.842 | 0.930 | 0.930 |
| RNA + miRNA, Integrated VAE | 0.926 | 0.953 | 0.898 | 0.895 | 0.935 | 0.934 |
| RNA + miRNA + DNAm, Integrated VAE | 0.916 | 0.945 | 0.898 | 0.947 | 0.922 | 0.922 |
| DNAm, MLP | 0.958 | 0.957 | 0.881 | 0.895 | 0.931 | 0.930 |
| RNA, MLP | 0.937 | 0.960 | 0.864 | 0.842 | 0.940 | 0.940 |
| miRNA, MLP | 0.937 | 0.946 | 0.847 | 0.895 | 0.933 | 0.933 |
| DNAm + RNA, MLP | 0.926 | 0.963 | 0.864 | 0.842 | 0.935 | 0.935 |
| DNAm + miRNA, MLP | 0.968 | 0.965 | 0.864 | 0.842 | 0.949 | 0.950 |
| RNA + miRNA, MLP | 0.937 | 0.967 | 0.898 | 0.947 | 0.955 | 0.957 |
| RNA + miRNA + DNAm, MLP | 0.958 | 0.975 | 0.864 | 0.842 | 0.956 | 0.957 |
| DNAm, MOGONET | 0.916 | 0.937 | 0.847 | 0.895 | 0.902 | 0.903 |
| RNA, MOGONET | 0.926 | 0.956 | 0.847 | 0.842 | 0.929 | 0.931 |
| miRNA, MOGONET | 0.937 | 0.934 | 0.881 | 0.947 | 0.912 | 0.912 |
| DNAm + RNA, MOGONET | 0.937 | 0.960 | 0.847 | 0.895 | 0.934 | 0.937 |
| DNAm + miRNA, MOGONET | 0.947 | 0.950 | 0.898 | 0.947 | 0.923 | 0.924 |
| RNA + miRNA, MOGONET | 0.926 | 0.954 | 0.898 | 0.842 | 0.932 | 0.933 |
| RNA + miRNA + DNAm, MOGONET | 0.926 | 0.959 | 0.898 | 0.947 | 0.928 | 0.931 |
| DNAm, Logistic Regression (no VAE) | 0.958 | 0.966 | 0.881 | 0.842 | 0.948 | 0.947 |
| DNAm, RF (no VAE) | 0.821 | 0.834 | 0.712 | 0.737 | 0.731 | 0.731 |
| DNAm, SVM (no VAE) | 0.926 | 0.941 | 0.864 | 0.895 | 0.917 | 0.918 |
| DNAm, XGBoost (no VAE) | 0.958 | 0.938 | 0.831 | 0.895 | 0.908 | 0.907 |
| DNAm, MLP (no VAE) | 0.958 | 0.951 | 0.729 | 0.737 | 0.919 | 0.923 |
| miRNA, Logistic Regression (no VAE) | 0.968 | 0.948 | 0.847 | 0.842 | 0.939 | 0.935 |
| miRNA, RF (no VAE) | 0.895 | 0.907 | 0.814 | 0.789 | 0.858 | 0.859 |
| miRNA, SVM (no VAE) | 0.958 | 0.951 | 0.932 | 0.895 | 0.945 | 0.941 |
| miRNA, XGBoost (no VAE) | 0.916 | 0.943 | 0.864 | 0.895 | 0.925 | 0.926 |
| miRNA, MLP (no VAE) | 0.916 | 0.943 | 0.864 | 0.789 | 0.917 | 0.918 |

**Table S54a.** Late fusion at the level of class probabilities of the single-omics Logistic Regression models (macro F1-score): equal weights, weights from the out-of-distribution (OOD) score (1 minus the TCGA-validation percentile of the Mahalanobis distance to the nearest class centroid), an OOD gate that drops a layer above the 99th TCGA percentile, and entropy weights; all rules fitted on TCGA only. Best single layer for reference. The single-omics models of this table are the small-grid Logistic Regression models of Table S51 (trained on the training and validation sets); the same averaging on the saved classifiers is given in Table S45.

| **Set** | **Omics** | **probability average** | **OOD-weighted average** | **OOD gate (p99)** | **entropy-weighted average** | **best single layer** |
| --- | --- | --- | --- | --- | --- | --- |
| TCGA test | DNAm + RNA | 0.953 | 0.950 | 0.950 | 0.955 | 0.946 |
| TCGA test | DNAm + miRNA | 0.952 | 0.948 | 0.951 | 0.951 | 0.939 |
| TCGA test | RNA + miRNA | 0.955 | 0.950 | 0.955 | 0.954 | 0.946 |
| TCGA test | RNA + miRNA + DNAm | 0.956 | 0.954 | 0.957 | 0.958 | 0.946 |
| CPTAC-3 (490) | DNAm + RNA | 0.950 | 0.950 | 0.952 | 0.954 | 0.962 |
| CPTAC-3 (490) | DNAm + miRNA | 0.900 | 0.910 | 0.894 | 0.901 | 0.846 |
| CPTAC-3 (490) | RNA + miRNA | 0.947 | 0.953 | 0.952 | 0.954 | 0.962 |
| CPTAC-3 (490) | RNA + miRNA + DNAm | 0.966 | 0.952 | 0.948 | 0.954 | 0.962 |
| CPTAC-3 (993) | DNAm + RNA | 0.936 | 0.947 | 0.941 | 0.944 | 0.954 |
| CPTAC-3 (993) | DNAm + miRNA | 0.890 | 0.882 | 0.883 | 0.893 | 0.824 |
| CPTAC-3 (993) | RNA + miRNA | 0.936 | 0.941 | 0.944 | 0.942 | 0.954 |
| CPTAC-3 (993) | RNA + miRNA + DNAm | 0.954 | 0.946 | 0.940 | 0.946 | 0.954 |

**Table S54b.** Fraction of samples whose latent vector lies beyond the 99th percentile of the TCGA validation set (Mahalanobis distance to the nearest TCGA class centroid), and the median percentile, per omics layer.

| **Set** | **Omics** | **Fraction above TCGA 99th percentile** | **Median percentile** |
| --- | --- | --- | --- |
| TCGA test | RNA | 0.014 | 0.527 |
| TCGA test | miRNA | 0.011 | 0.493 |
| TCGA test | DNAm | 0.012 | 0.531 |
| CPTAC-3 (490) | RNA | 0.198 | 0.918 |
| CPTAC-3 (490) | miRNA | 0.659 | 0.995 |
| CPTAC-3 (490) | DNAm | 0.057 | 0.764 |
| CPTAC-3 (993) | RNA | 0.142 | 0.891 |
| CPTAC-3 (993) | miRNA | 0.566 | 0.992 |
| CPTAC-3 (993) | DNAm | 0.058 | 0.802 |

**Table S54c.** Cohort-level miRNA offset estimated on a random half of the CPTAC-3 tumors without their labels (per-miRNA median of the half minus the TCGA training median) and applied to the other half; macro F1-score on the held-out half, mean ± SD over ten random halves.

| **Set** | **Correction** | **miRNA, Logistic Regression** | **RNA + miRNA, Logistic Regression** | **RNA + miRNA + DNAm, Logistic Regression** | **miRNA, Integrated VAE** |
| --- | --- | --- | --- | --- | --- |
| CPTAC-3 (490) | none | 0.693 ± 0.017 | 0.819 ± 0.010 | 0.940 ± 0.005 | 0.573 ± 0.016 |
| CPTAC-3 (490) | offset from the calibration half | 0.916 ± 0.013 | 0.961 ± 0.007 | 0.955 ± 0.008 | 0.774 ± 0.019 |
| CPTAC-3 (993) | none | 0.691 ± 0.011 | 0.809 ± 0.011 | 0.922 ± 0.006 | 0.594 ± 0.011 |
| CPTAC-3 (993) | offset from the calibration half | 0.923 ± 0.007 | 0.955 ± 0.006 | 0.951 ± 0.007 | 0.821 ± 0.012 |

**Table S55a.** miRNA library composition by cancer type: median share of the reads of the 20 most abundant TCGA miRNAs, and median number of detected miRNAs (RPM > 0; of 1,881).

| **Cohort** | **Class** | **n** | **Top-20 share** | **Detected miRNAs** |
| --- | --- | --- | --- | --- |
| TCGA | ACC | 79 | 0.754 | 634.000 |
| TCGA | BLCA | 408 | 0.793 | 668.500 |
| TCGA | BRCA | 1076 | 0.822 | 576.000 |
| TCGA | CESC | 306 | 0.801 | 652.000 |
| TCGA | CHOL | 36 | 0.814 | 607.000 |
| TCGA | COAD | 448 | 0.737 | 592.000 |
| TCGA | DLBC | 47 | 0.737 | 657.000 |
| TCGA | ESCA | 162 | 0.780 | 623.000 |
| TCGA | HNSC | 497 | 0.806 | 666.000 |
| TCGA | KICH | 65 | 0.817 | 552.000 |
| TCGA | KIRC | 513 | 0.841 | 518.000 |
| TCGA | KIRP | 289 | 0.862 | 593.000 |
| TCGA | LAML | 100 | 0.365 | 464.500 |
| TCGA | LGG | 525 | 0.859 | 667.000 |
| TCGA | LIHC | 370 | 0.698 | 633.000 |
| TCGA | LUAD | 510 | 0.806 | 664.500 |
| TCGA | LUSC | 474 | 0.780 | 645.000 |
| TCGA | MESO | 86 | 0.832 | 615.500 |
| TCGA | Normal | 392 | 0.807 | 604.000 |
| TCGA | OV | 376 | 0.651 | 678.000 |
| TCGA | PAAD | 178 | 0.833 | 603.000 |
| TCGA | PCPG | 183 | 0.779 | 656.000 |
| TCGA | PRAD | 495 | 0.848 | 526.000 |
| TCGA | READ | 159 | 0.720 | 602.000 |
| TCGA | SARC | 261 | 0.807 | 558.000 |
| TCGA | SKCM | 448 | 0.625 | 741.500 |
| TCGA | STAD | 372 | 0.777 | 605.000 |
| TCGA | TGCT | 156 | 0.650 | 827.000 |
| TCGA | THCA | 509 | 0.712 | 652.000 |
| TCGA | THYM | 119 | 0.533 | 796.000 |
| TCGA | UCEC | 538 | 0.806 | 670.000 |
| TCGA | UCS | 56 | 0.709 | 723.000 |
| TCGA | UVM | 80 | 0.463 | 669.500 |
| CPTAC-3 | KIRC | 219 | 0.468 | 797.000 |
| CPTAC-3 | LUAD | 177 | 0.510 | 820.000 |
| CPTAC-3 | LUSC | 89 | 0.472 | 843.000 |
| CPTAC-3 | PAAD | 80 | 0.508 | 797.500 |
| CPTAC-3 | SKCM | 70 | 0.412 | 732.000 |
| CPTAC-3 | STAD | 140 | 0.504 | 805.000 |
| CPTAC-3 | UCEC | 218 | 0.448 | 805.500 |

**Table S55b.** Median difference (log2 RPM) between CPTAC-3 and TCGA tumors of the same type, by mean TCGA abundance of the miRNA (log2(RPM + 1) bins).

| **Class** | **TCGA abundance 0-0.5** | **TCGA abundance 0.5-2** | **TCGA abundance 2-4** | **TCGA abundance 4-6** | **TCGA abundance 6-8** | **TCGA abundance 8-10** | **TCGA abundance 10+** |
| --- | --- | --- | --- | --- | --- | --- | --- |
| KIRC | 0.000 | 0.270 | 0.968 | 1.890 | 2.122 | 2.178 | 0.436 |
| LUAD | 0.000 | 0.159 | 1.123 | 1.698 | 1.890 | 1.155 | -0.194 |
| LUSC | 0.000 | 0.094 | 1.049 | 1.404 | 1.806 | 1.249 | -0.076 |
| PAAD | 0.000 | 0.207 | 1.002 | 1.790 | 1.781 | 1.561 | -0.084 |
| SKCM | 0.000 | 0.000 | 0.450 | 1.120 | 1.000 | 1.356 | -0.776 |
| STAD | 0.000 | 0.198 | 1.090 | 1.668 | 1.024 | 1.441 | -0.137 |
| UCEC | 0.000 | 0.164 | 0.854 | 1.473 | 1.825 | 1.460 | -0.003 |

**Table S56a.** DNAm platform analyses with the re-implemented VAE and Logistic Regression: all profiles and all CpG clusters (as in the main models), 450K profiles only, and all profiles restricted to the 5,327 clusters measured on both arrays.

| **Measure** | **all profiles, all clusters (as in the paper)** | **450K profiles only** | **all profiles, clusters on both arrays** |
| --- | --- | --- | --- |
| Training samples | 6,187 | 5,306 | 6,187 |
| Features | 24,565 | 24,565 | 5,327 |
| TCGA macro F1, all test samples | 0.922 | 0.823 | 0.921 |
| TCGA macro F1, 450K test samples | 0.892 | 0.932 | 0.911 |
| TCGA accuracy, 27K test samples | 0.948 | 0.167 | 0.951 |
| TCGA accuracy, 450K test samples | 0.947 | 0.952 | 0.944 |
| Recall OV, 27K test samples | 0.986 | 0.000 | 0.973 |
| Recall OV, 450K test samples | 0.000 | 1.000 | 1.000 |
| Recall READ, 27K test samples | 0.875 | 0.000 | 0.875 |
| Recall READ, 450K test samples | 0.812 | 0.812 | 0.875 |
| Recall MESO, 27K test samples | 0.000 | 0.000 | 0.000 |
| Recall MESO, 450K test samples | 0.938 | 0.938 | 0.938 |
| Recall LUAD, 27K test samples | 1.000 | 0.000 | 1.000 |
| Recall LUAD, 450K test samples | 0.978 | 0.989 | 0.989 |
| Recall LUSC, 27K test samples | 0.833 | 0.000 | 0.833 |
| Recall LUSC, 450K test samples | 0.944 | 0.944 | 0.915 |
| CPTAC-3 (490) macro F1 | 0.862 | 0.854 | 0.888 |
| CPTAC-3 (993) macro F1 | 0.845 | 0.839 | 0.859 |

**Table S56b.** DNAm lung diagnostics for the 200 CpG clusters that best separate LUAD and LUSC in TCGA: fraction of clusters missing on the platform of each cohort (filled with the TCGA median), correlation and mean absolute size of the LUAD-LUSC contrast compared with TCGA, and fraction of tumors closer to the TCGA LUAD than to the TCGA LUSC centroid.

| **Cohort** | **n** | **Platform-missing clusters (all)** | **Platform-missing (top 200 LUAD/LUSC)** | **r of LUAD-LUSC contrast with TCGA** | **Contrast, cohort** | **Contrast, TCGA** | **LUAD closer to TCGA LUAD** | **LUSC closer to TCGA LUAD** |
| --- | --- | --- | --- | --- | --- | --- | --- | --- |
| CPTAC-3 (490) | 490 | 0.095 | 0.010 | 0.921 | 0.018 | 0.030 | 0.129 | 0.000 |
| CPTAC-3 (993) | 993 | 0.095 | 0.010 | 0.951 | 0.013 | 0.030 | 0.073 | 0.000 |
| GSE39279 | 444 | 0.043 | 0.000 | 0.961 | 0.006 | 0.030 | 1.000 | 1.000 |
| GSE48684 | 31 | 0.043 | 0.000 |  |  |  |  |  |
| GSE49149 | 167 | 0.130 | 0.010 |  |  |  |  |  |
| GSE56588 | 224 | 0.043 | 0.000 |  |  |  |  |  |
| GSE61441 | 46 | 0.392 | 0.090 |  |  |  |  |  |
| GSE66836 | 164 | 0.086 | 0.000 |  |  |  | 0.018 |  |
| GSE69914 | 308 | 0.043 | 0.000 |  |  |  |  |  |
| GSE76938 | 73 | 0.433 | 0.980 |  |  |  |  |  |
| GSE99111 | 35 | 0.043 | 0.000 |  |  |  |  |  |

**Table S57.** GEO cohorts scored with every single-omics model: recall of each type with its 95% Wilson CI, and, for cohorts with two types, the macro F1-score with a 95% bootstrap CI.

| **Cohort** | **Omics** | **Model** | **n** | **Recall [95% CI]** | **Macro F1 [95% CI]** |
| --- | --- | --- | --- | --- | --- |
| GSE124535 | RNA | RNA, Logistic Regression | 35 | LIHC 0.97 [0.85-0.99] |  |
| GSE124535 | RNA | RNA, Random Forest | 35 | LIHC 0.94 [0.81-0.98] |  |
| GSE124535 | RNA | RNA, SVM | 35 | LIHC 1.00 [0.90-1.00] |  |
| GSE124535 | RNA | RNA, XGBoost | 35 | LIHC 1.00 [0.90-1.00] |  |
| GSE124535 | RNA | RNA, Integrated VAE | 35 | LIHC 0.89 [0.74-0.95] |  |
| GSE254566 | RNA | RNA, Logistic Regression | 57 | KIRC 0.93 [0.83-0.97] |  |
| GSE254566 | RNA | RNA, Random Forest | 57 | KIRC 0.67 [0.54-0.78] |  |
| GSE254566 | RNA | RNA, SVM | 57 | KIRC 0.91 [0.81-0.96] |  |
| GSE254566 | RNA | RNA, XGBoost | 57 | KIRC 0.93 [0.83-0.97] |  |
| GSE254566 | RNA | RNA, Integrated VAE | 57 | KIRC 0.95 [0.86-0.98] |  |
| GSE39279 | DNAm | DNAm, Logistic Regression | 444 | LUAD 0.99 [0.97-1.00]; LUSC 0.02 [0.01-0.07] | 0.445 [0.420-0.476] |
| GSE39279 | DNAm | DNAm, Random Forest | 444 | LUAD 0.98 [0.96-0.99]; LUSC 0.02 [0.01-0.07] | 0.445 [0.420-0.476] |
| GSE39279 | DNAm | DNAm, SVM | 444 | LUAD 0.97 [0.95-0.99]; LUSC 0.02 [0.01-0.07] | 0.444 [0.418-0.474] |
| GSE39279 | DNAm | DNAm, XGBoost | 444 | LUAD 0.98 [0.96-0.99]; LUSC 0.02 [0.01-0.07] | 0.445 [0.419-0.475] |
| GSE39279 | DNAm | DNAm, Integrated VAE | 444 | LUAD 0.98 [0.96-0.99]; LUSC 0.03 [0.01-0.08] | 0.451 [0.424-0.484] |
| GSE48684 | DNAm | DNAm, Logistic Regression | 31 | COAD 0.90 [0.75-0.97] |  |
| GSE48684 | DNAm | DNAm, Random Forest | 31 | COAD 0.84 [0.67-0.93] |  |
| GSE48684 | DNAm | DNAm, SVM | 31 | COAD 0.90 [0.75-0.97] |  |
| GSE48684 | DNAm | DNAm, XGBoost | 31 | COAD 0.84 [0.67-0.93] |  |
| GSE48684 | DNAm | DNAm, Integrated VAE | 31 | COAD 0.90 [0.75-0.97] |  |
| GSE49149 | DNAm | DNAm, Logistic Regression | 167 | PAAD 0.57 [0.49-0.64] |  |
| GSE49149 | DNAm | DNAm, Random Forest | 167 | PAAD 0.57 [0.49-0.64] |  |
| GSE49149 | DNAm | DNAm, SVM | 167 | PAAD 0.60 [0.52-0.67] |  |
| GSE49149 | DNAm | DNAm, XGBoost | 167 | PAAD 0.26 [0.20-0.33] |  |
| GSE49149 | DNAm | DNAm, Integrated VAE | 167 | PAAD 0.54 [0.47-0.62] |  |
| GSE56588 | DNAm | DNAm, Logistic Regression | 224 | LIHC 0.98 [0.95-0.99] |  |
| GSE56588 | DNAm | DNAm, Random Forest | 224 | LIHC 0.96 [0.93-0.98] |  |
| GSE56588 | DNAm | DNAm, SVM | 224 | LIHC 0.97 [0.94-0.99] |  |
| GSE56588 | DNAm | DNAm, XGBoost | 224 | LIHC 0.96 [0.93-0.98] |  |
| GSE56588 | DNAm | DNAm, Integrated VAE | 224 | LIHC 0.99 [0.97-1.00] |  |
| GSE61441 | DNAm | DNAm, Logistic Regression | 46 | KIRC 0.70 [0.55-0.81] |  |
| GSE61441 | DNAm | DNAm, Random Forest | 46 | KIRC 0.70 [0.55-0.81] |  |
| GSE61441 | DNAm | DNAm, SVM | 46 | KIRC 0.67 [0.53-0.79] |  |
| GSE61441 | DNAm | DNAm, XGBoost | 46 | KIRC 0.72 [0.57-0.83] |  |
| GSE61441 | DNAm | DNAm, Integrated VAE | 46 | KIRC 0.74 [0.60-0.84] |  |
| GSE66836 | DNAm | DNAm, Logistic Regression | 164 | LUAD 0.20 [0.15-0.27] |  |
| GSE66836 | DNAm | DNAm, Random Forest | 164 | LUAD 0.18 [0.13-0.24] |  |
| GSE66836 | DNAm | DNAm, SVM | 164 | LUAD 0.20 [0.14-0.26] |  |
| GSE66836 | DNAm | DNAm, XGBoost | 164 | LUAD 0.12 [0.08-0.18] |  |
| GSE66836 | DNAm | DNAm, Integrated VAE | 164 | LUAD 0.16 [0.12-0.23] |  |
| GSE69914 | DNAm | DNAm, Logistic Regression | 308 | BRCA 0.92 [0.88-0.94] |  |
| GSE69914 | DNAm | DNAm, Random Forest | 308 | BRCA 0.92 [0.88-0.94] |  |
| GSE69914 | DNAm | DNAm, SVM | 308 | BRCA 0.89 [0.85-0.92] |  |
| GSE69914 | DNAm | DNAm, XGBoost | 308 | BRCA 0.91 [0.88-0.94] |  |
| GSE69914 | DNAm | DNAm, Integrated VAE | 308 | BRCA 0.97 [0.95-0.98] |  |
| GSE76938 | DNAm | DNAm, Logistic Regression | 73 | PRAD 0.96 [0.89-0.99] |  |
| GSE76938 | DNAm | DNAm, Random Forest | 73 | PRAD 0.95 [0.87-0.98] |  |
| GSE76938 | DNAm | DNAm, SVM | 73 | PRAD 0.95 [0.87-0.98] |  |
| GSE76938 | DNAm | DNAm, XGBoost | 73 | PRAD 0.95 [0.87-0.98] |  |
| GSE76938 | DNAm | DNAm, Integrated VAE | 73 | PRAD 0.96 [0.89-0.99] |  |
| GSE79668 | RNA | RNA, Logistic Regression | 51 | PAAD 0.82 [0.70-0.90] |  |
| GSE79668 | RNA | RNA, Random Forest | 51 | PAAD 0.73 [0.59-0.83] |  |
| GSE79668 | RNA | RNA, SVM | 51 | PAAD 0.67 [0.53-0.78] |  |
| GSE79668 | RNA | RNA, XGBoost | 51 | PAAD 0.37 [0.25-0.51] |  |
| GSE79668 | RNA | RNA, Integrated VAE | 51 | PAAD 0.69 [0.55-0.80] |  |
| GSE81089 | RNA | RNA, Logistic Regression | 175 | LUAD 0.99 [0.95-1.00]; LUSC 0.88 [0.78-0.94] | 0.949 [0.913-0.978] |
| GSE81089 | RNA | RNA, Random Forest | 175 | LUAD 0.96 [0.91-0.99]; LUSC 0.93 [0.84-0.97] | 0.956 [0.924-0.982] |
| GSE81089 | RNA | RNA, SVM | 175 | LUAD 0.98 [0.93-0.99]; LUSC 0.94 [0.86-0.98] | 0.968 [0.940-0.990] |
| GSE81089 | RNA | RNA, XGBoost | 175 | LUAD 0.96 [0.91-0.99]; LUSC 0.96 [0.88-0.98] | 0.960 [0.928-0.986] |
| GSE81089 | RNA | RNA, Integrated VAE | 175 | LUAD 0.94 [0.87-0.97]; LUSC 0.96 [0.88-0.98] | 0.942 [0.906-0.974] |
| GSE99111 | DNAm | DNAm, Logistic Regression | 35 | STAD 0.91 [0.78-0.97] |  |
| GSE99111 | DNAm | DNAm, Random Forest | 35 | STAD 0.97 [0.85-0.99] |  |
| GSE99111 | DNAm | DNAm, SVM | 35 | STAD 0.97 [0.85-0.99] |  |
| GSE99111 | DNAm | DNAm, XGBoost | 35 | STAD 0.97 [0.85-0.99] |  |
| GSE99111 | DNAm | DNAm, Integrated VAE | 35 | STAD 0.54 [0.38-0.70] |  |

**Table S58.** Equivalence of TCGA and CPTAC-3 performance and patient-level confidence intervals for the saved models. Top: change in macro F1-score from the TCGA test samples of the seven CPTAC-3 types to all 993 CPTAC-3 tumors with its 95% and 90% bootstrap CIs; a model is called equivalent at a margin m when the 90% CI lies within ±m (two one-sided tests). Bottom: macro F1-score on the TCGA test set with 95% CIs from resampling samples (stratified by class) and from resampling patients (cluster bootstrap).

| Model | TCGA, 7 types | CPTAC-3 | Change [95% CI] | 90% CI | Equivalent, ±0.02 | Equivalent, ±0.03 |
| --- | --- | --- | --- | --- | --- | --- |
| Logistic Regression, DNAm | 0.974 | 0.825 | -0.149 [-0.173 to -0.128] | -0.169 to -0.131 | no | no |
| Random Forest, DNAm | 0.973 | 0.817 | -0.157 [-0.180 to -0.134] | -0.177 to -0.138 | no | no |
| SVM, DNAm | 0.973 | 0.819 | -0.154 [-0.177 to -0.133] | -0.173 to -0.136 | no | no |
| XGBoost, DNAm | 0.974 | 0.809 | -0.165 [-0.188 to -0.143] | -0.184 to -0.147 | no | no |
| Logistic Regression, RNA | 0.974 | 0.968 | -0.007 [-0.023 to 0.009] | -0.020 to 0.007 | yes | yes |
| Random Forest, RNA | 0.974 | 0.909 | -0.065 [-0.085 to -0.045] | -0.082 to -0.049 | no | no |
| SVM, RNA | 0.978 | 0.948 | -0.030 [-0.048 to -0.013] | -0.044 to -0.016 | no | no |
| XGBoost, RNA | 0.981 | 0.838 | -0.143 [-0.170 to -0.118] | -0.166 to -0.122 | no | no |
| Logistic Regression, miRNA | 0.957 | 0.691 | -0.265 [-0.298 to -0.233] | -0.293 to -0.239 | no | no |
| Random Forest, miRNA | 0.954 | 0.648 | -0.306 [-0.340 to -0.275] | -0.333 to -0.279 | no | no |
| SVM, miRNA | 0.958 | 0.688 | -0.270 [-0.302 to -0.241] | -0.297 to -0.246 | no | no |
| XGBoost, miRNA | 0.956 | 0.628 | -0.327 [-0.361 to -0.295] | -0.356 to -0.300 | no | no |
| Logistic Regression, DNAm + RNA | 0.981 | 0.946 | -0.036 [-0.053 to -0.019] | -0.050 to -0.022 | no | no |
| Random Forest, DNAm + RNA | 0.978 | 0.921 | -0.057 [-0.076 to -0.039] | -0.073 to -0.042 | no | no |
| SVM, DNAm + RNA | 0.980 | 0.946 | -0.034 [-0.051 to -0.017] | -0.049 to -0.020 | no | no |
| XGBoost, DNAm + RNA | 0.982 | 0.886 | -0.097 [-0.117 to -0.077] | -0.113 to -0.081 | no | no |
| Logistic Regression, DNAm + miRNA | 0.974 | 0.709 | -0.265 [-0.290 to -0.241] | -0.287 to -0.244 | no | no |
| Random Forest, DNAm + miRNA | 0.971 | 0.855 | -0.115 [-0.141 to -0.092] | -0.136 to -0.096 | no | no |
| SVM, DNAm + miRNA | 0.967 | 0.841 | -0.126 [-0.153 to -0.102] | -0.148 to -0.106 | no | no |
| XGBoost, DNAm + miRNA | 0.976 | 0.830 | -0.147 [-0.174 to -0.121] | -0.170 to -0.125 | no | no |
| Logistic Regression, RNA + miRNA | 0.977 | 0.812 | -0.164 [-0.188 to -0.142] | -0.185 to -0.145 | no | no |
| Random Forest, RNA + miRNA | 0.976 | 0.860 | -0.116 [-0.138 to -0.094] | -0.135 to -0.098 | no | no |
| SVM, RNA + miRNA | 0.981 | 0.864 | -0.117 [-0.143 to -0.094] | -0.138 to -0.098 | no | no |
| XGBoost, RNA + miRNA | 0.979 | 0.889 | -0.090 [-0.114 to -0.068] | -0.110 to -0.073 | no | no |
| Logistic Regression, RNA + miRNA + DNAm | 0.981 | 0.925 | -0.057 [-0.076 to -0.039] | -0.073 to -0.042 | no | no |
| Random Forest, RNA + miRNA + DNAm | 0.981 | 0.857 | -0.124 [-0.143 to -0.105] | -0.141 to -0.108 | no | no |
| SVM, RNA + miRNA + DNAm | 0.980 | 0.894 | -0.085 [-0.107 to -0.066] | -0.104 to -0.069 | no | no |
| XGBoost, RNA + miRNA + DNAm | 0.980 | 0.910 | -0.070 [-0.093 to -0.050] | -0.089 to -0.054 | no | no |
| Integrated VAE, RNA | 0.978 | 0.965 | -0.013 [-0.030 to 0.002] | -0.027 to -0.000 | no | yes |
| Integrated VAE, miRNA | 0.945 | 0.595 | -0.350 [-0.379 to -0.323] | -0.374 to -0.327 | no | no |
| Integrated VAE, DNAm | 0.961 | 0.754 | -0.207 [-0.235 to -0.181] | -0.229 to -0.185 | no | no |
| Integrated VAE, DNAm + RNA | 0.976 | 0.860 | -0.116 [-0.141 to -0.094] | -0.137 to -0.098 | no | no |
| Integrated VAE, DNAm + miRNA | 0.967 | 0.799 | -0.169 [-0.194 to -0.144] | -0.190 to -0.148 | no | no |
| Integrated VAE, RNA + miRNA | 0.971 | 0.597 | -0.375 [-0.394 to -0.355] | -0.391 to -0.358 | no | no |
| Integrated VAE, RNA + miRNA + DNAm | 0.956 | 0.803 | -0.153 [-0.181 to -0.127] | -0.175 to -0.131 | no | no |
| Model | TCGA macro F1 | Sample-level 95% CI | Patient-level 95% CI |  |  |  |
| Logistic Regression, DNAm | 0.936 | 0.921-0.951 | 0.917-0.951 |  |  |  |
| Random Forest, DNAm | 0.932 | 0.915-0.946 | 0.910-0.948 |  |  |  |
| SVM, DNAm | 0.938 | 0.923-0.951 | 0.920-0.951 |  |  |  |
| XGBoost, DNAm | 0.928 | 0.909-0.943 | 0.904-0.944 |  |  |  |
| Logistic Regression, RNA | 0.936 | 0.922-0.950 | 0.917-0.950 |  |  |  |
| Random Forest, RNA | 0.940 | 0.924-0.953 | 0.921-0.953 |  |  |  |
| SVM, RNA | 0.940 | 0.925-0.953 | 0.921-0.953 |  |  |  |
| XGBoost, RNA | 0.939 | 0.923-0.952 | 0.919-0.953 |  |  |  |
| Logistic Regression, miRNA | 0.937 | 0.923-0.950 | 0.921-0.950 |  |  |  |
| Random Forest, miRNA | 0.929 | 0.913-0.942 | 0.910-0.942 |  |  |  |
| SVM, miRNA | 0.933 | 0.919-0.946 | 0.916-0.945 |  |  |  |
| XGBoost, miRNA | 0.937 | 0.924-0.949 | 0.922-0.949 |  |  |  |
| Logistic Regression, DNAm + RNA | 0.953 | 0.938-0.965 | 0.934-0.965 |  |  |  |
| Random Forest, DNAm + RNA | 0.945 | 0.930-0.958 | 0.925-0.958 |  |  |  |
| SVM, DNAm + RNA | 0.947 | 0.934-0.960 | 0.930-0.960 |  |  |  |
| XGBoost, DNAm + RNA | 0.947 | 0.933-0.960 | 0.930-0.959 |  |  |  |
| Logistic Regression, DNAm + miRNA | 0.949 | 0.935-0.961 | 0.933-0.961 |  |  |  |
| Random Forest, DNAm + miRNA | 0.948 | 0.933-0.960 | 0.931-0.960 |  |  |  |
| SVM, DNAm + miRNA | 0.945 | 0.930-0.958 | 0.927-0.957 |  |  |  |
| XGBoost, DNAm + miRNA | 0.950 | 0.937-0.961 | 0.935-0.961 |  |  |  |
| Logistic Regression, RNA + miRNA | 0.959 | 0.946-0.970 | 0.943-0.970 |  |  |  |
| Random Forest, RNA + miRNA | 0.954 | 0.940-0.966 | 0.937-0.965 |  |  |  |
| SVM, RNA + miRNA | 0.956 | 0.943-0.967 | 0.941-0.966 |  |  |  |
| XGBoost, RNA + miRNA | 0.956 | 0.942-0.967 | 0.941-0.967 |  |  |  |
| Logistic Regression, RNA + miRNA + DNAm | 0.960 | 0.948-0.971 | 0.945-0.971 |  |  |  |
| Random Forest, RNA + miRNA + DNAm | 0.953 | 0.938-0.966 | 0.935-0.966 |  |  |  |
| SVM, RNA + miRNA + DNAm | 0.958 | 0.945-0.969 | 0.943-0.969 |  |  |  |
| XGBoost, RNA + miRNA + DNAm | 0.962 | 0.951-0.971 | 0.950-0.972 |  |  |  |
| Integrated VAE, RNA | 0.933 | 0.918-0.945 | 0.914-0.946 |  |  |  |
| Integrated VAE, miRNA | 0.906 | 0.885-0.921 | 0.882-0.922 |  |  |  |
| Integrated VAE, DNAm | 0.918 | 0.898-0.933 | 0.894-0.934 |  |  |  |
| Integrated VAE, DNAm + RNA | 0.935 | 0.918-0.950 | 0.915-0.950 |  |  |  |
| Integrated VAE, DNAm + miRNA | 0.930 | 0.911-0.945 | 0.907-0.946 |  |  |  |
| Integrated VAE, RNA + miRNA | 0.935 | 0.920-0.948 | 0.916-0.948 |  |  |  |
| Integrated VAE, RNA + miRNA + DNAm | 0.922 | 0.906-0.938 | 0.902-0.937 |  |  |  |

**Table S59.** Every re-trained model (original Keras code; Methods, “Partitions and repeated training”). Split: original (ten seeds), patient-grouped (five splits, seed 0), or tissue-source-site-grouped (five splits, seed 0); framework: Keras (code of the saved models) or the PyTorch re-implementation; model: classification head, Logistic Regression trained on the training set with hyperparameters chosen on the validation set, or the average of the single-omics Logistic Regression probabilities. Macro F1-score on the TCGA test set (33 classes) and on all 993 CPTAC-3 tumors. The VAE variants of the loss-component ablation and the early-fusion models are in Table S63.

| Split | Split no. | Seed | Framework | Model | Omics | TCGA macro F1 | CPTAC-3 macro F1 |
| --- | --- | --- | --- | --- | --- | --- | --- |
| original | 0 | 0 | keras | LR (training set) | DNA | 0.934 | 0.841 |
| original | 0 | 0 | keras | LR (training set) | DNAm (shared CpG) | 0.931 | 0.848 |
| original | 0 | 0 | keras | LR (training set) | DNAm + RNA | 0.951 | 0.940 |
| original | 0 | 0 | keras | LR (training set) | DNAm + RNA (shared CpG) | 0.952 | 0.938 |
| original | 0 | 0 | keras | LR (training set) | DNAm + miRNA | 0.951 | 0.857 |
| original | 0 | 0 | keras | LR (training set) | DNAm + miRNA (shared CpG) | 0.952 | 0.848 |
| original | 0 | 0 | keras | LR (training set) | RNA | 0.944 | 0.787 |
| original | 0 | 0 | keras | LR (training set) | RNA + miRNA | 0.954 | 0.906 |
| original | 0 | 0 | keras | LR (training set) | RNA + miRNA + DNAm | 0.956 | 0.954 |
| original | 0 | 0 | keras | LR (training set) | RNA + miRNA + DNAm (shared CpG) | 0.957 | 0.941 |
| original | 0 | 0 | keras | LR (training set) | miRNA | 0.934 | 0.649 |
| original | 0 | 0 | keras | LR probability average | DNAm + RNA | 0.954 | 0.883 |
| original | 0 | 0 | keras | LR probability average | DNAm + miRNA | 0.946 | 0.853 |
| original | 0 | 0 | keras | LR probability average | RNA + miRNA | 0.950 | 0.843 |
| original | 0 | 0 | keras | LR probability average | RNA + miRNA + DNAm | 0.956 | 0.939 |
| original | 0 | 0 | keras | VAE head | DNA | 0.908 | 0.818 |
| original | 0 | 0 | keras | VAE head | DNAm (shared CpG) | 0.907 | 0.817 |
| original | 0 | 0 | keras | VAE head | RNA | 0.919 | 0.591 |
| original | 0 | 0 | keras | VAE head | miRNA | 0.904 | 0.569 |
| original | 0 | 1 | keras | LR (training set) | DNA | 0.936 | 0.881 |
| original | 0 | 1 | keras | LR (training set) | DNAm (shared CpG) | 0.932 | 0.880 |
| original | 0 | 1 | keras | LR (training set) | DNAm + RNA | 0.956 | 0.941 |
| original | 0 | 1 | keras | LR (training set) | DNAm + RNA (shared CpG) | 0.960 | 0.939 |
| original | 0 | 1 | keras | LR (training set) | DNAm + miRNA | 0.946 | 0.929 |
| original | 0 | 1 | keras | LR (training set) | DNAm + miRNA (shared CpG) | 0.947 | 0.922 |
| original | 0 | 1 | keras | LR (training set) | RNA | 0.942 | 0.887 |
| original | 0 | 1 | keras | LR (training set) | RNA + miRNA | 0.953 | 0.845 |
| original | 0 | 1 | keras | LR (training set) | RNA + miRNA + DNAm | 0.955 | 0.958 |
| original | 0 | 1 | keras | LR (training set) | RNA + miRNA + DNAm (shared CpG) | 0.960 | 0.955 |
| original | 0 | 1 | keras | LR (training set) | miRNA | 0.933 | 0.697 |
| original | 0 | 1 | keras | LR probability average | DNAm + RNA | 0.955 | 0.947 |
| original | 0 | 1 | keras | LR probability average | DNAm + miRNA | 0.946 | 0.918 |
| original | 0 | 1 | keras | LR probability average | RNA + miRNA | 0.953 | 0.889 |
| original | 0 | 1 | keras | LR probability average | RNA + miRNA + DNAm | 0.957 | 0.955 |
| original | 0 | 1 | keras | VAE head | DNA | 0.904 | 0.873 |
| original | 0 | 1 | keras | VAE head | DNAm (shared CpG) | 0.904 | 0.904 |
| original | 0 | 1 | keras | VAE head | RNA | 0.906 | 0.731 |
| original | 0 | 1 | keras | VAE head | miRNA | 0.888 | 0.656 |
| original | 0 | 2 | keras | LR (training set) | DNA | 0.937 | 0.851 |
| original | 0 | 2 | keras | LR (training set) | DNAm (shared CpG) | 0.933 | 0.881 |
| original | 0 | 2 | keras | LR (training set) | DNAm + RNA | 0.953 | 0.947 |
| original | 0 | 2 | keras | LR (training set) | DNAm + RNA (shared CpG) | 0.959 | 0.936 |
| original | 0 | 2 | keras | LR (training set) | DNAm + miRNA | 0.943 | 0.877 |
| original | 0 | 2 | keras | LR (training set) | DNAm + miRNA (shared CpG) | 0.949 | 0.874 |
| original | 0 | 2 | keras | LR (training set) | RNA | 0.940 | 0.830 |
| original | 0 | 2 | keras | LR (training set) | RNA + miRNA | 0.950 | 0.836 |
| original | 0 | 2 | keras | LR (training set) | RNA + miRNA + DNAm | 0.953 | 0.926 |
| original | 0 | 2 | keras | LR (training set) | RNA + miRNA + DNAm (shared CpG) | 0.950 | 0.920 |
| original | 0 | 2 | keras | LR (training set) | miRNA | 0.927 | 0.609 |
| original | 0 | 2 | keras | LR probability average | DNAm + RNA | 0.953 | 0.932 |
| original | 0 | 2 | keras | LR probability average | DNAm + miRNA | 0.946 | 0.877 |
| original | 0 | 2 | keras | LR probability average | RNA + miRNA | 0.940 | 0.779 |
| original | 0 | 2 | keras | LR probability average | RNA + miRNA + DNAm | 0.954 | 0.928 |
| original | 0 | 2 | keras | VAE head | DNA | 0.903 | 0.690 |
| original | 0 | 2 | keras | VAE head | DNAm (shared CpG) | 0.899 | 0.772 |
| original | 0 | 2 | keras | VAE head | RNA | 0.927 | 0.645 |
| original | 0 | 2 | keras | VAE head | miRNA | 0.886 | 0.489 |
| original | 0 | 3 | keras | LR (training set) | DNA | 0.938 | 0.880 |
| original | 0 | 3 | keras | LR (training set) | DNAm (shared CpG) | 0.927 | 0.878 |
| original | 0 | 3 | keras | LR (training set) | DNAm + RNA | 0.954 | 0.940 |
| original | 0 | 3 | keras | LR (training set) | DNAm + RNA (shared CpG) | 0.945 | 0.942 |
| original | 0 | 3 | keras | LR (training set) | DNAm + miRNA | 0.942 | 0.900 |
| original | 0 | 3 | keras | LR (training set) | DNAm + miRNA (shared CpG) | 0.948 | 0.905 |
| original | 0 | 3 | keras | LR (training set) | RNA | 0.943 | 0.877 |
| original | 0 | 3 | keras | LR (training set) | RNA + miRNA | 0.948 | 0.864 |
| original | 0 | 3 | keras | LR (training set) | RNA + miRNA + DNAm | 0.949 | 0.938 |
| original | 0 | 3 | keras | LR (training set) | RNA + miRNA + DNAm (shared CpG) | 0.952 | 0.939 |
| original | 0 | 3 | keras | LR (training set) | miRNA | 0.927 | 0.723 |
| original | 0 | 3 | keras | LR probability average | DNAm + RNA | 0.951 | 0.942 |
| original | 0 | 3 | keras | LR probability average | DNAm + miRNA | 0.941 | 0.922 |
| original | 0 | 3 | keras | LR probability average | RNA + miRNA | 0.946 | 0.854 |
| original | 0 | 3 | keras | LR probability average | RNA + miRNA + DNAm | 0.947 | 0.952 |
| original | 0 | 3 | keras | VAE head | DNA | 0.888 | 0.856 |
| original | 0 | 3 | keras | VAE head | DNAm (shared CpG) | 0.842 | 0.884 |
| original | 0 | 3 | keras | VAE head | RNA | 0.895 | 0.587 |
| original | 0 | 3 | keras | VAE head | miRNA | 0.831 | 0.665 |
| original | 0 | 4 | keras | LR (training set) | DNA | 0.935 | 0.860 |
| original | 0 | 4 | keras | LR (training set) | DNAm (shared CpG) | 0.934 | 0.877 |
| original | 0 | 4 | keras | LR (training set) | DNAm + RNA | 0.952 | 0.956 |
| original | 0 | 4 | keras | LR (training set) | DNAm + RNA (shared CpG) | 0.951 | 0.951 |
| original | 0 | 4 | keras | LR (training set) | DNAm + miRNA | 0.941 | 0.869 |
| original | 0 | 4 | keras | LR (training set) | DNAm + miRNA (shared CpG) | 0.951 | 0.909 |
| original | 0 | 4 | keras | LR (training set) | RNA | 0.942 | 0.936 |
| original | 0 | 4 | keras | LR (training set) | RNA + miRNA | 0.948 | 0.918 |
| original | 0 | 4 | keras | LR (training set) | RNA + miRNA + DNAm | 0.954 | 0.966 |
| original | 0 | 4 | keras | LR (training set) | RNA + miRNA + DNAm (shared CpG) | 0.958 | 0.959 |
| original | 0 | 4 | keras | LR (training set) | miRNA | 0.921 | 0.660 |
| original | 0 | 4 | keras | LR probability average | DNAm + RNA | 0.949 | 0.965 |
| original | 0 | 4 | keras | LR probability average | DNAm + miRNA | 0.944 | 0.904 |
| original | 0 | 4 | keras | LR probability average | RNA + miRNA | 0.949 | 0.902 |
| original | 0 | 4 | keras | LR probability average | RNA + miRNA + DNAm | 0.956 | 0.966 |
| original | 0 | 4 | keras | VAE head | DNA | 0.887 | 0.818 |
| original | 0 | 4 | keras | VAE head | DNAm (shared CpG) | 0.910 | 0.842 |
| original | 0 | 4 | keras | VAE head | RNA | 0.907 | 0.925 |
| original | 0 | 4 | keras | VAE head | miRNA | 0.879 | 0.509 |
| original | 0 | 42 | keras | LR (training set) | DNA | 0.939 | 0.838 |
| original | 0 | 42 | keras | LR (training set) | DNAm (shared CpG) | 0.932 | 0.873 |
| original | 0 | 42 | keras | LR (training set) | DNAm + RNA | 0.951 | 0.941 |
| original | 0 | 42 | keras | LR (training set) | DNAm + RNA (shared CpG) | 0.949 | 0.938 |
| original | 0 | 42 | keras | LR (training set) | DNAm + miRNA | 0.943 | 0.914 |
| original | 0 | 42 | keras | LR (training set) | DNAm + miRNA (shared CpG) | 0.944 | 0.912 |
| original | 0 | 42 | keras | LR (training set) | RNA | 0.940 | 0.924 |
| original | 0 | 42 | keras | LR (training set) | RNA + miRNA | 0.946 | 0.932 |
| original | 0 | 42 | keras | LR (training set) | RNA + miRNA + DNAm | 0.954 | 0.961 |
| original | 0 | 42 | keras | LR (training set) | RNA + miRNA + DNAm (shared CpG) | 0.952 | 0.954 |
| original | 0 | 42 | keras | LR (training set) | miRNA | 0.923 | 0.802 |
| original | 0 | 42 | keras | LR probability average | DNAm + RNA | 0.953 | 0.898 |
| original | 0 | 42 | keras | LR probability average | DNAm + miRNA | 0.948 | 0.877 |
| original | 0 | 42 | keras | LR probability average | RNA + miRNA | 0.946 | 0.925 |
| original | 0 | 42 | keras | LR probability average | RNA + miRNA + DNAm | 0.954 | 0.940 |
| original | 0 | 42 | keras | VAE head | DNA | 0.855 | 0.838 |
| original | 0 | 42 | keras | VAE head | DNAm (shared CpG) | 0.819 | 0.714 |
| original | 0 | 42 | keras | VAE head | RNA | 0.848 | 0.367 |
| original | 0 | 42 | keras | VAE head | miRNA | 0.874 | 0.723 |
| original | 0 | 5 | keras | LR (training set) | DNA | 0.932 | 0.827 |
| original | 0 | 5 | keras | LR (training set) | DNAm (shared CpG) | 0.930 | 0.851 |
| original | 0 | 5 | keras | LR (training set) | DNAm + RNA | 0.954 | 0.918 |
| original | 0 | 5 | keras | LR (training set) | DNAm + RNA (shared CpG) | 0.951 | 0.917 |
| original | 0 | 5 | keras | LR (training set) | DNAm + miRNA | 0.949 | 0.883 |
| original | 0 | 5 | keras | LR (training set) | DNAm + miRNA (shared CpG) | 0.949 | 0.885 |
| original | 0 | 5 | keras | LR (training set) | RNA | 0.937 | 0.727 |
| original | 0 | 5 | keras | LR (training set) | RNA + miRNA | 0.948 | 0.722 |
| original | 0 | 5 | keras | LR (training set) | RNA + miRNA + DNAm | 0.956 | 0.903 |
| original | 0 | 5 | keras | LR (training set) | RNA + miRNA + DNAm (shared CpG) | 0.955 | 0.928 |
| original | 0 | 5 | keras | LR (training set) | miRNA | 0.934 | 0.723 |
| original | 0 | 5 | keras | LR probability average | DNAm + RNA | 0.950 | 0.931 |
| original | 0 | 5 | keras | LR probability average | DNAm + miRNA | 0.947 | 0.880 |
| original | 0 | 5 | keras | LR probability average | RNA + miRNA | 0.947 | 0.773 |
| original | 0 | 5 | keras | LR probability average | RNA + miRNA + DNAm | 0.952 | 0.927 |
| original | 0 | 5 | keras | VAE head | DNA | 0.901 | 0.830 |
| original | 0 | 5 | keras | VAE head | DNAm (shared CpG) | 0.917 | 0.782 |
| original | 0 | 5 | keras | VAE head | RNA | 0.883 | 0.653 |
| original | 0 | 5 | keras | VAE head | miRNA | 0.887 | 0.612 |
| original | 0 | 6 | keras | LR (training set) | DNA | 0.932 | 0.821 |
| original | 0 | 6 | keras | LR (training set) | DNAm (shared CpG) | 0.930 | 0.852 |
| original | 0 | 6 | keras | LR (training set) | DNAm + RNA | 0.943 | 0.940 |
| original | 0 | 6 | keras | LR (training set) | DNAm + RNA (shared CpG) | 0.952 | 0.948 |
| original | 0 | 6 | keras | LR (training set) | DNAm + miRNA | 0.945 | 0.803 |
| original | 0 | 6 | keras | LR (training set) | DNAm + miRNA (shared CpG) | 0.950 | 0.871 |
| original | 0 | 6 | keras | LR (training set) | RNA | 0.938 | 0.873 |
| original | 0 | 6 | keras | LR (training set) | RNA + miRNA | 0.947 | 0.808 |
| original | 0 | 6 | keras | LR (training set) | RNA + miRNA + DNAm | 0.953 | 0.910 |
| original | 0 | 6 | keras | LR (training set) | RNA + miRNA + DNAm (shared CpG) | 0.959 | 0.934 |
| original | 0 | 6 | keras | LR (training set) | miRNA | 0.927 | 0.530 |
| original | 0 | 6 | keras | LR probability average | DNAm + RNA | 0.946 | 0.938 |
| original | 0 | 6 | keras | LR probability average | DNAm + miRNA | 0.941 | 0.858 |
| original | 0 | 6 | keras | LR probability average | RNA + miRNA | 0.948 | 0.796 |
| original | 0 | 6 | keras | LR probability average | RNA + miRNA + DNAm | 0.949 | 0.935 |
| original | 0 | 6 | keras | VAE head | DNA | 0.871 | 0.815 |
| original | 0 | 6 | keras | VAE head | DNAm (shared CpG) | 0.895 | 0.813 |
| original | 0 | 6 | keras | VAE head | RNA | 0.927 | 0.866 |
| original | 0 | 6 | keras | VAE head | miRNA | 0.893 | 0.373 |
| original | 0 | 7 | keras | LR (training set) | DNA | 0.934 | 0.820 |
| original | 0 | 7 | keras | LR (training set) | DNAm (shared CpG) | 0.932 | 0.874 |
| original | 0 | 7 | keras | LR (training set) | DNAm + RNA | 0.947 | 0.914 |
| original | 0 | 7 | keras | LR (training set) | DNAm + RNA (shared CpG) | 0.948 | 0.918 |
| original | 0 | 7 | keras | LR (training set) | DNAm + miRNA | 0.945 | 0.878 |
| original | 0 | 7 | keras | LR (training set) | DNAm + miRNA (shared CpG) | 0.946 | 0.903 |
| original | 0 | 7 | keras | LR (training set) | RNA | 0.937 | 0.661 |
| original | 0 | 7 | keras | LR (training set) | RNA + miRNA | 0.946 | 0.907 |
| original | 0 | 7 | keras | LR (training set) | RNA + miRNA + DNAm | 0.956 | 0.946 |
| original | 0 | 7 | keras | LR (training set) | RNA + miRNA + DNAm (shared CpG) | 0.955 | 0.942 |
| original | 0 | 7 | keras | LR (training set) | miRNA | 0.931 | 0.679 |
| original | 0 | 7 | keras | LR probability average | DNAm + RNA | 0.945 | 0.907 |
| original | 0 | 7 | keras | LR probability average | DNAm + miRNA | 0.942 | 0.850 |
| original | 0 | 7 | keras | LR probability average | RNA + miRNA | 0.951 | 0.827 |
| original | 0 | 7 | keras | LR probability average | RNA + miRNA + DNAm | 0.954 | 0.934 |
| original | 0 | 7 | keras | VAE head | DNA | 0.907 | 0.740 |
| original | 0 | 7 | keras | VAE head | DNAm (shared CpG) | 0.907 | 0.800 |
| original | 0 | 7 | keras | VAE head | RNA | 0.928 | 0.625 |
| original | 0 | 7 | keras | VAE head | miRNA | 0.894 | 0.624 |
| original | 0 | 8 | keras | LR (training set) | DNA | 0.940 | 0.795 |
| original | 0 | 8 | keras | LR (training set) | DNAm (shared CpG) | 0.935 | 0.833 |
| original | 0 | 8 | keras | LR (training set) | DNAm + RNA | 0.954 | 0.936 |
| original | 0 | 8 | keras | LR (training set) | DNAm + RNA (shared CpG) | 0.954 | 0.942 |
| original | 0 | 8 | keras | LR (training set) | DNAm + miRNA | 0.947 | 0.866 |
| original | 0 | 8 | keras | LR (training set) | DNAm + miRNA (shared CpG) | 0.943 | 0.881 |
| original | 0 | 8 | keras | LR (training set) | RNA | 0.937 | 0.854 |
| original | 0 | 8 | keras | LR (training set) | RNA + miRNA | 0.946 | 0.870 |
| original | 0 | 8 | keras | LR (training set) | RNA + miRNA + DNAm | 0.957 | 0.944 |
| original | 0 | 8 | keras | LR (training set) | RNA + miRNA + DNAm (shared CpG) | 0.955 | 0.944 |
| original | 0 | 8 | keras | LR (training set) | miRNA | 0.925 | 0.615 |
| original | 0 | 8 | keras | LR probability average | DNAm + RNA | 0.952 | 0.942 |
| original | 0 | 8 | keras | LR probability average | DNAm + miRNA | 0.946 | 0.811 |
| original | 0 | 8 | keras | LR probability average | RNA + miRNA | 0.946 | 0.791 |
| original | 0 | 8 | keras | LR probability average | RNA + miRNA + DNAm | 0.954 | 0.938 |
| original | 0 | 8 | keras | VAE head | DNA | 0.902 | 0.829 |
| original | 0 | 8 | keras | VAE head | DNAm (shared CpG) | 0.907 | 0.844 |
| original | 0 | 8 | keras | VAE head | RNA | 0.927 | 0.902 |
| original | 0 | 8 | keras | VAE head | miRNA | 0.916 | 0.465 |
| original | 0 | 0 | torch | LR (training set) | RNA | 0.942 | 0.828 |
| original | 0 | 0 | torch | VAE head | RNA | 0.934 | 0.751 |
| original | 0 | 1 | torch | LR (training set) | RNA | 0.934 | 0.798 |
| original | 0 | 1 | torch | VAE head | RNA | 0.937 | 0.797 |
| original | 0 | 42 | torch | LR (training set) | RNA | 0.937 | 0.714 |
| original | 0 | 42 | torch | VAE head | RNA | 0.911 | 0.345 |
| patient | 0 | 0 | keras | LR (training set) | DNA | 0.933 | 0.806 |
| patient | 0 | 0 | keras | LR (training set) | DNAm (shared CpG) | 0.936 | 0.850 |
| patient | 0 | 0 | keras | LR (training set) | DNAm + RNA | 0.948 | 0.934 |
| patient | 0 | 0 | keras | LR (training set) | DNAm + RNA (shared CpG) | 0.951 | 0.924 |
| patient | 0 | 0 | keras | LR (training set) | DNAm + miRNA | 0.954 | 0.822 |
| patient | 0 | 0 | keras | LR (training set) | DNAm + miRNA (shared CpG) | 0.948 | 0.792 |
| patient | 0 | 0 | keras | LR (training set) | RNA | 0.942 | 0.770 |
| patient | 0 | 0 | keras | LR (training set) | RNA + miRNA | 0.950 | 0.818 |
| patient | 0 | 0 | keras | LR (training set) | RNA + miRNA + DNAm | 0.952 | 0.948 |
| patient | 0 | 0 | keras | LR (training set) | RNA + miRNA + DNAm (shared CpG) | 0.957 | 0.917 |
| patient | 0 | 0 | keras | LR (training set) | miRNA | 0.929 | 0.556 |
| patient | 0 | 0 | keras | LR probability average | DNAm + RNA | 0.951 | 0.939 |
| patient | 0 | 0 | keras | LR probability average | DNAm + miRNA | 0.952 | 0.813 |
| patient | 0 | 0 | keras | LR probability average | RNA + miRNA | 0.947 | 0.808 |
| patient | 0 | 0 | keras | LR probability average | RNA + miRNA + DNAm | 0.951 | 0.951 |
| patient | 0 | 0 | keras | VAE head | DNA | 0.900 | 0.785 |
| patient | 0 | 0 | keras | VAE head | DNAm (shared CpG) | 0.917 | 0.807 |
| patient | 0 | 0 | keras | VAE head | RNA | 0.919 | 0.656 |
| patient | 0 | 0 | keras | VAE head | miRNA | 0.900 | 0.529 |
| patient | 1 | 0 | keras | LR (training set) | DNA | 0.943 | 0.815 |
| patient | 1 | 0 | keras | LR (training set) | DNAm (shared CpG) | 0.935 | 0.836 |
| patient | 1 | 0 | keras | LR (training set) | DNAm + RNA | 0.956 | 0.930 |
| patient | 1 | 0 | keras | LR (training set) | DNAm + RNA (shared CpG) | 0.950 | 0.924 |
| patient | 1 | 0 | keras | LR (training set) | DNAm + miRNA | 0.955 | 0.823 |
| patient | 1 | 0 | keras | LR (training set) | DNAm + miRNA (shared CpG) | 0.952 | 0.841 |
| patient | 1 | 0 | keras | LR (training set) | RNA | 0.940 | 0.943 |
| patient | 1 | 0 | keras | LR (training set) | RNA + miRNA | 0.946 | 0.827 |
| patient | 1 | 0 | keras | LR (training set) | RNA + miRNA + DNAm | 0.957 | 0.932 |
| patient | 1 | 0 | keras | LR (training set) | RNA + miRNA + DNAm (shared CpG) | 0.957 | 0.927 |
| patient | 1 | 0 | keras | LR (training set) | miRNA | 0.937 | 0.504 |
| patient | 1 | 0 | keras | LR probability average | DNAm + RNA | 0.952 | 0.942 |
| patient | 1 | 0 | keras | LR probability average | DNAm + miRNA | 0.948 | 0.735 |
| patient | 1 | 0 | keras | LR probability average | RNA + miRNA | 0.944 | 0.728 |
| patient | 1 | 0 | keras | LR probability average | RNA + miRNA + DNAm | 0.961 | 0.922 |
| patient | 1 | 0 | keras | VAE head | DNA | 0.926 | 0.792 |
| patient | 1 | 0 | keras | VAE head | DNAm (shared CpG) | 0.914 | 0.847 |
| patient | 1 | 0 | keras | VAE head | RNA | 0.926 | 0.668 |
| patient | 1 | 0 | keras | VAE head | miRNA | 0.919 | 0.562 |
| patient | 2 | 0 | keras | LR (training set) | DNA | 0.940 | 0.816 |
| patient | 2 | 0 | keras | LR (training set) | DNAm (shared CpG) | 0.933 | 0.864 |
| patient | 2 | 0 | keras | LR (training set) | DNAm + RNA | 0.949 | 0.945 |
| patient | 2 | 0 | keras | LR (training set) | DNAm + RNA (shared CpG) | 0.944 | 0.946 |
| patient | 2 | 0 | keras | LR (training set) | DNAm + miRNA | 0.945 | 0.806 |
| patient | 2 | 0 | keras | LR (training set) | DNAm + miRNA (shared CpG) | 0.946 | 0.841 |
| patient | 2 | 0 | keras | LR (training set) | RNA | 0.938 | 0.880 |
| patient | 2 | 0 | keras | LR (training set) | RNA + miRNA | 0.941 | 0.899 |
| patient | 2 | 0 | keras | LR (training set) | RNA + miRNA + DNAm | 0.951 | 0.934 |
| patient | 2 | 0 | keras | LR (training set) | RNA + miRNA + DNAm (shared CpG) | 0.954 | 0.948 |
| patient | 2 | 0 | keras | LR (training set) | miRNA | 0.921 | 0.622 |
| patient | 2 | 0 | keras | LR probability average | DNAm + RNA | 0.951 | 0.939 |
| patient | 2 | 0 | keras | LR probability average | DNAm + miRNA | 0.948 | 0.823 |
| patient | 2 | 0 | keras | LR probability average | RNA + miRNA | 0.944 | 0.882 |
| patient | 2 | 0 | keras | LR probability average | RNA + miRNA + DNAm | 0.952 | 0.942 |
| patient | 2 | 0 | keras | VAE head | DNA | 0.911 | 0.713 |
| patient | 2 | 0 | keras | VAE head | DNAm (shared CpG) | 0.914 | 0.805 |
| patient | 2 | 0 | keras | VAE head | RNA | 0.919 | 0.594 |
| patient | 2 | 0 | keras | VAE head | miRNA | 0.909 | 0.580 |
| patient | 3 | 0 | keras | LR (training set) | DNA | 0.930 | 0.811 |
| patient | 3 | 0 | keras | LR (training set) | DNAm (shared CpG) | 0.923 | 0.805 |
| patient | 3 | 0 | keras | LR (training set) | DNAm + RNA | 0.952 | 0.890 |
| patient | 3 | 0 | keras | LR (training set) | DNAm + RNA (shared CpG) | 0.950 | 0.916 |
| patient | 3 | 0 | keras | LR (training set) | DNAm + miRNA | 0.953 | 0.729 |
| patient | 3 | 0 | keras | LR (training set) | DNAm + miRNA (shared CpG) | 0.945 | 0.804 |
| patient | 3 | 0 | keras | LR (training set) | RNA | 0.941 | 0.723 |
| patient | 3 | 0 | keras | LR (training set) | RNA + miRNA | 0.955 | 0.860 |
| patient | 3 | 0 | keras | LR (training set) | RNA + miRNA + DNAm | 0.962 | 0.923 |
| patient | 3 | 0 | keras | LR (training set) | RNA + miRNA + DNAm (shared CpG) | 0.955 | 0.924 |
| patient | 3 | 0 | keras | LR (training set) | miRNA | 0.931 | 0.509 |
| patient | 3 | 0 | keras | LR probability average | DNAm + RNA | 0.948 | 0.877 |
| patient | 3 | 0 | keras | LR probability average | DNAm + miRNA | 0.945 | 0.785 |
| patient | 3 | 0 | keras | LR probability average | RNA + miRNA | 0.949 | 0.714 |
| patient | 3 | 0 | keras | LR probability average | RNA + miRNA + DNAm | 0.958 | 0.899 |
| patient | 3 | 0 | keras | VAE head | DNA | 0.905 | 0.761 |
| patient | 3 | 0 | keras | VAE head | DNAm (shared CpG) | 0.898 | 0.788 |
| patient | 3 | 0 | keras | VAE head | RNA | 0.935 | 0.551 |
| patient | 3 | 0 | keras | VAE head | miRNA | 0.912 | 0.450 |
| patient | 4 | 0 | keras | LR (training set) | DNA | 0.934 | 0.838 |
| patient | 4 | 0 | keras | LR (training set) | DNAm (shared CpG) | 0.936 | 0.864 |
| patient | 4 | 0 | keras | LR (training set) | DNAm + RNA | 0.958 | 0.928 |
| patient | 4 | 0 | keras | LR (training set) | DNAm + RNA (shared CpG) | 0.948 | 0.923 |
| patient | 4 | 0 | keras | LR (training set) | DNAm + miRNA | 0.946 | 0.757 |
| patient | 4 | 0 | keras | LR (training set) | DNAm + miRNA (shared CpG) | 0.955 | 0.794 |
| patient | 4 | 0 | keras | LR (training set) | RNA | 0.950 | 0.739 |
| patient | 4 | 0 | keras | LR (training set) | RNA + miRNA | 0.955 | 0.682 |
| patient | 4 | 0 | keras | LR (training set) | RNA + miRNA + DNAm | 0.956 | 0.903 |
| patient | 4 | 0 | keras | LR (training set) | RNA + miRNA + DNAm (shared CpG) | 0.951 | 0.914 |
| patient | 4 | 0 | keras | LR (training set) | miRNA | 0.938 | 0.440 |
| patient | 4 | 0 | keras | LR probability average | DNAm + RNA | 0.953 | 0.932 |
| patient | 4 | 0 | keras | LR probability average | DNAm + miRNA | 0.945 | 0.751 |
| patient | 4 | 0 | keras | LR probability average | RNA + miRNA | 0.945 | 0.627 |
| patient | 4 | 0 | keras | LR probability average | RNA + miRNA + DNAm | 0.952 | 0.895 |
| patient | 4 | 0 | keras | VAE head | DNA | 0.890 | 0.806 |
| patient | 4 | 0 | keras | VAE head | DNAm (shared CpG) | 0.905 | 0.840 |
| patient | 4 | 0 | keras | VAE head | RNA | 0.933 | 0.557 |
| patient | 4 | 0 | keras | VAE head | miRNA | 0.920 | 0.432 |
| tss | 0 | 0 | keras | LR (training set) | DNA | 0.889 | 0.829 |
| tss | 0 | 0 | keras | LR (training set) | DNAm (shared CpG) | 0.882 | 0.835 |
| tss | 0 | 0 | keras | LR (training set) | DNAm + RNA | 0.898 | 0.904 |
| tss | 0 | 0 | keras | LR (training set) | DNAm + RNA (shared CpG) | 0.909 | 0.897 |
| tss | 0 | 0 | keras | LR (training set) | DNAm + miRNA | 0.906 | 0.838 |
| tss | 0 | 0 | keras | LR (training set) | DNAm + miRNA (shared CpG) | 0.907 | 0.847 |
| tss | 0 | 0 | keras | LR (training set) | RNA | 0.887 | 0.715 |
| tss | 0 | 0 | keras | LR (training set) | RNA + miRNA | 0.891 | 0.752 |
| tss | 0 | 0 | keras | LR (training set) | RNA + miRNA + DNAm | 0.910 | 0.898 |
| tss | 0 | 0 | keras | LR (training set) | RNA + miRNA + DNAm (shared CpG) | 0.917 | 0.883 |
| tss | 0 | 0 | keras | LR (training set) | miRNA | 0.873 | 0.569 |
| tss | 0 | 0 | keras | LR probability average | DNAm + RNA | 0.908 | 0.890 |
| tss | 0 | 0 | keras | LR probability average | DNAm + miRNA | 0.900 | 0.868 |
| tss | 0 | 0 | keras | LR probability average | RNA + miRNA | 0.904 | 0.636 |
| tss | 0 | 0 | keras | LR probability average | RNA + miRNA + DNAm | 0.912 | 0.903 |
| tss | 0 | 0 | keras | VAE head | DNA | 0.859 | 0.774 |
| tss | 0 | 0 | keras | VAE head | DNAm (shared CpG) | 0.850 | 0.764 |
| tss | 0 | 0 | keras | VAE head | RNA | 0.847 | 0.481 |
| tss | 0 | 0 | keras | VAE head | miRNA | 0.859 | 0.626 |
| tss | 1 | 0 | keras | LR (training set) | DNA | 0.861 | 0.767 |
| tss | 1 | 0 | keras | LR (training set) | DNAm (shared CpG) | 0.872 | 0.826 |
| tss | 1 | 0 | keras | LR (training set) | DNAm + RNA | 0.890 | 0.939 |
| tss | 1 | 0 | keras | LR (training set) | DNAm + RNA (shared CpG) | 0.896 | 0.942 |
| tss | 1 | 0 | keras | LR (training set) | DNAm + miRNA | 0.890 | 0.658 |
| tss | 1 | 0 | keras | LR (training set) | DNAm + miRNA (shared CpG) | 0.891 | 0.823 |
| tss | 1 | 0 | keras | LR (training set) | RNA | 0.878 | 0.695 |
| tss | 1 | 0 | keras | LR (training set) | RNA + miRNA | 0.891 | 0.760 |
| tss | 1 | 0 | keras | LR (training set) | RNA + miRNA + DNAm | 0.898 | 0.934 |
| tss | 1 | 0 | keras | LR (training set) | RNA + miRNA + DNAm (shared CpG) | 0.902 | 0.944 |
| tss | 1 | 0 | keras | LR (training set) | miRNA | 0.862 | 0.503 |
| tss | 1 | 0 | keras | LR probability average | DNAm + RNA | 0.875 | 0.860 |
| tss | 1 | 0 | keras | LR probability average | DNAm + miRNA | 0.875 | 0.766 |
| tss | 1 | 0 | keras | LR probability average | RNA + miRNA | 0.880 | 0.724 |
| tss | 1 | 0 | keras | LR probability average | RNA + miRNA + DNAm | 0.890 | 0.933 |
| tss | 1 | 0 | keras | VAE head | DNA | 0.847 | 0.699 |
| tss | 1 | 0 | keras | VAE head | DNAm (shared CpG) | 0.845 | 0.765 |
| tss | 1 | 0 | keras | VAE head | RNA | 0.870 | 0.592 |
| tss | 1 | 0 | keras | VAE head | miRNA | 0.834 | 0.478 |
| tss | 2 | 0 | keras | LR (training set) | DNA | 0.806 | 0.866 |
| tss | 2 | 0 | keras | LR (training set) | DNAm (shared CpG) | 0.803 | 0.838 |
| tss | 2 | 0 | keras | LR (training set) | DNAm + RNA | 0.821 | 0.935 |
| tss | 2 | 0 | keras | LR (training set) | DNAm + RNA (shared CpG) | 0.826 | 0.933 |
| tss | 2 | 0 | keras | LR (training set) | DNAm + miRNA | 0.864 | 0.700 |
| tss | 2 | 0 | keras | LR (training set) | DNAm + miRNA (shared CpG) | 0.832 | 0.676 |
| tss | 2 | 0 | keras | LR (training set) | RNA | 0.814 | 0.797 |
| tss | 2 | 0 | keras | LR (training set) | RNA + miRNA | 0.825 | 0.824 |
| tss | 2 | 0 | keras | LR (training set) | RNA + miRNA + DNAm | 0.839 | 0.937 |
| tss | 2 | 0 | keras | LR (training set) | RNA + miRNA + DNAm (shared CpG) | 0.840 | 0.903 |
| tss | 2 | 0 | keras | LR (training set) | miRNA | 0.831 | 0.410 |
| tss | 2 | 0 | keras | LR probability average | DNAm + RNA | 0.817 | 0.952 |
| tss | 2 | 0 | keras | LR probability average | DNAm + miRNA | 0.857 | 0.698 |
| tss | 2 | 0 | keras | LR probability average | RNA + miRNA | 0.851 | 0.711 |
| tss | 2 | 0 | keras | LR probability average | RNA + miRNA + DNAm | 0.870 | 0.936 |
| tss | 2 | 0 | keras | VAE head | DNA | 0.811 | 0.842 |
| tss | 2 | 0 | keras | VAE head | DNAm (shared CpG) | 0.802 | 0.815 |
| tss | 2 | 0 | keras | VAE head | RNA | 0.838 | 0.711 |
| tss | 2 | 0 | keras | VAE head | miRNA | 0.825 | 0.406 |
| tss | 3 | 0 | keras | LR (training set) | DNA | 0.857 | 0.780 |
| tss | 3 | 0 | keras | LR (training set) | DNAm (shared CpG) | 0.850 | 0.829 |
| tss | 3 | 0 | keras | LR (training set) | DNAm + RNA | 0.882 | 0.856 |
| tss | 3 | 0 | keras | LR (training set) | DNAm + RNA (shared CpG) | 0.892 | 0.893 |
| tss | 3 | 0 | keras | LR (training set) | DNAm + miRNA | 0.878 | 0.774 |
| tss | 3 | 0 | keras | LR (training set) | DNAm + miRNA (shared CpG) | 0.880 | 0.832 |
| tss | 3 | 0 | keras | LR (training set) | RNA | 0.862 | 0.893 |
| tss | 3 | 0 | keras | LR (training set) | RNA + miRNA | 0.884 | 0.844 |
| tss | 3 | 0 | keras | LR (training set) | RNA + miRNA + DNAm | 0.891 | 0.852 |
| tss | 3 | 0 | keras | LR (training set) | RNA + miRNA + DNAm (shared CpG) | 0.891 | 0.879 |
| tss | 3 | 0 | keras | LR (training set) | miRNA | 0.859 | 0.628 |
| tss | 3 | 0 | keras | LR probability average | DNAm + RNA | 0.879 | 0.812 |
| tss | 3 | 0 | keras | LR probability average | DNAm + miRNA | 0.874 | 0.752 |
| tss | 3 | 0 | keras | LR probability average | RNA + miRNA | 0.871 | 0.747 |
| tss | 3 | 0 | keras | LR probability average | RNA + miRNA + DNAm | 0.890 | 0.861 |
| tss | 3 | 0 | keras | VAE head | DNA | 0.840 | 0.764 |
| tss | 3 | 0 | keras | VAE head | DNAm (shared CpG) | 0.833 | 0.813 |
| tss | 3 | 0 | keras | VAE head | RNA | 0.826 | 0.625 |
| tss | 3 | 0 | keras | VAE head | miRNA | 0.825 | 0.705 |
| tss | 4 | 0 | keras | LR (training set) | DNA | 0.908 | 0.854 |
| tss | 4 | 0 | keras | LR (training set) | DNAm (shared CpG) | 0.902 | 0.824 |
| tss | 4 | 0 | keras | LR (training set) | DNAm + RNA | 0.935 | 0.930 |
| tss | 4 | 0 | keras | LR (training set) | DNAm + RNA (shared CpG) | 0.930 | 0.925 |
| tss | 4 | 0 | keras | LR (training set) | DNAm + miRNA | 0.925 | 0.873 |
| tss | 4 | 0 | keras | LR (training set) | DNAm + miRNA (shared CpG) | 0.924 | 0.841 |
| tss | 4 | 0 | keras | LR (training set) | RNA | 0.915 | 0.822 |
| tss | 4 | 0 | keras | LR (training set) | RNA + miRNA | 0.920 | 0.842 |
| tss | 4 | 0 | keras | LR (training set) | RNA + miRNA + DNAm | 0.951 | 0.906 |
| tss | 4 | 0 | keras | LR (training set) | RNA + miRNA + DNAm (shared CpG) | 0.942 | 0.907 |
| tss | 4 | 0 | keras | LR (training set) | miRNA | 0.889 | 0.579 |
| tss | 4 | 0 | keras | LR probability average | DNAm + RNA | 0.925 | 0.929 |
| tss | 4 | 0 | keras | LR probability average | DNAm + miRNA | 0.920 | 0.872 |
| tss | 4 | 0 | keras | LR probability average | RNA + miRNA | 0.920 | 0.823 |
| tss | 4 | 0 | keras | LR probability average | RNA + miRNA + DNAm | 0.928 | 0.925 |
| tss | 4 | 0 | keras | VAE head | DNA | 0.878 | 0.814 |
| tss | 4 | 0 | keras | VAE head | DNAm (shared CpG) | 0.886 | 0.781 |
| tss | 4 | 0 | keras | VAE head | RNA | 0.890 | 0.592 |
| tss | 4 | 0 | keras | VAE head | miRNA | 0.859 | 0.599 |

**Table S60. Framework, latent vector, and checkpoint. Top: RNA models on the original split with the same three seeds in the Keras code of the saved models and in the PyTorch re-implementation. Middle: z = μ + σ (CancerNet) vs. the posterior mean z = μ (ten seeds, Logistic Regression). Bottom: for each Keras run of the original and patient-grouped splits, the CPTAC-3 macro F1-score of the classification head at the selected checkpoint, its minimum and maximum over epochs 100–200, the range of the validation macro F1-score over the same epochs, and the Spearman correlation between validation and CPTAC-3 scores over these epochs (mean, minimum, and maximum over runs); and the Spearman correlation between the TCGA and CPTAC-3 macro F1-scores across the 20 Keras runs of each model on the original, patient-grouped, and site-grouped splits.**

| Analysis | Model | TCGA macro F1 (or validation range) | CPTAC-3 macro F1 |
| --- | --- | --- | --- |
| Framework | RNA, LR (training set), keras, seed 0 | 0.944 | 0.787 |
| Framework | RNA, LR (training set), keras, seed 1 | 0.942 | 0.887 |
| Framework | RNA, LR (training set), keras, seed 42 | 0.940 | 0.924 |
| Framework | RNA, LR (training set), torch, seed 0 | 0.942 | 0.828 |
| Framework | RNA, LR (training set), torch, seed 1 | 0.934 | 0.798 |
| Framework | RNA, LR (training set), torch, seed 42 | 0.937 | 0.714 |
| Framework | RNA, VAE head, keras, seed 0 | 0.919 | 0.591 |
| Framework | RNA, VAE head, keras, seed 1 | 0.906 | 0.731 |
| Framework | RNA, VAE head, keras, seed 42 | 0.848 | 0.367 |
| Framework | RNA, VAE head, torch, seed 0 | 0.934 | 0.751 |
| Framework | RNA, VAE head, torch, seed 1 | 0.937 | 0.797 |
| Framework | RNA, VAE head, torch, seed 42 | 0.911 | 0.345 |
| Latent vector | DNAm, z = μ + σ | 0.936 ± 0.003 | 0.842 ± 0.027 |
| Latent vector | DNAm, z = μ | 0.935 ± 0.003 | 0.844 ± 0.030 |
| Latent vector | RNA, z = μ + σ | 0.940 ± 0.003 | 0.836 ± 0.087 |
| Latent vector | RNA, z = μ | 0.941 ± 0.004 | 0.838 ± 0.087 |
| Latent vector | miRNA, z = μ + σ | 0.928 ± 0.005 | 0.669 ± 0.075 |
| Latent vector | miRNA, z = μ | 0.928 ± 0.005 | 0.674 ± 0.068 |
| Latent vector | RNA + miRNA + DNAm, z = μ + σ | 0.954 ± 0.002 | 0.941 ± 0.021 |
| Latent vector | RNA + miRNA + DNAm, z = μ | 0.953 ± 0.002 | 0.943 ± 0.019 |
| Checkpoint (head) | DNAm (15 runs): selected / min / max CPTAC-3 over epochs 100-200; validation range; ρ (mean, range) | 0.139 | 0.798 / 0.571 / 0.883; ρ 0.34 (-0.04 to 0.61) |
| Checkpoint (head) | DNAm, shared CpG clusters (15 runs): selected / min / max CPTAC-3 over epochs 100-200; validation range; ρ (mean, range) | 0.098 | 0.817 / 0.679 / 0.896; ρ 0.26 (-0.24 to 0.68) |
| Checkpoint (head) | miRNA (15 runs): selected / min / max CPTAC-3 over epochs 100-200; validation range; ρ (mean, range) | 0.083 | 0.549 / 0.350 / 0.751; ρ 0.04 (-0.17 to 0.31) |
| Checkpoint (head) | RNA (15 runs): selected / min / max CPTAC-3 over epochs 100-200; validation range; ρ (mean, range) | 0.166 | 0.661 / 0.245 / 0.836; ρ 0.33 (0.05 to 0.52) |
| Checkpoint (head) | Triple omics (early fusion) (5 runs): selected / min / max CPTAC-3 over epochs 100-200; validation range; ρ (mean, range) | 0.202 | 0.615 / 0.215 / 0.827; ρ 0.40 (0.23 to 0.54) |
| Internal vs. external | LR (training set), DNA (20 runs): Spearman ρ between TCGA and CPTAC-3 macro F1 (TCGA over 33 classes / over the seven CPTAC-3 types) | - | 0.11 / -0.16 |
| Internal vs. external | LR (training set), DNAm (shared CpG) (20 runs): Spearman ρ between TCGA and CPTAC-3 macro F1 (TCGA over 33 classes / over the seven CPTAC-3 types) | - | 0.44 / 0.77 |
| Internal vs. external | LR (training set), DNAm + RNA (20 runs): Spearman ρ between TCGA and CPTAC-3 macro F1 (TCGA over 33 classes / over the seven CPTAC-3 types) | - | 0.18 / -0.22 |
| Internal vs. external | LR (training set), DNAm + RNA (shared CpG) (20 runs): Spearman ρ between TCGA and CPTAC-3 macro F1 (TCGA over 33 classes / over the seven CPTAC-3 types) | - | 0.32 / -0.20 |
| Internal vs. external | LR (training set), DNAm + miRNA (20 runs): Spearman ρ between TCGA and CPTAC-3 macro F1 (TCGA over 33 classes / over the seven CPTAC-3 types) | - | 0.11 / -0.02 |
| Internal vs. external | LR (training set), DNAm + miRNA (shared CpG) (20 runs): Spearman ρ between TCGA and CPTAC-3 macro F1 (TCGA over 33 classes / over the seven CPTAC-3 types) | - | 0.25 / -0.04 |
| Internal vs. external | LR (training set), RNA (20 runs): Spearman ρ between TCGA and CPTAC-3 macro F1 (TCGA over 33 classes / over the seven CPTAC-3 types) | - | 0.23 / 0.18 |
| Internal vs. external | LR (training set), RNA + miRNA (20 runs): Spearman ρ between TCGA and CPTAC-3 macro F1 (TCGA over 33 classes / over the seven CPTAC-3 types) | - | 0.05 / -0.22 |
| Internal vs. external | LR (training set), RNA + miRNA + DNAm (20 runs): Spearman ρ between TCGA and CPTAC-3 macro F1 (TCGA over 33 classes / over the seven CPTAC-3 types) | - | 0.20 / -0.55 |
| Internal vs. external | LR (training set), RNA + miRNA + DNAm (shared CpG) (20 runs): Spearman ρ between TCGA and CPTAC-3 macro F1 (TCGA over 33 classes / over the seven CPTAC-3 types) | - | 0.55 / -0.23 |
| Internal vs. external | LR (training set), miRNA (20 runs): Spearman ρ between TCGA and CPTAC-3 macro F1 (TCGA over 33 classes / over the seven CPTAC-3 types) | - | 0.13 / 0.12 |
| Internal vs. external | LR probability average, DNAm + RNA (20 runs): Spearman ρ between TCGA and CPTAC-3 macro F1 (TCGA over 33 classes / over the seven CPTAC-3 types) | - | 0.25 / 0.11 |
| Internal vs. external | LR probability average, DNAm + miRNA (20 runs): Spearman ρ between TCGA and CPTAC-3 macro F1 (TCGA over 33 classes / over the seven CPTAC-3 types) | - | 0.15 / 0.00 |
| Internal vs. external | LR probability average, RNA + miRNA (20 runs): Spearman ρ between TCGA and CPTAC-3 macro F1 (TCGA over 33 classes / over the seven CPTAC-3 types) | - | 0.50 / 0.30 |
| Internal vs. external | LR probability average, RNA + miRNA + DNAm (20 runs): Spearman ρ between TCGA and CPTAC-3 macro F1 (TCGA over 33 classes / over the seven CPTAC-3 types) | - | 0.18 / -0.37 |
| Internal vs. external | VAE head, DNA (20 runs): Spearman ρ between TCGA and CPTAC-3 macro F1 (TCGA over 33 classes / over the seven CPTAC-3 types) | - | -0.17 / 0.02 |
| Internal vs. external | VAE head, DNAm (shared CpG) (20 runs): Spearman ρ between TCGA and CPTAC-3 macro F1 (TCGA over 33 classes / over the seven CPTAC-3 types) | - | 0.27 / 0.50 |
| Internal vs. external | VAE head, RNA (20 runs): Spearman ρ between TCGA and CPTAC-3 macro F1 (TCGA over 33 classes / over the seven CPTAC-3 types) | - | 0.12 / 0.39 |
| Internal vs. external | VAE head, miRNA (20 runs): Spearman ρ between TCGA and CPTAC-3 macro F1 (TCGA over 33 classes / over the seven CPTAC-3 types) | - | -0.36 / -0.06 |

**Table S61.** Ensembles of independently trained models (original split, Keras). For ensemble size 1, the ten single models; for sizes 2, 3, and 5, 20 random sets of seeds drawn from the ten seeds; for size 10, all ten seeds. The class probabilities of the Logistic Regression models (or of the probability-averaged triple-omics models) were averaged; CPTAC-3 macro F1-score, mean, SD, minimum, and maximum over the single models or the drawn sets.

| Omics | Model | Ensemble size | Mean | SD | Min | Max |
| --- | --- | --- | --- | --- | --- | --- |
| DNAm + RNA | probability average | 1 | 0.928 | 0.025 | 0.883 | 0.965 |
| DNAm + RNA | probability average | 2 | 0.948 | 0.008 | 0.931 | 0.962 |
| DNAm + RNA | probability average | 3 | 0.948 | 0.008 | 0.938 | 0.962 |
| DNAm + RNA | probability average | 5 | 0.950 | 0.006 | 0.937 | 0.958 |
| DNAm + RNA | probability average | 10 | 0.953 | 0.000 | 0.953 | 0.953 |
| DNAm + miRNA | probability average | 1 | 0.875 | 0.034 | 0.811 | 0.922 |
| DNAm + miRNA | probability average | 2 | 0.884 | 0.024 | 0.839 | 0.923 |
| DNAm + miRNA | probability average | 3 | 0.895 | 0.017 | 0.856 | 0.917 |
| DNAm + miRNA | probability average | 5 | 0.897 | 0.009 | 0.876 | 0.916 |
| DNAm + miRNA | probability average | 10 | 0.898 | 0.000 | 0.898 | 0.898 |
| RNA + miRNA | probability average | 1 | 0.838 | 0.054 | 0.773 | 0.925 |
| RNA + miRNA | probability average | 2 | 0.880 | 0.020 | 0.851 | 0.909 |
| RNA + miRNA | probability average | 3 | 0.889 | 0.022 | 0.830 | 0.922 |
| RNA + miRNA | probability average | 5 | 0.895 | 0.018 | 0.866 | 0.928 |
| RNA + miRNA | probability average | 10 | 0.904 | 0.000 | 0.904 | 0.904 |
| RNA + miRNA + DNAm | probability average | 1 | 0.941 | 0.012 | 0.927 | 0.966 |
| RNA + miRNA + DNAm | probability average | 2 | 0.953 | 0.009 | 0.941 | 0.969 |
| RNA + miRNA + DNAm | probability average | 3 | 0.957 | 0.006 | 0.948 | 0.966 |
| RNA + miRNA + DNAm | probability average | 5 | 0.956 | 0.005 | 0.947 | 0.965 |
| RNA + miRNA + DNAm | probability average | 10 | 0.960 | 0.000 | 0.960 | 0.960 |
| DNAm | LR | 1 | 0.842 | 0.027 | 0.795 | 0.881 |
| DNAm | LR | 2 | 0.845 | 0.021 | 0.819 | 0.885 |
| DNAm | LR | 3 | 0.850 | 0.015 | 0.825 | 0.878 |
| DNAm | LR | 5 | 0.845 | 0.007 | 0.835 | 0.861 |
| DNAm | LR | 10 | 0.845 | 0.000 | 0.845 | 0.845 |
| RNA | LR | 1 | 0.836 | 0.087 | 0.661 | 0.936 |
| RNA | LR | 2 | 0.864 | 0.061 | 0.730 | 0.946 |
| RNA | LR | 3 | 0.902 | 0.024 | 0.845 | 0.939 |
| RNA | LR | 5 | 0.913 | 0.013 | 0.890 | 0.940 |
| RNA | LR | 10 | 0.928 | 0.000 | 0.928 | 0.928 |
| miRNA | LR | 1 | 0.669 | 0.075 | 0.530 | 0.802 |
| miRNA | LR | 2 | 0.692 | 0.044 | 0.629 | 0.755 |
| miRNA | LR | 3 | 0.698 | 0.032 | 0.637 | 0.758 |
| miRNA | LR | 5 | 0.715 | 0.036 | 0.644 | 0.787 |
| miRNA | LR | 10 | 0.717 | 0.000 | 0.717 | 0.717 |
| DNAm + RNA | LR | 1 | 0.937 | 0.013 | 0.914 | 0.956 |
| DNAm + RNA | LR | 2 | 0.945 | 0.008 | 0.931 | 0.958 |
| DNAm + RNA | LR | 3 | 0.949 | 0.004 | 0.943 | 0.958 |
| DNAm + RNA | LR | 5 | 0.952 | 0.003 | 0.946 | 0.955 |
| DNAm + RNA | LR | 10 | 0.954 | 0.000 | 0.954 | 0.954 |
| DNAm + miRNA | LR | 1 | 0.877 | 0.034 | 0.803 | 0.929 |
| DNAm + miRNA | LR | 2 | 0.887 | 0.016 | 0.868 | 0.919 |
| DNAm + miRNA | LR | 3 | 0.896 | 0.011 | 0.877 | 0.921 |
| DNAm + miRNA | LR | 5 | 0.902 | 0.010 | 0.885 | 0.923 |
| DNAm + miRNA | LR | 10 | 0.906 | 0.000 | 0.906 | 0.906 |
| RNA + miRNA | LR | 1 | 0.861 | 0.063 | 0.722 | 0.932 |
| RNA + miRNA | LR | 2 | 0.881 | 0.039 | 0.795 | 0.941 |
| RNA + miRNA | LR | 3 | 0.894 | 0.020 | 0.849 | 0.925 |
| RNA + miRNA | LR | 5 | 0.891 | 0.019 | 0.857 | 0.925 |
| RNA + miRNA | LR | 10 | 0.899 | 0.000 | 0.899 | 0.899 |
| RNA + miRNA + DNAm | LR | 1 | 0.941 | 0.021 | 0.903 | 0.966 |
| RNA + miRNA + DNAm | LR | 2 | 0.951 | 0.010 | 0.926 | 0.968 |
| RNA + miRNA + DNAm | LR | 3 | 0.955 | 0.007 | 0.943 | 0.970 |
| RNA + miRNA + DNAm | LR | 5 | 0.955 | 0.007 | 0.941 | 0.967 |
| RNA + miRNA + DNAm | LR | 10 | 0.957 | 0.000 | 0.957 | 0.957 |

**Table S62.** Change in macro F1-score when one omics layer is added, for every re-trained model (Keras; Logistic Regression trained on the training set). Mean, minimum, and maximum change over runs, on the TCGA test set and on all 993 CPTAC-3 tumors, and the number of runs with an increase.

| Split | Layer added | Base | Runs | TCGA change, mean (range) | TCGA increases | CPTAC-3 change, mean (range) | CPTAC-3 increases |
| --- | --- | --- | --- | --- | --- | --- | --- |
| original | DNAm | RNA | 10 | +0.011 (+0.005 to +0.017) | 10 | +0.102 (+0.017 to +0.252) | 10 |
| original | DNAm | RNA + miRNA | 10 | +0.006 (+0.001 to +0.011) | 10 | +0.080 (+0.029 to +0.182) | 10 |
| original | DNAm | miRNA | 10 | +0.017 (+0.013 to +0.022) | 10 | +0.209 (+0.112 to +0.273) | 10 |
| original | RNA | DNAm | 10 | +0.016 (+0.011 to +0.022) | 10 | +0.096 (+0.059 to +0.141) | 10 |
| original | RNA | DNAm + miRNA | 10 | +0.009 (+0.005 to +0.013) | 10 | +0.063 (+0.021 to +0.106) | 10 |
| original | RNA | miRNA | 10 | +0.020 (+0.015 to +0.026) | 10 | +0.192 (-0.002 to +0.277) | 9 |
| original | miRNA | DNAm | 10 | +0.009 (+0.004 to +0.017) | 10 | +0.036 (-0.018 to +0.076) | 9 |
| original | miRNA | DNAm + RNA | 10 | +0.003 (-0.005 to +0.009) | 8 | +0.003 (-0.031 to +0.032) | 6 |
| original | miRNA | RNA | 10 | +0.008 (+0.005 to +0.011) | 10 | +0.025 (-0.065 to +0.245) | 5 |
| patient | DNAm | RNA | 5 | +0.010 (+0.006 to +0.016) | 5 | +0.114 (-0.013 to +0.189) | 4 |
| patient | DNAm | RNA + miRNA | 5 | +0.006 (+0.001 to +0.012) | 5 | +0.111 (+0.035 to +0.221) | 5 |
| patient | DNAm | miRNA | 5 | +0.019 (+0.008 to +0.025) | 5 | +0.261 (+0.184 to +0.320) | 5 |
| patient | RNA | DNAm | 5 | +0.016 (+0.008 to +0.024) | 5 | +0.108 (+0.079 to +0.128) | 5 |
| patient | RNA | DNAm + miRNA | 5 | +0.005 (-0.002 to +0.010) | 4 | +0.140 (+0.109 to +0.194) | 5 |
| patient | RNA | miRNA | 5 | +0.018 (+0.009 to +0.024) | 5 | +0.291 (+0.242 to +0.351) | 5 |
| patient | miRNA | DNAm | 5 | +0.014 (+0.004 to +0.023) | 5 | -0.030 (-0.081 to +0.016) | 2 |
| patient | miRNA | DNAm + RNA | 5 | +0.003 (-0.002 to +0.010) | 4 | +0.003 (-0.025 to +0.033) | 3 |
| patient | miRNA | RNA | 5 | +0.007 (+0.003 to +0.014) | 5 | +0.006 (-0.117 to +0.136) | 3 |
| tss | DNAm | RNA | 5 | +0.014 (+0.007 to +0.020) | 5 | +0.129 (-0.036 to +0.244) | 4 |
| tss | DNAm | RNA + miRNA | 5 | +0.015 (+0.007 to +0.031) | 5 | +0.101 (+0.009 to +0.174) | 5 |
| tss | DNAm | miRNA | 5 | +0.030 (+0.019 to +0.037) | 5 | +0.231 (+0.146 to +0.293) | 5 |
| tss | RNA | DNAm | 5 | +0.021 (+0.009 to +0.029) | 5 | +0.094 (+0.070 to +0.173) | 5 |
| tss | RNA | DNAm + miRNA | 5 | +0.005 (-0.026 to +0.026) | 4 | +0.137 (+0.033 to +0.276) | 5 |
| tss | RNA | miRNA | 5 | +0.019 (-0.006 to +0.031) | 4 | +0.267 (+0.183 to +0.414) | 5 |
| tss | miRNA | DNAm | 5 | +0.029 (+0.017 to +0.059) | 5 | -0.051 (-0.166 to +0.018) | 2 |
| tss | miRNA | DNAm + RNA | 5 | +0.013 (+0.009 to +0.018) | 5 | -0.008 (-0.025 to +0.001) | 1 |
| tss | miRNA | RNA | 5 | +0.011 (+0.004 to +0.022) | 5 | +0.020 (-0.049 to +0.065) | 4 |

**Table S63.** Loss-component ablation and early fusion (original split, seeds 42, 0, 1, 2, and 3, Keras). VAE: classification head, decoder, and KL term; without decoder: classification head and KL term; without KL term: classification head and decoder, latent vector z = μ; without decoder and KL term: encoder with classification head, z = μ. Early fusion: one VAE on the concatenated inputs of the three layers with a 100- or 300-dimensional latent space. Macro F1-score on the TCGA test set and all 993 CPTAC-3 tumors.

| Variant | Latent dimension | Fusion | Seed | Model | Omics | TCGA macro F1 | CPTAC-3 macro F1 |
| --- | --- | --- | --- | --- | --- | --- | --- |
| VAE | 100 | early | 42 | LR (training set) | triple (early fusion) | 0.947 | 0.895 |
| VAE | 100 | early | 0 | LR (training set) | triple (early fusion) | 0.948 | 0.889 |
| VAE | 100 | early | 1 | LR (training set) | triple (early fusion) | 0.950 | 0.934 |
| VAE | 100 | early | 2 | LR (training set) | triple (early fusion) | 0.956 | 0.792 |
| VAE | 100 | early | 3 | LR (training set) | triple (early fusion) | 0.949 | 0.601 |
| VAE | 100 | early | 42 | VAE head | triple (early fusion) | 0.877 | 0.524 |
| VAE | 100 | early | 0 | VAE head | triple (early fusion) | 0.910 | 0.554 |
| VAE | 100 | early | 1 | VAE head | triple (early fusion) | 0.923 | 0.868 |
| VAE | 100 | early | 2 | VAE head | triple (early fusion) | 0.927 | 0.672 |
| VAE | 100 | early | 3 | VAE head | triple (early fusion) | 0.887 | 0.457 |
| VAE | 300 | early | 42 | LR (training set) | triple (early fusion) | 0.950 | 0.833 |
| VAE | 300 | early | 0 | LR (training set) | triple (early fusion) | 0.951 | 0.839 |
| VAE | 300 | early | 1 | LR (training set) | triple (early fusion) | 0.947 | 0.800 |
| VAE | 300 | early | 2 | LR (training set) | triple (early fusion) | 0.950 | 0.871 |
| VAE | 300 | early | 3 | LR (training set) | triple (early fusion) | 0.952 | 0.858 |
| VAE | 300 | early | 42 | VAE head | triple (early fusion) | 0.914 | 0.657 |
| VAE | 300 | early | 0 | VAE head | triple (early fusion) | 0.935 | 0.856 |
| VAE | 300 | early | 1 | VAE head | triple (early fusion) | 0.938 | 0.760 |
| VAE | 300 | early | 2 | VAE head | triple (early fusion) | 0.921 | 0.665 |
| VAE | 300 | early | 3 | VAE head | triple (early fusion) | 0.943 | 0.826 |
| without KL term | 100 | late | 42 | LR (training set) | DNA | 0.931 | 0.824 |
| without KL term | 100 | late | 0 | LR (training set) | DNA | 0.923 | 0.841 |
| without KL term | 100 | late | 1 | LR (training set) | DNA | 0.934 | 0.814 |
| without KL term | 100 | late | 2 | LR (training set) | DNA | 0.924 | 0.812 |
| without KL term | 100 | late | 3 | LR (training set) | DNA | 0.929 | 0.853 |
| without KL term | 100 | late | 42 | LR (training set) | DNAm + RNA | 0.948 | 0.909 |
| without KL term | 100 | late | 0 | LR (training set) | DNAm + RNA | 0.941 | 0.936 |
| without KL term | 100 | late | 1 | LR (training set) | DNAm + RNA | 0.954 | 0.870 |
| without KL term | 100 | late | 2 | LR (training set) | DNAm + RNA | 0.952 | 0.912 |
| without KL term | 100 | late | 3 | LR (training set) | DNAm + RNA | 0.949 | 0.762 |
| without KL term | 100 | late | 42 | LR (training set) | DNAm + miRNA | 0.944 | 0.721 |
| without KL term | 100 | late | 0 | LR (training set) | DNAm + miRNA | 0.939 | 0.719 |
| without KL term | 100 | late | 1 | LR (training set) | DNAm + miRNA | 0.945 | 0.828 |
| without KL term | 100 | late | 2 | LR (training set) | DNAm + miRNA | 0.944 | 0.802 |
| without KL term | 100 | late | 3 | LR (training set) | DNAm + miRNA | 0.942 | 0.771 |
| without KL term | 100 | late | 42 | LR (training set) | RNA | 0.937 | 0.882 |
| without KL term | 100 | late | 0 | LR (training set) | RNA | 0.930 | 0.777 |
| without KL term | 100 | late | 1 | LR (training set) | RNA | 0.939 | 0.856 |
| without KL term | 100 | late | 2 | LR (training set) | RNA | 0.934 | 0.922 |
| without KL term | 100 | late | 3 | LR (training set) | RNA | 0.940 | 0.775 |
| without KL term | 100 | late | 42 | LR (training set) | RNA + miRNA | 0.943 | 0.739 |
| without KL term | 100 | late | 0 | LR (training set) | RNA + miRNA | 0.940 | 0.932 |
| without KL term | 100 | late | 1 | LR (training set) | RNA + miRNA | 0.939 | 0.863 |
| without KL term | 100 | late | 2 | LR (training set) | RNA + miRNA | 0.941 | 0.818 |
| without KL term | 100 | late | 3 | LR (training set) | RNA + miRNA | 0.948 | 0.532 |
| without KL term | 100 | late | 42 | LR (training set) | RNA + miRNA + DNAm | 0.950 | 0.834 |
| without KL term | 100 | late | 0 | LR (training set) | RNA + miRNA + DNAm | 0.955 | 0.953 |
| without KL term | 100 | late | 1 | LR (training set) | RNA + miRNA + DNAm | 0.952 | 0.910 |
| without KL term | 100 | late | 2 | LR (training set) | RNA + miRNA + DNAm | 0.951 | 0.903 |
| without KL term | 100 | late | 3 | LR (training set) | RNA + miRNA + DNAm | 0.953 | 0.687 |
| without KL term | 100 | late | 42 | LR (training set) | miRNA | 0.916 | 0.493 |
| without KL term | 100 | late | 0 | LR (training set) | miRNA | 0.915 | 0.480 |
| without KL term | 100 | late | 1 | LR (training set) | miRNA | 0.910 | 0.599 |
| without KL term | 100 | late | 2 | LR (training set) | miRNA | 0.920 | 0.382 |
| without KL term | 100 | late | 3 | LR (training set) | miRNA | 0.917 | 0.490 |
| without KL term | 100 | late | 42 | LR probability average | DNAm + RNA | 0.946 | 0.938 |
| without KL term | 100 | late | 0 | LR probability average | DNAm + RNA | 0.939 | 0.911 |
| without KL term | 100 | late | 1 | LR probability average | DNAm + RNA | 0.946 | 0.886 |
| without KL term | 100 | late | 2 | LR probability average | DNAm + RNA | 0.950 | 0.933 |
| without KL term | 100 | late | 3 | LR probability average | DNAm + RNA | 0.948 | 0.916 |
| without KL term | 100 | late | 42 | LR probability average | DNAm + miRNA | 0.944 | 0.824 |
| without KL term | 100 | late | 0 | LR probability average | DNAm + miRNA | 0.936 | 0.778 |
| without KL term | 100 | late | 1 | LR probability average | DNAm + miRNA | 0.948 | 0.863 |
| without KL term | 100 | late | 2 | LR probability average | DNAm + miRNA | 0.942 | 0.840 |
| without KL term | 100 | late | 3 | LR probability average | DNAm + miRNA | 0.943 | 0.860 |
| without KL term | 100 | late | 42 | LR probability average | RNA + miRNA | 0.944 | 0.866 |
| without KL term | 100 | late | 0 | LR probability average | RNA + miRNA | 0.934 | 0.774 |
| without KL term | 100 | late | 1 | LR probability average | RNA + miRNA | 0.934 | 0.858 |
| without KL term | 100 | late | 2 | LR probability average | RNA + miRNA | 0.943 | 0.889 |
| without KL term | 100 | late | 3 | LR probability average | RNA + miRNA | 0.941 | 0.818 |
| without KL term | 100 | late | 42 | LR probability average | RNA + miRNA + DNAm | 0.951 | 0.947 |
| without KL term | 100 | late | 0 | LR probability average | RNA + miRNA + DNAm | 0.953 | 0.928 |
| without KL term | 100 | late | 1 | LR probability average | RNA + miRNA + DNAm | 0.950 | 0.914 |
| without KL term | 100 | late | 2 | LR probability average | RNA + miRNA + DNAm | 0.958 | 0.943 |
| without KL term | 100 | late | 3 | LR probability average | RNA + miRNA + DNAm | 0.957 | 0.936 |
| without KL term | 100 | late | 42 | VAE head | DNA | 0.919 | 0.882 |
| without KL term | 100 | late | 0 | VAE head | DNA | 0.914 | 0.809 |
| without KL term | 100 | late | 1 | VAE head | DNA | 0.903 | 0.827 |
| without KL term | 100 | late | 2 | VAE head | DNA | 0.931 | 0.799 |
| without KL term | 100 | late | 3 | VAE head | DNA | 0.926 | 0.800 |
| without KL term | 100 | late | 42 | VAE head | RNA | 0.932 | 0.925 |
| without KL term | 100 | late | 0 | VAE head | RNA | 0.930 | 0.737 |
| without KL term | 100 | late | 1 | VAE head | RNA | 0.946 | 0.806 |
| without KL term | 100 | late | 2 | VAE head | RNA | 0.934 | 0.878 |
| without KL term | 100 | late | 3 | VAE head | RNA | 0.940 | 0.696 |
| without KL term | 100 | late | 42 | VAE head | miRNA | 0.920 | 0.622 |
| without KL term | 100 | late | 0 | VAE head | miRNA | 0.910 | 0.404 |
| without KL term | 100 | late | 1 | VAE head | miRNA | 0.920 | 0.650 |
| without KL term | 100 | late | 2 | VAE head | miRNA | 0.922 | 0.537 |
| without KL term | 100 | late | 3 | VAE head | miRNA | 0.917 | 0.501 |
| without decoder and KL term | 100 | late | 42 | LR (training set) | DNA | 0.913 | 0.824 |
| without decoder and KL term | 100 | late | 0 | LR (training set) | DNA | 0.927 | 0.818 |
| without decoder and KL term | 100 | late | 1 | LR (training set) | DNA | 0.931 | 0.810 |
| without decoder and KL term | 100 | late | 2 | LR (training set) | DNA | 0.929 | 0.792 |
| without decoder and KL term | 100 | late | 3 | LR (training set) | DNA | 0.927 | 0.806 |
| without decoder and KL term | 100 | late | 42 | LR (training set) | DNAm + RNA | 0.948 | 0.811 |
| without decoder and KL term | 100 | late | 0 | LR (training set) | DNAm + RNA | 0.944 | 0.830 |
| without decoder and KL term | 100 | late | 1 | LR (training set) | DNAm + RNA | 0.952 | 0.806 |
| without decoder and KL term | 100 | late | 2 | LR (training set) | DNAm + RNA | 0.948 | 0.919 |
| without decoder and KL term | 100 | late | 3 | LR (training set) | DNAm + RNA | 0.950 | 0.813 |
| without decoder and KL term | 100 | late | 42 | LR (training set) | DNAm + miRNA | 0.939 | 0.673 |
| without decoder and KL term | 100 | late | 0 | LR (training set) | DNAm + miRNA | 0.934 | 0.683 |
| without decoder and KL term | 100 | late | 1 | LR (training set) | DNAm + miRNA | 0.936 | 0.847 |
| without decoder and KL term | 100 | late | 2 | LR (training set) | DNAm + miRNA | 0.947 | 0.793 |
| without decoder and KL term | 100 | late | 3 | LR (training set) | DNAm + miRNA | 0.941 | 0.512 |
| without decoder and KL term | 100 | late | 42 | LR (training set) | RNA | 0.941 | 0.716 |
| without decoder and KL term | 100 | late | 0 | LR (training set) | RNA | 0.930 | 0.719 |
| without decoder and KL term | 100 | late | 1 | LR (training set) | RNA | 0.926 | 0.648 |
| without decoder and KL term | 100 | late | 2 | LR (training set) | RNA | 0.936 | 0.744 |
| without decoder and KL term | 100 | late | 3 | LR (training set) | RNA | 0.933 | 0.840 |
| without decoder and KL term | 100 | late | 42 | LR (training set) | RNA + miRNA | 0.948 | 0.450 |
| without decoder and KL term | 100 | late | 0 | LR (training set) | RNA + miRNA | 0.938 | 0.700 |
| without decoder and KL term | 100 | late | 1 | LR (training set) | RNA + miRNA | 0.944 | 0.734 |
| without decoder and KL term | 100 | late | 2 | LR (training set) | RNA + miRNA | 0.944 | 0.830 |
| without decoder and KL term | 100 | late | 3 | LR (training set) | RNA + miRNA | 0.944 | 0.592 |
| without decoder and KL term | 100 | late | 42 | LR (training set) | RNA + miRNA + DNAm | 0.951 | 0.603 |
| without decoder and KL term | 100 | late | 0 | LR (training set) | RNA + miRNA + DNAm | 0.954 | 0.857 |
| without decoder and KL term | 100 | late | 1 | LR (training set) | RNA + miRNA + DNAm | 0.950 | 0.816 |
| without decoder and KL term | 100 | late | 2 | LR (training set) | RNA + miRNA + DNAm | 0.956 | 0.903 |
| without decoder and KL term | 100 | late | 3 | LR (training set) | RNA + miRNA + DNAm | 0.950 | 0.669 |
| without decoder and KL term | 100 | late | 42 | LR (training set) | miRNA | 0.918 | 0.419 |
| without decoder and KL term | 100 | late | 0 | LR (training set) | miRNA | 0.911 | 0.406 |
| without decoder and KL term | 100 | late | 1 | LR (training set) | miRNA | 0.910 | 0.600 |
| without decoder and KL term | 100 | late | 2 | LR (training set) | miRNA | 0.914 | 0.366 |
| without decoder and KL term | 100 | late | 3 | LR (training set) | miRNA | 0.923 | 0.499 |
| without decoder and KL term | 100 | late | 42 | LR probability average | DNAm + RNA | 0.950 | 0.892 |
| without decoder and KL term | 100 | late | 0 | LR probability average | DNAm + RNA | 0.939 | 0.928 |
| without decoder and KL term | 100 | late | 1 | LR probability average | DNAm + RNA | 0.946 | 0.854 |
| without decoder and KL term | 100 | late | 2 | LR probability average | DNAm + RNA | 0.952 | 0.922 |
| without decoder and KL term | 100 | late | 3 | LR probability average | DNAm + RNA | 0.948 | 0.877 |
| without decoder and KL term | 100 | late | 42 | LR probability average | DNAm + miRNA | 0.940 | 0.762 |
| without decoder and KL term | 100 | late | 0 | LR probability average | DNAm + miRNA | 0.930 | 0.736 |
| without decoder and KL term | 100 | late | 1 | LR probability average | DNAm + miRNA | 0.945 | 0.830 |
| without decoder and KL term | 100 | late | 2 | LR probability average | DNAm + miRNA | 0.945 | 0.748 |
| without decoder and KL term | 100 | late | 3 | LR probability average | DNAm + miRNA | 0.947 | 0.854 |
| without decoder and KL term | 100 | late | 42 | LR probability average | RNA + miRNA | 0.946 | 0.631 |
| without decoder and KL term | 100 | late | 0 | LR probability average | RNA + miRNA | 0.932 | 0.683 |
| without decoder and KL term | 100 | late | 1 | LR probability average | RNA + miRNA | 0.940 | 0.786 |
| without decoder and KL term | 100 | late | 2 | LR probability average | RNA + miRNA | 0.942 | 0.777 |
| without decoder and KL term | 100 | late | 3 | LR probability average | RNA + miRNA | 0.945 | 0.838 |
| without decoder and KL term | 100 | late | 42 | LR probability average | RNA + miRNA + DNAm | 0.951 | 0.850 |
| without decoder and KL term | 100 | late | 0 | LR probability average | RNA + miRNA + DNAm | 0.947 | 0.921 |
| without decoder and KL term | 100 | late | 1 | LR probability average | RNA + miRNA + DNAm | 0.954 | 0.900 |
| without decoder and KL term | 100 | late | 2 | LR probability average | RNA + miRNA + DNAm | 0.957 | 0.921 |
| without decoder and KL term | 100 | late | 3 | LR probability average | RNA + miRNA + DNAm | 0.955 | 0.898 |
| without decoder and KL term | 100 | late | 42 | VAE head | DNA | 0.904 | 0.798 |
| without decoder and KL term | 100 | late | 0 | VAE head | DNA | 0.913 | 0.799 |
| without decoder and KL term | 100 | late | 1 | VAE head | DNA | 0.898 | 0.725 |
| without decoder and KL term | 100 | late | 2 | VAE head | DNA | 0.924 | 0.843 |
| without decoder and KL term | 100 | late | 3 | VAE head | DNA | 0.910 | 0.832 |
| without decoder and KL term | 100 | late | 42 | VAE head | RNA | 0.943 | 0.786 |
| without decoder and KL term | 100 | late | 0 | VAE head | RNA | 0.930 | 0.738 |
| without decoder and KL term | 100 | late | 1 | VAE head | RNA | 0.937 | 0.756 |
| without decoder and KL term | 100 | late | 2 | VAE head | RNA | 0.939 | 0.702 |
| without decoder and KL term | 100 | late | 3 | VAE head | RNA | 0.936 | 0.769 |
| without decoder and KL term | 100 | late | 42 | VAE head | miRNA | 0.915 | 0.554 |
| without decoder and KL term | 100 | late | 0 | VAE head | miRNA | 0.911 | 0.406 |
| without decoder and KL term | 100 | late | 1 | VAE head | miRNA | 0.911 | 0.645 |
| without decoder and KL term | 100 | late | 2 | VAE head | miRNA | 0.904 | 0.495 |
| without decoder and KL term | 100 | late | 3 | VAE head | miRNA | 0.925 | 0.528 |
| VAE | 100 | late | 42 | LR (training set) | DNA | 0.939 | 0.838 |
| VAE | 100 | late | 0 | LR (training set) | DNA | 0.934 | 0.841 |
| VAE | 100 | late | 1 | LR (training set) | DNA | 0.936 | 0.881 |
| VAE | 100 | late | 2 | LR (training set) | DNA | 0.937 | 0.851 |
| VAE | 100 | late | 3 | LR (training set) | DNA | 0.938 | 0.880 |
| VAE | 100 | late | 42 | LR (training set) | DNAm (shared CpG) | 0.932 | 0.873 |
| VAE | 100 | late | 0 | LR (training set) | DNAm (shared CpG) | 0.931 | 0.848 |
| VAE | 100 | late | 1 | LR (training set) | DNAm (shared CpG) | 0.932 | 0.880 |
| VAE | 100 | late | 2 | LR (training set) | DNAm (shared CpG) | 0.933 | 0.881 |
| VAE | 100 | late | 3 | LR (training set) | DNAm (shared CpG) | 0.927 | 0.878 |
| VAE | 100 | late | 42 | LR (training set) | DNAm + RNA | 0.951 | 0.941 |
| VAE | 100 | late | 0 | LR (training set) | DNAm + RNA | 0.951 | 0.940 |
| VAE | 100 | late | 1 | LR (training set) | DNAm + RNA | 0.956 | 0.941 |
| VAE | 100 | late | 2 | LR (training set) | DNAm + RNA | 0.953 | 0.947 |
| VAE | 100 | late | 3 | LR (training set) | DNAm + RNA | 0.954 | 0.940 |
| VAE | 100 | late | 42 | LR (training set) | DNAm + RNA (shared CpG) | 0.949 | 0.938 |
| VAE | 100 | late | 0 | LR (training set) | DNAm + RNA (shared CpG) | 0.952 | 0.938 |
| VAE | 100 | late | 1 | LR (training set) | DNAm + RNA (shared CpG) | 0.960 | 0.939 |
| VAE | 100 | late | 2 | LR (training set) | DNAm + RNA (shared CpG) | 0.959 | 0.936 |
| VAE | 100 | late | 3 | LR (training set) | DNAm + RNA (shared CpG) | 0.945 | 0.942 |
| VAE | 100 | late | 42 | LR (training set) | DNAm + miRNA | 0.943 | 0.914 |
| VAE | 100 | late | 0 | LR (training set) | DNAm + miRNA | 0.951 | 0.857 |
| VAE | 100 | late | 1 | LR (training set) | DNAm + miRNA | 0.946 | 0.929 |
| VAE | 100 | late | 2 | LR (training set) | DNAm + miRNA | 0.943 | 0.877 |
| VAE | 100 | late | 3 | LR (training set) | DNAm + miRNA | 0.942 | 0.900 |
| VAE | 100 | late | 42 | LR (training set) | DNAm + miRNA (shared CpG) | 0.944 | 0.912 |
| VAE | 100 | late | 0 | LR (training set) | DNAm + miRNA (shared CpG) | 0.952 | 0.848 |
| VAE | 100 | late | 1 | LR (training set) | DNAm + miRNA (shared CpG) | 0.947 | 0.922 |
| VAE | 100 | late | 2 | LR (training set) | DNAm + miRNA (shared CpG) | 0.949 | 0.874 |
| VAE | 100 | late | 3 | LR (training set) | DNAm + miRNA (shared CpG) | 0.948 | 0.905 |
| VAE | 100 | late | 42 | LR (training set) | RNA | 0.940 | 0.924 |
| VAE | 100 | late | 0 | LR (training set) | RNA | 0.944 | 0.787 |
| VAE | 100 | late | 1 | LR (training set) | RNA | 0.942 | 0.887 |
| VAE | 100 | late | 2 | LR (training set) | RNA | 0.940 | 0.830 |
| VAE | 100 | late | 3 | LR (training set) | RNA | 0.943 | 0.877 |
| VAE | 100 | late | 42 | LR (training set) | RNA + miRNA | 0.946 | 0.932 |
| VAE | 100 | late | 0 | LR (training set) | RNA + miRNA | 0.954 | 0.906 |
| VAE | 100 | late | 1 | LR (training set) | RNA + miRNA | 0.953 | 0.845 |
| VAE | 100 | late | 2 | LR (training set) | RNA + miRNA | 0.950 | 0.836 |
| VAE | 100 | late | 3 | LR (training set) | RNA + miRNA | 0.948 | 0.864 |
| VAE | 100 | late | 42 | LR (training set) | RNA + miRNA + DNAm | 0.954 | 0.961 |
| VAE | 100 | late | 0 | LR (training set) | RNA + miRNA + DNAm | 0.956 | 0.954 |
| VAE | 100 | late | 1 | LR (training set) | RNA + miRNA + DNAm | 0.955 | 0.958 |
| VAE | 100 | late | 2 | LR (training set) | RNA + miRNA + DNAm | 0.953 | 0.926 |
| VAE | 100 | late | 3 | LR (training set) | RNA + miRNA + DNAm | 0.949 | 0.938 |
| VAE | 100 | late | 42 | LR (training set) | RNA + miRNA + DNAm (shared CpG) | 0.952 | 0.954 |
| VAE | 100 | late | 0 | LR (training set) | RNA + miRNA + DNAm (shared CpG) | 0.957 | 0.941 |
| VAE | 100 | late | 1 | LR (training set) | RNA + miRNA + DNAm (shared CpG) | 0.960 | 0.955 |
| VAE | 100 | late | 2 | LR (training set) | RNA + miRNA + DNAm (shared CpG) | 0.950 | 0.920 |
| VAE | 100 | late | 3 | LR (training set) | RNA + miRNA + DNAm (shared CpG) | 0.952 | 0.939 |
| VAE | 100 | late | 42 | LR (training set) | miRNA | 0.923 | 0.802 |
| VAE | 100 | late | 0 | LR (training set) | miRNA | 0.934 | 0.649 |
| VAE | 100 | late | 1 | LR (training set) | miRNA | 0.933 | 0.697 |
| VAE | 100 | late | 2 | LR (training set) | miRNA | 0.927 | 0.609 |
| VAE | 100 | late | 3 | LR (training set) | miRNA | 0.927 | 0.723 |
| VAE | 100 | late | 42 | LR probability average | DNAm + RNA | 0.953 | 0.898 |
| VAE | 100 | late | 0 | LR probability average | DNAm + RNA | 0.954 | 0.883 |
| VAE | 100 | late | 1 | LR probability average | DNAm + RNA | 0.955 | 0.947 |
| VAE | 100 | late | 2 | LR probability average | DNAm + RNA | 0.953 | 0.932 |
| VAE | 100 | late | 3 | LR probability average | DNAm + RNA | 0.951 | 0.942 |
| VAE | 100 | late | 42 | LR probability average | DNAm + miRNA | 0.948 | 0.877 |
| VAE | 100 | late | 0 | LR probability average | DNAm + miRNA | 0.946 | 0.853 |
| VAE | 100 | late | 1 | LR probability average | DNAm + miRNA | 0.946 | 0.918 |
| VAE | 100 | late | 2 | LR probability average | DNAm + miRNA | 0.946 | 0.877 |
| VAE | 100 | late | 3 | LR probability average | DNAm + miRNA | 0.941 | 0.922 |
| VAE | 100 | late | 42 | LR probability average | RNA + miRNA | 0.946 | 0.925 |
| VAE | 100 | late | 0 | LR probability average | RNA + miRNA | 0.950 | 0.843 |
| VAE | 100 | late | 1 | LR probability average | RNA + miRNA | 0.953 | 0.889 |
| VAE | 100 | late | 2 | LR probability average | RNA + miRNA | 0.940 | 0.779 |
| VAE | 100 | late | 3 | LR probability average | RNA + miRNA | 0.946 | 0.854 |
| VAE | 100 | late | 42 | LR probability average | RNA + miRNA + DNAm | 0.954 | 0.940 |
| VAE | 100 | late | 0 | LR probability average | RNA + miRNA + DNAm | 0.956 | 0.939 |
| VAE | 100 | late | 1 | LR probability average | RNA + miRNA + DNAm | 0.957 | 0.955 |
| VAE | 100 | late | 2 | LR probability average | RNA + miRNA + DNAm | 0.954 | 0.928 |
| VAE | 100 | late | 3 | LR probability average | RNA + miRNA + DNAm | 0.947 | 0.952 |
| VAE | 100 | late | 42 | VAE head | DNA | 0.855 | 0.838 |
| VAE | 100 | late | 0 | VAE head | DNA | 0.908 | 0.818 |
| VAE | 100 | late | 1 | VAE head | DNA | 0.904 | 0.873 |
| VAE | 100 | late | 2 | VAE head | DNA | 0.903 | 0.690 |
| VAE | 100 | late | 3 | VAE head | DNA | 0.888 | 0.856 |
| VAE | 100 | late | 42 | VAE head | DNAm (shared CpG) | 0.819 | 0.714 |
| VAE | 100 | late | 0 | VAE head | DNAm (shared CpG) | 0.907 | 0.817 |
| VAE | 100 | late | 1 | VAE head | DNAm (shared CpG) | 0.904 | 0.904 |
| VAE | 100 | late | 2 | VAE head | DNAm (shared CpG) | 0.899 | 0.772 |
| VAE | 100 | late | 3 | VAE head | DNAm (shared CpG) | 0.842 | 0.884 |
| VAE | 100 | late | 42 | VAE head | RNA | 0.848 | 0.367 |
| VAE | 100 | late | 0 | VAE head | RNA | 0.919 | 0.591 |
| VAE | 100 | late | 1 | VAE head | RNA | 0.906 | 0.731 |
| VAE | 100 | late | 2 | VAE head | RNA | 0.927 | 0.645 |
| VAE | 100 | late | 3 | VAE head | RNA | 0.895 | 0.587 |
| VAE | 100 | late | 42 | VAE head | miRNA | 0.874 | 0.723 |
| VAE | 100 | late | 0 | VAE head | miRNA | 0.904 | 0.569 |
| VAE | 100 | late | 1 | VAE head | miRNA | 0.888 | 0.656 |
| VAE | 100 | late | 2 | VAE head | miRNA | 0.886 | 0.489 |
| VAE | 100 | late | 3 | VAE head | miRNA | 0.831 | 0.665 |
| without decoder | 100 | late | 42 | LR (training set) | DNA | 0.928 | 0.846 |
| without decoder | 100 | late | 0 | LR (training set) | DNA | 0.936 | 0.833 |
| without decoder | 100 | late | 1 | LR (training set) | DNA | 0.935 | 0.839 |
| without decoder | 100 | late | 2 | LR (training set) | DNA | 0.940 | 0.778 |
| without decoder | 100 | late | 3 | LR (training set) | DNA | 0.934 | 0.881 |
| without decoder | 100 | late | 42 | LR (training set) | DNAm + RNA | 0.952 | 0.884 |
| without decoder | 100 | late | 0 | LR (training set) | DNAm + RNA | 0.945 | 0.944 |
| without decoder | 100 | late | 1 | LR (training set) | DNAm + RNA | 0.956 | 0.943 |
| without decoder | 100 | late | 2 | LR (training set) | DNAm + RNA | 0.956 | 0.862 |
| without decoder | 100 | late | 3 | LR (training set) | DNAm + RNA | 0.945 | 0.949 |
| without decoder | 100 | late | 42 | LR (training set) | DNAm + miRNA | 0.937 | 0.851 |
| without decoder | 100 | late | 0 | LR (training set) | DNAm + miRNA | 0.946 | 0.868 |
| without decoder | 100 | late | 1 | LR (training set) | DNAm + miRNA | 0.947 | 0.837 |
| without decoder | 100 | late | 2 | LR (training set) | DNAm + miRNA | 0.944 | 0.819 |
| without decoder | 100 | late | 3 | LR (training set) | DNAm + miRNA | 0.945 | 0.889 |
| without decoder | 100 | late | 42 | LR (training set) | RNA | 0.939 | 0.860 |
| without decoder | 100 | late | 0 | LR (training set) | RNA | 0.933 | 0.863 |
| without decoder | 100 | late | 1 | LR (training set) | RNA | 0.942 | 0.875 |
| without decoder | 100 | late | 2 | LR (training set) | RNA | 0.940 | 0.743 |
| without decoder | 100 | late | 3 | LR (training set) | RNA | 0.940 | 0.885 |
| without decoder | 100 | late | 42 | LR (training set) | RNA + miRNA | 0.948 | 0.861 |
| without decoder | 100 | late | 0 | LR (training set) | RNA + miRNA | 0.942 | 0.849 |
| without decoder | 100 | late | 1 | LR (training set) | RNA + miRNA | 0.949 | 0.897 |
| without decoder | 100 | late | 2 | LR (training set) | RNA + miRNA | 0.947 | 0.761 |
| without decoder | 100 | late | 3 | LR (training set) | RNA + miRNA | 0.948 | 0.899 |
| without decoder | 100 | late | 42 | LR (training set) | RNA + miRNA + DNAm | 0.956 | 0.916 |
| without decoder | 100 | late | 0 | LR (training set) | RNA + miRNA + DNAm | 0.949 | 0.924 |
| without decoder | 100 | late | 1 | LR (training set) | RNA + miRNA + DNAm | 0.957 | 0.944 |
| without decoder | 100 | late | 2 | LR (training set) | RNA + miRNA + DNAm | 0.957 | 0.854 |
| without decoder | 100 | late | 3 | LR (training set) | RNA + miRNA + DNAm | 0.953 | 0.943 |
| without decoder | 100 | late | 42 | LR (training set) | miRNA | 0.932 | 0.624 |
| without decoder | 100 | late | 0 | LR (training set) | miRNA | 0.927 | 0.705 |
| without decoder | 100 | late | 1 | LR (training set) | miRNA | 0.935 | 0.593 |
| without decoder | 100 | late | 2 | LR (training set) | miRNA | 0.922 | 0.582 |
| without decoder | 100 | late | 3 | LR (training set) | miRNA | 0.933 | 0.713 |
| without decoder | 100 | late | 42 | LR probability average | DNAm + RNA | 0.945 | 0.930 |
| without decoder | 100 | late | 0 | LR probability average | DNAm + RNA | 0.945 | 0.942 |
| without decoder | 100 | late | 1 | LR probability average | DNAm + RNA | 0.952 | 0.951 |
| without decoder | 100 | late | 2 | LR probability average | DNAm + RNA | 0.949 | 0.915 |
| without decoder | 100 | late | 3 | LR probability average | DNAm + RNA | 0.946 | 0.950 |
| without decoder | 100 | late | 42 | LR probability average | DNAm + miRNA | 0.938 | 0.847 |
| without decoder | 100 | late | 0 | LR probability average | DNAm + miRNA | 0.944 | 0.870 |
| without decoder | 100 | late | 1 | LR probability average | DNAm + miRNA | 0.945 | 0.834 |
| without decoder | 100 | late | 2 | LR probability average | DNAm + miRNA | 0.944 | 0.798 |
| without decoder | 100 | late | 3 | LR probability average | DNAm + miRNA | 0.945 | 0.906 |
| without decoder | 100 | late | 42 | LR probability average | RNA + miRNA | 0.947 | 0.861 |
| without decoder | 100 | late | 0 | LR probability average | RNA + miRNA | 0.939 | 0.918 |
| without decoder | 100 | late | 1 | LR probability average | RNA + miRNA | 0.948 | 0.883 |
| without decoder | 100 | late | 2 | LR probability average | RNA + miRNA | 0.941 | 0.708 |
| without decoder | 100 | late | 3 | LR probability average | RNA + miRNA | 0.948 | 0.885 |
| without decoder | 100 | late | 42 | LR probability average | RNA + miRNA + DNAm | 0.954 | 0.927 |
| without decoder | 100 | late | 0 | LR probability average | RNA + miRNA + DNAm | 0.952 | 0.949 |
| without decoder | 100 | late | 1 | LR probability average | RNA + miRNA + DNAm | 0.959 | 0.943 |
| without decoder | 100 | late | 2 | LR probability average | RNA + miRNA + DNAm | 0.954 | 0.885 |
| without decoder | 100 | late | 3 | LR probability average | RNA + miRNA + DNAm | 0.955 | 0.957 |
| without decoder | 100 | late | 42 | VAE head | DNA | 0.850 | 0.863 |
| without decoder | 100 | late | 0 | VAE head | DNA | 0.919 | 0.751 |
| without decoder | 100 | late | 1 | VAE head | DNA | 0.894 | 0.856 |
| without decoder | 100 | late | 2 | VAE head | DNA | 0.899 | 0.630 |
| without decoder | 100 | late | 3 | VAE head | DNA | 0.861 | 0.842 |
| without decoder | 100 | late | 42 | VAE head | RNA | 0.914 | 0.568 |
| without decoder | 100 | late | 0 | VAE head | RNA | 0.922 | 0.602 |
| without decoder | 100 | late | 1 | VAE head | RNA | 0.930 | 0.661 |
| without decoder | 100 | late | 2 | VAE head | RNA | 0.899 | 0.508 |
| without decoder | 100 | late | 3 | VAE head | RNA | 0.901 | 0.564 |
| without decoder | 100 | late | 42 | VAE head | miRNA | 0.862 | 0.585 |
| without decoder | 100 | late | 0 | VAE head | miRNA | 0.908 | 0.589 |
| without decoder | 100 | late | 1 | VAE head | miRNA | 0.896 | 0.506 |
| without decoder | 100 | late | 2 | VAE head | miRNA | 0.897 | 0.453 |
| without decoder | 100 | late | 3 | VAE head | miRNA | 0.872 | 0.612 |

**Table S64.** Per-miRNA offset in every re-trained model (Keras). The offset was estimated on a random half of the CPTAC-3 tumors of each type (labels used only to stratify the halves) and applied to the other half; mean ± SD over five repetitions per run, Logistic Regression trained on the training set.

| Split | Split no. | Seed | Adjustment | LR miRNA | LR RNA + miRNA | LR RNA + miRNA + DNAm | LR triple, probability average |
| --- | --- | --- | --- | --- | --- | --- | --- |
| original | 0 | 0 | none | 0.645 ± 0.013 | 0.903 ± 0.007 | 0.950 ± 0.003 | 0.934 ± 0.004 |
| original | 0 | 0 | per-miRNA median offset | 0.912 ± 0.008 | 0.924 ± 0.009 | 0.956 ± 0.004 | 0.954 ± 0.005 |
| original | 0 | 1 | none | 0.691 ± 0.016 | 0.841 ± 0.009 | 0.953 ± 0.005 | 0.954 ± 0.004 |
| original | 0 | 1 | per-miRNA median offset | 0.931 ± 0.007 | 0.954 ± 0.005 | 0.964 ± 0.003 | 0.962 ± 0.004 |
| original | 0 | 2 | none | 0.598 ± 0.013 | 0.825 ± 0.011 | 0.922 ± 0.004 | 0.924 ± 0.003 |
| original | 0 | 2 | per-miRNA median offset | 0.907 ± 0.011 | 0.939 ± 0.007 | 0.962 ± 0.003 | 0.957 ± 0.003 |
| original | 0 | 3 | none | 0.717 ± 0.020 | 0.862 ± 0.010 | 0.937 ± 0.003 | 0.951 ± 0.004 |
| original | 0 | 3 | per-miRNA median offset | 0.925 ± 0.003 | 0.940 ± 0.004 | 0.950 ± 0.006 | 0.962 ± 0.003 |
| original | 0 | 4 | none | 0.653 ± 0.011 | 0.912 ± 0.008 | 0.963 ± 0.001 | 0.964 ± 0.003 |
| original | 0 | 4 | per-miRNA median offset | 0.928 ± 0.004 | 0.963 ± 0.006 | 0.966 ± 0.003 | 0.966 ± 0.004 |
| original | 0 | 5 | none | 0.717 ± 0.016 | 0.721 ± 0.012 | 0.900 ± 0.007 | 0.924 ± 0.006 |
| original | 0 | 5 | per-miRNA median offset | 0.919 ± 0.008 | 0.939 ± 0.006 | 0.939 ± 0.006 | 0.951 ± 0.004 |
| original | 0 | 6 | none | 0.520 ± 0.010 | 0.807 ± 0.015 | 0.908 ± 0.005 | 0.932 ± 0.007 |
| original | 0 | 6 | per-miRNA median offset | 0.912 ± 0.005 | 0.939 ± 0.003 | 0.951 ± 0.003 | 0.955 ± 0.005 |
| original | 0 | 7 | none | 0.669 ± 0.018 | 0.904 ± 0.010 | 0.943 ± 0.004 | 0.931 ± 0.001 |
| original | 0 | 7 | per-miRNA median offset | 0.915 ± 0.009 | 0.928 ± 0.008 | 0.950 ± 0.003 | 0.950 ± 0.002 |
| original | 0 | 8 | none | 0.611 ± 0.011 | 0.860 ± 0.005 | 0.941 ± 0.003 | 0.935 ± 0.004 |
| original | 0 | 8 | per-miRNA median offset | 0.922 ± 0.008 | 0.925 ± 0.006 | 0.957 ± 0.004 | 0.957 ± 0.005 |
| original | 0 | 42 | none | 0.804 ± 0.011 | 0.929 ± 0.007 | 0.960 ± 0.006 | 0.936 ± 0.004 |
| original | 0 | 42 | per-miRNA median offset | 0.931 ± 0.011 | 0.954 ± 0.006 | 0.961 ± 0.003 | 0.951 ± 0.004 |
| patient | 0 | 0 | none | 0.555 ± 0.008 | 0.817 ± 0.012 | 0.948 ± 0.005 | 0.950 ± 0.005 |
| patient | 0 | 0 | per-miRNA median offset | 0.925 ± 0.012 | 0.950 ± 0.010 | 0.955 ± 0.004 | 0.958 ± 0.003 |
| patient | 1 | 0 | none | 0.496 ± 0.004 | 0.831 ± 0.011 | 0.932 ± 0.006 | 0.922 ± 0.003 |
| patient | 1 | 0 | per-miRNA median offset | 0.922 ± 0.010 | 0.957 ± 0.006 | 0.947 ± 0.003 | 0.963 ± 0.003 |
| patient | 2 | 0 | none | 0.623 ± 0.011 | 0.900 ± 0.011 | 0.931 ± 0.005 | 0.941 ± 0.005 |
| patient | 2 | 0 | per-miRNA median offset | 0.914 ± 0.007 | 0.944 ± 0.008 | 0.960 ± 0.003 | 0.950 ± 0.004 |
| patient | 3 | 0 | none | 0.503 ± 0.014 | 0.857 ± 0.011 | 0.919 ± 0.008 | 0.897 ± 0.006 |
| patient | 3 | 0 | per-miRNA median offset | 0.923 ± 0.007 | 0.950 ± 0.007 | 0.947 ± 0.004 | 0.955 ± 0.004 |
| patient | 4 | 0 | none | 0.441 ± 0.007 | 0.684 ± 0.006 | 0.895 ± 0.010 | 0.889 ± 0.007 |
| patient | 4 | 0 | per-miRNA median offset | 0.924 ± 0.011 | 0.881 ± 0.013 | 0.945 ± 0.005 | 0.952 ± 0.006 |
| tss | 0 | 0 | none | 0.572 ± 0.012 | 0.751 ± 0.014 | 0.900 ± 0.006 | 0.909 ± 0.007 |
| tss | 0 | 0 | per-miRNA median offset | 0.904 ± 0.008 | 0.880 ± 0.009 | 0.934 ± 0.004 | 0.943 ± 0.004 |
| tss | 1 | 0 | none | 0.506 ± 0.007 | 0.756 ± 0.013 | 0.929 ± 0.008 | 0.930 ± 0.006 |
| tss | 1 | 0 | per-miRNA median offset | 0.919 ± 0.007 | 0.916 ± 0.006 | 0.950 ± 0.005 | 0.945 ± 0.005 |
| tss | 2 | 0 | none | 0.413 ± 0.012 | 0.817 ± 0.010 | 0.937 ± 0.003 | 0.932 ± 0.004 |
| tss | 2 | 0 | per-miRNA median offset | 0.912 ± 0.009 | 0.948 ± 0.006 | 0.943 ± 0.003 | 0.958 ± 0.003 |
| tss | 3 | 0 | none | 0.632 ± 0.008 | 0.843 ± 0.012 | 0.850 ± 0.008 | 0.859 ± 0.007 |
| tss | 3 | 0 | per-miRNA median offset | 0.927 ± 0.007 | 0.950 ± 0.010 | 0.927 ± 0.006 | 0.945 ± 0.006 |
| tss | 4 | 0 | none | 0.575 ± 0.010 | 0.835 ± 0.016 | 0.899 ± 0.004 | 0.918 ± 0.001 |
| tss | 4 | 0 | per-miRNA median offset | 0.904 ± 0.007 | 0.917 ± 0.007 | 0.945 ± 0.001 | 0.937 ± 0.003 |

**Table S65.** Label-free adjustments of the miRNA layer under different calibration sets (saved models; Methods, “Probability fusion and exploratory cohort-level adjustment”). Calibration tumors were drawn from CPTAC-3 without their labels; the adjusted models were scored on the remaining tumors (for left-out types, on the tumors of the left-out type only, as recall). Mean and SD over the repetitions of each design (random draws: 20 for up to 100 tumors, 10 for 200 and 400; single types: 10 per type; two types: 3 per pair; dominant type: 5 per type; left-out type: 5 per type).

| Design | Composition | Adjustment | LR miRNA | LR RNA + miRNA | LR RNA + miRNA + DNAm | LR triple, probability average | miRNA head | recall LR miRNA | recall LR triple |
| --- | --- | --- | --- | --- | --- | --- | --- | --- | --- |
| left-out type (calibrated on the other six) | KIRC | CORAL (Ledoit-Wolf) | - | - | - | - | - | 0.933 ± 0.014 | 0.953 ± 0.005 |
| left-out type (calibrated on the other six) | KIRC | abundance-smoothed offset | - | - | - | - | - | 0.885 ± 0.002 | 0.922 ± 0.000 |
| left-out type (calibrated on the other six) | KIRC | none | - | - | - | - | - | 0.918 ± 0.000 | 0.922 ± 0.000 |
| left-out type (calibrated on the other six) | KIRC | per-miRNA median offset | - | - | - | - | - | 0.846 ± 0.004 | 0.890 ± 0.000 |
| left-out type (calibrated on the other six) | KIRC | per-sample quantile mapping (no calibration set) | - | - | - | - | - | 0.904 ± 0.000 | 0.927 ± 0.000 |
| left-out type (calibrated on the other six) | LUAD | CORAL (Ledoit-Wolf) | - | - | - | - | - | 0.728 ± 0.053 | 0.951 ± 0.010 |
| left-out type (calibrated on the other six) | LUAD | abundance-smoothed offset | - | - | - | - | - | 0.966 ± 0.000 | 0.972 ± 0.000 |
| left-out type (calibrated on the other six) | LUAD | none | - | - | - | - | - | 0.972 ± 0.000 | 0.960 ± 0.000 |
| left-out type (calibrated on the other six) | LUAD | per-miRNA median offset | - | - | - | - | - | 0.972 ± 0.000 | 0.962 ± 0.003 |
| left-out type (calibrated on the other six) | LUAD | per-sample quantile mapping (no calibration set) | - | - | - | - | - | 0.983 ± 0.000 | 0.972 ± 0.000 |
| left-out type (calibrated on the other six) | LUSC | CORAL (Ledoit-Wolf) | - | - | - | - | - | 0.393 ± 0.070 | 0.892 ± 0.017 |
| left-out type (calibrated on the other six) | LUSC | abundance-smoothed offset | - | - | - | - | - | 0.056 ± 0.008 | 0.921 ± 0.000 |
| left-out type (calibrated on the other six) | LUSC | none | - | - | - | - | - | 0.146 ± 0.000 | 0.955 ± 0.000 |
| left-out type (calibrated on the other six) | LUSC | per-miRNA median offset | - | - | - | - | - | 0.798 ± 0.000 | 0.955 ± 0.000 |
| left-out type (calibrated on the other six) | LUSC | per-sample quantile mapping (no calibration set) | - | - | - | - | - | 0.011 ± 0.000 | 0.921 ± 0.000 |
| left-out type (calibrated on the other six) | PAAD | CORAL (Ledoit-Wolf) | - | - | - | - | - | 0.422 ± 0.024 | 0.935 ± 0.006 |
| left-out type (calibrated on the other six) | PAAD | abundance-smoothed offset | - | - | - | - | - | 0.412 ± 0.000 | 0.800 ± 0.000 |
| left-out type (calibrated on the other six) | PAAD | none | - | - | - | - | - | 0.300 ± 0.000 | 0.800 ± 0.000 |
| left-out type (calibrated on the other six) | PAAD | per-miRNA median offset | - | - | - | - | - | 0.857 ± 0.007 | 0.860 ± 0.014 |
| left-out type (calibrated on the other six) | PAAD | per-sample quantile mapping (no calibration set) | - | - | - | - | - | 0.525 ± 0.000 | 0.800 ± 0.000 |
| left-out type (calibrated on the other six) | SKCM | CORAL (Ledoit-Wolf) | - | - | - | - | - | 0.949 ± 0.008 | 0.986 ± 0.000 |
| left-out type (calibrated on the other six) | SKCM | abundance-smoothed offset | - | - | - | - | - | 0.891 ± 0.008 | 0.971 ± 0.000 |
| left-out type (calibrated on the other six) | SKCM | none | - | - | - | - | - | 0.914 ± 0.000 | 0.971 ± 0.000 |
| left-out type (calibrated on the other six) | SKCM | per-miRNA median offset | - | - | - | - | - | 0.909 ± 0.008 | 0.971 ± 0.000 |
| left-out type (calibrated on the other six) | SKCM | per-sample quantile mapping (no calibration set) | - | - | - | - | - | 0.843 ± 0.000 | 0.971 ± 0.000 |
| left-out type (calibrated on the other six) | STAD | CORAL (Ledoit-Wolf) | - | - | - | - | - | 0.431 ± 0.039 | 0.793 ± 0.015 |
| left-out type (calibrated on the other six) | STAD | abundance-smoothed offset | - | - | - | - | - | 0.084 ± 0.008 | 0.629 ± 0.000 |
| left-out type (calibrated on the other six) | STAD | none | - | - | - | - | - | 0.193 ± 0.000 | 0.643 ± 0.000 |
| left-out type (calibrated on the other six) | STAD | per-miRNA median offset | - | - | - | - | - | 0.957 ± 0.000 | 0.980 ± 0.003 |
| left-out type (calibrated on the other six) | STAD | per-sample quantile mapping (no calibration set) | - | - | - | - | - | 0.064 ± 0.000 | 0.607 ± 0.000 |
| left-out type (calibrated on the other six) | UCEC | CORAL (Ledoit-Wolf) | - | - | - | - | - | 0.908 ± 0.015 | 0.979 ± 0.005 |
| left-out type (calibrated on the other six) | UCEC | abundance-smoothed offset | - | - | - | - | - | 0.933 ± 0.003 | 0.972 ± 0.000 |
| left-out type (calibrated on the other six) | UCEC | none | - | - | - | - | - | 0.931 ± 0.000 | 0.972 ± 0.000 |
| left-out type (calibrated on the other six) | UCEC | per-miRNA median offset | - | - | - | - | - | 0.962 ± 0.002 | 0.972 ± 0.000 |
| left-out type (calibrated on the other six) | UCEC | per-sample quantile mapping (no calibration set) | - | - | - | - | - | 0.922 ± 0.000 | 0.968 ± 0.000 |
| one dominant type (80%) | 80% KIRC | CORAL (Ledoit-Wolf) | 0.518 ± 0.045 | 0.816 ± 0.036 | 0.911 ± 0.019 | 0.924 ± 0.011 | 0.502 ± 0.044 | - | - |
| one dominant type (80%) | 80% KIRC | abundance-smoothed offset | 0.676 ± 0.003 | 0.811 ± 0.002 | 0.924 ± 0.002 | 0.940 ± 0.002 | 0.577 ± 0.002 | - | - |
| one dominant type (80%) | 80% KIRC | none | 0.690 ± 0.003 | 0.811 ± 0.002 | 0.924 ± 0.002 | 0.942 ± 0.002 | 0.594 ± 0.003 | - | - |
| one dominant type (80%) | 80% KIRC | per-miRNA median offset | 0.756 ± 0.014 | 0.930 ± 0.007 | 0.952 ± 0.002 | 0.954 ± 0.003 | 0.539 ± 0.011 | - | - |
| one dominant type (80%) | 80% KIRC | per-sample quantile mapping (no calibration set) | 0.653 ± 0.001 | 0.803 ± 0.002 | 0.921 ± 0.002 | 0.942 ± 0.002 | 0.558 ± 0.001 | - | - |
| one dominant type (80%) | 80% LUAD | CORAL (Ledoit-Wolf) | 0.477 ± 0.039 | 0.806 ± 0.014 | 0.899 ± 0.005 | 0.909 ± 0.003 | 0.431 ± 0.035 | - | - |
| one dominant type (80%) | 80% LUAD | abundance-smoothed offset | 0.661 ± 0.006 | 0.804 ± 0.004 | 0.921 ± 0.002 | 0.941 ± 0.001 | 0.580 ± 0.003 | - | - |
| one dominant type (80%) | 80% LUAD | none | 0.687 ± 0.002 | 0.812 ± 0.001 | 0.924 ± 0.003 | 0.940 ± 0.001 | 0.591 ± 0.003 | - | - |
| one dominant type (80%) | 80% LUAD | per-miRNA median offset | 0.832 ± 0.010 | 0.951 ± 0.003 | 0.949 ± 0.007 | 0.947 ± 0.003 | 0.647 ± 0.006 | - | - |
| one dominant type (80%) | 80% LUAD | per-sample quantile mapping (no calibration set) | 0.647 ± 0.001 | 0.806 ± 0.002 | 0.918 ± 0.002 | 0.940 ± 0.002 | 0.551 ± 0.002 | - | - |
| one dominant type (80%) | 80% LUSC | CORAL (Ledoit-Wolf) | 0.550 ± 0.038 | 0.850 ± 0.014 | 0.918 ± 0.010 | 0.919 ± 0.005 | 0.533 ± 0.030 | - | - |
| one dominant type (80%) | 80% LUSC | abundance-smoothed offset | 0.654 ± 0.008 | 0.793 ± 0.001 | 0.915 ± 0.003 | 0.939 ± 0.003 | 0.592 ± 0.002 | - | - |
| one dominant type (80%) | 80% LUSC | none | 0.695 ± 0.007 | 0.812 ± 0.002 | 0.920 ± 0.002 | 0.939 ± 0.003 | 0.601 ± 0.004 | - | - |
| one dominant type (80%) | 80% LUSC | per-miRNA median offset | 0.833 ± 0.008 | 0.950 ± 0.002 | 0.947 ± 0.003 | 0.953 ± 0.004 | 0.698 ± 0.009 | - | - |
| one dominant type (80%) | 80% LUSC | per-sample quantile mapping (no calibration set) | 0.657 ± 0.004 | 0.802 ± 0.003 | 0.918 ± 0.004 | 0.940 ± 0.003 | 0.564 ± 0.001 | - | - |
| one dominant type (80%) | 80% PAAD | CORAL (Ledoit-Wolf) | 0.487 ± 0.062 | 0.763 ± 0.037 | 0.908 ± 0.011 | 0.912 ± 0.007 | 0.484 ± 0.056 | - | - |
| one dominant type (80%) | 80% PAAD | abundance-smoothed offset | 0.672 ± 0.009 | 0.807 ± 0.008 | 0.925 ± 0.005 | 0.943 ± 0.004 | 0.572 ± 0.004 | - | - |
| one dominant type (80%) | 80% PAAD | none | 0.695 ± 0.012 | 0.817 ± 0.010 | 0.926 ± 0.004 | 0.944 ± 0.005 | 0.592 ± 0.004 | - | - |
| one dominant type (80%) | 80% PAAD | per-miRNA median offset | 0.792 ± 0.009 | 0.857 ± 0.008 | 0.944 ± 0.005 | 0.944 ± 0.005 | 0.551 ± 0.026 | - | - |
| one dominant type (80%) | 80% PAAD | per-sample quantile mapping (no calibration set) | 0.653 ± 0.006 | 0.805 ± 0.013 | 0.922 ± 0.005 | 0.943 ± 0.003 | 0.547 ± 0.002 | - | - |
| one dominant type (80%) | 80% SKCM | CORAL (Ledoit-Wolf) | 0.563 ± 0.046 | 0.794 ± 0.018 | 0.915 ± 0.007 | 0.933 ± 0.007 | 0.495 ± 0.050 | - | - |
| one dominant type (80%) | 80% SKCM | abundance-smoothed offset | 0.654 ± 0.001 | 0.793 ± 0.003 | 0.920 ± 0.002 | 0.940 ± 0.001 | 0.572 ± 0.004 | - | - |
| one dominant type (80%) | 80% SKCM | none | 0.690 ± 0.003 | 0.810 ± 0.001 | 0.924 ± 0.001 | 0.941 ± 0.001 | 0.595 ± 0.007 | - | - |
| one dominant type (80%) | 80% SKCM | per-miRNA median offset | 0.778 ± 0.024 | 0.919 ± 0.008 | 0.960 ± 0.001 | 0.963 ± 0.003 | 0.575 ± 0.013 | - | - |
| one dominant type (80%) | 80% SKCM | per-sample quantile mapping (no calibration set) | 0.654 ± 0.002 | 0.803 ± 0.001 | 0.919 ± 0.001 | 0.941 ± 0.001 | 0.553 ± 0.012 | - | - |
| one dominant type (80%) | 80% STAD | CORAL (Ledoit-Wolf) | 0.496 ± 0.027 | 0.808 ± 0.021 | 0.916 ± 0.007 | 0.916 ± 0.004 | 0.507 ± 0.051 | - | - |
| one dominant type (80%) | 80% STAD | abundance-smoothed offset | 0.652 ± 0.007 | 0.790 ± 0.009 | 0.916 ± 0.004 | 0.940 ± 0.003 | 0.587 ± 0.003 | - | - |
| one dominant type (80%) | 80% STAD | none | 0.690 ± 0.008 | 0.809 ± 0.006 | 0.923 ± 0.003 | 0.941 ± 0.003 | 0.595 ± 0.006 | - | - |
| one dominant type (80%) | 80% STAD | per-miRNA median offset | 0.722 ± 0.007 | 0.849 ± 0.018 | 0.935 ± 0.002 | 0.937 ± 0.002 | 0.634 ± 0.005 | - | - |
| one dominant type (80%) | 80% STAD | per-sample quantile mapping (no calibration set) | 0.654 ± 0.003 | 0.800 ± 0.008 | 0.919 ± 0.004 | 0.941 ± 0.002 | 0.562 ± 0.001 | - | - |
| one dominant type (80%) | 80% UCEC | CORAL (Ledoit-Wolf) | 0.509 ± 0.037 | 0.827 ± 0.022 | 0.906 ± 0.016 | 0.919 ± 0.013 | 0.514 ± 0.026 | - | - |
| one dominant type (80%) | 80% UCEC | abundance-smoothed offset | 0.663 ± 0.005 | 0.800 ± 0.003 | 0.923 ± 0.002 | 0.943 ± 0.002 | 0.565 ± 0.006 | - | - |
| one dominant type (80%) | 80% UCEC | none | 0.694 ± 0.003 | 0.812 ± 0.001 | 0.925 ± 0.001 | 0.943 ± 0.002 | 0.587 ± 0.001 | - | - |
| one dominant type (80%) | 80% UCEC | per-miRNA median offset | 0.898 ± 0.007 | 0.961 ± 0.002 | 0.956 ± 0.002 | 0.963 ± 0.004 | 0.861 ± 0.004 | - | - |
| one dominant type (80%) | 80% UCEC | per-sample quantile mapping (no calibration set) | 0.655 ± 0.002 | 0.805 ± 0.001 | 0.922 ± 0.002 | 0.943 ± 0.002 | 0.549 ± 0.003 | - | - |
| random calibration set, n = 10 | as cohort | CORAL (Ledoit-Wolf) | 0.493 ± 0.067 | 0.786 ± 0.038 | 0.899 ± 0.021 | 0.916 ± 0.014 | 0.477 ± 0.057 | - | - |
| random calibration set, n = 10 | as cohort | abundance-smoothed offset | 0.661 ± 0.006 | 0.800 ± 0.005 | 0.922 ± 0.002 | 0.942 ± 0.001 | 0.581 ± 0.005 | - | - |
| random calibration set, n = 10 | as cohort | none | 0.692 ± 0.001 | 0.812 ± 0.001 | 0.925 ± 0.001 | 0.942 ± 0.001 | 0.595 ± 0.002 | - | - |
| random calibration set, n = 10 | as cohort | per-miRNA median offset | 0.902 ± 0.020 | 0.949 ± 0.008 | 0.952 ± 0.003 | 0.958 ± 0.003 | 0.756 ± 0.083 | - | - |
| random calibration set, n = 10 | as cohort | per-sample quantile mapping (no calibration set) | 0.653 ± 0.001 | 0.805 ± 0.001 | 0.921 ± 0.001 | 0.942 ± 0.001 | 0.557 ± 0.001 | - | - |
| random calibration set, n = 100 | as cohort | CORAL (Ledoit-Wolf) | 0.408 ± 0.037 | 0.798 ± 0.020 | 0.909 ± 0.006 | 0.912 ± 0.006 | 0.349 ± 0.044 | - | - |
| random calibration set, n = 100 | as cohort | abundance-smoothed offset | 0.656 ± 0.006 | 0.800 ± 0.003 | 0.922 ± 0.003 | 0.942 ± 0.002 | 0.582 ± 0.006 | - | - |
| random calibration set, n = 100 | as cohort | none | 0.692 ± 0.004 | 0.812 ± 0.003 | 0.925 ± 0.003 | 0.942 ± 0.002 | 0.595 ± 0.006 | - | - |
| random calibration set, n = 100 | as cohort | per-miRNA median offset | 0.923 ± 0.004 | 0.955 ± 0.003 | 0.953 ± 0.003 | 0.962 ± 0.003 | 0.817 ± 0.021 | - | - |
| random calibration set, n = 100 | as cohort | per-sample quantile mapping (no calibration set) | 0.653 ± 0.003 | 0.804 ± 0.003 | 0.921 ± 0.003 | 0.942 ± 0.002 | 0.558 ± 0.005 | - | - |
| random calibration set, n = 200 | as cohort | CORAL (Ledoit-Wolf) | 0.406 ± 0.034 | 0.808 ± 0.019 | 0.912 ± 0.008 | 0.909 ± 0.008 | 0.329 ± 0.021 | - | - |
| random calibration set, n = 200 | as cohort | abundance-smoothed offset | 0.656 ± 0.007 | 0.805 ± 0.002 | 0.922 ± 0.002 | 0.943 ± 0.004 | 0.585 ± 0.006 | - | - |
| random calibration set, n = 200 | as cohort | none | 0.691 ± 0.008 | 0.817 ± 0.003 | 0.924 ± 0.003 | 0.942 ± 0.005 | 0.597 ± 0.004 | - | - |
| random calibration set, n = 200 | as cohort | per-miRNA median offset | 0.925 ± 0.005 | 0.957 ± 0.004 | 0.952 ± 0.004 | 0.963 ± 0.004 | 0.830 ± 0.008 | - | - |
| random calibration set, n = 200 | as cohort | per-sample quantile mapping (no calibration set) | 0.654 ± 0.006 | 0.808 ± 0.004 | 0.921 ± 0.003 | 0.943 ± 0.003 | 0.559 ± 0.005 | - | - |
| random calibration set, n = 25 | as cohort | CORAL (Ledoit-Wolf) | 0.495 ± 0.050 | 0.809 ± 0.028 | 0.908 ± 0.014 | 0.919 ± 0.008 | 0.466 ± 0.050 | - | - |
| random calibration set, n = 25 | as cohort | abundance-smoothed offset | 0.659 ± 0.007 | 0.801 ± 0.003 | 0.922 ± 0.001 | 0.942 ± 0.002 | 0.582 ± 0.003 | - | - |
| random calibration set, n = 25 | as cohort | none | 0.691 ± 0.002 | 0.813 ± 0.002 | 0.925 ± 0.001 | 0.942 ± 0.001 | 0.595 ± 0.002 | - | - |
| random calibration set, n = 25 | as cohort | per-miRNA median offset | 0.916 ± 0.009 | 0.954 ± 0.005 | 0.952 ± 0.003 | 0.961 ± 0.004 | 0.796 ± 0.038 | - | - |
| random calibration set, n = 25 | as cohort | per-sample quantile mapping (no calibration set) | 0.653 ± 0.001 | 0.805 ± 0.002 | 0.921 ± 0.001 | 0.942 ± 0.001 | 0.557 ± 0.002 | - | - |
| random calibration set, n = 400 | as cohort | CORAL (Ledoit-Wolf) | 0.398 ± 0.041 | 0.793 ± 0.019 | 0.909 ± 0.012 | 0.906 ± 0.009 | 0.302 ± 0.036 | - | - |
| random calibration set, n = 400 | as cohort | abundance-smoothed offset | 0.656 ± 0.006 | 0.798 ± 0.012 | 0.921 ± 0.007 | 0.944 ± 0.006 | 0.583 ± 0.008 | - | - |
| random calibration set, n = 400 | as cohort | none | 0.697 ± 0.012 | 0.810 ± 0.013 | 0.923 ± 0.007 | 0.944 ± 0.006 | 0.597 ± 0.007 | - | - |
| random calibration set, n = 400 | as cohort | per-miRNA median offset | 0.922 ± 0.010 | 0.958 ± 0.007 | 0.951 ± 0.006 | 0.963 ± 0.005 | 0.821 ± 0.013 | - | - |
| random calibration set, n = 400 | as cohort | per-sample quantile mapping (no calibration set) | 0.658 ± 0.005 | 0.808 ± 0.012 | 0.919 ± 0.007 | 0.945 ± 0.006 | 0.557 ± 0.010 | - | - |
| random calibration set, n = 5 | as cohort | abundance-smoothed offset | 0.661 ± 0.007 | 0.800 ± 0.006 | 0.922 ± 0.002 | 0.942 ± 0.002 | 0.575 ± 0.008 | - | - |
| random calibration set, n = 5 | as cohort | none | 0.692 ± 0.001 | 0.812 ± 0.001 | 0.925 ± 0.001 | 0.942 ± 0.001 | 0.595 ± 0.001 | - | - |
| random calibration set, n = 5 | as cohort | per-miRNA median offset | 0.873 ± 0.044 | 0.938 ± 0.021 | 0.950 ± 0.004 | 0.954 ± 0.007 | 0.703 ± 0.116 | - | - |
| random calibration set, n = 5 | as cohort | per-sample quantile mapping (no calibration set) | 0.653 ± 0.001 | 0.805 ± 0.001 | 0.921 ± 0.001 | 0.942 ± 0.001 | 0.556 ± 0.001 | - | - |
| random calibration set, n = 50 | as cohort | CORAL (Ledoit-Wolf) | 0.438 ± 0.042 | 0.799 ± 0.029 | 0.909 ± 0.012 | 0.916 ± 0.006 | 0.387 ± 0.050 | - | - |
| random calibration set, n = 50 | as cohort | abundance-smoothed offset | 0.654 ± 0.005 | 0.800 ± 0.004 | 0.923 ± 0.002 | 0.942 ± 0.002 | 0.581 ± 0.003 | - | - |
| random calibration set, n = 50 | as cohort | none | 0.691 ± 0.003 | 0.813 ± 0.003 | 0.926 ± 0.002 | 0.942 ± 0.002 | 0.594 ± 0.004 | - | - |
| random calibration set, n = 50 | as cohort | per-miRNA median offset | 0.921 ± 0.007 | 0.955 ± 0.004 | 0.954 ± 0.002 | 0.962 ± 0.003 | 0.811 ± 0.027 | - | - |
| random calibration set, n = 50 | as cohort | per-sample quantile mapping (no calibration set) | 0.653 ± 0.003 | 0.805 ± 0.003 | 0.922 ± 0.002 | 0.943 ± 0.002 | 0.556 ± 0.002 | - | - |
| single cancer type | KIRC | CORAL (Ledoit-Wolf) | 0.532 ± 0.042 | 0.764 ± 0.013 | 0.888 ± 0.014 | 0.928 ± 0.010 | 0.502 ± 0.034 | - | - |
| single cancer type | KIRC | abundance-smoothed offset | 0.664 ± 0.007 | 0.805 ± 0.004 | 0.923 ± 0.001 | 0.941 ± 0.001 | 0.577 ± 0.004 | - | - |
| single cancer type | KIRC | none | 0.692 ± 0.001 | 0.812 ± 0.001 | 0.925 ± 0.001 | 0.943 ± 0.001 | 0.596 ± 0.003 | - | - |
| single cancer type | KIRC | per-miRNA median offset | 0.718 ± 0.013 | 0.929 ± 0.007 | 0.954 ± 0.002 | 0.953 ± 0.004 | 0.517 ± 0.010 | - | - |
| single cancer type | KIRC | per-sample quantile mapping (no calibration set) | 0.653 ± 0.001 | 0.805 ± 0.001 | 0.921 ± 0.001 | 0.943 ± 0.001 | 0.557 ± 0.002 | - | - |
| single cancer type | LUAD | CORAL (Ledoit-Wolf) | 0.471 ± 0.036 | 0.779 ± 0.020 | 0.889 ± 0.012 | 0.916 ± 0.005 | 0.426 ± 0.033 | - | - |
| single cancer type | LUAD | abundance-smoothed offset | 0.667 ± 0.007 | 0.805 ± 0.003 | 0.922 ± 0.001 | 0.943 ± 0.001 | 0.584 ± 0.002 | - | - |
| single cancer type | LUAD | none | 0.689 ± 0.001 | 0.813 ± 0.001 | 0.924 ± 0.001 | 0.941 ± 0.001 | 0.595 ± 0.002 | - | - |
| single cancer type | LUAD | per-miRNA median offset | 0.788 ± 0.013 | 0.947 ± 0.003 | 0.943 ± 0.003 | 0.945 ± 0.003 | 0.596 ± 0.012 | - | - |
| single cancer type | LUAD | per-sample quantile mapping (no calibration set) | 0.651 ± 0.000 | 0.805 ± 0.001 | 0.920 ± 0.001 | 0.942 ± 0.001 | 0.554 ± 0.001 | - | - |
| single cancer type | LUSC | CORAL (Ledoit-Wolf) | 0.477 ± 0.024 | 0.792 ± 0.014 | 0.891 ± 0.006 | 0.910 ± 0.003 | 0.434 ± 0.024 | - | - |
| single cancer type | LUSC | abundance-smoothed offset | 0.659 ± 0.007 | 0.793 ± 0.006 | 0.915 ± 0.003 | 0.941 ± 0.002 | 0.590 ± 0.003 | - | - |
| single cancer type | LUSC | none | 0.691 ± 0.008 | 0.811 ± 0.005 | 0.921 ± 0.002 | 0.940 ± 0.002 | 0.603 ± 0.004 | - | - |
| single cancer type | LUSC | per-miRNA median offset | 0.807 ± 0.014 | 0.946 ± 0.004 | 0.947 ± 0.002 | 0.951 ± 0.002 | 0.682 ± 0.009 | - | - |
| single cancer type | LUSC | per-sample quantile mapping (no calibration set) | 0.657 ± 0.003 | 0.803 ± 0.004 | 0.919 ± 0.002 | 0.942 ± 0.002 | 0.564 ± 0.001 | - | - |
| single cancer type | PAAD | CORAL (Ledoit-Wolf) | 0.555 ± 0.026 | 0.796 ± 0.020 | 0.922 ± 0.006 | 0.922 ± 0.007 | 0.473 ± 0.026 | - | - |
| single cancer type | PAAD | abundance-smoothed offset | 0.664 ± 0.009 | 0.805 ± 0.009 | 0.926 ± 0.004 | 0.945 ± 0.003 | 0.573 ± 0.005 | - | - |
| single cancer type | PAAD | none | 0.693 ± 0.011 | 0.812 ± 0.009 | 0.928 ± 0.004 | 0.946 ± 0.004 | 0.595 ± 0.005 | - | - |
| single cancer type | PAAD | per-miRNA median offset | 0.780 ± 0.003 | 0.835 ± 0.009 | 0.947 ± 0.004 | 0.948 ± 0.004 | 0.514 ± 0.013 | - | - |
| single cancer type | PAAD | per-sample quantile mapping (no calibration set) | 0.651 ± 0.007 | 0.808 ± 0.008 | 0.924 ± 0.004 | 0.946 ± 0.004 | 0.547 ± 0.004 | - | - |
| single cancer type | SKCM | CORAL (Ledoit-Wolf) | 0.517 ± 0.058 | 0.790 ± 0.035 | 0.933 ± 0.011 | 0.941 ± 0.004 | 0.386 ± 0.046 | - | - |
| single cancer type | SKCM | abundance-smoothed offset | 0.649 ± 0.007 | 0.786 ± 0.006 | 0.920 ± 0.004 | 0.939 ± 0.002 | 0.568 ± 0.009 | - | - |
| single cancer type | SKCM | none | 0.689 ± 0.003 | 0.812 ± 0.002 | 0.924 ± 0.001 | 0.941 ± 0.001 | 0.594 ± 0.006 | - | - |
| single cancer type | SKCM | per-miRNA median offset | 0.734 ± 0.014 | 0.902 ± 0.010 | 0.961 ± 0.003 | 0.962 ± 0.002 | 0.531 ± 0.010 | - | - |
| single cancer type | SKCM | per-sample quantile mapping (no calibration set) | 0.651 ± 0.004 | 0.804 ± 0.002 | 0.920 ± 0.001 | 0.942 ± 0.001 | 0.554 ± 0.009 | - | - |
| single cancer type | STAD | CORAL (Ledoit-Wolf) | 0.399 ± 0.068 | 0.749 ± 0.036 | 0.901 ± 0.016 | 0.913 ± 0.007 | 0.441 ± 0.063 | - | - |
| single cancer type | STAD | abundance-smoothed offset | 0.654 ± 0.006 | 0.797 ± 0.003 | 0.919 ± 0.003 | 0.941 ± 0.002 | 0.587 ± 0.003 | - | - |
| single cancer type | STAD | none | 0.693 ± 0.003 | 0.812 ± 0.003 | 0.925 ± 0.002 | 0.943 ± 0.001 | 0.597 ± 0.003 | - | - |
| single cancer type | STAD | per-miRNA median offset | 0.672 ± 0.011 | 0.829 ± 0.009 | 0.933 ± 0.003 | 0.933 ± 0.002 | 0.614 ± 0.009 | - | - |
| single cancer type | STAD | per-sample quantile mapping (no calibration set) | 0.656 ± 0.005 | 0.804 ± 0.004 | 0.921 ± 0.003 | 0.943 ± 0.002 | 0.561 ± 0.002 | - | - |
| single cancer type | UCEC | CORAL (Ledoit-Wolf) | 0.562 ± 0.051 | 0.840 ± 0.031 | 0.930 ± 0.010 | 0.931 ± 0.004 | 0.590 ± 0.056 | - | - |
| single cancer type | UCEC | abundance-smoothed offset | 0.659 ± 0.004 | 0.798 ± 0.002 | 0.922 ± 0.001 | 0.943 ± 0.001 | 0.564 ± 0.003 | - | - |
| single cancer type | UCEC | none | 0.692 ± 0.001 | 0.812 ± 0.000 | 0.925 ± 0.001 | 0.942 ± 0.001 | 0.589 ± 0.000 | - | - |
| single cancer type | UCEC | per-miRNA median offset | 0.872 ± 0.011 | 0.962 ± 0.002 | 0.956 ± 0.001 | 0.964 ± 0.002 | 0.855 ± 0.010 | - | - |
| single cancer type | UCEC | per-sample quantile mapping (no calibration set) | 0.654 ± 0.001 | 0.804 ± 0.000 | 0.921 ± 0.001 | 0.942 ± 0.001 | 0.552 ± 0.001 | - | - |
| two cancer types | KIRC+LUAD | CORAL (Ledoit-Wolf) | 0.427 ± 0.028 | 0.711 ± 0.029 | 0.853 ± 0.019 | 0.912 ± 0.006 | 0.384 ± 0.019 | - | - |
| two cancer types | KIRC+LUAD | abundance-smoothed offset | 0.658 ± 0.006 | 0.803 ± 0.002 | 0.922 ± 0.001 | 0.942 ± 0.002 | 0.578 ± 0.003 | - | - |
| two cancer types | KIRC+LUAD | none | 0.690 ± 0.000 | 0.813 ± 0.002 | 0.926 ± 0.002 | 0.942 ± 0.002 | 0.596 ± 0.002 | - | - |
| two cancer types | KIRC+LUAD | per-miRNA median offset | 0.904 ± 0.005 | 0.951 ± 0.004 | 0.954 ± 0.003 | 0.963 ± 0.003 | 0.672 ± 0.018 | - | - |
| two cancer types | KIRC+LUAD | per-sample quantile mapping (no calibration set) | 0.651 ± 0.000 | 0.805 ± 0.002 | 0.921 ± 0.001 | 0.942 ± 0.002 | 0.556 ± 0.002 | - | - |
| two cancer types | KIRC+LUSC | CORAL (Ledoit-Wolf) | 0.474 ± 0.056 | 0.744 ± 0.059 | 0.896 ± 0.013 | 0.931 ± 0.002 | 0.464 ± 0.035 | - | - |
| two cancer types | KIRC+LUSC | abundance-smoothed offset | 0.653 ± 0.001 | 0.796 ± 0.003 | 0.921 ± 0.002 | 0.942 ± 0.001 | 0.585 ± 0.002 | - | - |
| two cancer types | KIRC+LUSC | none | 0.695 ± 0.007 | 0.812 ± 0.003 | 0.924 ± 0.001 | 0.942 ± 0.001 | 0.599 ± 0.002 | - | - |
| two cancer types | KIRC+LUSC | per-miRNA median offset | 0.902 ± 0.011 | 0.956 ± 0.003 | 0.960 ± 0.000 | 0.965 ± 0.002 | 0.678 ± 0.004 | - | - |
| two cancer types | KIRC+LUSC | per-sample quantile mapping (no calibration set) | 0.654 ± 0.003 | 0.804 ± 0.004 | 0.920 ± 0.001 | 0.943 ± 0.001 | 0.560 ± 0.001 | - | - |
| two cancer types | KIRC+PAAD | CORAL (Ledoit-Wolf) | 0.512 ± 0.057 | 0.760 ± 0.008 | 0.909 ± 0.009 | 0.922 ± 0.009 | 0.483 ± 0.023 | - | - |
| two cancer types | KIRC+PAAD | abundance-smoothed offset | 0.660 ± 0.007 | 0.803 ± 0.006 | 0.925 ± 0.003 | 0.942 ± 0.004 | 0.573 ± 0.004 | - | - |
| two cancer types | KIRC+PAAD | none | 0.690 ± 0.005 | 0.811 ± 0.005 | 0.927 ± 0.002 | 0.944 ± 0.003 | 0.594 ± 0.002 | - | - |
| two cancer types | KIRC+PAAD | per-miRNA median offset | 0.844 ± 0.023 | 0.908 ± 0.017 | 0.949 ± 0.003 | 0.952 ± 0.004 | 0.575 ± 0.038 | - | - |
| two cancer types | KIRC+PAAD | per-sample quantile mapping (no calibration set) | 0.652 ± 0.001 | 0.799 ± 0.006 | 0.923 ± 0.002 | 0.944 ± 0.002 | 0.552 ± 0.002 | - | - |
| two cancer types | KIRC+SKCM | CORAL (Ledoit-Wolf) | 0.540 ± 0.009 | 0.770 ± 0.007 | 0.908 ± 0.015 | 0.940 ± 0.005 | 0.459 ± 0.033 | - | - |
| two cancer types | KIRC+SKCM | abundance-smoothed offset | 0.653 ± 0.004 | 0.791 ± 0.004 | 0.921 ± 0.000 | 0.937 ± 0.003 | 0.572 ± 0.010 | - | - |
| two cancer types | KIRC+SKCM | none | 0.692 ± 0.002 | 0.812 ± 0.002 | 0.924 ± 0.001 | 0.942 ± 0.001 | 0.599 ± 0.005 | - | - |
| two cancer types | KIRC+SKCM | per-miRNA median offset | 0.855 ± 0.011 | 0.954 ± 0.004 | 0.956 ± 0.002 | 0.964 ± 0.004 | 0.570 ± 0.007 | - | - |
| two cancer types | KIRC+SKCM | per-sample quantile mapping (no calibration set) | 0.655 ± 0.002 | 0.805 ± 0.003 | 0.920 ± 0.001 | 0.942 ± 0.002 | 0.564 ± 0.006 | - | - |
| two cancer types | KIRC+STAD | CORAL (Ledoit-Wolf) | 0.508 ± 0.064 | 0.781 ± 0.027 | 0.911 ± 0.017 | 0.926 ± 0.011 | 0.497 ± 0.053 | - | - |
| two cancer types | KIRC+STAD | abundance-smoothed offset | 0.658 ± 0.010 | 0.794 ± 0.004 | 0.923 ± 0.002 | 0.940 ± 0.001 | 0.578 ± 0.005 | - | - |
| two cancer types | KIRC+STAD | none | 0.694 ± 0.001 | 0.811 ± 0.001 | 0.926 ± 0.002 | 0.944 ± 0.001 | 0.598 ± 0.001 | - | - |
| two cancer types | KIRC+STAD | per-miRNA median offset | 0.824 ± 0.010 | 0.923 ± 0.007 | 0.950 ± 0.002 | 0.951 ± 0.003 | 0.564 ± 0.009 | - | - |
| two cancer types | KIRC+STAD | per-sample quantile mapping (no calibration set) | 0.653 ± 0.001 | 0.803 ± 0.003 | 0.922 ± 0.002 | 0.943 ± 0.001 | 0.560 ± 0.001 | - | - |
| two cancer types | KIRC+UCEC | CORAL (Ledoit-Wolf) | 0.475 ± 0.028 | 0.761 ± 0.005 | 0.910 ± 0.016 | 0.925 ± 0.009 | 0.522 ± 0.020 | - | - |
| two cancer types | KIRC+UCEC | abundance-smoothed offset | 0.660 ± 0.009 | 0.802 ± 0.005 | 0.923 ± 0.001 | 0.941 ± 0.000 | 0.577 ± 0.004 | - | - |
| two cancer types | KIRC+UCEC | none | 0.692 ± 0.002 | 0.812 ± 0.001 | 0.925 ± 0.001 | 0.942 ± 0.001 | 0.593 ± 0.001 | - | - |
| two cancer types | KIRC+UCEC | per-miRNA median offset | 0.908 ± 0.005 | 0.960 ± 0.003 | 0.957 ± 0.002 | 0.964 ± 0.002 | 0.730 ± 0.003 | - | - |
| two cancer types | KIRC+UCEC | per-sample quantile mapping (no calibration set) | 0.653 ± 0.002 | 0.805 ± 0.001 | 0.921 ± 0.001 | 0.942 ± 0.001 | 0.554 ± 0.001 | - | - |
| two cancer types | LUAD+LUSC | CORAL (Ledoit-Wolf) | 0.433 ± 0.050 | 0.776 ± 0.027 | 0.881 ± 0.018 | 0.913 ± 0.002 | 0.407 ± 0.041 | - | - |
| two cancer types | LUAD+LUSC | abundance-smoothed offset | 0.653 ± 0.006 | 0.795 ± 0.004 | 0.918 ± 0.003 | 0.943 ± 0.003 | 0.590 ± 0.002 | - | - |
| two cancer types | LUAD+LUSC | none | 0.695 ± 0.005 | 0.813 ± 0.002 | 0.925 ± 0.002 | 0.942 ± 0.003 | 0.601 ± 0.002 | - | - |
| two cancer types | LUAD+LUSC | per-miRNA median offset | 0.846 ± 0.008 | 0.952 ± 0.001 | 0.955 ± 0.002 | 0.955 ± 0.002 | 0.680 ± 0.005 | - | - |
| two cancer types | LUAD+LUSC | per-sample quantile mapping (no calibration set) | 0.653 ± 0.003 | 0.807 ± 0.003 | 0.920 ± 0.002 | 0.942 ± 0.003 | 0.560 ± 0.001 | - | - |
| two cancer types | LUAD+PAAD | CORAL (Ledoit-Wolf) | 0.433 ± 0.026 | 0.732 ± 0.022 | 0.888 ± 0.019 | 0.911 ± 0.010 | 0.366 ± 0.032 | - | - |
| two cancer types | LUAD+PAAD | abundance-smoothed offset | 0.667 ± 0.009 | 0.796 ± 0.004 | 0.926 ± 0.007 | 0.945 ± 0.005 | 0.576 ± 0.006 | - | - |
| two cancer types | LUAD+PAAD | none | 0.691 ± 0.005 | 0.805 ± 0.005 | 0.928 ± 0.007 | 0.945 ± 0.007 | 0.591 ± 0.005 | - | - |
| two cancer types | LUAD+PAAD | per-miRNA median offset | 0.837 ± 0.023 | 0.919 ± 0.011 | 0.945 ± 0.008 | 0.948 ± 0.007 | 0.616 ± 0.023 | - | - |
| two cancer types | LUAD+PAAD | per-sample quantile mapping (no calibration set) | 0.651 ± 0.004 | 0.804 ± 0.004 | 0.923 ± 0.007 | 0.946 ± 0.007 | 0.550 ± 0.003 | - | - |
| two cancer types | LUAD+SKCM | CORAL (Ledoit-Wolf) | 0.426 ± 0.036 | 0.730 ± 0.013 | 0.883 ± 0.012 | 0.922 ± 0.004 | 0.370 ± 0.043 | - | - |
| two cancer types | LUAD+SKCM | abundance-smoothed offset | 0.654 ± 0.002 | 0.796 ± 0.001 | 0.922 ± 0.003 | 0.941 ± 0.001 | 0.577 ± 0.010 | - | - |
| two cancer types | LUAD+SKCM | none | 0.689 ± 0.002 | 0.812 ± 0.002 | 0.925 ± 0.002 | 0.941 ± 0.002 | 0.599 ± 0.004 | - | - |
| two cancer types | LUAD+SKCM | per-miRNA median offset | 0.859 ± 0.007 | 0.948 ± 0.005 | 0.954 ± 0.003 | 0.959 ± 0.002 | 0.587 ± 0.005 | - | - |
| two cancer types | LUAD+SKCM | per-sample quantile mapping (no calibration set) | 0.651 ± 0.006 | 0.804 ± 0.003 | 0.920 ± 0.002 | 0.943 ± 0.002 | 0.555 ± 0.007 | - | - |
| two cancer types | LUAD+STAD | CORAL (Ledoit-Wolf) | 0.409 ± 0.017 | 0.758 ± 0.019 | 0.880 ± 0.007 | 0.903 ± 0.009 | 0.377 ± 0.026 | - | - |
| two cancer types | LUAD+STAD | abundance-smoothed offset | 0.650 ± 0.007 | 0.796 ± 0.004 | 0.919 ± 0.005 | 0.942 ± 0.004 | 0.583 ± 0.003 | - | - |
| two cancer types | LUAD+STAD | none | 0.689 ± 0.002 | 0.812 ± 0.004 | 0.923 ± 0.004 | 0.942 ± 0.003 | 0.595 ± 0.001 | - | - |
| two cancer types | LUAD+STAD | per-miRNA median offset | 0.813 ± 0.011 | 0.910 ± 0.006 | 0.939 ± 0.003 | 0.936 ± 0.003 | 0.635 ± 0.006 | - | - |
| two cancer types | LUAD+STAD | per-sample quantile mapping (no calibration set) | 0.652 ± 0.003 | 0.802 ± 0.006 | 0.918 ± 0.004 | 0.942 ± 0.003 | 0.558 ± 0.002 | - | - |
| two cancer types | LUAD+UCEC | CORAL (Ledoit-Wolf) | 0.485 ± 0.025 | 0.787 ± 0.017 | 0.888 ± 0.012 | 0.917 ± 0.007 | 0.479 ± 0.014 | - | - |
| two cancer types | LUAD+UCEC | abundance-smoothed offset | 0.671 ± 0.005 | 0.804 ± 0.003 | 0.922 ± 0.001 | 0.942 ± 0.001 | 0.578 ± 0.003 | - | - |
| two cancer types | LUAD+UCEC | none | 0.690 ± 0.000 | 0.812 ± 0.001 | 0.924 ± 0.000 | 0.942 ± 0.000 | 0.592 ± 0.001 | - | - |
| two cancer types | LUAD+UCEC | per-miRNA median offset | 0.874 ± 0.005 | 0.954 ± 0.003 | 0.952 ± 0.003 | 0.956 ± 0.002 | 0.805 ± 0.005 | - | - |
| two cancer types | LUAD+UCEC | per-sample quantile mapping (no calibration set) | 0.652 ± 0.000 | 0.805 ± 0.001 | 0.920 ± 0.001 | 0.942 ± 0.001 | 0.553 ± 0.000 | - | - |
| two cancer types | LUSC+PAAD | CORAL (Ledoit-Wolf) | 0.460 ± 0.041 | 0.796 ± 0.009 | 0.916 ± 0.007 | 0.915 ± 0.007 | 0.396 ± 0.028 | - | - |
| two cancer types | LUSC+PAAD | abundance-smoothed offset | 0.659 ± 0.006 | 0.799 ± 0.006 | 0.918 ± 0.003 | 0.945 ± 0.005 | 0.587 ± 0.004 | - | - |
| two cancer types | LUSC+PAAD | none | 0.694 ± 0.013 | 0.815 ± 0.007 | 0.922 ± 0.003 | 0.944 ± 0.004 | 0.598 ± 0.004 | - | - |
| two cancer types | LUSC+PAAD | per-miRNA median offset | 0.856 ± 0.004 | 0.926 ± 0.001 | 0.950 ± 0.004 | 0.954 ± 0.005 | 0.658 ± 0.021 | - | - |
| two cancer types | LUSC+PAAD | per-sample quantile mapping (no calibration set) | 0.656 ± 0.004 | 0.806 ± 0.007 | 0.919 ± 0.004 | 0.945 ± 0.003 | 0.557 ± 0.003 | - | - |
| two cancer types | LUSC+SKCM | CORAL (Ledoit-Wolf) | 0.416 ± 0.008 | 0.736 ± 0.019 | 0.902 ± 0.008 | 0.929 ± 0.004 | 0.354 ± 0.030 | - | - |
| two cancer types | LUSC+SKCM | abundance-smoothed offset | 0.650 ± 0.008 | 0.789 ± 0.005 | 0.913 ± 0.004 | 0.942 ± 0.003 | 0.581 ± 0.012 | - | - |
| two cancer types | LUSC+SKCM | none | 0.691 ± 0.002 | 0.813 ± 0.002 | 0.923 ± 0.003 | 0.942 ± 0.002 | 0.597 ± 0.005 | - | - |
| two cancer types | LUSC+SKCM | per-miRNA median offset | 0.833 ± 0.011 | 0.946 ± 0.003 | 0.957 ± 0.003 | 0.959 ± 0.002 | 0.602 ± 0.007 | - | - |
| two cancer types | LUSC+SKCM | per-sample quantile mapping (no calibration set) | 0.652 ± 0.003 | 0.804 ± 0.005 | 0.920 ± 0.003 | 0.942 ± 0.002 | 0.563 ± 0.011 | - | - |
| two cancer types | LUSC+STAD | CORAL (Ledoit-Wolf) | 0.480 ± 0.030 | 0.832 ± 0.009 | 0.918 ± 0.003 | 0.922 ± 0.006 | 0.457 ± 0.034 | - | - |
| two cancer types | LUSC+STAD | abundance-smoothed offset | 0.650 ± 0.003 | 0.790 ± 0.005 | 0.914 ± 0.005 | 0.942 ± 0.002 | 0.593 ± 0.002 | - | - |
| two cancer types | LUSC+STAD | none | 0.696 ± 0.006 | 0.810 ± 0.001 | 0.921 ± 0.003 | 0.941 ± 0.002 | 0.598 ± 0.005 | - | - |
| two cancer types | LUSC+STAD | per-miRNA median offset | 0.875 ± 0.008 | 0.933 ± 0.008 | 0.949 ± 0.002 | 0.951 ± 0.002 | 0.726 ± 0.006 | - | - |
| two cancer types | LUSC+STAD | per-sample quantile mapping (no calibration set) | 0.653 ± 0.003 | 0.803 ± 0.001 | 0.919 ± 0.004 | 0.941 ± 0.002 | 0.564 ± 0.001 | - | - |
| two cancer types | LUSC+UCEC | CORAL (Ledoit-Wolf) | 0.484 ± 0.031 | 0.858 ± 0.008 | 0.922 ± 0.006 | 0.925 ± 0.004 | 0.517 ± 0.035 | - | - |
| two cancer types | LUSC+UCEC | abundance-smoothed offset | 0.662 ± 0.000 | 0.796 ± 0.003 | 0.919 ± 0.004 | 0.943 ± 0.002 | 0.581 ± 0.003 | - | - |
| two cancer types | LUSC+UCEC | none | 0.694 ± 0.007 | 0.811 ± 0.002 | 0.923 ± 0.001 | 0.942 ± 0.002 | 0.595 ± 0.005 | - | - |
| two cancer types | LUSC+UCEC | per-miRNA median offset | 0.878 ± 0.010 | 0.954 ± 0.003 | 0.954 ± 0.002 | 0.960 ± 0.001 | 0.826 ± 0.004 | - | - |
| two cancer types | LUSC+UCEC | per-sample quantile mapping (no calibration set) | 0.657 ± 0.000 | 0.801 ± 0.003 | 0.920 ± 0.002 | 0.942 ± 0.002 | 0.559 ± 0.001 | - | - |
| two cancer types | PAAD+SKCM | CORAL (Ledoit-Wolf) | 0.535 ± 0.037 | 0.730 ± 0.048 | 0.912 ± 0.012 | 0.930 ± 0.001 | 0.441 ± 0.058 | - | - |
| two cancer types | PAAD+SKCM | abundance-smoothed offset | 0.648 ± 0.005 | 0.792 ± 0.002 | 0.920 ± 0.004 | 0.945 ± 0.002 | 0.579 ± 0.000 | - | - |
| two cancer types | PAAD+SKCM | none | 0.693 ± 0.005 | 0.816 ± 0.005 | 0.929 ± 0.003 | 0.946 ± 0.003 | 0.595 ± 0.004 | - | - |
| two cancer types | PAAD+SKCM | per-miRNA median offset | 0.859 ± 0.009 | 0.917 ± 0.008 | 0.952 ± 0.004 | 0.959 ± 0.002 | 0.573 ± 0.008 | - | - |
| two cancer types | PAAD+SKCM | per-sample quantile mapping (no calibration set) | 0.651 ± 0.006 | 0.803 ± 0.003 | 0.925 ± 0.003 | 0.946 ± 0.002 | 0.560 ± 0.003 | - | - |
| two cancer types | PAAD+STAD | CORAL (Ledoit-Wolf) | 0.507 ± 0.057 | 0.742 ± 0.013 | 0.908 ± 0.011 | 0.916 ± 0.012 | 0.457 ± 0.062 | - | - |
| two cancer types | PAAD+STAD | abundance-smoothed offset | 0.663 ± 0.007 | 0.805 ± 0.003 | 0.925 ± 0.003 | 0.945 ± 0.003 | 0.584 ± 0.006 | - | - |
| two cancer types | PAAD+STAD | none | 0.696 ± 0.009 | 0.816 ± 0.003 | 0.927 ± 0.002 | 0.946 ± 0.003 | 0.597 ± 0.003 | - | - |
| two cancer types | PAAD+STAD | per-miRNA median offset | 0.753 ± 0.013 | 0.852 ± 0.001 | 0.940 ± 0.002 | 0.939 ± 0.005 | 0.539 ± 0.017 | - | - |
| two cancer types | PAAD+STAD | per-sample quantile mapping (no calibration set) | 0.655 ± 0.005 | 0.813 ± 0.004 | 0.923 ± 0.002 | 0.946 ± 0.003 | 0.554 ± 0.002 | - | - |
| two cancer types | PAAD+UCEC | CORAL (Ledoit-Wolf) | 0.506 ± 0.022 | 0.785 ± 0.011 | 0.913 ± 0.008 | 0.920 ± 0.002 | 0.509 ± 0.023 | - | - |
| two cancer types | PAAD+UCEC | abundance-smoothed offset | 0.659 ± 0.003 | 0.801 ± 0.009 | 0.924 ± 0.003 | 0.944 ± 0.003 | 0.574 ± 0.003 | - | - |
| two cancer types | PAAD+UCEC | none | 0.692 ± 0.008 | 0.814 ± 0.008 | 0.926 ± 0.003 | 0.945 ± 0.002 | 0.591 ± 0.001 | - | - |
| two cancer types | PAAD+UCEC | per-miRNA median offset | 0.886 ± 0.015 | 0.929 ± 0.004 | 0.949 ± 0.003 | 0.956 ± 0.007 | 0.817 ± 0.029 | - | - |
| two cancer types | PAAD+UCEC | per-sample quantile mapping (no calibration set) | 0.650 ± 0.001 | 0.805 ± 0.009 | 0.922 ± 0.003 | 0.945 ± 0.003 | 0.549 ± 0.004 | - | - |
| two cancer types | SKCM+STAD | CORAL (Ledoit-Wolf) | 0.454 ± 0.056 | 0.748 ± 0.016 | 0.915 ± 0.012 | 0.925 ± 0.006 | 0.404 ± 0.059 | - | - |
| two cancer types | SKCM+STAD | abundance-smoothed offset | 0.642 ± 0.007 | 0.786 ± 0.004 | 0.920 ± 0.005 | 0.940 ± 0.001 | 0.576 ± 0.002 | - | - |
| two cancer types | SKCM+STAD | none | 0.690 ± 0.004 | 0.813 ± 0.001 | 0.926 ± 0.002 | 0.942 ± 0.001 | 0.595 ± 0.001 | - | - |
| two cancer types | SKCM+STAD | per-miRNA median offset | 0.871 ± 0.009 | 0.934 ± 0.006 | 0.952 ± 0.004 | 0.958 ± 0.004 | 0.627 ± 0.007 | - | - |
| two cancer types | SKCM+STAD | per-sample quantile mapping (no calibration set) | 0.651 ± 0.006 | 0.803 ± 0.002 | 0.922 ± 0.002 | 0.943 ± 0.000 | 0.561 ± 0.004 | - | - |
| two cancer types | SKCM+UCEC | CORAL (Ledoit-Wolf) | 0.512 ± 0.023 | 0.798 ± 0.029 | 0.930 ± 0.014 | 0.937 ± 0.003 | 0.543 ± 0.014 | - | - |
| two cancer types | SKCM+UCEC | abundance-smoothed offset | 0.664 ± 0.006 | 0.800 ± 0.004 | 0.923 ± 0.002 | 0.943 ± 0.003 | 0.570 ± 0.001 | - | - |
| two cancer types | SKCM+UCEC | none | 0.691 ± 0.001 | 0.813 ± 0.003 | 0.925 ± 0.002 | 0.942 ± 0.002 | 0.591 ± 0.007 | - | - |
| two cancer types | SKCM+UCEC | per-miRNA median offset | 0.892 ± 0.010 | 0.956 ± 0.003 | 0.960 ± 0.001 | 0.967 ± 0.001 | 0.773 ± 0.013 | - | - |
| two cancer types | SKCM+UCEC | per-sample quantile mapping (no calibration set) | 0.653 ± 0.004 | 0.805 ± 0.004 | 0.921 ± 0.002 | 0.942 ± 0.002 | 0.555 ± 0.002 | - | - |
| two cancer types | STAD+UCEC | CORAL (Ledoit-Wolf) | 0.480 ± 0.031 | 0.834 ± 0.028 | 0.904 ± 0.012 | 0.915 ± 0.004 | 0.555 ± 0.045 | - | - |
| two cancer types | STAD+UCEC | abundance-smoothed offset | 0.652 ± 0.006 | 0.797 ± 0.002 | 0.920 ± 0.002 | 0.944 ± 0.001 | 0.584 ± 0.003 | - | - |
| two cancer types | STAD+UCEC | none | 0.692 ± 0.003 | 0.815 ± 0.003 | 0.926 ± 0.003 | 0.943 ± 0.001 | 0.595 ± 0.002 | - | - |
| two cancer types | STAD+UCEC | per-miRNA median offset | 0.898 ± 0.006 | 0.937 ± 0.017 | 0.949 ± 0.004 | 0.954 ± 0.003 | 0.854 ± 0.021 | - | - |
| two cancer types | STAD+UCEC | per-sample quantile mapping (no calibration set) | 0.656 ± 0.002 | 0.805 ± 0.001 | 0.922 ± 0.003 | 0.944 ± 0.001 | 0.557 ± 0.001 | - | - |

**Table S66.** Is the measured miRNA shift sufficient for the errors? Top: the per-miRNA median difference between CPTAC-3 and TCGA (fraction 0–1) added to the TCGA test samples, or the same differences assigned to randomly permuted miRNAs; macro F1-score of the saved Logistic Regression models on all TCGA test samples and on those of the seven CPTAC-3 types. Bottom: correction of only the k most shifted miRNAs of a calibration half of CPTAC-3, or of k random miRNAs, scored on the other half (mean of ten repetitions).

| Shift | Fraction | miRNA, TCGA test (33 classes) | miRNA, TCGA test (7 CPTAC-3 types) | RNA + miRNA, TCGA test (33 classes) | RNA + miRNA, TCGA test (7 CPTAC-3 types) | RNA + miRNA + DNAm, TCGA test (33 classes) | RNA + miRNA + DNAm, TCGA test (7 CPTAC-3 types) |
| --- | --- | --- | --- | --- | --- | --- | --- |
| observed CPTAC-3 shift | 0.00 | 0.937 | 0.957 | 0.959 | 0.977 | 0.960 | 0.981 |
| observed CPTAC-3 shift | 0.25 | 0.917 | 0.940 | 0.940 | 0.967 | 0.952 | 0.978 |
| observed CPTAC-3 shift | 0.50 | 0.876 | 0.917 | 0.937 | 0.962 | 0.944 | 0.973 |
| observed CPTAC-3 shift | 0.75 | 0.811 | 0.843 | 0.918 | 0.948 | 0.936 | 0.966 |
| observed CPTAC-3 shift | 1.00 | 0.752 | 0.767 | 0.906 | 0.935 | 0.931 | 0.966 |
| same shifts, assigned to random miRNAs | 0.00 | 0.937 | 0.957 | 0.959 | 0.977 | 0.960 | 0.981 |
| same shifts, assigned to random miRNAs | 0.25 | 0.924 | 0.953 | 0.955 | 0.974 | 0.958 | 0.980 |
| same shifts, assigned to random miRNAs | 0.50 | 0.889 | 0.944 | 0.957 | 0.975 | 0.954 | 0.978 |
| same shifts, assigned to random miRNAs | 0.75 | 0.876 | 0.939 | 0.951 | 0.974 | 0.954 | 0.977 |
| same shifts, assigned to random miRNAs | 1.00 | 0.852 | 0.936 | 0.942 | 0.973 | 0.951 | 0.978 |
| k miRNAs corrected | k | miRNA LR | RNA + miRNA LR | Triple LR | Triple, probability average | miRNA head |  |
| most shifted | 10 | 0.766 | 0.854 | 0.942 | 0.952 | 0.712 |  |
| random | 10 | 0.680 | 0.812 | 0.925 | 0.943 | 0.594 |  |
| most shifted | 25 | 0.791 | 0.874 | 0.943 | 0.951 | 0.706 |  |
| random | 25 | 0.684 | 0.813 | 0.925 | 0.942 | 0.598 |  |
| most shifted | 50 | 0.811 | 0.840 | 0.934 | 0.945 | 0.678 |  |
| random | 50 | 0.714 | 0.832 | 0.930 | 0.947 | 0.595 |  |
| most shifted | 100 | 0.902 | 0.938 | 0.948 | 0.960 | 0.825 |  |
| random | 100 | 0.718 | 0.836 | 0.930 | 0.948 | 0.612 |  |
| most shifted | 250 | 0.921 | 0.954 | 0.953 | 0.962 | 0.800 |  |
| random | 250 | 0.713 | 0.838 | 0.931 | 0.947 | 0.605 |  |
| most shifted | 500 | 0.926 | 0.956 | 0.955 | 0.962 | 0.834 |  |
| random | 500 | 0.740 | 0.865 | 0.932 | 0.948 | 0.646 |  |
| most shifted | 1881 | 0.927 | 0.958 | 0.955 | 0.965 | 0.828 |  |
| random | 1881 | 0.927 | 0.958 | 0.955 | 0.965 | 0.828 |  |

**Table S67.** MLP, MOGONET, and the searched raw-feature models with their selected hyperparameters, scored on the TCGA test set, on all 993 CPTAC-3 tumors, and on the balanced subset of 490 tumors. MOGONET triple omics used the fusion layer of the dual-omics models (1,089 units); the full-size model (35,937 units) reached 0.916 on TCGA and 0.602 on the 490 tumors.

| Model | TCGA [95% CI] | CPTAC-3, 993 [95% CI] | CPTAC-3, 490 |
| --- | --- | --- | --- |
| MLP on VAE latents \| DNAm | 0.931 [0.912-0.947] | 0.839 [0.820-0.858] | 0.873 |
| MLP on VAE latents \| RNA | 0.940 [0.924-0.953] | 0.969 [0.957-0.980] | 0.976 |
| MLP on VAE latents \| miRNA | 0.933 [0.918-0.946] | 0.652 [0.623-0.679] | 0.642 |
| MLP on VAE latents \| DNAm + RNA | 0.935 [0.919-0.949] | 0.848 [0.828-0.866] | 0.883 |
| MLP on VAE latents \| DNAm + miRNA | 0.949 [0.936-0.961] | 0.762 [0.739-0.784] | 0.795 |
| MLP on VAE latents \| RNA + miRNA | 0.955 [0.942-0.966] | 0.690 [0.669-0.709] | 0.705 |
| MLP on VAE latents \| RNA + miRNA + DNAm | 0.956 [0.942-0.969] | 0.933 [0.917-0.947] | 0.946 |
| LogReg without VAE (searched) \| DNAm | 0.948 [0.932-0.961] | 0.846 [0.826-0.866] | 0.871 |
| LogReg without VAE (searched) \| miRNA | 0.939 [0.928-0.951] | 0.167 [0.147-0.188] | 0.139 |
| MLP without VAE (searched) \| DNAm | 0.919 [0.900-0.934] | 0.813 [0.791-0.835] | 0.856 |
| MLP without VAE (searched) \| miRNA | 0.917 [0.902-0.930] | 0.440 [0.411-0.465] | 0.439 |
| RF without VAE (searched) \| DNAm | 0.731 [0.704-0.753] | 0.675 [0.648-0.699] | 0.691 |
| RF without VAE (searched) \| miRNA | 0.858 [0.835-0.878] | 0.676 [0.645-0.706] | 0.649 |
| SVM without VAE (searched) \| DNAm | 0.917 [0.900-0.932] | 0.861 [0.841-0.881] | 0.891 |
| SVM without VAE (searched) \| miRNA | 0.945 [0.934-0.957] | 0.598 [0.572-0.620] | 0.588 |
| XGBoost without VAE (searched) \| DNAm | 0.908 [0.889-0.924] | 0.844 [0.822-0.865] | 0.850 |
| XGBoost without VAE (searched) \| miRNA | 0.925 [0.908-0.938] | 0.583 [0.548-0.613] | 0.561 |
| MOGONET \| DNAm | 0.902 [0.882-0.919] | 0.833 [0.812-0.852] | 0.866 |
| MOGONET \| RNA | 0.929 [0.913-0.943] | 0.733 [0.712-0.755] | 0.718 |
| MOGONET \| miRNA | 0.912 [0.892-0.928] | 0.457 [0.434-0.480] | 0.422 |
| MOGONET \| DNAm + RNA | 0.934 [0.918-0.949] | 0.901 [0.882-0.920] | 0.920 |
| MOGONET \| DNAm + miRNA | 0.923 [0.904-0.940] | 0.698 [0.678-0.717] | 0.712 |
| MOGONET \| RNA + miRNA | 0.932 [0.916-0.946] | 0.662 [0.640-0.682] | 0.667 |
| MOGONET \| RNA + miRNA + DNAm | 0.928 [0.908-0.944] | 0.689 [0.670-0.708] | 0.685 |

**Table S68.** DNA methylation missingness and array type. Logistic Regression trained only on the indicators of unmeasured CpG clusters (value 0) of the training set and scored on the TCGA test set; array type (27K vs. 450K) predicted from the latent vectors of the saved DNAm VAE (Logistic Regression trained on the training and validation sets); share of 27K profiles per class in the training set.

| Analysis | Result |
| --- | --- |
| LR on missingness indicators only (24,565 clusters) | macro F1 0.106 (95% CI 0.087-0.121); balanced accuracy 0.120 (95% CI 0.105-0.134); accuracy 0.192; recall OV 0.520; recall LAML 0.100; recall READ 0.000; recall KIRC 0.087; recall LUSC 0.000 |
| array type (27K vs 450K) predicted from the DNAm latent vectors | balanced accuracy 1.000; accuracy 1.000; 27K test profiles 305; mean balanced accuracy within classes with both arrays 1.000; classes with both arrays in the test set 10 |
| 27K share (training set) per class | BRCA 0.28; COAD 0.33; KIRC 0.40; KIRP 0.05; LAML 0.50; LUAD 0.10; LUSC 0.23; Normal 0.06; OV 0.97; READ 0.36; STAD 0.10; UCEC 0.20 |

**Table S69.** Marker-based estimate of non-malignant content (mean standardized log2 CPM expression of 18 immune and 16 stromal marker genes; higher values indicate more non-malignant cells) by cohort and cancer type, and its relation to the errors of the saved Logistic Regression models on CPTAC-3 (Mann-Whitney U test, Benjamini–Hochberg q).

| Cohort | Class | n | Immune score (median) | Stromal score (median) | Non-malignant score (median) |  |
| --- | --- | --- | --- | --- | --- | --- |
| TCGA test | KIRC | 103 | 0.75 | 0.07 | 0.81 |  |
| TCGA test | LUAD | 102 | 0.79 | 0.49 | 1.24 |  |
| TCGA test | LUSC | 95 | 0.26 | 0.42 | 0.86 |  |
| TCGA test | PAAD | 36 | 0.38 | 1.15 | 1.49 |  |
| TCGA test | SKCM | 90 | 0.32 | -0.10 | 0.21 |  |
| TCGA test | STAD | 74 | 0.43 | 0.65 | 1.08 |  |
| TCGA test | UCEC | 108 | -0.25 | -0.15 | -0.36 |  |
| CPTAC-3 (993) | KIRC | 219 | 0.68 | 0.07 | 0.78 |  |
| CPTAC-3 (993) | LUAD | 177 | 0.75 | 0.68 | 1.49 |  |
| CPTAC-3 (993) | LUSC | 89 | 0.59 | 0.76 | 1.51 |  |
| CPTAC-3 (993) | PAAD | 80 | 0.45 | 1.28 | 1.74 |  |
| CPTAC-3 (993) | SKCM | 70 | 0.27 | 0.34 | 0.64 |  |
| CPTAC-3 (993) | STAD | 140 | 0.55 | 0.75 | 1.40 |  |
| CPTAC-3 (993) | UCEC | 218 | -0.21 | 0.03 | -0.06 |  |
| CPTAC-3 (490) | KIRC | 70 | 0.66 | -0.05 | 0.66 |  |
| CPTAC-3 (490) | LUAD | 70 | 0.73 | 0.77 | 1.50 |  |
| CPTAC-3 (490) | LUSC | 70 | 0.69 | 0.77 | 1.59 |  |
| CPTAC-3 (490) | PAAD | 70 | 0.50 | 1.27 | 1.75 |  |
| CPTAC-3 (490) | SKCM | 70 | 0.27 | 0.34 | 0.64 |  |
| CPTAC-3 (490) | STAD | 70 | 0.69 | 0.82 | 1.54 |  |
| CPTAC-3 (490) | UCEC | 70 | -0.21 | 0.13 | 0.04 |  |
| Model | Class | Misclassified | Score, misclassified | Score, correct | p | q |
| VAE+LogReg \| DNAm | all | 203 | 1.43 | 0.79 | 8.5 × 10⁻⁹ | 1.5 × 10⁻⁷ |
| VAE+LogReg \| DNAm | KIRC | 36 | -0.84 | 0.81 | 2.6 × 10⁻⁶ | 2.7 × 10⁻⁵ |
| VAE+LogReg \| DNAm | LUAD | 100 | 1.65 | 1.11 | 1.8 × 10⁻⁶ | 2.2 × 10⁻⁵ |
| VAE+LogReg \| DNAm | LUSC | 6 | 1.29 | 1.51 | 0.97 | 0.97 |
| VAE+LogReg \| DNAm | PAAD | 21 | 1.79 | 1.67 | 0.053 | 0.09 |
| VAE+LogReg \| DNAm | STAD | 16 | 1.16 | 1.41 | 0.62 | 0.79 |
| VAE+LogReg \| DNAm | UCEC | 22 | 0.29 | -0.11 | 0.0059 | 0.018 |
| VAE+LogReg \| RNA | all | 32 | 1.46 | 0.88 | 0.003 | 0.0094 |
| VAE+LogReg \| RNA | KIRC | 5 | 0.20 | 0.78 | 0.66 | 0.8 |
| VAE+LogReg \| RNA | LUAD | 7 | 1.56 | 1.49 | 0.51 | 0.68 |
| VAE+LogReg \| RNA | LUSC | 4 | 2.31 | 1.44 | 0.02 | 0.04 |
| VAE+LogReg \| RNA | SKCM | 5 | 1.97 | 0.57 | 0.00043 | 0.002 |
| VAE+LogReg \| RNA | STAD | 5 | 1.43 | 1.39 | 0.72 | 0.83 |
| VAE+LogReg \| RNA | UCEC | 4 | -0.07 | -0.06 | 0.6 | 0.78 |
| VAE+LogReg \| miRNA | all | 289 | 1.47 | 0.70 | 8 × 10⁻²⁰ | 4.1 × 10⁻¹⁸ |
| VAE+LogReg \| miRNA | KIRC | 18 | -0.53 | 0.80 | 0.0073 | 0.02 |
| VAE+LogReg \| miRNA | LUAD | 5 | 1.56 | 1.49 | 0.93 | 0.95 |
| VAE+LogReg \| miRNA | LUSC | 76 | 1.52 | 1.30 | 0.77 | 0.87 |
| VAE+LogReg \| miRNA | PAAD | 56 | 1.84 | 1.54 | 0.012 | 0.027 |
| VAE+LogReg \| miRNA | SKCM | 6 | 1.65 | 0.58 | 0.014 | 0.029 |
| VAE+LogReg \| miRNA | STAD | 113 | 1.37 | 1.42 | 0.49 | 0.68 |
| VAE+LogReg \| miRNA | UCEC | 15 | 0.50 | -0.12 | 0.00011 | 0.00064 |
| VAE+LogReg \| RNA + miRNA + DNAm | all | 102 | 1.21 | 0.88 | 0.027 | 0.05 |
| VAE+LogReg \| RNA + miRNA + DNAm | KIRC | 17 | -1.05 | 0.80 | 3.6 × 10⁻⁵ | 0.00029 |
| VAE+LogReg \| RNA + miRNA + DNAm | LUAD | 7 | 1.56 | 1.49 | 0.91 | 0.95 |
| VAE+LogReg \| RNA + miRNA + DNAm | LUSC | 4 | 1.76 | 1.51 | 0.39 | 0.56 |
| VAE+LogReg \| RNA + miRNA + DNAm | PAAD | 16 | 2.01 | 1.71 | 0.096 | 0.15 |
| VAE+LogReg \| RNA + miRNA + DNAm | STAD | 50 | 1.13 | 1.46 | 0.18 | 0.27 |
| VAE+LogReg \| RNA + miRNA + DNAm | UCEC | 6 | 0.87 | -0.08 | 0.00097 | 0.0038 |

**Table S70.** Properties of the external samples and their relation to errors: fraction of scaled values outside the training range, RNA library size, number of detected miRNAs (RPM > 0), and fraction of unmeasured DNAm clusters; medians by cohort, and medians for misclassified and correctly classified CPTAC-3 tumors of the saved Logistic Regression models (Mann-Whitney U test, Benjamini–Hochberg q).

| Cohort | Property | Median | Interquartile range |  |  |
| --- | --- | --- | --- | --- | --- |
| CPTAC-3 (993) | RNA fraction clipped | 0.0056 | 0.00435-0.00713 |  |  |
| CPTAC-3 (993) | miRNA fraction clipped | 0.00797 | 0.00585-0.0101 |  |  |
| CPTAC-3 (993) | DNAm fraction clipped | 0.00484 | 0.00411-0.00647 |  |  |
| CPTAC-3 (993) | RNA library size (log10 counts) | 7.604 | 7.555-7.655 |  |  |
| CPTAC-3 (993) | miRNAs detected | 806 | 754-848 |  |  |
| CPTAC-3 (993) | DNAm fraction zero (unmeasured) | 0.0719 | 0.0685-0.0808 |  |  |
| CPTAC-3 (490) | RNA fraction clipped | 0.00575 | 0.00432-0.0077 |  |  |
| CPTAC-3 (490) | miRNA fraction clipped | 0.00797 | 0.00585-0.0106 |  |  |
| CPTAC-3 (490) | DNAm fraction clipped | 0.00456 | 0.00396-0.00578 |  |  |
| CPTAC-3 (490) | RNA library size (log10 counts) | 7.612 | 7.564-7.666 |  |  |
| CPTAC-3 (490) | miRNAs detected | 801 | 747.5-848.8 |  |  |
| CPTAC-3 (490) | DNAm fraction zero (unmeasured) | 0.0705 | 0.0676-0.0785 |  |  |
| TCGA test | RNA fraction clipped | 5 × 10⁻⁵ | 1.7 × 10⁻⁵-0.000132 |  |  |
| TCGA test | miRNA fraction clipped | 0 | 0-0 |  |  |
| TCGA test | DNAm fraction clipped | 0 | 0-8.1 × 10⁻⁵ |  |  |
| TCGA test | RNA library size (log10 counts) | 7.741 | 7.655-7.827 |  |  |
| TCGA test | miRNAs detected | 626 | 555-694 |  |  |
| TCGA test | DNAm fraction zero (unmeasured) | 0.0433 | 0.0432-0.0435 |  |  |
| Model | Property | Misclassified (n) | Median misclassified / correct | p | q |
| VAE+LogReg \| DNAm | RNA fraction clipped | 203 | 0.00506 / 0.00574 | 7.4 × 10⁻⁶ | 4 × 10⁻⁵ |
| VAE+LogReg \| DNAm | miRNA fraction clipped | 203 | 0.00691 / 0.00797 | 1.7 × 10⁻⁶ | 1 × 10⁻⁵ |
| VAE+LogReg \| DNAm | DNAm fraction clipped | 203 | 0.0059 / 0.00468 | 7.6 × 10⁻¹⁴ | 9.3 × 10⁻¹³ |
| VAE+LogReg \| DNAm | RNA library size (log10 counts) | 203 | 7.603 / 7.605 | 0.13 | 0.23 |
| VAE+LogReg \| DNAm | miRNAs detected | 203 | 806 / 805.5 | 0.88 | 0.89 |
| VAE+LogReg \| DNAm | DNAm fraction zero (unmeasured) | 203 | 0.0797 / 0.071 | 2 × 10⁻¹⁵ | 4.7 × 10⁻¹⁴ |
| VAE+LogReg \| RNA | RNA fraction clipped | 32 | 0.00688 / 0.00557 | 0.053 | 0.12 |
| VAE+LogReg \| RNA | miRNA fraction clipped | 32 | 0.00851 / 0.00797 | 0.77 | 0.8 |
| VAE+LogReg \| RNA | DNAm fraction clipped | 32 | 0.00495 / 0.00484 | 0.71 | 0.78 |
| VAE+LogReg \| RNA | RNA library size (log10 counts) | 32 | 7.6 / 7.604 | 0.069 | 0.15 |
| VAE+LogReg \| RNA | miRNAs detected | 32 | 817 / 805 | 0.22 | 0.33 |
| VAE+LogReg \| RNA | DNAm fraction zero (unmeasured) | 32 | 0.074 / 0.0718 | 0.13 | 0.24 |
| VAE+LogReg \| miRNA | RNA fraction clipped | 289 | 0.00552 / 0.00562 | 0.018 | 0.049 |
| VAE+LogReg \| miRNA | miRNA fraction clipped | 289 | 0.00638 / 0.00851 | 2.4 × 10⁻¹⁷ | 1.2 × 10⁻¹⁵ |
| VAE+LogReg \| miRNA | DNAm fraction clipped | 289 | 0.0046 / 0.00488 | 2.3 × 10⁻⁵ | 0.0001 |
| VAE+LogReg \| miRNA | RNA library size (log10 counts) | 289 | 7.621 / 7.599 | 5.2 × 10⁻⁵ | 0.00019 |
| VAE+LogReg \| miRNA | miRNAs detected | 289 | 813 / 804 | 0.074 | 0.15 |
| VAE+LogReg \| miRNA | DNAm fraction zero (unmeasured) | 289 | 0.0721 / 0.0719 | 0.3 | 0.42 |
| VAE+LogReg \| RNA + miRNA + DNAm | RNA fraction clipped | 102 | 0.00617 / 0.00554 | 0.024 | 0.058 |
| VAE+LogReg \| RNA + miRNA + DNAm | miRNA fraction clipped | 102 | 0.00691 / 0.00797 | 0.021 | 0.052 |
| VAE+LogReg \| RNA + miRNA + DNAm | DNAm fraction clipped | 102 | 0.00478 / 0.00484 | 0.16 | 0.26 |
| VAE+LogReg \| RNA + miRNA + DNAm | RNA library size (log10 counts) | 102 | 7.612 / 7.603 | 0.21 | 0.33 |
| VAE+LogReg \| RNA + miRNA + DNAm | miRNAs detected | 102 | 812.5 / 805 | 0.34 | 0.45 |
| VAE+LogReg \| RNA + miRNA + DNAm | DNAm fraction zero (unmeasured) | 102 | 0.0726 / 0.0718 | 0.11 | 0.22 |

**Table S71.** Stability of the attributions of the saved RNA and miRNA Logistic Regression models between cohorts. Attributions: gradient of the true-class score through the encoder times (input − TCGA training median), on the TCGA test samples and the CPTAC-3 tumors of the seven shared types. Bottom: the 25 miRNAs with the highest mean absolute attribution in TCGA, their rank in CPTAC-3, and their shift (CPTAC-3 − TCGA median, scaled units).

| Measure | miRNA | RNA |
| --- | --- | --- |
| features | 1881 | 60483 |
| Spearman importance TCGA vs CPTAC-3 | 0.926 | 0.830 |
| top-50 overlap TCGA vs CPTAC-3 | 16 | 9 |
| Spearman TCGA importance vs \|shift\| | 0.751 | 0.428 |
| attribution share of the 50 most shifted features, CPTAC-3 correct | 0.167 | 0.002 |
| attribution share of the 50 most shifted features, CPTAC-3 misclassified | 0.168 | 0.002 |
| CPTAC-3 misclassified | 289 | 32 |
| Spearman per-type importance, KIRC | 0.912 | 0.820 |
| Spearman per-type importance, LUAD | 0.915 | 0.820 |
| Spearman per-type importance, LUSC | 0.892 | 0.791 |
| Spearman per-type importance, PAAD | 0.895 | 0.761 |
| Spearman per-type importance, SKCM | 0.911 | 0.767 |
| Spearman per-type importance, STAD | 0.910 | 0.776 |
| Spearman per-type importance, UCEC | 0.913 | 0.772 |
| miRNA (top 25 in TCGA) | Rank in CPTAC-3 | Shift (scaled) |
| hsa-mir-205 | 5 | +0.122 |
| hsa-mir-196b | 16 | -0.056 |
| hsa-mir-215 | 25 | -0.016 |
| hsa-mir-141 | 3 | -0.230 |
| hsa-mir-944 | 173 | +0.006 |
| hsa-mir-10b | 17 | -0.148 |
| hsa-mir-33b | 210 | -0.079 |
| hsa-mir-194-2 | 70 | +0.086 |
| hsa-mir-511 | 39 | +0.144 |
| hsa-mir-135b | 6 | +0.467 |
| hsa-mir-6720 | 240 | -0.054 |
| hsa-mir-4652 | 318 | +0.029 |
| hsa-mir-1247 | 115 | -0.000 |
| hsa-mir-210 | 52 | -0.147 |
| hsa-mir-375 | 150 | -0.042 |
| hsa-mir-147b | 37 | +0.237 |
| hsa-mir-200c | 79 | +0.016 |
| hsa-mir-615 | 12 | +0.491 |
| hsa-mir-584 | 100 | -0.091 |
| hsa-mir-1269a | 212 | -0.060 |
| hsa-mir-885 | 47 | +0.134 |
| hsa-mir-149 | 219 | +0.056 |
| hsa-mir-196a-2 | 51 | +0.190 |
| hsa-mir-34c | 58 | +0.145 |
| hsa-mir-196a-1 | 76 | +0.150 |

**Table S72.** Metadata of the miRNA-seq files of TCGA and CPTAC-3 in the GDC (all files of the two programs; aligned reads and miRNA quantifications). Number of files by sequencing center, library preparation kit, library selection, read length, and processing workflow.

| Program | Field | Values (files) |
| --- | --- | --- |
| TCGA | Sequencing center | BCGSC (11,082); unc.edu (359) |
| TCGA | Library preparation kit | NEXTFLEX Small RNA Sequencing Kit V4 (351); NEXTflex Small RNA-Seq Kit v3 (8) |
| TCGA | Library selection | miRNA Size Fractionation (11,100); rRNA Depletion (341) |
| TCGA | Read length | 15.0 (11,082); 50.0 (359) |
| TCGA | Instrument | Illumina HiSeq 4000 (349); Illumina NextSeq (10) |
| TCGA | Workflow | BCGSC miRNA Profiling (11,441); BWA-aln (11,082); BWA (359) |
| TCGA | Annotation in file name | mirbase21 (11,082) |
| CPTAC-3 | Sequencing center | unc.edu (2,659); ACGT, Inc (10) |
| CPTAC-3 | Library preparation kit | NEXTflex Small RNA-Seq Kit v3 (1,794); TruSeq Stranded Total RNA Library Prep Kit with Ribo-Zero Gold (848); NEXTFLEX Small RNA Sequencing Kit V4 (17); TruSeq Small RNA Sample Preparation Kit (10) |
| CPTAC-3 | Library selection | miRNA Size Fractionation (2,111); rRNA Depletion (848); Other (10) |
| CPTAC-3 | Read length | 50.0 (2,659); 21.0 (300); 75.0 (10) |
| CPTAC-3 | Instrument | Illumina HiSeq 4000 (2,641); Illumina NextSeq (27); Illumina MiSeq (1) |
| CPTAC-3 | Workflow | BCGSC miRNA Profiling (2,969); BWA (2,969) |
| CPTAC-3 | Annotation in file name | not recorded |

**Table S73.** Library preparation kit of the miRNA-seq files of the 993 CPTAC-3 tumors (GDC metadata) and recall of the saved Logistic Regression classifiers by cancer type and kit. NEXTflex, NEXTflex Small RNA-Seq kit (v3 or v4); total RNA kit, TruSeq Stranded Total RNA Library Prep Kit with Ribo-Zero Gold; both kits, tumors with files of both kits.

| Cancer type | miRNA library kit | Tumors | Recall, miRNA LR | Recall, RNA LR | Recall, DNAm LR | Recall, triple-omics LR |
| --- | --- | --- | --- | --- | --- | --- |
| KIRC | NEXTflex only | 157 | 0.96 | 0.99 | 0.90 | 0.96 |
| KIRC | both kits | 40 | 0.95 | 1.00 | 0.97 | 1.00 |
| KIRC | total RNA kit only | 22 | 0.59 | 0.86 | 0.09 | 0.55 |
| LUAD | NEXTflex only | 177 | 0.97 | 0.96 | 0.44 | 0.96 |
| LUSC | NEXTflex only | 89 | 0.15 | 0.96 | 0.93 | 0.96 |
| PAAD | NEXTflex only | 80 | 0.30 | 0.97 | 0.74 | 0.80 |
| SKCM | NEXTflex only | 6 | 0.50 | 0.50 | 0.83 | 0.83 |
| SKCM | total RNA kit only | 64 | 0.95 | 0.97 | 0.98 | 0.98 |
| STAD | total RNA kit only | 140 | 0.19 | 0.96 | 0.89 | 0.64 |
| UCEC | NEXTflex only | 215 | 0.93 | 0.98 | 0.90 | 0.97 |
| UCEC | total RNA kit only | 3 | 0.67 | 1.00 | 0.67 | 1.00 |
| All seven types | NEXTflex only | 724 | 0.78 | 0.97 | 0.77 | 0.94 |
| All seven types | both kits | 40 | 0.95 | 1.00 | 0.97 | 1.00 |
| All seven types | total RNA kit only | 229 | 0.45 | 0.96 | 0.83 | 0.73 |

**Table S74.** Logistic Regression on the latent vectors of the saved single-omics VAEs, fitted on the training set or on the training and validation sets, for each regularization strength C and class weighting. Validation macro F1-score (the validation set is part of the fitting data in the second case), macro F1-score on the TCGA test set and CPTAC-3, and share of the summed absolute coefficients that falls on each omics block.

| Omics | C | Class weight | Fitted on | Validation | TCGA | CPTAC-3 (993) | Coefficient share (DNAm / RNA / miRNA) |
| --- | --- | --- | --- | --- | --- | --- | --- |
| DNAm | 0.01 | none | training | 0.919 | 0.927 | 0.827 | 1.00 / - / - |
| DNAm | 0.01 | none | training + validation | 0.929 | 0.930 | 0.828 | 1.00 / - / - |
| DNAm | 0.01 | balanced | training | 0.929 | 0.936 | 0.820 | 1.00 / - / - |
| DNAm | 0.01 | balanced | training + validation | 0.936 | 0.935 | 0.822 | 1.00 / - / - |
| DNAm | 0.1 | none | training | 0.927 | 0.934 | 0.829 | 1.00 / - / - |
| DNAm | 0.1 | none | training + validation | 0.944 | 0.934 | 0.827 | 1.00 / - / - |
| DNAm | 0.1 | balanced | training | 0.931 | 0.937 | 0.822 | 1.00 / - / - |
| DNAm | 0.1 | balanced | training + validation | 0.951 | 0.935 | 0.825 | 1.00 / - / - |
| DNAm | 1 | none | training | 0.925 | 0.938 | 0.827 | 1.00 / - / - |
| DNAm | 1 | none | training + validation | 0.959 | 0.932 | 0.830 | 1.00 / - / - |
| DNAm | 1 | balanced | training | 0.930 | 0.937 | 0.826 | 1.00 / - / - |
| DNAm | 1 | balanced | training + validation | 0.968 | 0.929 | 0.806 | 1.00 / - / - |
| DNAm | 10 | none | training | 0.922 | 0.935 | 0.829 | 1.00 / - / - |
| DNAm | 10 | none | training + validation | 0.985 | 0.930 | 0.800 | 1.00 / - / - |
| DNAm | 10 | balanced | training | 0.927 | 0.938 | 0.827 | 1.00 / - / - |
| DNAm | 10 | balanced | training + validation | 0.983 | 0.929 | 0.792 | 1.00 / - / - |
| RNA | 0.01 | none | training | 0.930 | 0.938 | 0.966 | - / 1.00 / - |
| RNA | 0.01 | none | training + validation | 0.938 | 0.940 | 0.963 | - / 1.00 / - |
| RNA | 0.01 | balanced | training | 0.940 | 0.936 | 0.965 | - / 1.00 / - |
| RNA | 0.01 | balanced | training + validation | 0.946 | 0.938 | 0.960 | - / 1.00 / - |
| RNA | 0.1 | none | training | 0.931 | 0.939 | 0.965 | - / 1.00 / - |
| RNA | 0.1 | none | training + validation | 0.951 | 0.942 | 0.963 | - / 1.00 / - |
| RNA | 0.1 | balanced | training | 0.940 | 0.935 | 0.964 | - / 1.00 / - |
| RNA | 0.1 | balanced | training + validation | 0.952 | 0.941 | 0.958 | - / 1.00 / - |
| RNA | 1 | none | training | 0.939 | 0.936 | 0.968 | - / 1.00 / - |
| RNA | 1 | none | training + validation | 0.967 | 0.948 | 0.950 | - / 1.00 / - |
| RNA | 1 | balanced | training | 0.946 | 0.936 | 0.966 | - / 1.00 / - |
| RNA | 1 | balanced | training + validation | 0.969 | 0.946 | 0.954 | - / 1.00 / - |
| RNA | 10 | none | training | 0.939 | 0.934 | 0.967 | - / 1.00 / - |
| RNA | 10 | none | training + validation | 0.979 | 0.943 | 0.909 | - / 1.00 / - |
| RNA | 10 | balanced | training | 0.940 | 0.937 | 0.965 | - / 1.00 / - |
| RNA | 10 | balanced | training + validation | 0.981 | 0.943 | 0.914 | - / 1.00 / - |
| miRNA | 0.01 | none | training | 0.925 | 0.927 | 0.681 | - / - / 1.00 |
| miRNA | 0.01 | none | training + validation | 0.929 | 0.934 | 0.695 | - / - / 1.00 |
| miRNA | 0.01 | balanced | training | 0.934 | 0.934 | 0.663 | - / - / 1.00 |
| miRNA | 0.01 | balanced | training + validation | 0.936 | 0.931 | 0.671 | - / - / 1.00 |
| miRNA | 0.1 | none | training | 0.930 | 0.936 | 0.660 | - / - / 1.00 |
| miRNA | 0.1 | none | training + validation | 0.945 | 0.941 | 0.664 | - / - / 1.00 |
| miRNA | 0.1 | balanced | training | 0.935 | 0.937 | 0.653 | - / - / 1.00 |
| miRNA | 0.1 | balanced | training + validation | 0.953 | 0.939 | 0.659 | - / - / 1.00 |
| miRNA | 1 | none | training | 0.930 | 0.931 | 0.647 | - / - / 1.00 |
| miRNA | 1 | none | training + validation | 0.972 | 0.939 | 0.612 | - / - / 1.00 |
| miRNA | 1 | balanced | training | 0.934 | 0.937 | 0.643 | - / - / 1.00 |
| miRNA | 1 | balanced | training + validation | 0.968 | 0.936 | 0.579 | - / - / 1.00 |
| miRNA | 10 | none | training | 0.924 | 0.929 | 0.628 | - / - / 1.00 |
| miRNA | 10 | none | training + validation | 0.986 | 0.932 | 0.566 | - / - / 1.00 |
| miRNA | 10 | balanced | training | 0.932 | 0.937 | 0.645 | - / - / 1.00 |
| miRNA | 10 | balanced | training + validation | 0.985 | 0.935 | 0.530 | - / - / 1.00 |
| DNAm + RNA | 0.01 | none | training | 0.943 | 0.948 | 0.952 | 0.45 / 0.55 / - |
| DNAm + RNA | 0.01 | none | training + validation | 0.953 | 0.949 | 0.934 | 0.45 / 0.55 / - |
| DNAm + RNA | 0.01 | balanced | training | 0.948 | 0.948 | 0.949 | 0.45 / 0.55 / - |
| DNAm + RNA | 0.01 | balanced | training + validation | 0.962 | 0.950 | 0.935 | 0.45 / 0.55 / - |
| DNAm + RNA | 0.1 | none | training | 0.949 | 0.947 | 0.957 | 0.43 / 0.57 / - |
| DNAm + RNA | 0.1 | none | training + validation | 0.965 | 0.956 | 0.908 | 0.46 / 0.54 / - |
| DNAm + RNA | 0.1 | balanced | training | 0.946 | 0.950 | 0.951 | 0.44 / 0.56 / - |
| DNAm + RNA | 0.1 | balanced | training + validation | 0.967 | 0.955 | 0.901 | 0.46 / 0.54 / - |
| DNAm + RNA | 1 | none | training | 0.947 | 0.948 | 0.957 | 0.42 / 0.58 / - |
| DNAm + RNA | 1 | none | training + validation | 0.982 | 0.954 | 0.909 | 0.50 / 0.50 / - |
| DNAm + RNA | 1 | balanced | training | 0.947 | 0.950 | 0.954 | 0.42 / 0.58 / - |
| DNAm + RNA | 1 | balanced | training + validation | 0.984 | 0.958 | 0.902 | 0.50 / 0.50 / - |
| DNAm + RNA | 10 | none | training | 0.947 | 0.945 | 0.957 | 0.42 / 0.58 / - |
| DNAm + RNA | 10 | none | training + validation | 0.997 | 0.946 | 0.892 | 0.50 / 0.50 / - |
| DNAm + RNA | 10 | balanced | training | 0.948 | 0.950 | 0.956 | 0.41 / 0.59 / - |
| DNAm + RNA | 10 | balanced | training + validation | 0.990 | 0.951 | 0.896 | 0.50 / 0.50 / - |
| DNAm + miRNA | 0.01 | none | training | 0.946 | 0.946 | 0.886 | 0.47 / - / 0.53 |
| DNAm + miRNA | 0.01 | none | training + validation | 0.960 | 0.947 | 0.867 | 0.48 / - / 0.52 |
| DNAm + miRNA | 0.01 | balanced | training | 0.948 | 0.948 | 0.855 | 0.48 / - / 0.52 |
| DNAm + miRNA | 0.01 | balanced | training + validation | 0.960 | 0.944 | 0.835 | 0.48 / - / 0.52 |
| DNAm + miRNA | 0.1 | none | training | 0.944 | 0.949 | 0.851 | 0.45 / - / 0.55 |
| DNAm + miRNA | 0.1 | none | training + validation | 0.977 | 0.950 | 0.789 | 0.45 / - / 0.55 |
| DNAm + miRNA | 0.1 | balanced | training | 0.951 | 0.949 | 0.832 | 0.46 / - / 0.54 |
| DNAm + miRNA | 0.1 | balanced | training + validation | 0.979 | 0.950 | 0.783 | 0.45 / - / 0.55 |
| DNAm + miRNA | 1 | none | training | 0.947 | 0.949 | 0.826 | 0.45 / - / 0.55 |
| DNAm + miRNA | 1 | none | training + validation | 0.991 | 0.947 | 0.672 | 0.44 / - / 0.56 |
| DNAm + miRNA | 1 | balanced | training | 0.950 | 0.945 | 0.792 | 0.46 / - / 0.54 |
| DNAm + miRNA | 1 | balanced | training + validation | 0.993 | 0.949 | 0.676 | 0.44 / - / 0.56 |
| DNAm + miRNA | 10 | none | training | 0.946 | 0.947 | 0.817 | 0.45 / - / 0.55 |
| DNAm + miRNA | 10 | none | training + validation | 0.996 | 0.947 | 0.642 | 0.46 / - / 0.54 |
| DNAm + miRNA | 10 | balanced | training | 0.945 | 0.947 | 0.785 | 0.46 / - / 0.54 |
| DNAm + miRNA | 10 | balanced | training + validation | 0.996 | 0.945 | 0.636 | 0.45 / - / 0.55 |
| RNA + miRNA | 0.01 | none | training | 0.939 | 0.956 | 0.943 | - / 0.52 / 0.48 |
| RNA + miRNA | 0.01 | none | training + validation | 0.954 | 0.959 | 0.937 | - / 0.53 / 0.47 |
| RNA + miRNA | 0.01 | balanced | training | 0.945 | 0.953 | 0.920 | - / 0.53 / 0.47 |
| RNA + miRNA | 0.01 | balanced | training + validation | 0.961 | 0.959 | 0.910 | - / 0.53 / 0.47 |
| RNA + miRNA | 0.1 | none | training | 0.945 | 0.953 | 0.921 | - / 0.53 / 0.47 |
| RNA + miRNA | 0.1 | none | training + validation | 0.977 | 0.958 | 0.830 | - / 0.49 / 0.51 |
| RNA + miRNA | 0.1 | balanced | training | 0.947 | 0.954 | 0.909 | - / 0.53 / 0.47 |
| RNA + miRNA | 0.1 | balanced | training + validation | 0.979 | 0.959 | 0.840 | - / 0.48 / 0.52 |
| RNA + miRNA | 1 | none | training | 0.947 | 0.952 | 0.908 | - / 0.53 / 0.47 |
| RNA + miRNA | 1 | none | training + validation | 0.993 | 0.954 | 0.760 | - / 0.44 / 0.56 |
| RNA + miRNA | 1 | balanced | training | 0.949 | 0.951 | 0.900 | - / 0.53 / 0.47 |
| RNA + miRNA | 1 | balanced | training + validation | 0.992 | 0.953 | 0.738 | - / 0.43 / 0.57 |
| RNA + miRNA | 10 | none | training | 0.947 | 0.952 | 0.908 | - / 0.53 / 0.47 |
| RNA + miRNA | 10 | none | training + validation | 0.996 | 0.948 | 0.770 | - / 0.47 / 0.53 |
| RNA + miRNA | 10 | balanced | training | 0.948 | 0.952 | 0.898 | - / 0.53 / 0.47 |
| RNA + miRNA | 10 | balanced | training + validation | 0.996 | 0.953 | 0.754 | - / 0.45 / 0.55 |
| RNA + miRNA + DNAm | 0.01 | none | training | 0.943 | 0.956 | 0.954 | 0.31 / 0.36 / 0.33 |
| RNA + miRNA + DNAm | 0.01 | none | training + validation | 0.967 | 0.961 | 0.935 | 0.30 / 0.36 / 0.34 |
| RNA + miRNA + DNAm | 0.01 | balanced | training | 0.952 | 0.960 | 0.947 | 0.31 / 0.37 / 0.33 |
| RNA + miRNA + DNAm | 0.01 | balanced | training + validation | 0.966 | 0.960 | 0.925 | 0.30 / 0.36 / 0.34 |
| RNA + miRNA + DNAm | 0.1 | none | training | 0.955 | 0.959 | 0.948 | 0.30 / 0.37 / 0.33 |
| RNA + miRNA + DNAm | 0.1 | none | training + validation | 0.981 | 0.959 | 0.862 | 0.29 / 0.32 / 0.39 |
| RNA + miRNA + DNAm | 0.1 | balanced | training | 0.950 | 0.957 | 0.941 | 0.30 / 0.37 / 0.33 |
| RNA + miRNA + DNAm | 0.1 | balanced | training + validation | 0.984 | 0.959 | 0.891 | 0.29 / 0.31 / 0.40 |
| RNA + miRNA + DNAm | 1 | none | training | 0.951 | 0.958 | 0.945 | 0.30 / 0.37 / 0.33 |
| RNA + miRNA + DNAm | 1 | none | training + validation | 0.997 | 0.955 | 0.768 | 0.29 / 0.29 / 0.42 |
| RNA + miRNA + DNAm | 1 | balanced | training | 0.950 | 0.958 | 0.935 | 0.31 / 0.37 / 0.33 |
| RNA + miRNA + DNAm | 1 | balanced | training + validation | 0.997 | 0.955 | 0.765 | 0.29 / 0.28 / 0.43 |
| RNA + miRNA + DNAm | 10 | none | training | 0.951 | 0.958 | 0.944 | 0.30 / 0.37 / 0.33 |
| RNA + miRNA + DNAm | 10 | none | training + validation | 1.000 | 0.952 | 0.760 | 0.31 / 0.30 / 0.39 |
| RNA + miRNA + DNAm | 10 | balanced | training | 0.950 | 0.958 | 0.932 | 0.31 / 0.37 / 0.33 |
| RNA + miRNA + DNAm | 10 | balanced | training + validation | 0.999 | 0.958 | 0.751 | 0.30 / 0.30 / 0.39 |

**Table S75.** Dispersion of the latent vectors of the saved single-omics VAEs (trained on the training set): mean Euclidean distance of each sample to the training centroid of its class, and accuracy of assigning each sample to the nearest training class centroid.

| Omics | Set | Samples | Mean distance to class centroid | Nearest-centroid accuracy |
| --- | --- | --- | --- | --- |
| RNA | TCGA training | 6,187 | 1.73 | 1.000 |
| RNA | TCGA validation | 2,063 | 2.43 | 0.960 |
| RNA | TCGA test | 2,063 | 2.45 | 0.953 |
| RNA | CPTAC-3 (993) | 993 | 4.19 | 0.959 |
| RNA | CPTAC-3 (490) | 490 | 4.62 | 0.953 |
| DNAm | TCGA training | 6,187 | 2.70 | 0.997 |
| DNAm | TCGA validation | 2,063 | 3.20 | 0.951 |
| DNAm | TCGA test | 2,063 | 3.27 | 0.952 |
| DNAm | CPTAC-3 (993) | 993 | 5.30 | 0.796 |
| DNAm | CPTAC-3 (490) | 490 | 5.07 | 0.831 |
| miRNA | TCGA training | 6,187 | 2.45 | 1.000 |
| miRNA | TCGA validation | 2,063 | 3.22 | 0.947 |
| miRNA | TCGA test | 2,063 | 3.25 | 0.945 |
| miRNA | CPTAC-3 (993) | 993 | 8.26 | 0.686 |
| miRNA | CPTAC-3 (490) | 490 | 8.72 | 0.627 |

**Table S76.** Logistic Regression on the 10,000 most variable genes with log2(count+1) or log2(CPM+1) values, with the library size computed over all genes, over the genes in GENCODE v36, or over protein-coding genes. Regularization C chosen on the validation set; number of selected genes absent from GENCODE v36; share of CPTAC-3 values outside the range of the TCGA training data.

| Normalization | C | Selected genes absent from GENCODE v36 | TCGA | CPTAC-3 (490) | CPTAC-3 (993) | Share of CPTAC-3 values outside training range |
| --- | --- | --- | --- | --- | --- | --- |
| log2(count+1) | 0.01 | 177 | 0.951 | 0.932 | 0.930 | 0.001 |
| log2(CPM+1), library size over all genes | 0.1 | 50 | 0.950 | 0.805 | 0.791 | 0.003 |
| log2(CPM+1), library size over genes in GENCODE v36 | 0.1 | 50 | 0.947 | 0.808 | 0.793 | 0.003 |
| log2(CPM+1), library size over protein-coding genes | 0.1 | 50 | 0.948 | 0.809 | 0.795 | 0.003 |

**Table S77.** RNA-seq library composition of the TCGA partitions and CPTAC-3 (medians over samples; detected genes, genes with at least one count).

| Set | Total counts (millions) | Share of counts in protein-coding genes | Share of counts in genes absent from GENCODE v36 | Detected genes |
| --- | --- | --- | --- | --- |
| TCGA training | 54.5 | 0.971 | 0.001 | 32,031 |
| TCGA validation | 55.0 | 0.971 | 0.001 | 32,019 |
| TCGA test | 55.1 | 0.971 | 0.001 | 32,001 |
| CPTAC-3 (993) | 40.2 | 0.914 | 0.000 | 47,592 |
| CPTAC-3 (490) | 40.9 | 0.912 | 0.000 | 47,644 |

**Table S78.** Re-processing check: 256 TCGA test samples were downloaded again from the GDC and processed with the pipeline used for the external cohorts (RNA-seq counts from the STAR alignment with GENCODE v36 instead of the GENCODE v22 values used in training). Macro F1-score of every saved model on these samples with the original and the re-processed values, and the share of samples with the same predicted class.

| Omics | Model | Macro F1, original values | Macro F1, re-processed | Difference | Same prediction |
| --- | --- | --- | --- | --- | --- |
| DNAm | Integrated VAE | 0.880 | 0.838 | -0.042 | 94.1% |
| DNAm | Logistic Regression | 0.904 | 0.892 | -0.012 | 96.9% |
| DNAm | Random Forest | 0.903 | 0.890 | -0.013 | 97.3% |
| DNAm | SVM | 0.916 | 0.892 | -0.024 | 96.9% |
| DNAm | XGBoost | 0.884 | 0.867 | -0.017 | 96.5% |
| RNA | Integrated VAE | 0.942 | 0.927 | -0.015 | 98.0% |
| RNA | Logistic Regression | 0.935 | 0.939 | +0.004 | 98.0% |
| RNA | Random Forest | 0.935 | 0.927 | -0.008 | 98.8% |
| RNA | SVM | 0.924 | 0.916 | -0.008 | 98.4% |
| RNA | XGBoost | 0.927 | 0.908 | -0.019 | 96.9% |
| miRNA | Integrated VAE | 0.853 | 0.853 | +0.000 | 100.0% |
| miRNA | Logistic Regression | 0.896 | 0.896 | +0.000 | 100.0% |
| miRNA | Random Forest | 0.896 | 0.896 | +0.000 | 100.0% |
| miRNA | SVM | 0.901 | 0.901 | +0.000 | 100.0% |
| miRNA | XGBoost | 0.892 | 0.892 | +0.000 | 100.0% |
| DNAm + RNA | Integrated VAE | 0.935 | 0.920 | -0.015 | 97.3% |
| DNAm + RNA | Logistic Regression | 0.954 | 0.943 | -0.012 | 98.8% |
| DNAm + RNA | Random Forest | 0.939 | 0.946 | +0.008 | 98.4% |
| DNAm + RNA | SVM | 0.951 | 0.947 | -0.004 | 99.2% |
| DNAm + RNA | XGBoost | 0.943 | 0.923 | -0.020 | 95.3% |
| DNAm + miRNA | Integrated VAE | 0.888 | 0.870 | -0.018 | 96.9% |
| DNAm + miRNA | Logistic Regression | 0.919 | 0.912 | -0.007 | 98.4% |
| DNAm + miRNA | Random Forest | 0.912 | 0.904 | -0.008 | 99.2% |
| DNAm + miRNA | SVM | 0.919 | 0.915 | -0.004 | 98.8% |
| DNAm + miRNA | XGBoost | 0.908 | 0.900 | -0.007 | 98.0% |
| RNA + miRNA | Integrated VAE | 0.946 | 0.942 | -0.004 | 98.8% |
| RNA + miRNA | Logistic Regression | 0.954 | 0.954 | +0.000 | 100.0% |
| RNA + miRNA | Random Forest | 0.940 | 0.941 | +0.001 | 98.4% |
| RNA + miRNA | SVM | 0.954 | 0.958 | +0.004 | 99.6% |
| RNA + miRNA | XGBoost | 0.944 | 0.944 | +0.000 | 99.2% |
| RNA + miRNA + DNAm | Integrated VAE | 0.928 | 0.925 | -0.003 | 99.6% |
| RNA + miRNA + DNAm | Logistic Regression | 0.962 | 0.958 | -0.004 | 99.6% |
| RNA + miRNA + DNAm | Random Forest | 0.943 | 0.943 | +0.001 | 99.2% |
| RNA + miRNA + DNAm | SVM | 0.958 | 0.951 | -0.008 | 99.2% |
| RNA + miRNA + DNAm | XGBoost | 0.955 | 0.951 | -0.004 | 98.8% |

**Table S79.** Diagnoses of the 219 CPTAC-3 tumors labeled KIRC (GDC clinical data) by miRNA library kit, and macro F1-score of the saved Logistic Regression models on all 993 CPTAC-3 tumors with and without the 21 tumors with another diagnosis than renal cell carcinoma. The other six types had a single diagnosis each (adenocarcinoma, squamous cell carcinoma, infiltrating duct carcinoma, malignant melanoma, adenocarcinoma, and endometrioid adenocarcinoma). Predicted classes of the 21 tumors are given for the single-omics models.

| Primary diagnosis | NEXTflex only | Both kits | Total RNA kit only | Total |
| --- | --- | --- | --- | --- |
| Hereditary leiomyomatosis & RCC-associated renal cell carcinoma | 0 | 0 | 1 | 1 |
| Oncocytoma | 0 | 0 | 15 | 15 |
| Renal cell carcinoma, NOS | 157 | 40 | 1 | 198 |
| Unknown | 0 | 0 | 5 | 5 |
| Model | Macro F1, all 993 | Macro F1, without the 21 | Predicted class of the 21 |  |
| DNAm, Logistic Regression | 0.825 | 0.831 | KICH 14; KIRP 3; KIRC 2 |  |
| RNA, Logistic Regression | 0.968 | 0.970 | KIRC 18; SKCM 1; MESO 1 |  |
| miRNA, Logistic Regression | 0.691 | 0.695 | KIRC 13; KICH 3; KIRP 2 |  |
| DNAm + RNA, Logistic Regression | 0.946 | 0.947 |  |  |
| DNAm + miRNA, Logistic Regression | 0.709 | 0.711 |  |  |
| RNA + miRNA, Logistic Regression | 0.812 | 0.813 |  |  |
| RNA + miRNA + DNAm, Logistic Regression | 0.925 | 0.929 |  |  |

**Table S80.** Genes absent from the GEO RNA-seq counts. For each GEO RNA-seq cohort, the genes without counts in that cohort were given their GEO value in the TCGA test samples, which were then scored with the saved RNA models. Recall of the classes of the cohort and macro F1-score over all 33 classes, with all genes and with the genes of the cohort only, and the share of test samples whose prediction changed.

| Cohort (genes present of 60,483) | Model | Class | TCGA test samples | Recall: all genes → cohort genes | Macro F1, 33 classes: all genes → cohort genes | Predictions changed |
| --- | --- | --- | --- | --- | --- | --- |
| GSE124535 (24,612 genes) | Logistic Regression | LIHC | 74 | 0.919 → 0.973 | 0.936 → 0.751 | 14.0% |
| GSE124535 (24,612 genes) | Random Forest | LIHC | 74 | 0.932 → 0.986 | 0.940 → 0.738 | 17.2% |
| GSE124535 (24,612 genes) | SVM | LIHC | 74 | 0.932 → 0.986 | 0.940 → 0.755 | 15.1% |
| GSE124535 (24,612 genes) | XGBoost | LIHC | 74 | 0.932 → 1.000 | 0.939 → 0.693 | 17.7% |
| GSE124535 (24,612 genes) | Integrated VAE | LIHC | 74 | 0.946 → 0.986 | 0.933 → 0.739 | 16.4% |
| GSE254566 (25,272 genes) | Logistic Regression | KIRC | 103 | 0.951 → 0.932 | 0.936 → 0.753 | 13.6% |
| GSE254566 (25,272 genes) | Random Forest | KIRC | 103 | 0.951 → 0.883 | 0.940 → 0.744 | 15.9% |
| GSE254566 (25,272 genes) | SVM | KIRC | 103 | 0.951 → 0.932 | 0.940 → 0.763 | 14.6% |
| GSE254566 (25,272 genes) | XGBoost | KIRC | 103 | 0.981 → 0.932 | 0.939 → 0.696 | 17.3% |
| GSE254566 (25,272 genes) | Integrated VAE | KIRC | 103 | 0.981 → 0.981 | 0.933 → 0.743 | 15.8% |
| GSE79668 (25,602 genes) | Logistic Regression | PAAD | 36 | 1.000 → 1.000 | 0.936 → 0.753 | 13.7% |
| GSE79668 (25,602 genes) | Random Forest | PAAD | 36 | 1.000 → 1.000 | 0.940 → 0.745 | 15.9% |
| GSE79668 (25,602 genes) | SVM | PAAD | 36 | 1.000 → 0.944 | 0.940 → 0.761 | 14.6% |
| GSE79668 (25,602 genes) | XGBoost | PAAD | 36 | 1.000 → 0.944 | 0.939 → 0.698 | 17.3% |
| GSE79668 (25,602 genes) | Integrated VAE | PAAD | 36 | 1.000 → 0.972 | 0.933 → 0.746 | 15.5% |
| GSE81089 (25,184 genes) | Logistic Regression | LUAD | 102 | 0.990 → 1.000 | 0.936 → 0.753 | 13.7% |
| GSE81089 (25,184 genes) | Logistic Regression | LUSC | 95 | 0.905 → 0.832 | 0.936 → 0.753 | 13.7% |
| GSE81089 (25,184 genes) | Random Forest | LUAD | 102 | 0.990 → 0.971 | 0.940 → 0.746 | 15.9% |
| GSE81089 (25,184 genes) | Random Forest | LUSC | 95 | 0.895 → 0.811 | 0.940 → 0.746 | 15.9% |
| GSE81089 (25,184 genes) | SVM | LUAD | 102 | 0.990 → 0.971 | 0.940 → 0.761 | 14.6% |
| GSE81089 (25,184 genes) | SVM | LUSC | 95 | 0.905 → 0.853 | 0.940 → 0.761 | 14.6% |
| GSE81089 (25,184 genes) | XGBoost | LUAD | 102 | 0.990 → 0.990 | 0.939 → 0.693 | 17.3% |
| GSE81089 (25,184 genes) | XGBoost | LUSC | 95 | 0.916 → 0.821 | 0.939 → 0.693 | 17.3% |
| GSE81089 (25,184 genes) | Integrated VAE | LUAD | 102 | 0.980 → 0.961 | 0.933 → 0.744 | 15.6% |
| GSE81089 (25,184 genes) | Integrated VAE | LUSC | 95 | 0.926 → 0.874 | 0.933 → 0.744 | 15.6% |

**Table S81.** CPTAC-3 tumor-adjacent normal tissue (solid tissue normal samples in the GDC) scored with the saved models after the same processing as the CPTAC-3 tumors. Share of samples called Normal, overall and by the cancer type of the case (types with at least 15 samples among the scored CPTAC-3 cases; other: cases of other CPTAC-3 cancer types), and the most frequent other calls. Last block: share of the 993 CPTAC-3 tumors called Normal by the same models.

| Samples | Omics | Model | n | Called Normal | Called Normal by cancer type of the case, share (n) | Most frequent other calls |
| --- | --- | --- | --- | --- | --- | --- |
| Normal tissue with RNA | RNA | Integrated VAE | 798 | 0.719 | KIRC 0.87 (146); LUAD 0.88 (178); LUSC 0.74 (81); PAAD 0.05 (22); SKCM 0.44 (27); STAD 0.33 (27); UCEC 1.00 (37); other 0.61 (280) | LUSC 57; STAD 54; PAAD 50; KIRC 21; LGG 18 |
| Normal tissue with RNA | RNA | Logistic Regression | 798 | 0.820 | KIRC 0.99 (146); LUAD 0.92 (178); LUSC 0.83 (81); PAAD 0.09 (22); SKCM 0.70 (27); STAD 0.74 (27); UCEC 1.00 (37); other 0.72 (280) | PAAD 51; LUAD 34; LGG 19; STAD 8; HNSC 7 |
| Normal tissue with RNA | RNA | Random Forest | 798 | 0.842 | KIRC 0.97 (146); LUAD 0.98 (178); LUSC 0.95 (81); PAAD 0.09 (22); SKCM 0.70 (27); STAD 0.81 (27); UCEC 1.00 (37); other 0.71 (280) | PAAD 51; ESCA 28; LGG 14; THYM 12; STAD 4 |
| Normal tissue with RNA | RNA | SVM | 798 | 0.764 | KIRC 0.98 (146); LUAD 0.87 (178); LUSC 0.75 (81); PAAD 0.09 (22); SKCM 0.56 (27); STAD 0.74 (27); UCEC 0.89 (37); other 0.65 (280) | BRCA 70; PAAD 47; LUAD 23; LGG 19; UCEC 8 |
| Normal tissue with RNA | RNA | XGBoost | 798 | 0.870 | KIRC 0.89 (146); LUAD 0.96 (178); LUSC 0.90 (81); PAAD 0.45 (22); SKCM 0.93 (27); STAD 0.85 (27); UCEC 1.00 (37); other 0.81 (280) | PAAD 21; LGG 18; KIRC 16; LUSC 13; LUAD 11 |
| Normal tissue with miRNA | miRNA | Integrated VAE | 775 | 0.564 | KIRC 0.99 (145); LUAD 0.26 (176); LUSC 0.32 (81); PAAD 0.19 (21); SKCM 0.52 (27); STAD 0.63 (27); UCEC 0.97 (37); other 0.58 (261) | UCEC 132; LUAD 104; ESCA 23; LIHC 22; PAAD 19 |
| Normal tissue with miRNA | miRNA | Logistic Regression | 775 | 0.539 | KIRC 0.99 (145); LUAD 0.19 (176); LUSC 0.35 (81); PAAD 0.33 (21); SKCM 0.56 (27); STAD 0.78 (27); UCEC 0.65 (37); other 0.56 (261) | LUAD 180; MESO 56; SARC 32; ESCA 25; LGG 15 |
| Normal tissue with miRNA | miRNA | Random Forest | 775 | 0.559 | KIRC 0.98 (145); LUAD 0.32 (176); LUSC 0.46 (81); PAAD 0.19 (21); SKCM 0.37 (27); STAD 0.59 (27); UCEC 0.68 (37); other 0.54 (261) | ESCA 111; LUAD 75; MESO 43; SARC 37; TGCT 19 |
| Normal tissue with miRNA | miRNA | SVM | 775 | 0.596 | KIRC 0.98 (145); LUAD 0.39 (176); LUSC 0.52 (81); PAAD 0.24 (21); SKCM 0.41 (27); STAD 0.70 (27); UCEC 0.59 (37); other 0.59 (261) | LUAD 147; SARC 53; MESO 27; ESCA 19; LGG 15 |
| Normal tissue with miRNA | miRNA | XGBoost | 775 | 0.568 | KIRC 0.99 (145); LUAD 0.20 (176); LUSC 0.31 (81); PAAD 0.76 (21); SKCM 0.56 (27); STAD 0.96 (27); UCEC 0.51 (37); other 0.62 (261) | LUAD 209; SARC 30; CESC 28; KIRC 13; LGG 12 |
| Normal tissue with DNAm | DNAm | Integrated VAE | 700 | 0.840 | KIRC 1.00 (141); LUAD 0.94 (169); LUSC 0.90 (79); PAAD 0.24 (41); SKCM 0.97 (30); STAD 0.57 (35); other 0.77 (205) | PAAD 48; STAD 14; LUSC 13; HNSC 9; BRCA 8 |
| Normal tissue with DNAm | DNAm | Logistic Regression | 700 | 0.711 | KIRC 1.00 (141); LUAD 0.83 (169); LUSC 0.51 (79); PAAD 0.15 (41); SKCM 0.97 (30); STAD 0.34 (35); other 0.63 (205) | MESO 90; PAAD 63; STAD 27; HNSC 7; LUSC 5 |
| Normal tissue with DNAm | DNAm | Random Forest | 700 | 0.791 | KIRC 1.00 (141); LUAD 0.92 (169); LUSC 0.77 (79); PAAD 0.15 (41); SKCM 1.00 (30); STAD 0.37 (35); other 0.72 (205) | PAAD 62; LUSC 28; STAD 26; MESO 15; HNSC 6 |
| Normal tissue with DNAm | DNAm | SVM | 700 | 0.694 | KIRC 1.00 (141); LUAD 0.77 (169); LUSC 0.47 (79); PAAD 0.15 (41); SKCM 1.00 (30); STAD 0.37 (35); other 0.63 (205) | MESO 109; PAAD 63; STAD 26; HNSC 6; LUAD 4 |
| Normal tissue with DNAm | DNAm | XGBoost | 700 | 0.844 | KIRC 1.00 (141); LUAD 0.95 (169); LUSC 0.92 (79); PAAD 0.17 (41); SKCM 1.00 (30); STAD 0.43 (35); other 0.80 (205) | PAAD 53; STAD 24; LUSC 17; HNSC 6; LUAD 4 |
| Normal tissue, all three layers | RNA | Integrated VAE | 615 | 0.750 | KIRC 0.86 (133); LUAD 0.89 (166); LUSC 0.77 (77); PAAD 0.00 (16); SKCM 0.33 (21); STAD 0.33 (27); other 0.71 (175) | LUSC 48; STAD 38; PAAD 29; KIRC 19; LUAD 9 |
| Normal tissue, all three layers | miRNA | Integrated VAE | 615 | 0.535 | KIRC 0.98 (133); LUAD 0.25 (166); LUSC 0.34 (77); PAAD 0.06 (16); SKCM 0.48 (21); STAD 0.63 (27); other 0.58 (175) | UCEC 122; LUAD 97; ESCA 20; PAAD 16; LIHC 13 |
| Normal tissue, all three layers | DNAm | Integrated VAE | 615 | 0.873 | KIRC 1.00 (133); LUAD 0.94 (166); LUSC 0.90 (77); PAAD 0.25 (16); SKCM 0.95 (21); STAD 0.59 (27); other 0.79 (175) | PAAD 20; LUSC 13; STAD 9; HNSC 9; BRCA 8 |
| Normal tissue, all three layers | DNAm | Logistic Regression | 615 | 0.748 | KIRC 1.00 (133); LUAD 0.83 (166); LUSC 0.49 (77); PAAD 0.19 (16); SKCM 0.95 (21); STAD 0.37 (27); other 0.68 (175) | MESO 90; PAAD 25; STAD 18; HNSC 7; LUSC 5 |
| Normal tissue, all three layers | DNAm | Random Forest | 615 | 0.839 | KIRC 1.00 (133); LUAD 0.92 (166); LUSC 0.77 (77); PAAD 0.19 (16); SKCM 1.00 (21); STAD 0.41 (27); other 0.78 (175) | LUSC 28; PAAD 24; STAD 17; MESO 15; HNSC 6 |
| Normal tissue, all three layers | DNAm | SVM | 615 | 0.728 | KIRC 1.00 (133); LUAD 0.77 (166); LUSC 0.45 (77); PAAD 0.19 (16); SKCM 1.00 (21); STAD 0.41 (27); other 0.67 (175) | MESO 109; PAAD 25; STAD 17; HNSC 6; LUAD 4 |
| Normal tissue, all three layers | DNAm | XGBoost | 615 | 0.891 | KIRC 1.00 (133); LUAD 0.95 (166); LUSC 0.92 (77); PAAD 0.25 (16); SKCM 1.00 (21); STAD 0.48 (27); other 0.85 (175) | PAAD 20; LUSC 17; STAD 15; HNSC 6; LUAD 4 |
| Normal tissue, all three layers | RNA | Logistic Regression | 615 | 0.857 | KIRC 0.99 (133); LUAD 0.92 (166); LUSC 0.86 (77); PAAD 0.00 (16); SKCM 0.67 (21); STAD 0.74 (27); other 0.81 (175) | PAAD 31; LUAD 27; STAD 7; HNSC 6; BRCA 5 |
| Normal tissue, all three layers | RNA | Random Forest | 615 | 0.885 | KIRC 0.97 (133); LUAD 0.98 (166); LUSC 0.97 (77); PAAD 0.00 (16); SKCM 0.67 (21); STAD 0.81 (27); other 0.81 (175) | PAAD 31; ESCA 15; THYM 7; STAD 4; LUAD 3 |
| Normal tissue, all three layers | RNA | SVM | 615 | 0.802 | KIRC 0.98 (133); LUAD 0.87 (166); LUSC 0.78 (77); PAAD 0.00 (16); SKCM 0.48 (21); STAD 0.74 (27); other 0.74 (175) | BRCA 52; PAAD 31; LUAD 18; HNSC 6; STAD 6 |
| Normal tissue, all three layers | RNA | XGBoost | 615 | 0.891 | KIRC 0.89 (133); LUAD 0.95 (166); LUSC 0.92 (77); PAAD 0.38 (16); SKCM 0.95 (21); STAD 0.85 (27); other 0.87 (175) | KIRC 15; PAAD 15; LUSC 10; LUAD 9; HNSC 5 |
| Normal tissue, all three layers | miRNA | Logistic Regression | 615 | 0.533 | KIRC 0.99 (133); LUAD 0.18 (166); LUSC 0.35 (77); PAAD 0.25 (16); SKCM 0.52 (21); STAD 0.78 (27); other 0.59 (175) | LUAD 171; MESO 54; ESCA 21; PAAD 6; SKCM 6 |
| Normal tissue, all three layers | miRNA | Random Forest | 615 | 0.563 | KIRC 0.99 (133); LUAD 0.32 (166); LUSC 0.47 (77); PAAD 0.06 (16); SKCM 0.38 (21); STAD 0.59 (27); other 0.57 (175) | ESCA 101; LUAD 69; MESO 41; TGCT 18; PAAD 13 |
| Normal tissue, all three layers | miRNA | SVM | 615 | 0.611 | KIRC 0.98 (133); LUAD 0.37 (166); LUSC 0.52 (77); PAAD 0.06 (16); SKCM 0.38 (21); STAD 0.70 (27); other 0.66 (175) | LUAD 140; MESO 26; SARC 17; ESCA 16; ACC 11 |
| Normal tissue, all three layers | miRNA | XGBoost | 615 | 0.571 | KIRC 0.99 (133); LUAD 0.19 (166); LUSC 0.32 (77); PAAD 0.81 (16); SKCM 0.52 (21); STAD 0.96 (27); other 0.64 (175) | LUAD 198; CESC 22; KIRC 11; MESO 8; SKCM 6 |
| Normal tissue, all three layers | DNAm + RNA | Logistic Regression | 615 | 0.886 | KIRC 1.00 (133); LUAD 0.96 (166); LUSC 0.95 (77); PAAD 0.06 (16); SKCM 0.95 (21); STAD 0.63 (27); other 0.81 (175) | PAAD 29; STAD 10; MESO 9; HNSC 7; LUAD 5 |
| Normal tissue, all three layers | DNAm + RNA | Random Forest | 615 | 0.878 | KIRC 0.99 (133); LUAD 0.96 (166); LUSC 0.92 (77); PAAD 0.00 (16); SKCM 0.95 (21); STAD 0.59 (27); other 0.81 (175) | PAAD 33; MESO 15; STAD 10; ESCA 4; SKCM 3 |
| Normal tissue, all three layers | DNAm + RNA | SVM | 615 | 0.852 | KIRC 1.00 (133); LUAD 0.93 (166); LUSC 0.79 (77); PAAD 0.19 (16); SKCM 1.00 (21); STAD 0.59 (27); other 0.77 (175) | MESO 35; PAAD 27; STAD 11; HNSC 7; LUAD 4 |
| Normal tissue, all three layers | DNAm + RNA | XGBoost | 615 | 0.841 | KIRC 0.95 (133); LUAD 0.89 (166); LUSC 0.84 (77); PAAD 0.19 (16); SKCM 0.95 (21); STAD 0.63 (27); other 0.79 (175) | PAAD 23; LUSC 15; LUAD 14; LIHC 11; STAD 10 |
| Normal tissue, all three layers | DNAm + RNA | Integrated VAE | 615 | 0.945 | KIRC 1.00 (133); LUAD 0.95 (166); LUSC 0.92 (77); PAAD 0.88 (16); SKCM 0.95 (21); STAD 0.93 (27); other 0.92 (175) | LUAD 17; HNSC 7; LUSC 3; ESCA 2; STAD 2 |
| Normal tissue, all three layers | DNAm + miRNA | Logistic Regression | 615 | 0.928 | KIRC 0.99 (133); LUAD 0.92 (166); LUSC 0.94 (77); PAAD 0.94 (16); SKCM 0.95 (21); STAD 0.89 (27); other 0.89 (175) | MESO 17; LUAD 9; ESCA 5; HNSC 4; SKCM 3 |
| Normal tissue, all three layers | DNAm + miRNA | Random Forest | 615 | 0.735 | KIRC 1.00 (133); LUAD 0.69 (166); LUSC 0.56 (77); PAAD 0.00 (16); SKCM 0.90 (21); STAD 0.63 (27); other 0.72 (175) | LUAD 53; MESO 34; ESCA 26; PAAD 18; LUSC 13 |
| Normal tissue, all three layers | DNAm + miRNA | SVM | 615 | 0.719 | KIRC 1.00 (133); LUAD 0.69 (166); LUSC 0.51 (77); PAAD 0.19 (16); SKCM 0.95 (21); STAD 0.56 (27); other 0.67 (175) | MESO 110; PAAD 20; LUAD 14; ESCA 9; STAD 7 |
| Normal tissue, all three layers | DNAm + miRNA | XGBoost | 615 | 0.896 | KIRC 1.00 (133); LUAD 0.93 (166); LUSC 0.83 (77); PAAD 0.88 (16); SKCM 0.90 (21); STAD 0.74 (27); other 0.84 (175) | MESO 25; LUAD 10; STAD 7; SKCM 6; HNSC 5 |
| Normal tissue, all three layers | DNAm + miRNA | Integrated VAE | 615 | 0.712 | KIRC 1.00 (133); LUAD 0.71 (166); LUSC 0.42 (77); PAAD 0.19 (16); SKCM 0.95 (21); STAD 0.41 (27); other 0.69 (175) | LUSC 108; PAAD 22; STAD 17; LUAD 13; HNSC 7 |
| Normal tissue, all three layers | RNA + miRNA | Logistic Regression | 615 | 0.920 | KIRC 1.00 (133); LUAD 0.87 (166); LUSC 0.87 (77); PAAD 0.88 (16); SKCM 0.86 (21); STAD 0.96 (27); other 0.94 (175) | LUAD 35; ESCA 3; HNSC 3; LGG 2; PAAD 2 |
| Normal tissue, all three layers | RNA + miRNA | Random Forest | 615 | 0.797 | KIRC 0.98 (133); LUAD 0.83 (166); LUSC 0.77 (77); PAAD 0.00 (16); SKCM 0.48 (21); STAD 0.89 (27); other 0.73 (175) | ESCA 68; PAAD 21; LUAD 20; TGCT 9; LGG 2 |
| Normal tissue, all three layers | RNA + miRNA | SVM | 615 | 0.852 | KIRC 0.98 (133); LUAD 0.83 (166); LUSC 0.71 (77); PAAD 0.69 (16); SKCM 0.86 (21); STAD 0.85 (27); other 0.85 (175) | LUAD 66; PAAD 6; HNSC 5; ESCA 4; STAD 3 |
| Normal tissue, all three layers | RNA + miRNA | XGBoost | 615 | 0.920 | KIRC 0.98 (133); LUAD 0.92 (166); LUSC 0.87 (77); PAAD 0.81 (16); SKCM 0.95 (21); STAD 0.89 (27); other 0.90 (175) | LUAD 23; HNSC 5; LUSC 5; KIRC 3; PAAD 3 |
| Normal tissue, all three layers | RNA + miRNA | Integrated VAE | 615 | 0.966 | KIRC 1.00 (133); LUAD 0.99 (166); LUSC 1.00 (77); PAAD 0.62 (16); SKCM 0.95 (21); STAD 0.93 (27); other 0.94 (175) | HNSC 11; BRCA 2; ESCA 2; LAML 2; LGG 2 |
| Normal tissue, all three layers | RNA + miRNA + DNAm | Logistic Regression | 615 | 0.881 | KIRC 1.00 (133); LUAD 0.91 (166); LUSC 0.90 (77); PAAD 0.19 (16); SKCM 0.95 (21); STAD 0.78 (27); other 0.83 (175) | PAAD 20; MESO 16; LUAD 15; STAD 7; HNSC 6 |
| Normal tissue, all three layers | RNA + miRNA + DNAm | Random Forest | 615 | 0.780 | KIRC 0.98 (133); LUAD 0.83 (166); LUSC 0.65 (77); PAAD 0.00 (16); SKCM 0.86 (21); STAD 0.67 (27); other 0.72 (175) | THYM 53; LUAD 25; PAAD 23; ESCA 20; STAD 7 |
| Normal tissue, all three layers | RNA + miRNA + DNAm | SVM | 615 | 0.906 | KIRC 1.00 (133); LUAD 0.95 (166); LUSC 0.95 (77); PAAD 0.25 (16); SKCM 0.95 (21); STAD 0.81 (27); other 0.85 (175) | PAAD 20; MESO 10; HNSC 7; LUSC 5; LUAD 5 |
| Normal tissue, all three layers | RNA + miRNA + DNAm | XGBoost | 615 | 0.896 | KIRC 0.99 (133); LUAD 0.89 (166); LUSC 0.83 (77); PAAD 0.75 (16); SKCM 0.95 (21); STAD 0.78 (27); other 0.89 (175) | LUAD 32; MESO 8; HNSC 6; STAD 6; SKCM 4 |
| Normal tissue, all three layers | RNA + miRNA + DNAm | Integrated VAE | 615 | 0.919 | KIRC 1.00 (133); LUAD 0.96 (166); LUSC 0.94 (77); PAAD 0.25 (16); SKCM 1.00 (21); STAD 0.78 (27); other 0.89 (175) | PAAD 22; LUSC 10; STAD 6; HNSC 6; LUAD 3 |
| CPTAC-3 tumors (993) | RNA | Integrated VAE | 993 | 0.002 | - | - |
| CPTAC-3 tumors (993) | miRNA | Integrated VAE | 993 | 0.018 | - | - |
| CPTAC-3 tumors (993) | DNAm | Integrated VAE | 993 | 0.013 | - | - |
| CPTAC-3 tumors (993) | DNAm | Logistic Regression | 993 | 0.008 | - | - |
| CPTAC-3 tumors (993) | DNAm | Random Forest | 993 | 0.021 | - | - |
| CPTAC-3 tumors (993) | DNAm | SVM | 993 | 0.014 | - | - |
| CPTAC-3 tumors (993) | DNAm | XGBoost | 993 | 0.018 | - | - |
| CPTAC-3 tumors (993) | RNA | Logistic Regression | 993 | 0.002 | - | - |
| CPTAC-3 tumors (993) | RNA | Random Forest | 993 | 0.004 | - | - |
| CPTAC-3 tumors (993) | RNA | SVM | 993 | 0.001 | - | - |
| CPTAC-3 tumors (993) | RNA | XGBoost | 993 | 0.056 | - | - |
| CPTAC-3 tumors (993) | miRNA | Logistic Regression | 993 | 0.009 | - | - |
| CPTAC-3 tumors (993) | miRNA | Random Forest | 993 | 0.004 | - | - |
| CPTAC-3 tumors (993) | miRNA | SVM | 993 | 0.007 | - | - |
| CPTAC-3 tumors (993) | miRNA | XGBoost | 993 | 0.079 | - | - |
| CPTAC-3 tumors (993) | DNAm + RNA | Logistic Regression | 993 | 0.004 | - | - |
| CPTAC-3 tumors (993) | DNAm + RNA | Random Forest | 993 | 0.004 | - | - |
| CPTAC-3 tumors (993) | DNAm + RNA | SVM | 993 | 0.004 | - | - |
| CPTAC-3 tumors (993) | DNAm + RNA | XGBoost | 993 | 0.011 | - | - |
| CPTAC-3 tumors (993) | DNAm + RNA | Integrated VAE | 993 | 0.032 | - | - |
| CPTAC-3 tumors (993) | DNAm + miRNA | Logistic Regression | 993 | 0.086 | - | - |
| CPTAC-3 tumors (993) | DNAm + miRNA | Random Forest | 993 | 0.006 | - | - |
| CPTAC-3 tumors (993) | DNAm + miRNA | SVM | 993 | 0.009 | - | - |
| CPTAC-3 tumors (993) | DNAm + miRNA | XGBoost | 993 | 0.041 | - | - |
| CPTAC-3 tumors (993) | DNAm + miRNA | Integrated VAE | 993 | 0.019 | - | - |
| CPTAC-3 tumors (993) | RNA + miRNA | Logistic Regression | 993 | 0.093 | - | - |
| CPTAC-3 tumors (993) | RNA + miRNA | Random Forest | 993 | 0.003 | - | - |
| CPTAC-3 tumors (993) | RNA + miRNA | SVM | 993 | 0.043 | - | - |
| CPTAC-3 tumors (993) | RNA + miRNA | XGBoost | 993 | 0.078 | - | - |
| CPTAC-3 tumors (993) | RNA + miRNA | Integrated VAE | 993 | 0.048 | - | - |
| CPTAC-3 tumors (993) | RNA + miRNA + DNAm | Logistic Regression | 993 | 0.006 | - | - |
| CPTAC-3 tumors (993) | RNA + miRNA + DNAm | Random Forest | 993 | 0.003 | - | - |
| CPTAC-3 tumors (993) | RNA + miRNA + DNAm | SVM | 993 | 0.015 | - | - |
| CPTAC-3 tumors (993) | RNA + miRNA + DNAm | XGBoost | 993 | 0.058 | - | - |
| CPTAC-3 tumors (993) | RNA + miRNA + DNAm | Integrated VAE | 993 | 0.017 | - | - |

**Table S82.** CPTAC-3 acute myeloid leukemia (LAML): the 70 LAML tumors with all three layers scored with every saved model. Recall of LAML, the most frequent calls, macro F1-score on the balanced subset of 490 solid tumors and on these tumors together with the 70 LAML tumors (eight types), and the number of solid tumors called LAML.

| Omics | Model | LAML recall | Most frequent calls | Macro F1, 490 solid tumors | Macro F1, with LAML (560) | Solid tumors called LAML |
| --- | --- | --- | --- | --- | --- | --- |
| DNAm | Integrated VAE | 0.657 | LAML 46; SKCM 14; LUAD 4 | 0.798 | 0.784 | 0 |
| DNAm | Logistic Regression | 0.886 | LAML 62; LUAD 5; DLBC 2 | 0.853 | 0.860 | 0 |
| DNAm | Random Forest | 0.886 | LAML 62; LUAD 4; SKCM 2 | 0.841 | 0.850 | 0 |
| DNAm | SVM | 0.857 | LAML 60; LUAD 4; DLBC 3 | 0.845 | 0.851 | 0 |
| DNAm | XGBoost | 0.814 | LAML 57; SKCM 7; LUAD 4 | 0.831 | 0.831 | 0 |
| RNA | Integrated VAE | 0.986 | LAML 69; LUSC 1 | 0.971 | 0.972 | 1 |
| RNA | Logistic Regression | 1.000 | LAML 70 | 0.978 | 0.980 | 1 |
| RNA | Random Forest | 0.986 | LAML 69; THYM 1 | 0.931 | 0.938 | 1 |
| RNA | SVM | 0.986 | LAML 69; LUSC 1 | 0.957 | 0.960 | 1 |
| RNA | XGBoost | 0.986 | LAML 69; LUSC 1 | 0.859 | 0.874 | 1 |
| miRNA | Integrated VAE | 0.057 | UCEC 66; LAML 4 | 0.582 | 0.500 | 0 |
| miRNA | Logistic Regression | 0.971 | LAML 68; SARC 1; UVM 1 | 0.689 | 0.726 | 0 |
| miRNA | Random Forest | 0.914 | LAML 64; SARC 4; ESCA 1 | 0.654 | 0.692 | 0 |
| miRNA | SVM | 0.943 | LAML 66; ACC 2; SARC 2 | 0.695 | 0.729 | 0 |
| miRNA | XGBoost | 0.829 | LAML 58; ACC 9; SARC 3 | 0.622 | 0.657 | 0 |
| DNAm + RNA | Integrated VAE | 0.986 | LAML 69; ESCA 1 | 0.872 | 0.887 | 0 |
| DNAm + RNA | Logistic Regression | 1.000 | LAML 70 | 0.946 | 0.953 | 0 |
| DNAm + RNA | Random Forest | 0.986 | LAML 69; ACC 1 | 0.936 | 0.943 | 1 |
| DNAm + RNA | SVM | 0.986 | LAML 69; SKCM 1 | 0.951 | 0.955 | 0 |
| DNAm + RNA | XGBoost | 0.971 | LAML 68; LGG 1; PAAD 1 | 0.920 | 0.926 | 1 |
| DNAm + miRNA | Integrated VAE | 0.914 | LAML 64; LUAD 4; SKCM 2 | 0.833 | 0.845 | 0 |
| DNAm + miRNA | Logistic Regression | 0.943 | LAML 66; ACC 3; LUAD 1 | 0.721 | 0.752 | 0 |
| DNAm + miRNA | Random Forest | 0.957 | LAML 67; ESCA 1; LUAD 1 | 0.870 | 0.883 | 0 |
| DNAm + miRNA | SVM | 0.914 | LAML 64; KIRP 3; ACC 1 | 0.846 | 0.859 | 0 |
| DNAm + miRNA | XGBoost | 0.914 | LAML 64; LUAD 3; CHOL 1 | 0.864 | 0.872 | 0 |
| RNA + miRNA | Integrated VAE | 1.000 | LAML 70 | 0.601 | 0.650 | 1 |
| RNA + miRNA | Logistic Regression | 1.000 | LAML 70 | 0.822 | 0.843 | 1 |
| RNA + miRNA | Random Forest | 0.957 | LAML 67; THCA 2; THYM 1 | 0.879 | 0.890 | 1 |
| RNA + miRNA | SVM | 0.986 | LAML 69; Normal 1 | 0.868 | 0.883 | 0 |
| RNA + miRNA | XGBoost | 0.986 | LAML 69; LUSC 1 | 0.906 | 0.916 | 0 |
| RNA + miRNA + DNAm | Integrated VAE | 0.943 | LAML 66; DLBC 2; LUAD 2 | 0.819 | 0.836 | 0 |
| RNA + miRNA + DNAm | Logistic Regression | 1.000 | LAML 70 | 0.936 | 0.944 | 0 |
| RNA + miRNA + DNAm | Random Forest | 0.971 | LAML 68; THCA 1; THYM 1 | 0.872 | 0.885 | 1 |
| RNA + miRNA + DNAm | SVM | 0.986 | LAML 69; ACC 1 | 0.899 | 0.911 | 0 |
| RNA + miRNA + DNAm | XGBoost | 0.986 | LAML 69; LUAD 1 | 0.930 | 0.937 | 0 |

**Table S83.** VAEs with the CancerNet layers and losses trained with batch normalization after each hidden layer, batch size 256, AdamW (weight decay 10^-4) with a one-cycle cosine learning-rate schedule (maximum 10^-3), and linear KL annealing over the first 50 of 150 epochs (PyTorch), five seeds per layer on the original split. Checkpoint selection by validation macro F1-score; Logistic Regression fitted on the training latent vectors with the grid chosen on the validation set, as for the re-trained Keras models (Table S59).

| Omics | Seed | Model | Selected epoch | Validation macro F1 | TCGA | CPTAC-3 (993) | CPTAC-3 (490) |
| --- | --- | --- | --- | --- | --- | --- | --- |
| RNA | 42 | classification head | 134 | 0.904 | 0.911 | 0.374 | 0.386 |
| RNA | 42 | Logistic Regression | 134 | 0.904 | 0.944 | 0.809 | 0.819 |
| RNA | 0 | classification head | 135 | 0.917 | 0.931 | 0.394 | 0.374 |
| RNA | 0 | Logistic Regression | 135 | 0.917 | 0.942 | 0.725 | 0.748 |
| RNA | 1 | classification head | 91 | 0.895 | 0.912 | 0.599 | 0.609 |
| RNA | 1 | Logistic Regression | 91 | 0.895 | 0.938 | 0.501 | 0.491 |
| RNA | 2 | classification head | 123 | 0.887 | 0.908 | 0.224 | 0.192 |
| RNA | 2 | Logistic Regression | 123 | 0.887 | 0.937 | 0.788 | 0.798 |
| RNA | 3 | classification head | 8 | 0.871 | 0.871 | 0.272 | 0.235 |
| RNA | 3 | Logistic Regression | 8 | 0.871 | 0.937 | 0.434 | 0.424 |
| DNAm | 42 | classification head | 123 | 0.924 | 0.933 | 0.876 | 0.905 |
| DNAm | 42 | Logistic Regression | 123 | 0.924 | 0.937 | 0.885 | 0.905 |
| DNAm | 0 | classification head | 118 | 0.886 | 0.902 | 0.735 | 0.763 |
| DNAm | 0 | Logistic Regression | 118 | 0.886 | 0.938 | 0.863 | 0.871 |
| DNAm | 1 | classification head | 104 | 0.921 | 0.915 | 0.785 | 0.820 |
| DNAm | 1 | Logistic Regression | 104 | 0.921 | 0.933 | 0.897 | 0.914 |
| DNAm | 2 | classification head | 102 | 0.919 | 0.923 | 0.835 | 0.870 |
| DNAm | 2 | Logistic Regression | 102 | 0.919 | 0.928 | 0.857 | 0.887 |
| DNAm | 3 | classification head | 123 | 0.886 | 0.891 | 0.804 | 0.825 |
| DNAm | 3 | Logistic Regression | 123 | 0.886 | 0.942 | 0.875 | 0.887 |
| miRNA | 42 | classification head | 9 | 0.906 | 0.904 | 0.772 | 0.773 |
| miRNA | 42 | Logistic Regression | 9 | 0.906 | 0.925 | 0.794 | 0.798 |
| miRNA | 0 | classification head | 15 | 0.914 | 0.908 | 0.562 | 0.557 |
| miRNA | 0 | Logistic Regression | 15 | 0.914 | 0.928 | 0.696 | 0.672 |
| miRNA | 1 | classification head | 112 | 0.914 | 0.900 | 0.487 | 0.479 |
| miRNA | 1 | Logistic Regression | 112 | 0.914 | 0.930 | 0.672 | 0.660 |
| miRNA | 2 | classification head | 98 | 0.920 | 0.915 | 0.432 | 0.397 |
| miRNA | 2 | Logistic Regression | 98 | 0.920 | 0.926 | 0.612 | 0.585 |
| miRNA | 3 | classification head | 130 | 0.928 | 0.921 | 0.461 | 0.466 |
| miRNA | 3 | Logistic Regression | 130 | 0.928 | 0.926 | 0.662 | 0.657 |
| RNA | mean ± SD (range) | classification head |  |  | 0.907 ± 0.022 | 0.373 ± 0.145 (0.224-0.599) | 0.359 |
| RNA | mean ± SD (range) | Logistic Regression |  |  | 0.940 ± 0.003 | 0.651 ± 0.172 (0.434-0.809) | 0.656 |
| DNAm | mean ± SD (range) | classification head |  |  | 0.913 ± 0.017 | 0.807 ± 0.053 (0.735-0.876) | 0.837 |
| DNAm | mean ± SD (range) | Logistic Regression |  |  | 0.936 ± 0.005 | 0.875 ± 0.016 (0.857-0.897) | 0.893 |
| miRNA | mean ± SD (range) | classification head |  |  | 0.910 ± 0.008 | 0.543 ± 0.137 (0.432-0.772) | 0.534 |
| miRNA | mean ± SD (range) | Logistic Regression |  |  | 0.927 ± 0.002 | 0.687 ± 0.067 (0.612-0.794) | 0.675 |

**Table S84.** Per-sample normalizations with Logistic Regression on raw features (StandardScaler, regularization strength chosen on the validation set, refit on the training and validation sets). RNA: 19,580 protein-coding genes (GENCODE v36), 10,000 most variable after normalization; TMM, upper-quartile, and DESeq2 references fixed on the TCGA training set; TPM with the union exon length of each gene. miRNA: all 1,881 precursors, normalizations applied to RPM values. Share clipped: CPTAC-3 values outside the training range.

| Layer | Normalization | TCGA | CPTAC-3 (993) | CPTAC-3 (490) | Share clipped (993) |
| --- | --- | --- | --- | --- | --- |
| RNA | log2(count+1) | 0.948 | 0.894 | 0.899 | 0.1% |
| RNA | log2(CPM+1) | 0.946 | 0.798 | 0.808 | 0.2% |
| RNA | log2(TPM+1) | 0.950 | 0.798 | 0.808 | 0.3% |
| RNA | TMM, log2(CPM+1) | 0.948 | 0.793 | 0.805 | 0.3% |
| RNA | upper quartile, log2(CPM+1) | 0.947 | 0.796 | 0.805 | 0.3% |
| RNA | DESeq2 median of ratios, log2(x+1) | 0.946 | 0.810 | 0.814 | 0.1% |
| RNA | per-sample rank of log2(CPM+1) | 0.949 | 0.810 | 0.823 | 0.4% |
| RNA | per-sample z-score of log2(CPM+1) | 0.946 | 0.797 | 0.806 | 0.6% |
| miRNA | log2(RPM+1) | 0.918 | 0.633 | 0.624 | - |
| miRNA | TMM, log2(RPM+1) | 0.915 | 0.557 | 0.556 | - |
| miRNA | upper quartile, log2(RPM+1) | 0.916 | 0.548 | 0.547 | - |
| miRNA | DESeq2 median of ratios, log2(x+1) | 0.917 | 0.567 | 0.566 | - |

**Table S85.** Cohort-level adjustments of the CPTAC-3 miRNA data without labels, estimated on a random half of the tumors (stratified by type; calibration half) and scored on the other half, ten repetitions (mean ± SD). Per-miRNA median offset as in Table 8; location-scale: per-miRNA mean and SD matched to the TCGA training set; ComBat: empirical Bayes location-scale adjustment with the TCGA training set as reference batch and no covariates. ComBat was also estimated on the whole cohort. VAE+LogReg: saved models.

| Set | Adjustment | Estimated on | Raw miRNA, LR | miRNA, integrated VAE | miRNA, LR | RNA + miRNA, LR | Triple omics, LR |
| --- | --- | --- | --- | --- | --- | --- | --- |
| CPTAC-3 (993) | none (unadjusted) | - | 0.622 ± 0.017 | 0.594 ± 0.011 | 0.691 ± 0.011 | 0.809 ± 0.011 | 0.922 ± 0.006 |
| CPTAC-3 (993) | per-miRNA median offset | calibration half | 0.888 ± 0.008 | 0.821 ± 0.012 | 0.923 ± 0.007 | 0.955 ± 0.006 | 0.951 ± 0.007 |
| CPTAC-3 (993) | location-scale (mean and SD) | calibration half | 0.906 ± 0.010 | 0.825 ± 0.015 | 0.918 ± 0.008 | 0.951 ± 0.007 | 0.951 ± 0.005 |
| CPTAC-3 (993) | ComBat (TCGA reference batch) | calibration half | 0.908 ± 0.008 | 0.825 ± 0.015 | 0.918 ± 0.009 | 0.951 ± 0.006 | 0.950 ± 0.005 |
| CPTAC-3 (993) | ComBat (TCGA reference batch) | whole cohort | 0.909 ± 0.009 | 0.829 ± 0.014 | 0.920 ± 0.009 | 0.952 ± 0.006 | 0.950 ± 0.005 |
| CPTAC-3 (490) | none (unadjusted) | - | 0.605 ± 0.015 | 0.573 ± 0.016 | 0.693 ± 0.017 | 0.819 ± 0.010 | 0.940 ± 0.005 |
| CPTAC-3 (490) | per-miRNA median offset | calibration half | 0.883 ± 0.012 | 0.774 ± 0.019 | 0.916 ± 0.013 | 0.961 ± 0.007 | 0.955 ± 0.008 |
| CPTAC-3 (490) | location-scale (mean and SD) | calibration half | 0.892 ± 0.011 | 0.787 ± 0.016 | 0.927 ± 0.011 | 0.957 ± 0.008 | 0.964 ± 0.005 |
| CPTAC-3 (490) | ComBat (TCGA reference batch) | calibration half | 0.897 ± 0.011 | 0.790 ± 0.015 | 0.929 ± 0.010 | 0.957 ± 0.008 | 0.964 ± 0.005 |
| CPTAC-3 (490) | ComBat (TCGA reference batch) | whole cohort | 0.900 ± 0.011 | 0.794 ± 0.013 | 0.928 ± 0.011 | 0.956 ± 0.008 | 0.964 ± 0.004 |

**Table S86.** MOFA+ (mofapy2; 25 factors, spike-and-slab and ARD priors, fitted on the TCGA training set with the 5,000 most variable RNA genes, the 5,000 most variable CpG clusters, and all 1,881 miRNAs after min-max scaling). New samples were projected onto the factors by ridge regression on the weights; Logistic Regression on the factors of the layers of each combination (grid on the validation set, refit on training and validation sets).

| Omics | TCGA | CPTAC-3 (993) | CPTAC-3 (490) |
| --- | --- | --- | --- |
| DNAm | 0.751 | 0.801 | 0.809 |
| RNA | 0.870 | 0.643 | 0.632 |
| miRNA | 0.793 | 0.417 | 0.410 |
| DNAm + RNA | 0.856 | 0.645 | 0.636 |
| DNAm + miRNA | 0.805 | 0.736 | 0.741 |
| RNA + miRNA | 0.874 | 0.780 | 0.771 |
| RNA + miRNA + DNAm | 0.854 | 0.654 | 0.645 |

**Table S87.** Library selection and preparation kit of the RNA-seq BAM files of TCGA and CPTAC-3 in the GDC (read-group metadata; files can hold several aliquots and alignments of one sample).

| Program | Library selection | Kit | Files |
| --- | --- | --- | --- |
| CPTAC-3 | rRNA Depletion | not recorded | 786 |
| CPTAC-3 | rRNA Depletion | TruSeq Stranded Total RNA Library Prep Kit with Ribo-Zero Gold | 8,118 |
| TCGA | Affinity Enrichment | SMARTer Stranded Total RNA-Seq Kit v2 - Pico Input Mammalian | 3 |
| TCGA | Poly-T Enrichment | not recorded | 32,081 |
| TCGA | rRNA Depletion | not recorded | 453 |
| TCGA | rRNA Depletion | TruSeq Stranded Total RNA Library Prep Kit with Ribo-Zero Gold | 690 |
