## Additional file 3 - Figures S1-S6 for "Multi-Omics Cancer Detection and Classification using Machine Learning"

Figures S1–S6. Figure S1: selection of the external cohorts. Figure S2: training curves of the re-trained VAEs. Figure S3: miRNA adjustment calibrated on a single cancer type. Figures S4–S6: gene-level SHAP attributions of the three most important features of every class.

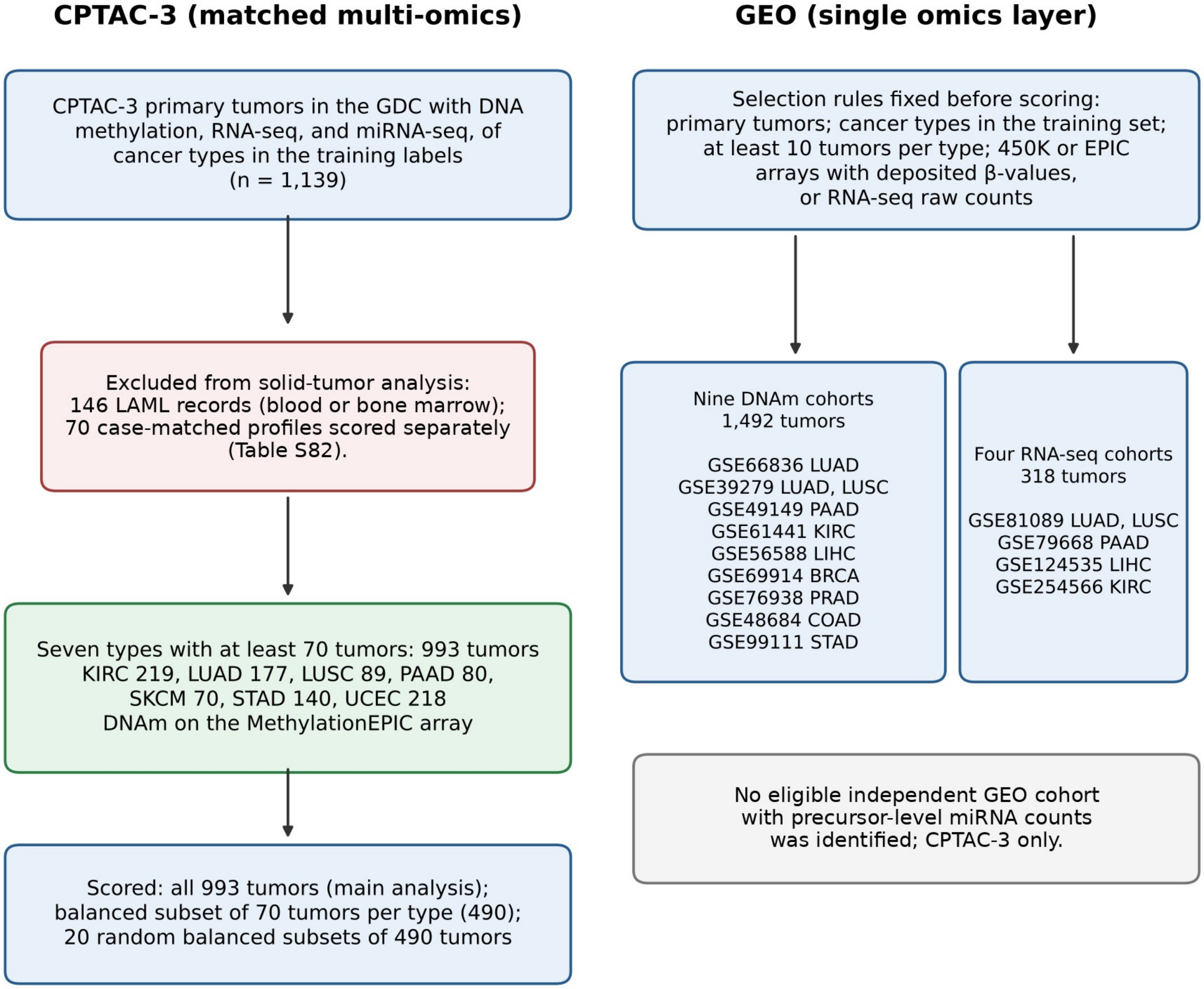


Figure S1. Selection of external cohorts. All 993 CPTAC-3 solid tumors from the seven eligible cancer types were scored in the primary analysis. LAML records were excluded from the solid-tumor analysis; 70 case-matched LAML profiles were scored separately (Table S82). GEO cohorts were selected with rules fixed before scoring. No eligible independent GEO cohort with precursor-level miRNA counts was identified.

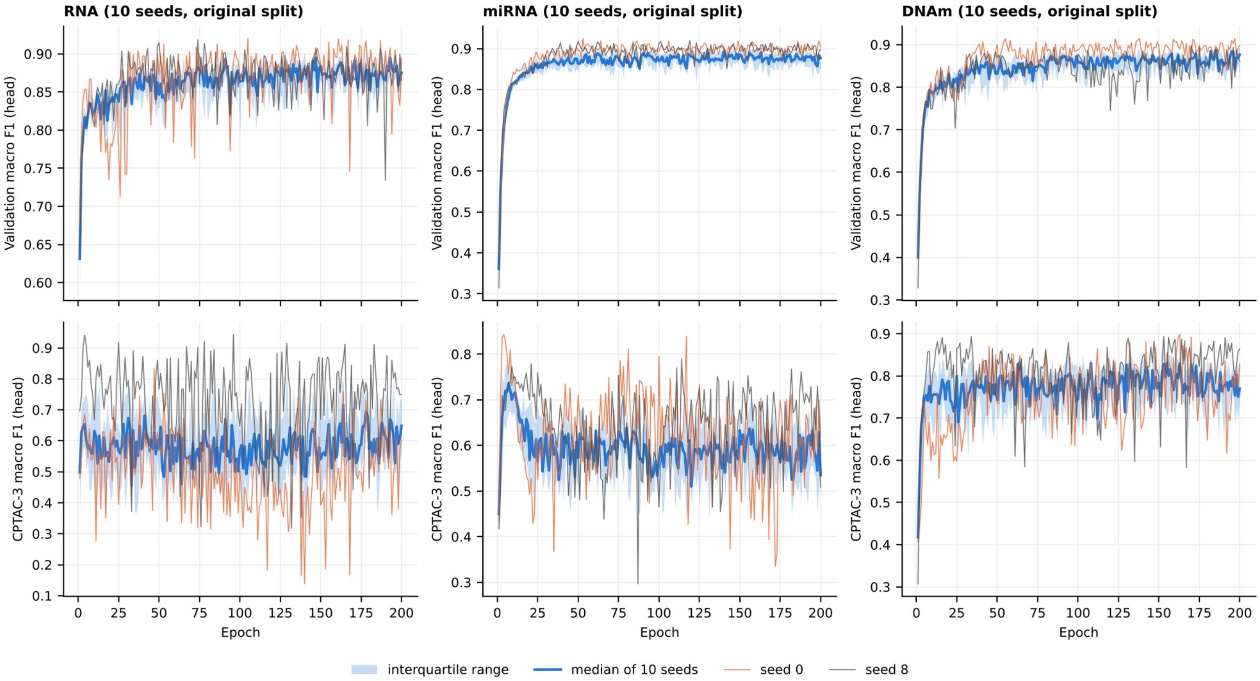


**Figure S2.** Macro F1-score of the classification head of the re-trained single-omics VAEs at every training epoch (original split, ten seeds). Top, validation set; bottom, all 993 CPTAC-3 tumors. Median and interquartile range over the ten seeds, with two seeds shown individually. The CPTAC-3 score varied much more between epochs than the validation score. Summary values are given in Table S60.

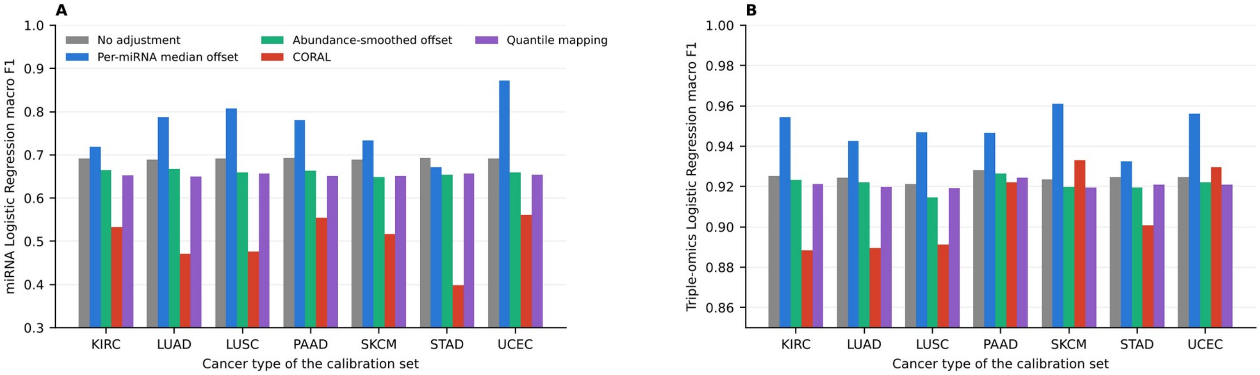


Figure S3. Exploratory miRNA adjustment calibrated on CPTAC-3 tumors of a single cancer type. Macro F1-score of (A) miRNA and (B) triple-omics Logistic Regression on the CPTAC-3 tumors not used for calibration, by cancer type of the calibration set and adjustment method; values are means over repeated draws of the calibration set. The values for all calibration designs are given in Table S65. Cancer-type labels were used to construct the calibration subsets, not to estimate the offsets; scores are from disjoint evaluation tumors.

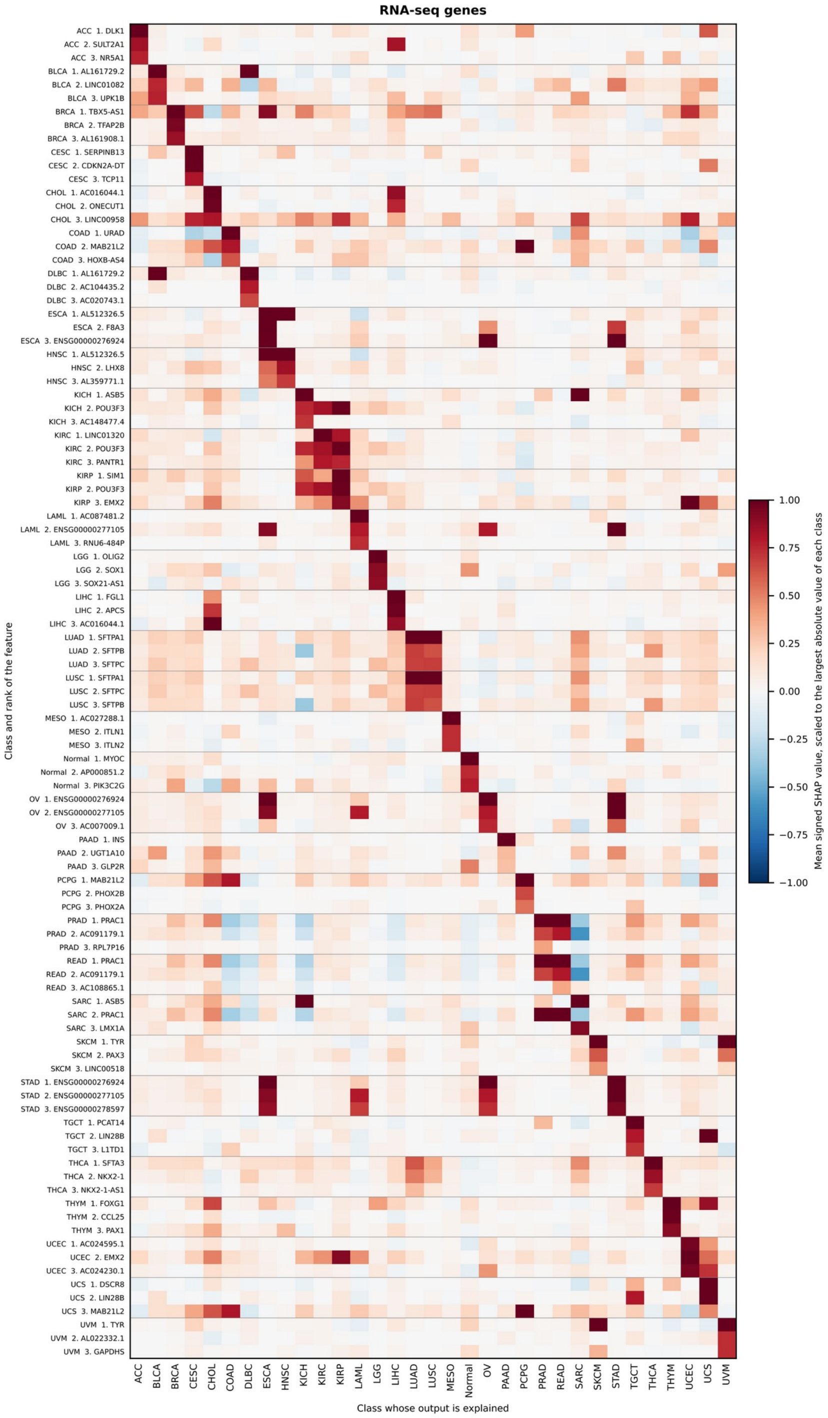


**Figure S4.** Gene-level SHAP attributions of the single-omics RNA-seq Logistic Regression model on the TCGA test set (2,063 samples). Each row is one of the three genes with the highest mean absolute SHAP value for a class, labeled with that class and its rank; each column shows the mean signed SHAP value of the feature for the output of one class, scaled to the largest absolute value in that column (red, toward the class; blue, away from it). The two most important features of each class are summarized in Figure 9.

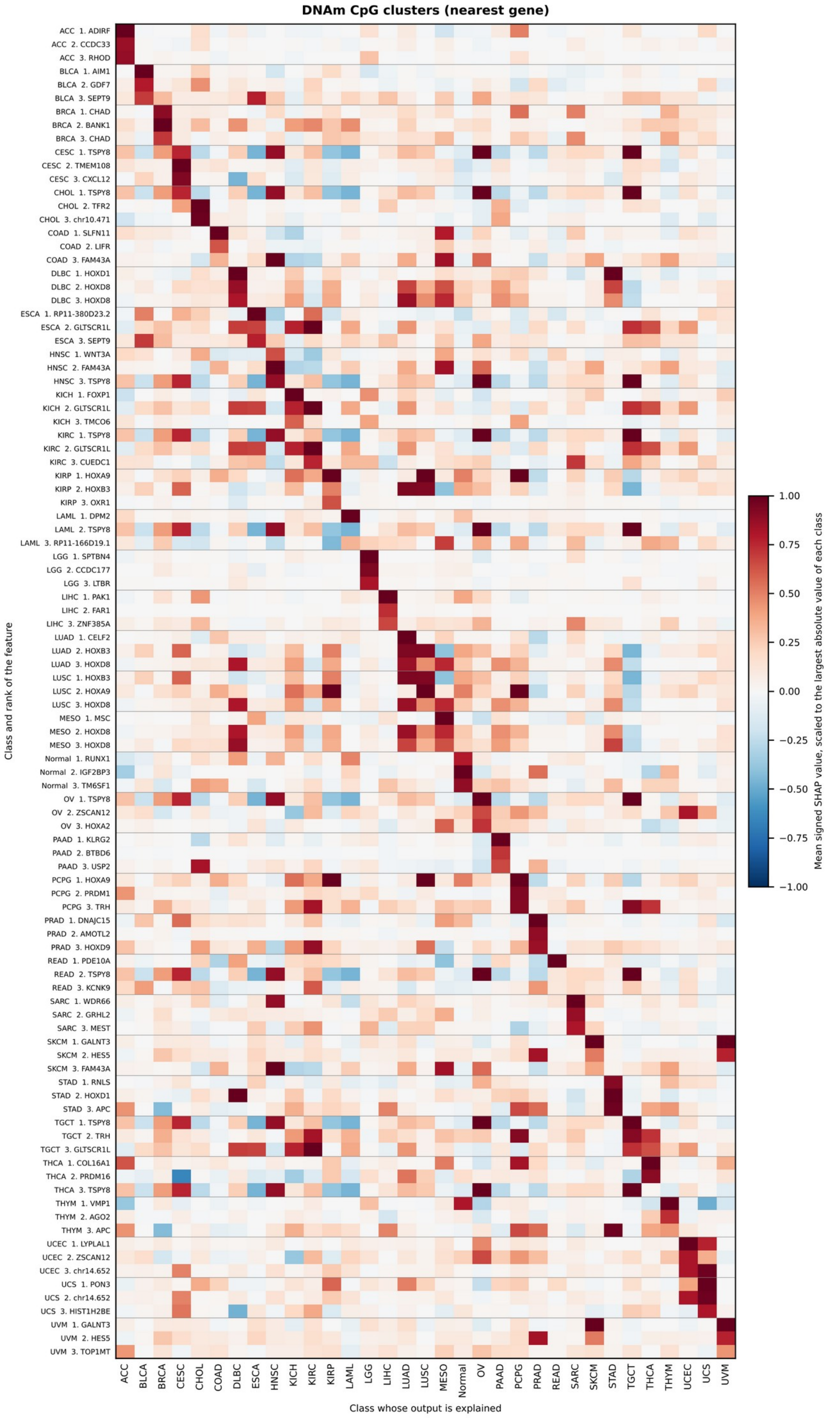


**Figure S5.** Gene-level SHAP attributions of the single-omics DNAm Logistic Regression model on the TCGA test set (2,063 samples). Each row is one of the three CpG clusters (labeled with the nearest gene) with the highest mean absolute SHAP value for a class, labeled with that class and its rank; each column shows the mean signed SHAP value of the feature for the output of one class, scaled to the largest absolute value in that column (red, toward the class; blue, away from it). The two most important features of each class are summarized in Figure 9. Distinct CpG clusters can share the same nearest gene.

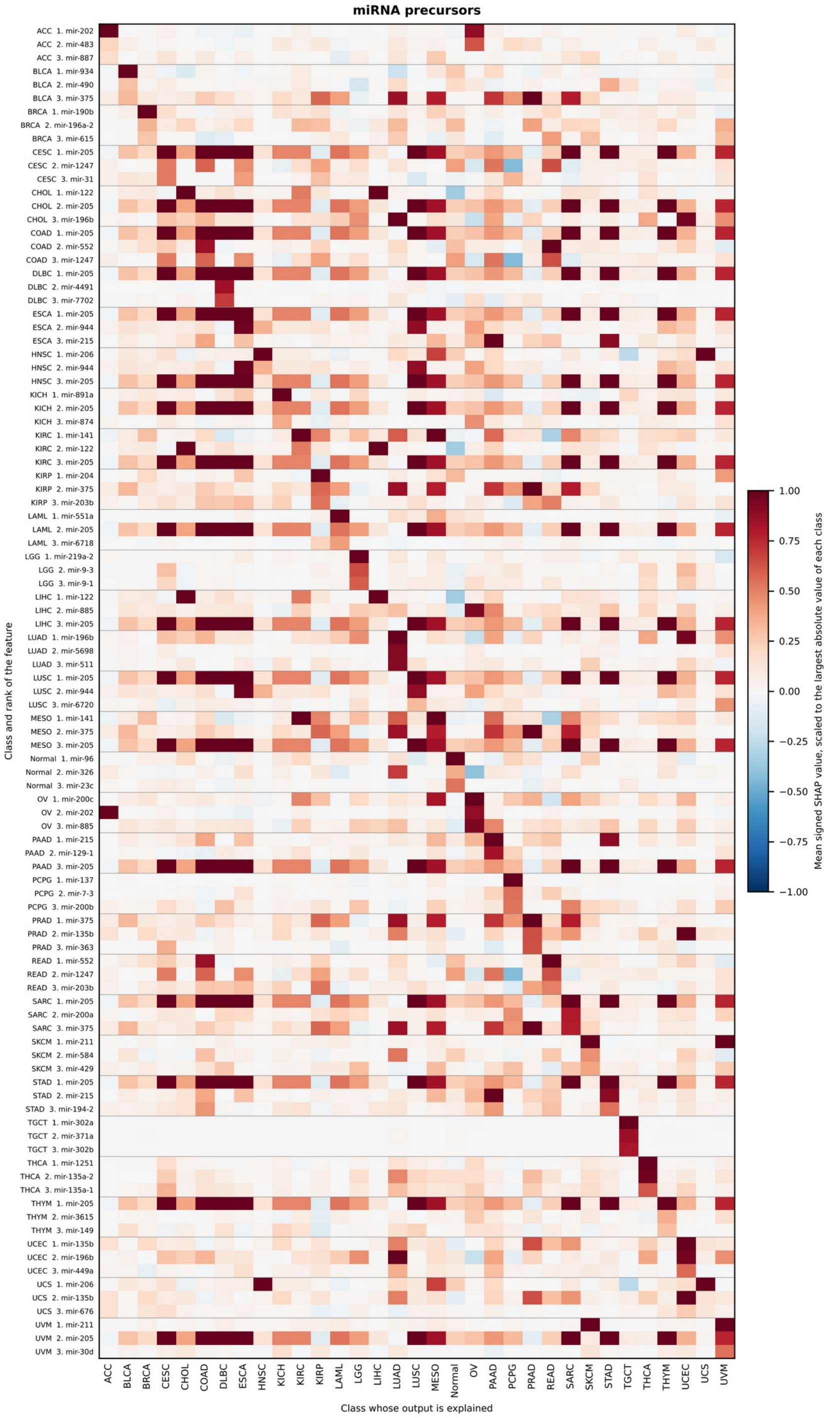


**Figure S6.** Gene-level SHAP attributions of the single-omics miRNA-seq Logistic Regression model on the TCGA test set (2,063 samples). Each row is one of the three miRNA precursors with the highest mean absolute SHAP value for a class, labeled with that class and its rank; each column shows the mean signed SHAP value of the feature for the output of one class, scaled to the largest absolute value in that column (red, toward the class; blue, away from it). The two most important features of each class are summarized in Figure 9.
